# Enhanced Tet-assisted Pyridine Borane Sequencing enables quantitative 5-methylcytosine profiling in DNA and RNA

**DOI:** 10.64898/2026.12.16.773806

**Authors:** Hanife Sahin, Serhiy Voychuk, Ivana Mejdr, Thomas Carell, Pascal Giehr

## Abstract

5-Methylcytosine is an important modification of both DNA and RNA, yet quantitative methods for its accurate detection remain limited. Here, we present enhanced Tet-assisted Pyridine Borane Sequencing (TAPS) workflows for single-base resolution profiling of 5-Methylcytosine in both DNA and RNA. Using an engineered TET enzyme together with optimized oxidation and pyridine borane conversion conditions, our approach enables efficient and sensitive detection of cytosine methylation. Application of DNA TAPS to *Arabidopsis thaliana* revealed methylation patterns consistent with established bisulfite sequencing data and enabled quantitative analysis of CG, CHG, and CHH methylation, including the detection of heat stress-associated methylation changes. Application of RNA TAPS faithfully recovered known rRNA and tRNA m^5^C sites, identified additional candidate rRNA methylation sites, and detected a set of high-confidence mRNA m^5^C sites. Importantly, the mild reaction conditions of RNA TAPS preserve transcript integrity and permit simultaneous analysis of RNA methylation and gene expression from the same sequencing library. Together, these results establish enhanced TAPS workflows as robust tools for quantitative DNA and RNA methylation profiling and provide a framework for integrated epigenetic and epitranscriptomic analyses.

## Introduction

5-Methylcytosine is a widespread nucleic acid modification found in both DNA and RNA. In DNA, 5-Methylcytosine (5mC) contributes to the regulation of gene expression, transposon silencing, genome stability, and development [1–6]. In RNA, 5-Methylcytosine (m^5^C) has been implicated in the regulation of RNA stability, processing, localization, and translation, although its precise biological functions remain incompletely understood in many contexts [7–10]. Owing to its importance across diverse biological systems, considerable efforts have been devoted to the development of technologies capable of detecting and quantifying 5-Methylcytosine at single-base resolution [11–13].

For DNA methylation analysis, bisulfite sequencing remains the most widely used approach [14]. However, bisulfite treatment causes substantial nucleic acid degradation, reduces sequence complexity, and can introduce methodological biases that complicate accurate methylation quantification [15]. These limitations have stimulated the development of alternative bisulfite-free approaches based on enzymatic and chemical conversion reactions [16, 17]. Among these, Tet-assisted Pyridine Borane Sequencing (TAPS) enables base-resolution detection of 5mC through TET-mediated oxidation of methylated cytosines followed by pyridine borane reduction and sequencing, thereby preserving sequence complexity while avoiding the harsh chemistry associated with bisulfite conversion [17, 18].

In contrast, comparable approaches for transcriptome-wide profiling of RNA m^5^C remain considerably less developed. Current methodologies frequently rely on antibody-based enrichment strategies that lack nucleotide resolution, direct RNA sequencing approaches that often require extensive computational modelling, or RNA bisulfite sequencing protocols that can be affected by incomplete conversion and structural artifacts [19–22]. As a result, the abundance, distribution, and biological functions of RNA m^5^C remain incompletely understood. In particular, the prevalence of m^5^C within messenger RNAs continues to be debated, with reported site numbers varying substantially between studies [11, 23–25].

An additional challenge arises from the diversity of cytosine methylation contexts across biological systems. While CpG methylation represents the predominant form of DNA methylation in mammalian genomes, substantial levels of non-CpG methylation have been reported in pluripotent stem cells, neurons, and other cell types [2, 26–28]. In plants, cytosine methylation occurs extensively in CG, CHG, and CHH sequence contexts and constitutes a major component of genome regulation. Comprehensive characterization of cytosine methylation therefore requires approaches that are applicable across multiple sequence contexts and, ideally, across both DNA and RNA substrates.

Despite considerable progress in methylation sequencing technologies, important methodological limitations remain. Although TAPS provides accurate methylation profiling of 5mC in CpG contexts, inefficient oxidation of non-CpG and RNA m^5^C sites has limited its broader application for comprehensive cytosine methylation profiling. We therefore sought to establish optimized TAPS workflows that enable efficient oxidation and quantitative detection of cytosine methylation across CG and non-CG sequence contexts as well as across both DNA and RNA substrates.

Here, we present enhanced Tet-assisted Pyridine Borane Sequencing workflows for the quantitative analysis of cytosine methylation in both DNA and RNA. Using an engineered TET enzyme together with optimized oxidation and pyridine borane conversion conditions, these workflows enable efficient profiling of 5-Methylcytosine across diverse sequence contexts. Using *Arabidopsis thaliana* as a model system, we demonstrate quantitative methylation profiling in CG, CHG, and CHH sequence contexts and establish an RNA-compatible TAPS workflow for transcriptome-wide m^5^C analysis. Application of these approaches to a previously characterized *Arabidopsis* heat-stress model enabled the simultaneous assessment of DNA methylation, RNA methylation, and transcript abundance, revealing widespread DNA hypomethylation, extensive transcriptional reprogramming, and comparatively limited remodeling of RNA m^5^C.

## MATERIALS AND METHODS

### Protein Expression & Purification

Expression and purification of hpTet3 and hpTet3-T940S variant in *E.coli* both derived from *Mus musculus*, were expressed and purified as previously described [29, 30].

### Cultivation of Arabidopsis Thaliana

*Arabidopsis thaliana* ecotype Columbia-0 (Col-0) seeds were used for all experiments. All experimental steps were carried out under sterile conditions in a laminar flow hood. Seeds were surface-sterilized in 70% (v/v) ethanol containing 0.1% (v/v) Triton X-100 for 10 min, followed by three washes with 95% (v/v) ethanol. Sterilized seeds were transferred to sterile filter paper and air-dried. The dried seeds were subsequently transferred to sterile microcentrifuge tubes and resuspended in sterile water. The resulting seed suspension was pipetted onto solid 1/2 Murashige and Skoog (MS) medium supplemented with 1x Gamborg’s B5 vitamin mixture, 1% (w/v) sucrose and 0.8% (w/v) Phyto Agar. The medium was adjusted to pH 5.8 prior to sterilization. Approximately 5–10 seeds were dispensed per pipetting step along a line on the agar surface, with successive deposits spaced approximately 0.5 cm apart. Following seed placement, plates were left open under sterile conditions to allow evaporation of excess moisture. Plates were sealed with microporous tape and incubated in darkness at 4 °C for 4 days to promote synchronized germination. Following stratification, plates were additionally sealed with Parafilm to prevent dehydration and maintained vertically under long-day conditions (16-h light/8-h dark photoperiod) at 22 °C for 6 days to promote seedling growth and facilitate root development along the agar surface. Next, for the repeated heat-stress experiment, half of the plates were subjected to 45 °C for 60 min, whereas the remaining plates were maintained continuously at 22 °C as non-stressed controls. After each heat treatment, the heat-stressed plates were returned to 22 °C and maintained alongside the control plates for 23 h before the next treatment. This treatment cycle, consisting of 60 min at 45 °C followed by 23 h at 22 °C, was repeated five times. Following completion of the fifth heat treatment, seedlings were harvested without roots for subsequent DNA and RNA methylation analyses.

## DNA & RNA Extraction

### DNA Extraction

Genomic DNA was extracted from *Arabidopsis thaliana* leaf tissues using the DNeasy Plant Mini Kit (Qiagen) according to the manufacturer’s instructions. Following column-based purification, the isolated DNA was subjected to an additional Proteinase K/SDS digestion to remove residual protein and improve DNA purity. SDS was added to a final concentration of 0.4% (w/v), and samples were supplemented with 4 U of Proteinase K (NEB, cat. no. P8107S) and incubated for 1 h at 50 °C. DNA was subsequently purified using 1.8x AMPure XP magnetic beads (Beckman Coulter) as described previously ([29]). DNA concentration was determined using the Qubit dsDNA HS Assay Kit (Thermo Fisher Scientific).

### RNA Extraction

Total RNA was isolated from approximately 40 mg of *Arabidopsis thaliana* leaf tissue. Samples were flash*−*frozen in liquid nitrogen in the presence of stainless*−*steel beads and homogenized by repeated cycles of freezing in liquid nitrogen and vigorous vortexing until a fine powder was obtained. The frozen tissue powder was immediately suspended in 1 ml TRI Reagent and incubated for 5 min at room temperature. Chloroform (1/5 Vol) was added, followed by vigorous mixing and incubation for 5 min at room temperature. Samples were centrifuged at 8,000 x g for 8 min, and the upper aqueous phase (approximately 500 *µ*l) was transferred to a fresh tube containing 500 *µ*l isopropanol. Following mixing, RNA was precipitated at *−*20 °C for 1 h or overnight. RNA was collected by centrifugation at 12,000 × g for 30 min at 4 °C, washed twice with 80% (v/v) ethanol and centrifuged at 12,000 x g for 5 min at 4 °C. The pellet was air*−*dried and dissolved in 50 *µ*l nuclease*−*free water. To remove residual genomic DNA, RNA was subjected to two sequential DNase I treatments using the DNase I Set (Zymo Research, E1010), with an RNA cleanup performed between treatments. Following the second DNase I treatment, RNA was purified and used for downstream analyses. RNA concentration was determined using the Qubit RNA High Sensitivity (HS) (Thermo Fisher Scientific).

### Enhanced TAPS of genomic DNA

Genomic DNA (100 ng) isolated from *Arabidopsis thaliana* leaves was subjected to tagmentation using pre*−*indexed, assembled Tn5 transposomes in a buffer containing 10 mM TAPS–NaOH and 5 mM MgCl2, with 1.25 *µ*L transposome in a 50 *µ*L reaction at 50 °C for 8 min. Tagmented DNA was purified using the DNA Clean & Concentrator kit (Zymo Research). Following tagmentation, the resulting DNA fragments were subjected to polymerase*−*mediated gap filling to repair the gaps introduced by Tn5 transposition. The DNA was subsequently purified using the DNA Clean & Concentrator kit (Zymo Research).

The purified, gap-filled, tagmented DNA was subsequently subjected to Tet*−*mediated oxidation using 0.4 *µ*M (1 *µ*g) recombinant hpTet3-T940S in a 50 *µ*L reaction containing 50 mM HEPES (pH 7.4), 50 mM NaCl, 1 mM *α−*ketoglutarate, 2 mM ascorbic acid, 1.2 mM ATP, 75 *µ*M Fe(NH_4_)_2_(SO_4_)_2_, and 2.5 mM DTT at 37 °C for 90 min. Following oxidation, the reaction was quenched with EDTA (1 mM final concentration), followed by the addition of SDS (0.4% final concentration) and Proteinase K (4 U; NEB, cat. no. P8107S). The reaction was incubated at 50 °C for 1 h. DNA was purified using 1.8x AMPure XP beads (Beckman Coulter) and eluted in 20 *µ*L nuclease-free water. An aliquot containing 20 ng of oxidized DNA was used for UHPLC*−*QQQ*−*MS analysis to assess the efficiency and completeness of the oxidation reaction. The remaining oxidized DNA was subjected to pyridine borane reduction in a 30 *µ*L reaction containing 600 mM sodium acetate (pH 4.3) and 1 M pyridine borane (Thermo Fisher Scientific, cat. no. L13178.18) for 16 h at 37 °C with agitation (850 rpm). Reduced DNA was purified using the DNA Clean & Concentrator kit (Zymo Research). An aliquot containing 20 ng of pyridine borane*−*reduced DNA was used for UHPLC*−*QQQ*−*MS analysis to evaluate the efficiency of the reduction reaction. Following this initial reduction and analysis, the remaining DNA was subjected to a second pyridine borane reduction under identical conditions (30 *µ*L reaction containing 600 mM sodium acetate, pH 4.3, and 1 M pyridine borane, incubated for 16 h at 37 °C with agitation at 850 rpm). An aliquot of DNA (20 ng) was analyzed by UHPLC–QQQ–MS to evaluate reduction efficiency. The resulting DNA was used for sequencing library preparation. Libraries were amplified using 2x KAPA HiFi HotStart Uracil+ ReadyMix (Roche) for 11 PCR cycles, including an initial elongation step of 30 min. Size selection was performed using 1x AMPure XP beads. Final libraries were sequenced by LAFUGA (Gene Center Munich, LMU) on a NextSeq 1000 and NextSeq 2000 in paired-end 60 bp mode.

### Enhanced TAPS of total RNA

Total RNA was fragmented using the NEBNext Magnesium RNA Fragmentation Module at 94°C for 4 min, according to the manufacturer’s instructions. Fragmented RNA was subsequently purified using the RNA Clean & Concentrator Kit (Zymo Research), following the manufacturer’s protocol for RNA fragments of 17–200 nt. Tet-mediated oxidation was performed using 1 *µ*g of fragmented total RNA. Briefly, quickly a 2x hpTet3-T940S reaction buffer was prepared containing 100 mM MES (pH 6.5), 100 mM NaCl_2_, 4 mM *α−*ketoglutarate, 4 mM ascorbic acid, 2.4 mM ATP, 210 *µ*M Fe(NH_4_)_2_(SO_4_)_2_ and 5 mM DTT. To 50 *µ*l of 2x hpTet3-T940S buffer, 12 *µ*l of nuclease-free water, 8 *µ*l of SUPERase·In™RNase Inhibitor (1.6 U/*µ*l; Invitrogen, Cat. No. AM2694) and 10 *µ*l of hpTet3-T940S enzyme (1.7 *µ*g/*µ*l) were sequentially added in this order on ice and gently mixed by gentle pipetting at least six times, avoiding the introduction of air bubbles. Immediately, 1 *µ*g of fragmented RNA in 16 *µ*l of nuclease-free water was mixed with 4 *µ*l of formamide (Merck, Cat. No. S4117)) by pipetting at least six times and denatured at 85 °C for 8 min in a 0.2-ml PCR tube. Denatured RNA was immediately transferred to a pre-cooled metal rack on ice and cooled briefly. Subsequently, the denatured RNA (20 *µ*l) was added to the 80*µ*l reaction mixture and gently mixed by pipetting six times, avoiding the introduction of air bubbles. The final reaction volume was 100 *µ*l, with final concentrations of 50 mM MES (pH 6.5), 50 mM NaCl_2_, 2 mM *α−*ketoglutarate, 2 mM ascorbic acid, 1.2 mM ATP, 105 *µ*M Fe(NH_4)2_(SO_4_)_2_ and 2.5 mM DTT. The reaction was incubated at 37 °C for 2 h at 400 rpm. Following oxidation, the reaction was quenched with EDTA (1 mM final concentration). Oxidized RNA was subsequently purified using the RNA Clean & Concentrator Kit (Zymo Research), following the manufacturer’s protocol for RNA fragments of 17–200 nt. Purified RNA was subjected to pyridine borane reduction in a 30*µ*l reaction containing SUPERase·In™RNase Inhibitor (1 U/*µ*l, Invitrogen, Cat. No. AM2694), 600 mM sodium acetate (pH 4.3) and 0.8 M pyridine borane (Thermo Fisher Scientific, Cat. no. L13178.18). The reaction components were sequentially added by pipetting in the specified order and incubated at 37°C for 14 h with agitation at 350 rpm. RNA was subsequently purified using the RNA Clean & Concentrator Kit (Zymo Research), following the manufacturer’s protocol for RNA fragments of 17–200 nt. To remove 3’*−*terminal phosphate groups and generate 3’*−*hydroxyl ends for subsequent adapter ligation, oxidized and reduced RNA samples were treated with T4 polynucleotide kinase (PNK; 5 *µ*l; NEB M0201S) in 1x T4 PNK Reaction Buffer (NEB), supplemented with SUPERase•In™RNase Inhibitor (Invitrogen), in a final reaction volume of 50 *µ*l. The reaction was incubated at 37 °C for 1 h. RNA was purified as described above. Next, RNA was combined with 0.5 *µ*l of 40 *µ*M RNA adapter /5rAPP/NNNN-TGCTGA-AGATCGGAAGAGCGTCGTG/3inverted-dT/), incubated at 70 °C for 2 min and immediately placed on ice. Subsequently, 2.5 *µ*l of 10x T4 RNA Ligase Reaction Buffer (NEB), 1 *µ*l of SUPERase·In™RNase Inhibitor (Invitrogen), 7.5 *µ*l of 50% PEG 8000 (NEB) and 2 *µ*l of T4 RNA Ligase 2, truncated KQ (NEB M0373S), were added to the reaction mixture. The ligation reaction was incubated at 25 °C for 2 h, followed by 16 °C for 14 h. Next, the reaction was treated with 2 *µ*l of 5’*−*deadenylase (NEB M0331S) at 30 °C for 1 h, followed by the addition of 1 *µ*l of RecJf (NEB M0264S) and incubation at 37 °C for 1 h to remove excess of adapters. The 3’*−*adapter*−*ligated RNA was purified as described above. Reverse transcription (RT) was performed by mixing RNA samples with 1 *µ*l of 2 *µ*M RT primer (5’*−*ACACGACGCTCTTCCGATCT*−*3’) and 1 *µ*l of 10 mM dNTP mix. The mixture was incubated at 70 °C for 2 min to allow primer annealing and immediately placed on ice. Subsequently, 4 *µ*l of 5x Maxima H*−* RT buffer, 0.5 *µ*l of RiboLock RNase Inhibitor, and 1 *µ*l of Maxima H*−* Reverse Transcriptase (Thermo Fisher Scientific) were added. cDNA synthesis was then carried out at 50 °C for 1 h. Excess RT primers were digested by adding 1 *µ*l of Exonuclease I (Exo I; NEB, M0293S) and incubating the reaction at 37 °C for 30 min. The reaction was subsequently quenched with 1 *µ*l of 0.5 M EDTA, followed by RNA hydrolysis through the addition of 2.5 *µ*l of 1 M sodium hydroxide and incubation at 70 °C for 12 min. The reaction was neutralized by adding 2.5 *µ*l of 1 M HCl. The resulting cDNA was purified using Dynabeads MyOne Silane beads (Invitrogen, 37002D) and eluted in 10 *µ*l of nuclease-free water. The purified cDNA was ligated to a 5’ adapter (/5Phos/NNNNNNNNNNAGATCGGAAGAGCACACGTCTG/3SpC3/) using T4 RNA Ligase 1, high concentration (NEB, M0437M), at 25 °C for 16 h. The ligated cDNA was purified using Dynabeads MyOne Silane beads and eluted in 10 *µ*l of nuclease-free water. The purified ligation products were amplified using TruSeq primers and NEBNext Ultra II Q5 Master Mix for 11 PCR cycles, following the manufacturer’s instructions. The resulting PCR products were purified using 0.8x AMPure XP beads and quantified with the Qubit dsDNA HS Assay Kit (Thermo Fisher Scientific). Libraries were subsequently sequenced on an Illumina NextSeq1000 and NexSeq2000 platform using 60bp paired*−*end reads.

### UHPLC–QQQ–MS/MS analysis of DNA and RNA nucleosides

For UHPLC–QQQ–MS/MS analysis, DNA and RNA samples were digested to single nucleosides prior to analysis. DNA was digested using the Nucleoside Digestion Mix (NEB, M0649S) in a total volume of 30 µl containing 1 µl enzyme and 3 µl 10*×* reaction buffer. Digestion was performed at 37 °C for 2 h. RNA was digested in a total volume of 20 µl containing 2 U alkaline phosphatase (CIP), 0.2 U phosphodiesterase I, and 2 U benzonase in 5 mM Tris-HCl (pH 8.0) supplemented with 1 mM MgCl_2_. Reactions were incubated at 37 °C for 2 h. Following digestion, samples were filtered using AcroPrep Advance 96-well Supor filter plates (0.2 µm; Pall Life Sciences) prior to UHPLC–QQQ–MS/MS analysis. UHPLC–QQQ–MS/MS analysis of DNA samples was performed as previously described [29, 30]. For RNA nucleoside quantification,an Agilent 1290 Infinity II equipped with a variable wavelength detector (VWD), coupled to an Agilent Technologies G6490 Triple Quad LC/MS system with electrospray ionization (ESI-MS, Agilent Jetstream), was used. Chromatographic separation was carried out on a Poroshell 120 SB-C8 column (2.7 µm, 2.1 *×* 150 mm; Agilent Technologies) at 35 °C and a flow rate of 0.35 ml/min using water containing 0.0075% formic acid as solvent A and acetonitrile containing 0.0075% formic acid as solvent B. The chromatographic gradient is provided in SI Tab. S1. The mass spectrometer was operated in positive-ion dynamic MRM mode with the following parameters: gas temperature, 120 °C; gas flow, 11 L/min; sheath gas temperature, 280 °C; sheath gas flow, 11 L/min; capillary voltage, 3000 V; nebulizer pressure, 60 psi; cell accelerator voltage, 5 V; high-pressure RF, 100 V; and low-pressure RF, 60 V. The fragmentor voltage was set to 380 V for all analytes. Compound-specific retention times, MRM transitions, collision energies, and acquisition parameters are summarized in SI Tab. S2. Each sample was co-injected with 1 *µ*L of a 0.5 *µ*M stable isotope-labeled internal standard (ISTD) mixture. Data were processed using Agilent MassHunter Quantitative Analysis software (version B07.01) employing the built-in calibration function.

## Data Analysis

### DNA methylation analysis

FASTQ files were adapter-trimmed using Trim Galore v.2.3.0, with an additional removal of 10 nt from both the 5’ and 3’ ends of each read [31]. Alignment was performed using Bismark v0.25.1 with Bowtie2 against the *Arabidopsis thaliana* TAIR10 reference genome (Ensembl Plants release 63), with directional alignment for bisulfite sequencing (BS) and non-directional alignment for DNA-TAPS libraries[32, 33]. PCR duplicates were removed using Bismark’s deduplicate-bismark script. Cytosine methylation levels in CG, CHG, and CHH contexts were extracted using bismark-methylation-extractor with the *−−*CX option. For DNA-TAPS data, Bismark’s unmethylated cytosine counts were interpreted as modified cytosines, whereas for BS data, methylated cytosine counts were retained. DMR callwing was performed with the DSS (v.2.54.0) [34]. Circlular profile plots, circular annotation plot, methylation heatmap and network plot were generated in R using the packages: readr v2.2.0, dplyr v1.2.1, tidyverse v2.0.0. ComplexHeatmap v2.24.1, circlize v0.4.18, grid v4.5.1, svglite v2.2.2, GenomicRanges v1.60.0, rtracklayer v1.68.0, AnnotationDbi v1.70.0, org.At.tair.db v3.21.0, STRINGdb v2.20.0, igraph v2.3.4, tidygraph v1.3.1, ggraph v2.2.2, ggplot2 v4.0.3 and tibble v3.3.1 and data.table v1.18.6 [35–52].

### RNA methylation analysis

FASTQ files were adapter-trimmed using Trim Galore v2.3.0 with an additional removal of 10 nt from the 5’ ends and 4 nt from the 3’ ends of both reads [31]. Alignment was performed using STAR v2.7.10b against the *Arabidopsis thaliana* TAIR10 reference genome and Ensembl Plants release 63 transcriptome. An additional alignment against a custom reference containing one representative sequence for each of the nuclear (5S, 5.8S, 18S, and 25S), mitochondrial (5S, 18S, and 26S), and plastid (4.5S, 5S, 16S, and 23S) rRNA species was performed for detailed rRNA analysis. BAM files were filtered using SAMtools v1.24 to exclude unmapped, secondary, and supplementary alignments. Custom Python scripts were used for additional read deduplication and strand-specific cytosine-to-uracil (C2U) conversion calling, with separate analyses of uniquely mapped (NH=1) and multimapped (NH>1) reads. For multimapped reads, only primary alignments were retained. Duplicate identification considered alignment coordinates, strand, CIGAR, and read sequence. Deduplicated data were used for the main analyses, while non-deduplicated data were used to assess robustness. C2U conversion levels were calculated from strand-specific nucleotide counts and background-corrected using matched pyridine borane-only (PB) controls. Candidate modification sites were identified by pairwise comparisons using Fisher’s exact test with Benjamini-Hochberg FDR correction (FDR *≤* 0.05), a minimum conversion difference of 0.02, and minimum site coverage of 5.

## RESULTS

### Development and optimization of DNA and RNA-TAPS workflows

We previously demonstrated that hpTet3, a truncated variant of murine TET3, enables efficient oxidation of 5mdC and forms the basis of TAPS-based DNA methylation analysis [29, 53]. hpTet3 converts more than 99.9% of 5mdC in CpG contexts and achieves nearly quantitative oxidation in non-CpG sequence contexts. [29] To further enhance oxidation efficiency, particularly in non-CpG contexts, we introduced the T940S substitution corresponding to the previously reported activity-enhancing T1372S mutation in TET2, thereby generating the hpTet3-T940S variant [54].

To evaluate the impact of this substitution, we compared hpTet3 and hpTet3-T940S using M.CviPI-methylated dam^−^/dcm^−^ lambda phage DNA. Following oxidation, pyridine borane treatment, and sequencing-based quantification, both enzymes exhibited comparable oxidation efficiencies, indicating that the substitution of T940S does not substantially alter catalytic activity under the tested conditions (SI Tab. S4). Similarly, UHPLC–QQQ–MS analysis of m^5^C-containing RNA substrates revealed no appreciable differences between hpTet3 and hpTet3-T940S (SI Fig. S1A). Note, all subsequent experiments were performed using hpTet3-T940S.

Having established that hpTet3-T940S retains robust oxidation activity on both DNA and RNA substrates, we next developed a transcriptome-wide RNA-TAPS workflow. We first investigated the activity of hpTet3-T940S toward m^5^C in single-stranded RNA (ssRNA). Using two sequence-matched RNA oligonucleotides containing either one or two m^5^C residues, UHPLC–QQQ–MS analysis revealed efficient oxidative conversion of m^5^C into its higher oxidation products f^5^C and ca^5^C (Fig. 1A). Following 2 h of hpTet3-T940S treatment, residual m^5^C was barely detectable, whereas f^5^C and ca^5^C together accounted for more than 98% of all modified cytosines detected.

**Figure 1.**
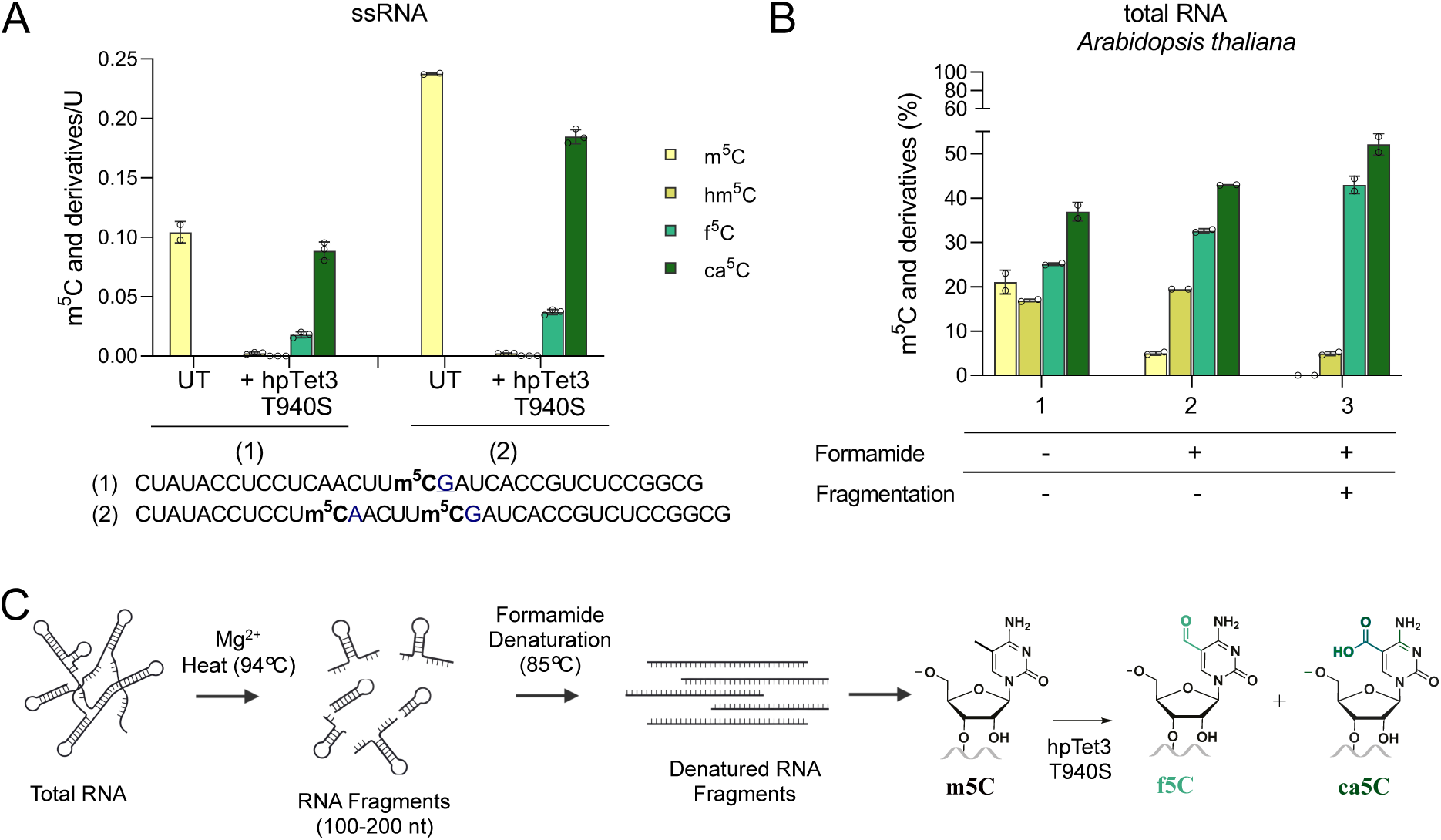
Development and application of RNA-TAPS. **(A)** UHPLC–QQQ–MS analysis of synthetic RNA oligonucleotides containing one (1) or two (2) m^5^C residues before (UT) and after hpTet3-T940S treatment. Relative abundances of m^5^C and its oxidation products hm^5^C, f^5^C, and ca^5^C are shown. The sequences of the synthetic RNA oligonucleotides used in the experiment are indicated below the graph. **(B)** UHPLC–QQQ–MS analysis of total RNA isolated from *Arabidopsis thaliana* under different sample preparation conditions prior to hpTet3-T940S treatment. Relative abundances of m^5^C and its oxidation products hm^5^C, f^5^C, and ca^5^C are shown. Conditions differ with respect to formamide treatment and RNA fragmentation as indicated below the graph. **(C)** Schematic overview of the RNA-TAPS workflow. Total RNA is fragmented, denatured, subjected to hpTet3-T940S-mediated oxidation, and subsequently processed for library preparation and sequencing.

We next evaluated hpTet3-T940S activity on highly structured RNA molecules by applying the same reaction conditions to total RNA isolated from *Arabidopsis thaliana*. Compared to synthetic ssRNA substrates, oxidation efficiencies were substantially reduced, consistent with previous observations that RNA secondary structure can limit TET accessibility and activity [55]. Under these conditions, the combined yield of f^5^C and ca^5^C reached approximately 62%, indicating that a considerable fraction of m^5^C residues remained inaccessible to oxidation (Fig. 1B).

We therefore sought to increase substrate accessibility. Formamide-mediated denaturation prior to oxidation increased the combined abundance of f^5^C and ca^5^C to approximately 75% (Fig. 1B). Because substantial amounts of m^5^C and hm^5^C remained detectable, total RNA was additionally fragmented to approximately 100–200 nt prior to oxidation. This further increased oxidation efficiency, resulting in more than 95% conversion of m^5^C into f^5^C and ca^5^C (Fig. 1B). Finally, we evaluated pyridine borane-mediated reduction of oxidized RNA. Treatment of fragmented and oxidized total RNA with 0.8 M pyridine borane for 14 h at 37 °C resulted in near-complete conversion of both f^5^C and ca^5^C to DHU, with conversion efficiencies exceeding 99% (SI Fig. 1B). Notably, these conversion efficiencies were achieved under comparatively mild reaction conditions and substantially shorter incubation times than previously reported for pyridine borane-based RNA conversion workflows [56–58]. Collectively, these results establish efficient oxidation and reduction conditions for RNA-TAPS and provide the basis for transcriptome-wide profiling of RNA m^5^C methylation (Fig. 1C and SI Fig. S1B).

### Genome-wide methylation profiling by TAPS reveals DNA hypomethylation under heat stress

To demonstrate that enhanced DNA-TAPS accurately captures both CG and non-CG methylation, we applied the method to the genome of *Arabidopsis thaliana*. In contrast to mammals, plants extensively utilize cytosine methylation in CG, CHG, and CHH sequence contexts for genome regulation and stability, providing a stringent benchmark for evaluating context-independent methylation detection. To further assess whether enhanced DNA-TAPS can robustly detect biologically meaningful methylation differences, we analyzed plants grown under standard cultivation conditions (CTR) or exposed to heat stress (HS), a condition previously associated with genome-wide methylation remodeling.

Genomic DNA was first subjected to Tn5-mediated fragmentation and adapter integration, followed by hpTet3-T940S oxidation and pyridine borane conversion (SI Fig. S2A). Conversion efficiencies exceeding 99.9% were confirmed by UHPLC–QQQ–MS/MS (SI Fig. S1C) prior to sequencing. First, we examined methylation patterns in CG, CHG, and CHH sequence contexts across the *Arabidopsis* genome (Fig. 2.A). Consistent with previous bisulfite sequencing studies, methylation levels were highest in pericentromeric regions and reached intermediate levels throughout the chromosome arms [59]. This characteristic pattern was observed in both CTR and HS samples. However, HS samples consistently displayed lower methylation levels than control samples across most chromosomal regions. The reduction appeared less pronounced in pericentromeric regions than in chromosome arms. Next, we investigated methylation profiles across genes (Fig. 2.B) and repetitive elements (Fig. 2.C). Similar to the genome-wide analysis, our enhanced TAPS reproduced methylation patterns previously reported by bisulfite sequencing [59]. For CG methylation, a pronounced decrease was observed at both the transcription start site (TSS) and transcription end site (TES), whereas higher methylation levels were detected across gene bodies and their flanking regions. CG methylation reached approximately 15–18% across gene bodies and decreased to approximately 4–8% at the TSS and TES. In contrast, CHG and CHH methylation levels were substantially lower. CHG methylation averaged approximately 4–5% in flanking regions and 2–3% across gene bodies, while CHH methylation averaged approximately 3–4% in flanking regions and 1–2% across gene bodies. Across all sequence contexts, HS samples exhibited lower methylation levels than control samples. The observed reduction was approximately 3–5 percentage points for CG methylation and approximately 1–2 percentage points for both CHG and CHH methylation (Fig. 2.B). Analysis of repetitive elements revealed substantially higher methylation levels within repetitive sequences than in their flanking regions (Fig. 2.C). Within repetitive elements, methylation levels reached approximately 50% for CG, 20–22% for CHG, and 6–7% for CHH contexts, whereas flanking regions displayed lower methylation levels (CG: *∼*30%, CHG: *∼*12%, CHH: *∼*4.5–5.5%). Heat stress was associated with a pronounced reduction in methylation across repetitive elements, amounting to approximately 10% for CG methylation, 5% for CHG methylation, and up to 2% for CHH methylation. Similar methylation profiles and HS-associated reductions were observed for other classes of repetitive elements, including long terminal repeat (LTR) retrotransposons, long interspersed nuclear elements (LINEs), and rolling-circle (RC) transposable elements (SI Fig. S3 & S4).

**Figure 2.**
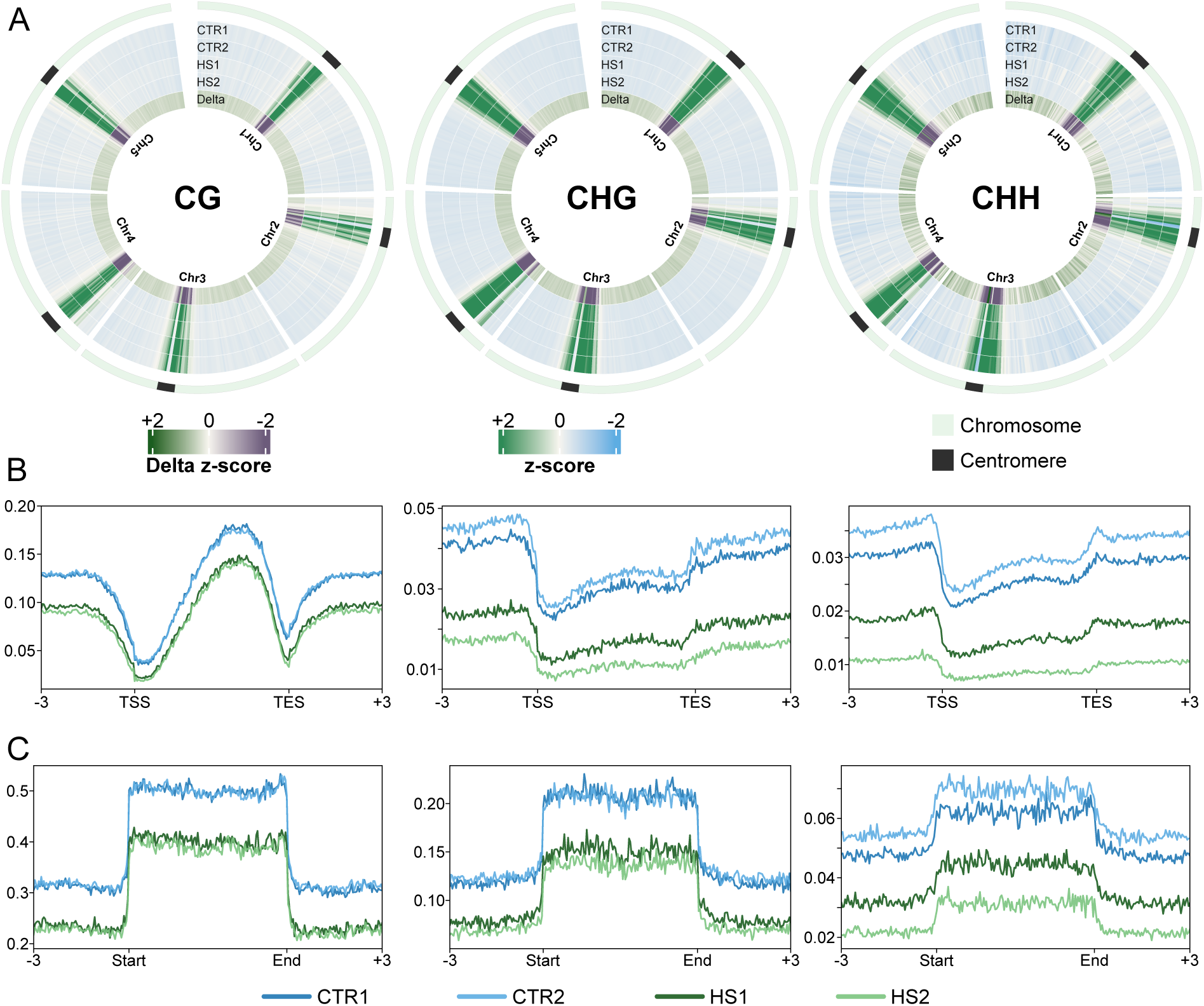
Genome-wide DNA methylation profiles under control and heat-stress conditions. **(A)** Chromosomal distribution of DNA methylation. Circular plots showing the chromosome structure with the centromere in black and z-score methylation levels in CG, CHG, and CHH contexts across the five chromosomes of *A. thaliana*. CTR, control plants; HS, heat-stressed plants; dMeth, z-score of the methylation difference between CTR and HS samples. **(B)** Metagene methylation profiles. DNA methylation levels across genes and flanking regions in control (CTR1, CTR2; blue) and heat-stressed (HS1, HS2; red) plants. TSS, transcription start site; TES, transcription end site. **(C)** Methylation profiles across repetitive elements. DNA methylation levels across repetitive elements and flanking regions in control (CTR1, CTR2; blue) and heat-stressed (HS1, HS2; red) plants.

### Differentially methylated regions under heat stress are associated with regulatory and stress-response pathways

Having demonstrated that enhanced DNA-TAPS accurately captures both CG and non-CG methylation patterns, we next assessed its ability to detect differential methylation associated with environmental perturbation. To this end, we performed DMR calling on control and heat-stressed samples using DSS [34].

In total, we identified 837 DMRs distributed across all five chromosomes, with the vast majority (809) displaying reduced methylation under heat stress and only 28 exhibiting increased methylation (Fig. 3A). This strong predominance of hypomethylated DMRs is consistent with the global reduction in DNA methylation observed under heat stress.

**Figure 3.**
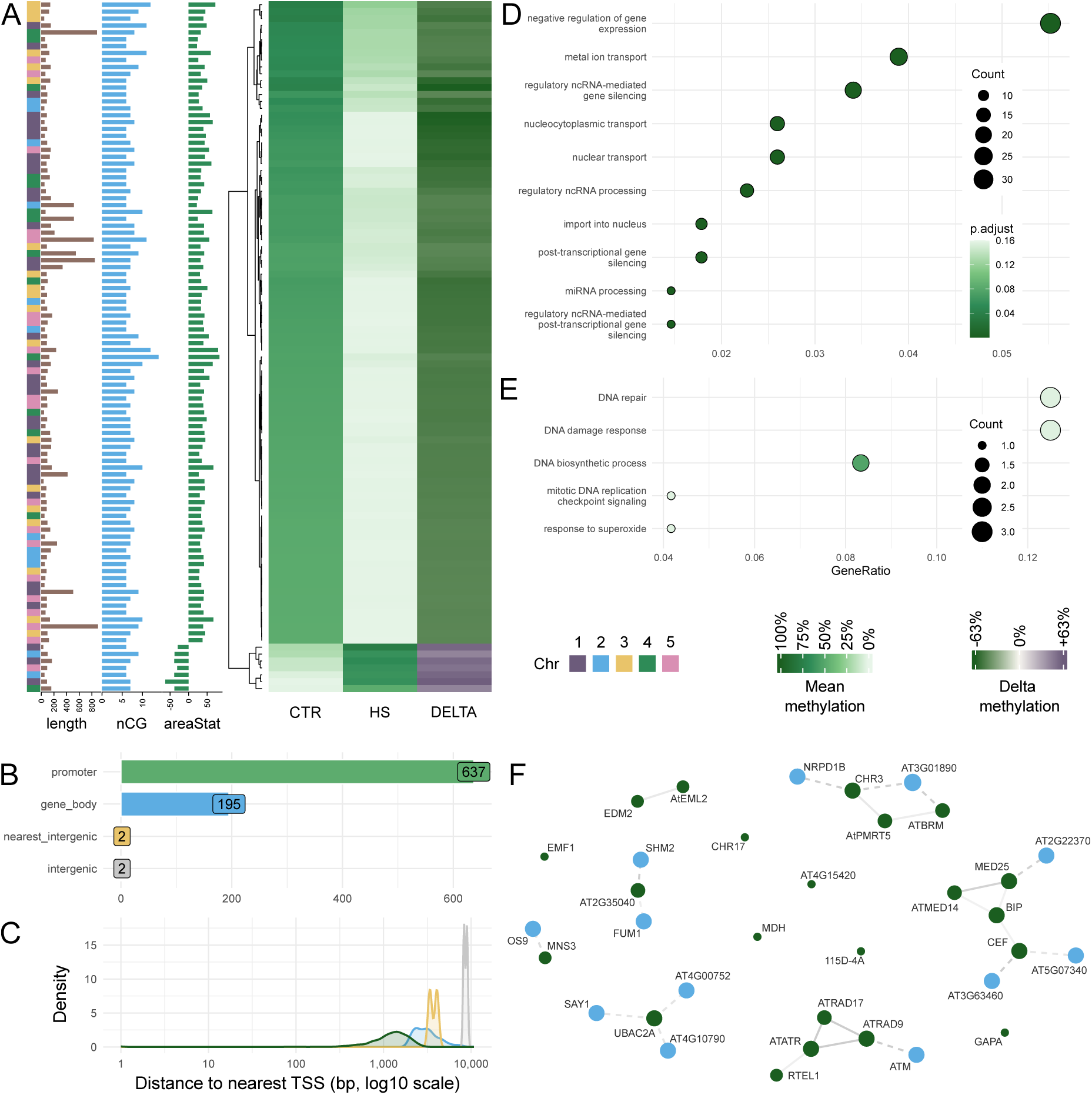
Differentially methylated regions (DMRs) under heat stress. **(A)** Hierarchically clustered heatmap of DMRs showing mean methylation levels within each DMR in control (CTR) and heat-stressed (HS) plants, and the corresponding methylation difference (Δ, CTR*−*HS). DMR length (bp), number of CpGs (nCG), areaStat values, and chromosome assignment are indicated on the left. **(B)** Genomic distribution of DMRs across promoter, gene body, nearest intergenic, and intergenic regions. **(C)** Distribution of distances from DMRs to their nearest transcription start site (TSS). **(D)** Gene Ontology (GO) enrichment analysis of genes associated with DMRs that are hypomethylated under heat stress, based on nearest-gene annotation. **(E)** GO enrichment analysis of genes associated with DMRs that are hypermethylated under heat stress, based on nearest-gene annotation. Dot size represents the number of genes associated with each GO term, and color indicates the adjusted *P*-value. **(F)** STRING protein–protein interaction network of stress-related genes associated with hypomethylated DMRs and identified through GO terms containing the keywords stress, shock, heat, cold, or temperature. Green nodes represent DMR-associated genes, whereas blue nodes indicate interacting partners added by STRING.

The majority of DMRs were located within promoter regions (637), whereas 196 DMRs were assigned to gene bodies and only four to intergenic regions (Fig. 3B). Consistent with this distribution, most DMRs were located in close proximity to annotated genes, indicating that heat stress-induced methylation changes preferentially occur within gene-associated regulatory regions rather than in distal intergenic regions (Fig. 3C). Next, we annotated all DMRs to their nearest gene and performed GO enrichment analyses separately for genes associated with hypo- and hypermethylated DMRs under heat stress (Fig. 3D,E). Genes associated with hypomethylated DMRs exhibited significant enrichment for processes related to gene regulation, including ncRNA-mediated gene silencing, post-transcriptional gene silencing, miRNA processing, and the negative regulation of gene expression. In addition, genes involved in nuclear and nucleocytoplasmic transport were significantly overrepresented (Fig. 3D). Together, these analyses indicate that DMRs identified by DNA-TAPS are preferentially associated with genes involved in RNA-mediated regulatory pathways and nucleocytoplasmic transport. In contrast, genes associated with hypermethylated DMRs represented a substantially smaller gene set and showed enrichment for DNA repair, DNA damage response, DNA biosynthesis, mitotic DNA replication checkpoint signaling, and the response to superoxide (Fig. 3E).

To further explore the functional relationships among genes associated with hypomethylated DMRs, we constructed a STRING interaction network using genes linked to stress-related GO categories (Fig. 3F). The resulting network comprised several interconnected modules associated with genome maintenance, chromatin regulation, RNA-directed pathways, and cellular proteostasis. Representative genes included *ATM*, *ATR*, *NRPD1B*, *ATBRM*, and the ER-resident chaperone *BIP*. Together, these analyses demonstrate that DNA-TAPS identifies biologically meaningful methylation changes associated with established stress-responsive pathways.

### RNA-TAPS recapitulates known m^5^C profiles and identifies differential RNA methylation under heat stress

With our established efficient oxidation and conversion conditions for RNA-TAPS in hand, we next evaluated its performance for transcriptome-wide m^5^C detection in *Arabidopsis thaliana*. To this end, total RNA from control and heat-stressed plants was subjected to RNA-TAPS (SI Fig. S2B) and analyzed for m^5^C methylation across coding and non-coding RNAs.

Several m^5^C sites have previously been described in *Arabidopsis* rRNAs [60] and therefore provide an ideal benchmark for assessing the performance of the method. Consistent with previous reports, RNA-TAPS recovered all known m^5^C sites in nuclear 25S rRNA, plastid 23S and 16S rRNAs, as well as mitochondrial 26S and 18S rRNAs (Fig. 4A).

**Figure 4.**
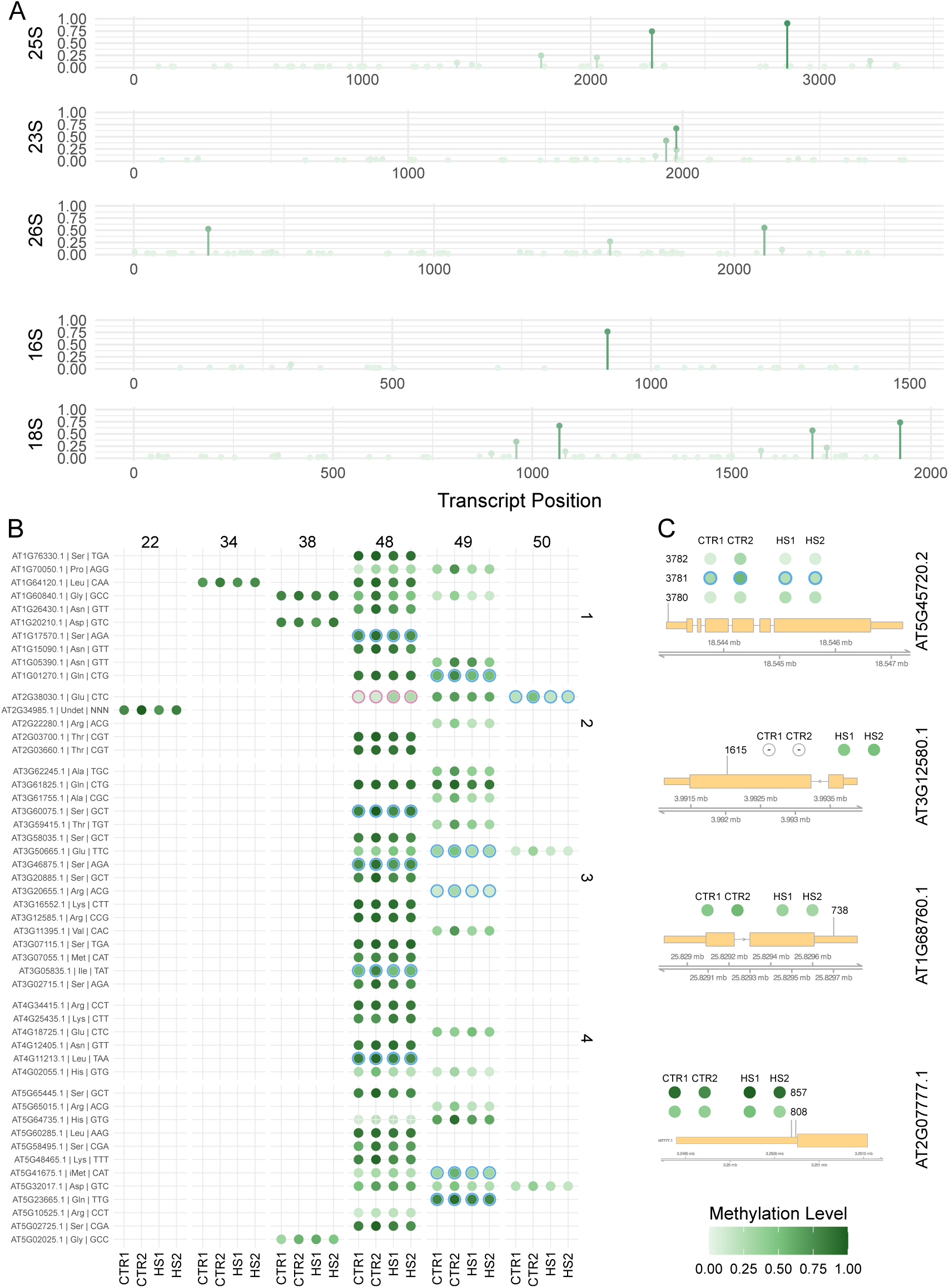
RNA m^5^C methylation landscape and differential RNA methylation under heat stress. **(A)** Methylation profiles of *Arabidopsis thaliana* rRNAs. Bars represent individual high-confidence m^5^C sites, with bar height and color intensity corresponding to methylation levels. The x-axis indicates cytosine positions within each rRNA species. Only rRNAs containing at least one detected m^5^C site are shown. **(B)** Transcriptome-wide overview of tRNA m^5^C sites grouped by amino acid and anticodon. Columns correspond to biological replicates from control (CTR1, CTR2) and heat-stressed plants (HS1, HS2). The upper x-axis indicates structurally annotated cytosine positions within mature tRNAs. Dot color intensity reflects methylation levels, whereas red and blue circles indicate significantly hyper- and hypomethylated differentially methylated loci (DMLs), respectively. **(C)** Representative mRNA m^5^C sites detected by RNA-TAPS. Transcript structures are shown with untranslated regions, exons, and introns indicated schematically. Grey vertical lines mark methylated cytosines, and numbers indicate transcript coordinates. Dot color intensity represents methylation levels across biological replicates, while red and blue circles denote significantly hyper- and hypomethylated DMLs, respectively.

In addition to all previously reported sites, RNA-TAPS identified several candidate m^5^C sites in nuclear, plastid, and mitochondrial rRNAs (Fig. 4A; SI Table S5; SI Fig. S6). Four additional sites with methylation frequencies above 10% were detected in nuclear 25S rRNA, while an additional candidate site was identified in plastid 23S rRNA. Mitochondrial rRNAs exhibited the most extensive m^5^C methylation patterns, including several newly identified candidate sites with methylation frequencies exceeding 10%. Notably, C1068 and C1923 in mitochondrial 18S rRNA reached methylation levels of up to 67% and 74%, respectively.

Importantly, all previously reported as well as newly identified candidate m^5^C sites were reproducibly detected across biological replicates under both control and heat-stress conditions, indicating high technical robustness and largely stable rRNA methylation patterns.

Notably, no m^5^C sites were detected in nuclear 5.8S and 5S rRNAs, plastid 4.5S and 5S rRNAs, or mitochondrial 5S rRNA, for which m^5^C modifications have not been reported, demonstrating the high specificity of the approach.

We next investigated m^5^C methylation in tRNAs by projecting modified cytosines onto the canonical tRNA secondary structure and grouping individual tRNAs by amino acid and anticodon identity (Fig. 4B). The corresponding sequence-based annotation is provided in SI Fig. S7.

Consistent with previous studies, tRNA m^5^C sites were strongly enriched at conserved structural positions, most prominently C34, C38, C48, C49, and C50 (Fig. 4B). These sites were highly reproducible across biological replicates and generally exhibited moderate to high methylation levels. Additionally, C22 was identified as a novel candidate site corresponding to a predicted tRNA with no unambiguous amino acid or codon assignment.

To identify heat-stress-responsive RNA methylation events, we performed differential methylation analysis using DSS on background-corrected RNA-TAPS conversion rates. Although several significantly differentially methylated loci (DMLs) were identified, most tRNA m^5^C sites remained unchanged between conditions. Hypomethylated DMLs were more frequent than hypermethylated DMLs, although the overall tRNA methylation landscape remained largely stable under heat stress.

Having established that RNA-TAPS faithfully recovers known m^5^C sites in structural RNAs, we next examined m^5^C methylation in mRNAs (Fig. 4C). In total, 16 high-confidence m^5^C sites were detected across 11 transcripts (SI Tab. S7 and Fig. S9). Ten sites were located in seven nuclear-encoded transcripts, whereas six sites were detected in four plastid-encoded transcripts. Given that libraries were generated from total RNA, sequencing coverage was predominantly allocated to highly abundant rRNAs and tRNAs.

The identified m^5^C sites were distributed across transcripts involved in photosynthesis, ATP-dependent cellular processes, oxidative stress adaptation, and heat-stress responses. Particularly noteworthy were the heat-inducible transcripts *HSP70-4* and *HSP90.1*, which contained reproducible m^5^C sites and were detected exclusively under heat-stress conditions. The m^5^C site in *HSP70-4* was reproducibly detected in both heat-stressed biological replicates, exhibiting methylation frequencies of 45.5% and 51.5%.

Differential methylation analysis classified three of the 16 m^5^C sites as differentially methylated. The site in *AT1G29930.1* (*CAB1* ) was identified as a hypo-DML, whereas one site each in *AT5G45720.2* and *ATCG00120.1* (*atpA*) was classified as a hyper-DML. The remaining 13 sites did not show significant methylation differences between control and heat-stressed plants. Together, these findings indicate that, in contrast to the extensive DNA methylation changes observed under heat stress, RNA m^5^C profiles remained largely stable under the conditions examined

### RNA-TAPS preserves quantitative transcriptome information

Because RNA-TAPS relies on comparatively mild oxidation and conversion conditions, we next assessed whether RNA-TAPS libraries retain quantitative transcript abundance information suitable for gene expression analysis. To this end, we compared transcriptomes generated from untreated RNA, pyridine borane-treated RNA, and RNA-TAPS libraries prepared from the same biological samples.

A total of 20,663 genes were detected across all samples, of which 642 were significantly downregulated and 499 significantly upregulated under heat stress based on our significance thresholds of absolute log_2_ fold change *≥* 1.2 and adjusted *P*-value *≤* 0.01. (Fig. 5A & SI Fig. S5B)

**Figure 5.**
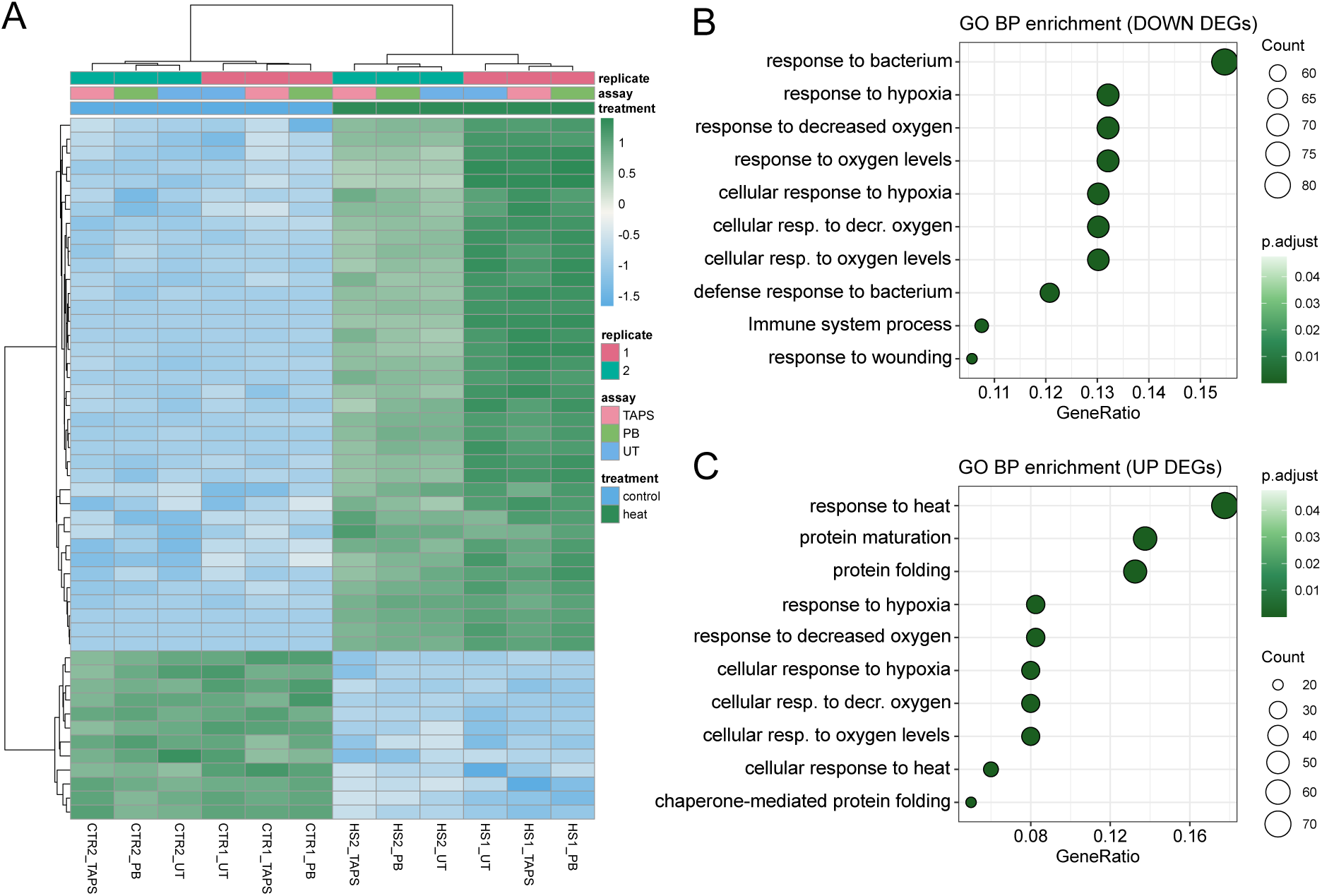
Transcriptome profiling from RNA-TAPS libraries reveals a robust heat-stress response. **(A)** Hierarchically clustered heatmap showing the 50 most significantly differentially expressed genes (DEGs) between control (CTR) and heat-stressed (HS) plants. Gene expression values were variance-stabilized and scaled by gene. Sample annotations indicate biological replicate, library type (UT, untreated; PB, pyridine borane-only), and treatment condition. Samples cluster primarily according to biological condition rather than library preparation method, demonstrating that RNA-TAPS preserves biologically meaningful transcript abundance information. **(B)** Gene Ontology (GO) biological process enrichment analysis of significantly downregulated genes under heat stress. Enriched terms include responses to bacteria, wounding, hypoxia, and oxygen availability. **(C)** GO biological process enrichment analysis of significantly upregulated genes under heat stress. Enriched terms include response to heat, protein maturation, protein folding, and chaperone-mediated protein folding. Dot size represents the number of genes associated with each GO term, whereas color indicates the adjusted *P*-value.

Samples clustered primarily according to biological condition rather than library preparation method, clearly separating control and heat-stressed plants (Fig. 5A). Importantly, untreated RNA, pyridine borane-treated RNA, and RNA-TAPS libraries derived from the same biological replicate exhibited highly similar expression profiles, demonstrating that RNA-TAPS preserves quantitative transcript abundance information and supports robust differential gene expression analysis. (5A & SI Fig. S5A

Gene Ontology analysis further confirmed that RNA-TAPS captures biologically meaningful transcriptional responses (Fig. 5B,C). Downregulated genes were enriched for pathways associated with defense responses, wounding, and hypoxia, whereas upregulated genes showed strong enrichment for canonical heat-stress processes, including response to heat, protein folding, protein maturation, and chaperone-mediated protein folding. These findings are consistent with the established transcriptional response of *Arabidopsis* to heat stress and further support the suitability of RNA-TAPS libraries for quantitative transcriptome analysis.

Together, these results demonstrate that RNA-TAPS enables simultaneous analysis of RNA methylation and gene expression from the same sequencing library without compromising transcriptome integrity.

## DISCUSSION

### Enhanced DNA-TAPS enables quantitative profiling of CG and non-CG methylation

Here, we present enhanced TAPS workflows for quantitative cytosine methylation profiling in both DNA and RNA.

For DNA, enhanced DNA-TAPS accurately recapitulated established *Arabidopsis* methylation patterns across CG, CHG, and CHH sequence contexts. Importantly, the method quantitatively detected methylation in both CpG and non-CpG contexts without requiring context-specific optimization. Because non-CpG methylation constitutes a major fraction of the *Arabidopsis* methylome, these data establish enhanced DNA-TAPS as a robust alternative to bisulfite sequencing for context-independent methylation profiling.

The ability to accurately quantify methylation across diverse sequence contexts is particularly important in plants, where CG, CHG, and CHH methylation contribute to genome regulation, transposon silencing, and genome stability. Beyond plants, substantial levels of non-CpG methylation have also been reported in mammalian neurons, pluripotent stem cells, and other specialized cell types. Enhanced DNA-TAPS therefore extends the applicability of TAPS to biological systems with complex methylation landscapes in which accurate detection of both CpG and non-CpG methylation is required.

In addition to its context-independent methylation profiling capabilities, enhanced DNA-TAPS avoids the extensive nucleic acid degradation and loss of sequence complexity associated with bisulfite treatment. The mild conversion chemistry preserves long DNA molecules while maintaining sequence complexity, facilitating the analysis of repetitive genomic regions and compatibility with long-read sequencing approaches. This may be particularly relevant for repetitive elements, where non-CpG methylation contributes to genome regulation and transposon silencing. Consistent with this notion, we observed substantial CHG and CHH methylation across multiple classes of repetitive elements in the *Arabidopsis* genome. Enhanced DNA-TAPS may therefore facilitate high-resolution analyses of the contribution of non-CpG methylation to the regulation of repetitive genomic regions.

### Heat stress induces widespread DNA hypomethylation

Using our enhanced DNA-TAPS, we observed a pronounced reduction in DNA methylation across the *Arabidopsis* genome in response to heat stress. This effect was evident at the global level and was further reflected by the strong predominance of hypomethylated DMRs, which accounted for more than 96% of all detected methylation changes. In addition, most DMRs were located within promoter regions and in close proximity to annotated genes, suggesting that heat stress-induced methylation remodeling preferentially affects gene-associated regulatory regions. Our findings are consistent with previous studies reporting heat stress-associated DNA demethylation in *Arabidopsis*. Most notably, Korotko and colleagues observed widespread losses of DNA methylation following heat exposure and proposed that DNA demethylation forms part of the epigenetic response to elevated temperature [61]. Similar observations have been made in other plant species, although the extent, genomic localization, and stability of methylation changes appear to depend strongly on species, developmental stage, tissue type, and stress regime [62]. The observation that more than 96% of all DMRs were hypomethylated supports previous reports that heat stress is accompanied by widespread DNA methylation loss. Notably, this effect was observed across chromosomes, gene-associated regions, and repetitive elements, indicating broad methylome remodeling rather than isolated locus-specific changes. Furthermore, recovery of previously described heat stress-associated methylation patterns supports the accuracy of enhanced DNA-TAPS and demonstrates its applicability for the detection of biologically meaningful methylation changes.

### RNA-TAPS enables robust transcriptome-wide m5C profiling

A major challenge in epitranscriptomics remains the reliable identification of genuine m^5^C sites. This challenge is particularly evident for mRNAs, where published site catalogues often exhibit limited overlap and substantial variability between studies, raising concerns regarding false-positive site detection and methodological artefacts.

RNA-TAPS successfully recovered all previously described *Arabidopsis* rRNA m^5^C sites and faithfully reproduced the established tRNA methylation landscape. In addition, several reproducible candidate sites were identified in rRNAs and mRNAs. Importantly, all candidate sites were consistently detected across biological replicates, supporting the robustness and specificity of the approach.

Only 16 high-confidence mRNA m^5^C sites fulfilled our filtering criteria. Although this number is lower than reported in some previous studies, our analysis incorporated biological replication, background correction, and multiple-testing correction, thereby favoring specificity over sensitivity. Furthermore, libraries were generated from total RNA, resulting in sequencing depth being predominantly allocated to highly abundant structural RNAs. Consequently, additional low-abundance mRNA m^5^C sites may have remained below detection thresholds.

Although only 16 high-confidence mRNA m^5^C sites fulfilled our filtering criteria, several of the identified sites were located in biologically relevant transcripts, including the heat-inducible genes *HSP70-4* and *HSP90.1*. These sites were reproducibly detected across biological replicates despite the limited mRNA coverage inherent to total RNA libraries, supporting the robustness of the approach. We therefore anticipate that RNA-TAPS may provide a valuable orthogonal approach for m^5^C detection and validation.

Interestingly, in contrast to the extensive DNA methylation changes observed under heat stress, RNA m^5^C profiles remained largely stable under the conditions examined. Although a limited number of differentially methylated RNA loci were identified, most rRNA, tRNA, and mRNA methylation sites did not exhibit significant changes between conditions. These observations suggest that heat stress-associated DNA hypomethylation is not accompanied by comparably widespread remodeling of RNA m^5^C.

### RNA-TAPS preserves transcriptome information

A major limitation of RNA bisulfite sequencing is the degradation and sequence distortion introduced by bisulfite treatment. In contrast, RNA-TAPS relies on substantially milder oxidation and conversion conditions.

Consistent with this expectation, untreated RNA, pyridine borane-treated RNA, and RNA-TAPS libraries clustered according to biological condition rather than library preparation workflow. Furthermore, RNA-TAPS libraries faithfully recovered the canonical *Arabidopsis* heat-stress response, including strong induction of heat-shock and protein-folding pathways. These observations demonstrate that the RNA-TAPS workflow preserves biologically meaningful transcript abundance information despite the enzymatic and chemical conversion steps required for m^5^C detection.

The ability to simultaneously quantify RNA methylation and gene expression from the same sequencing library represents an important practical advantage over bisulfite-based workflows. Rather than requiring separate datasets for transcriptome and epitranscriptome analyses, RNA-TAPS enables both layers of information to be obtained within a single experimental framework. This capability may be particularly valuable for studies investigating dynamic relationships between RNA methylation, gene expression, cellular stress responses, differentiation, and disease-associated regulatory processes.

## CONCLUSION

We developed enhanced TAPS workflows for quantitative cytosine methylation profiling in both DNA and RNA. Enhanced DNA-TAPS accurately recapitulated established *Arabidopsis* methylation patterns across CG, CHG, and CHH sequence contexts and enabled robust detection of heat stress-associated methylation remodeling. RNA-TAPS successfully recovered known rRNA and tRNA m^5^C sites, identified additional candidate methylation sites in rRNAs and mRNAs, and revealed that RNA m^5^C profiles remain largely stable under conditions that induce widespread DNA hypomethylation. Importantly, RNA-TAPS preserved biologically meaningful transcript abundance information, enabling simultaneous analysis of RNA methylation and gene expression from the same sequencing library. Together, these findings establish enhanced DNA-TAPS and RNA-TAPS as complementary tools for integrated epigenetic and epitranscriptomic analyses and provide a framework for studying cytosine methylation across DNA and RNA within a common chemical platform.

## Supporting information

SI_RNA-TAPS_pipeline

## ACKNOWLEDGEMENTS

This work was supported by the Deutsche Forschungsgemeinschaft (DFG) through Collaborative Research Centre CRC 1309 (Project ID 325871075), by the BMFTR Cluster4Future program Cluster for Nucleic Acid Therapeutics Munich (CNATM; Project ID 03ZU1201AA) and the European Community via the EFRE RNA Valley. Funded by the European Union (ERC, RFrag, 101265008). Views and opinions expressed are however those of the author(s) only and do not necessarily reflect those of the European Union or the European Research Council. Neither the European Union nor the granting authority can be held responsible for them. We thank Ferdinand von Meyenn (ETH Zurich) for generously providing pre-loaded Tn5 transposomes used in this study. We further thank the Laboratory for Functional Genome Analysis (LAFUGA) at the Gene Center of LMU Munich for sequencing support and Kerstin Kurz for her valuable support with UHPLC-QQQ-MS/MS measurements. We thank Tatjana Kleine for providing *Arabidopsis thaliana* ecotype Col-0 seeds and Markus Müller for his expertise and assistance with the cultivation of *Arabidopsis thaliana*.

## Data availability

All sequencing datasets generated and analyzed during this study have been deposited in the NCBI Gene Expression Omnibus (GEO) and are publicly available under accession number GSE358966. All data supporting the findings of this study are available within the article, its Supplementary Information files, or from the corresponding author upon reasonable request.

## AI Statement

Microsoft Copilot was used to improve language, grammar, and readability of the manuscript. GitHub Copilot was used during code development to assist with script optimization, code completion, and the generation of code comments. The authors take full responsibility for the scientific content, analyses, interpretations, and conclusions presented in this manuscript.

