## Supplementary_Information for "Enhanced Tet-assisted Pyridine Borane Sequencing enables quantitative 5-methylcytosine profiling in DNA and RNA"

**Correspondence:** p.giehr@lmu.de **Correspondence:** Hanife.Sahin@cup.uni-muenchen.de


#### S1 Supplementary Methods

**Table S1:** LC gradient program.

| Time (min) | A (%) | B (%) | Flow (mL/min) | Max. Pressure Limit (bar) |
| --- | --- | --- | --- | --- |
| 0.0 | 100 | 0 | 0.35 | 600 |
| 1.2 | 100 | 0 | 0.35 | 600 |
| 6.2 | 95 | 5 | 0.35 | 600 |
| 7.5 | 20 | 80 | 0.35 | 600 |
| 9.5 | 20 | 80 | 0.35 | 600 |
| 10.0 | 100 | 0 | 0.35 | 600 |
| 12.5 | 100 | 0 | 0.35 | 600 |

**Table S2:** Compound-dependent LC-MS/MS-parameters. Rt: retention time CE: collision energy; CAV: collision cell accelerator voltage.

| **Compound** | Precursor ion | MS1 res. | Product ion | MS2 res. | Rt (min) | CE (V) | CAV (V) | Polarity |
| --- | --- | --- | --- | --- | --- | --- | --- | --- |
| **A** | 268.1 | Wide | 136.1 | Unit | 6.2 | 16 | 5 | Positive |
| $[^{13}\mathbf{C}_{10}]$**-A ISTD** | 278.1 | Wide | 141.1 | Unit | 6.2 | 16 | 5 | Positive |
| **C** | 244.0 | Wide | 112.1 | Unit | 1.6 | 8 | 5 | Positive |
| $[^{13}\mathbf{C}_{9}]$**-C ISTD** | 253.0 | Wide | 116.1 | Unit | 1.6 | 8 | 5 | Positive |
| **ca5C** | 288.0 | Wide | 156.0 | Unit | 2.2 | 10 | 5 | Positive |
| $[^{15}\mathbf{N}_{3}]$**-ca5C ISTD** | 291.0 | Wide | 159.0 | Unit | 2.2 | 10 | 5 | Positive |
| **DHU** | 247.1 | Wide | 115.0 | Unit | 1.7 | 3 | 5 | Positive |
| **f5C** | 272.0 | Wide | 140.0 | Unit | 5.0 | 10 | 5 | Positive |
| $[^{15}\mathbf{N}_{3}]$**-f5C ISTD** | 275.0 | Wide | 143.0 | Unit | 5.0 | 10 | 5 | Positive |
| **G** | 284.1 | Wide | 152.1 | Unit | 4.8 | 10 | 5 | Positive |
| $[^{13}\mathbf{C}_{10}]$**-G ISTD** | 294.1 | Wide | 157.1 | Unit | 4.8 | 10 | 5 | Positive |
| **hm5C** | 274.1 | Wide | 142.0 | Unit | 1.7 | 8 | 5 | Positive |
| $[^{15}\mathbf{N}_{3}]$**-hm5C ISTD** | 277.1 | Wide | 145.0 | Unit | 1.7 | 8 | 5 | Positive |
| **m5C** | 258.1 | Wide | 126.1 | Unit | 2.1 | 10 | 5 | Positive |
| $[^{15}\mathbf{N}_{3}]$**-m5C ISTD** | 261.1 | Wide | 129.2 | Unit | 2.1 | 10 | 5 | Positive |
| **U** | 245.1 | Wide | 113.1 | Unit | 2.6 | 5 | 5 | Positive |
| $[^{13}\mathbf{C}_{9}]$**-U ISTD** | 254.1 | Wide | 117.1 | Unit | 2.6 | 5 | 5 | Positive |

##### S1.1 General information and instruments for nucleosides and phosphoramidites

Reagents were purchased from commercial suppliers and used without further purification unless otherwise stated. Anhydrous solvents, stored under inert atmosphere, were also purchased. All reactions involving air/moisture sensitive reagents/intermediates were performed under inert atmosphere using oven-dried glassware. Routine $^{1}$H NMR, $^{13}$C{$^{1}$H} NMR and $^{31}$P{$^{1}$H} NMR spectra were recorded on a Bruker Ascend 400 spectrometer (400 MHz for $^{1}$H NMR, 100 MHz for $^{13}$C NMR and 162 MHz for $^{31}$P NMR), Bruker Ascend 500 spectrometer (500 MHz for $^{1}$H NMR, 125 MHz for $^{13}$C NMR and 202 MHz for $^{31}$P NMR) or Bruker ARX 600 spectrometer (600 MHz for $^{1}$H NMR, 150 MHz for $^{13}$C NMR and 243 MHz for $^{31}$P NMR). Deuterated solvents used are indicated in the characterization and chemical shifts

($\delta$) are reported in ppm. Residual solvent peaks were used as reference. All NMR $J$ values are given in Hz. COSY, HMQC and HMBC NMR experiments were recorded to help with the assignment of $^{1}H$ and $^{13}C$ signals. NMR spectra were analyzed using MestReNova software version 10.0. High Resolution Mass Spectra (HRMS) were measured on a Thermo Finnigan LTQ-FT with ESI as ionization mode. IR spectra were recorded on a Perkin-Elmer Spectrum BX II FT-IR instrument or Shimadzu IRSpirit FT-IR instrument. Both equipped with an ATR accessory. Column chromatography was performed with technical grade silica gel, 40–63 $\mu$m particle size. Reaction progress was monitored by Thin Layer Chromatography (TLC) analysis on silica gel 60 F254 and stained with *para*-anisaldehyde, potassium permanganate or ninhydrin solution. Inverted thymidine phoshoramidate was prepared according to the published procedure and in accordance with the published analytical data.[1]

#### S1.2 Synthesis of adenosine cap

##### S1.2.1 Synthesis of N-(9-((2R,3R,4S,5R)-5-((bis(4-methoxyphenyl)(phenyl)methoxy)methyl)-3,4- dihydroxytetrahydrofuran-2-yl)-9H-purin-6-yl)benzamide2

*N*-benzoyl adenosine (1.5 g, 4.04 mmol) was dissolved in dry pyridine (10 mL) and DMTr-Cl (1.64 g, 1.2 eq) was added in one portion. The reaction mixture was stirred at room temperature overnight under the inert atmosphere. After the completion of the reaction, the solution was diluted with water and extracted with EtOAc. Combined organic phases were dried over sodium sulphate and evaporated to dryness. Column chromatography afforded the product sf off-white foam. Mobile phase *n*-hex/EtOAc (1:1). Yield 1.869 g (68 %). $^{1}H$ NMR (500 MHz, Acetone) $\delta$ 10.16 (s, 1H), 8.57–8.52 (m, 1H), 8.46 (s, 1H), 8.07 (d, $J$ = 7.7 Hz, 2H), 7.61–7.52 (m, 1H), 7.46 (ddd, $J$ = 7.4, 4.1, 2.8 Hz, 4H), 7.39–7.28 (m, 4H), 7.23 (t, $J$ = 7.6 Hz, 2H), 7.19–7.12 (m, 1H), 6.87–6.72 (m, 4H), 6.20 (d, $J$ = 4.7 Hz, 1H), 5.41 (s, 1H), 5.03 (t, $J$ = 5.0 Hz, 1H), 4.81 (s, 1H), 4.62 (t, $J$ = 5.0 Hz, 1H), 4.29 (q, $J$ = 4.4 Hz, 1H), 3.72 (d, $J$ = 1.1 Hz, 6H), 3.47–3.39 (m, 2H). $^{13}C$ NMR (126 MHz, Acetone) $\delta$ 170.88, 159.43, 150.41, 145.92, 143.62, 136.69, 136.64, 133.14, 130.83, 130.82, 129.25, 129.04, 128.88, 128.47, 127.44, 125.35, 124.53, 113.78, 89.84, 86.92, 84.84, 74.75, 71.88, 64.53, 60.47, 55.43, 54.91. HRMS calcd. for $C_{38}H_{36}N_5O_7$, $[MH^+]$ 674,2609 (calcd.), 674,2605 (found).

##### S1.2.2 Synthesis of N6,N6, 2´,3´-O-tetrabenzoyladenosine (2)2

To a solution of 5$'$-*O*-4,4$'$-dimethoxytrityl-$N^6$-benzoyladensone (1.169 g, 1.735 mmol) in pyridine (10 mL) was added benzoyl chloride (0.7 mL, 3.6 equiv.) dropwise via a syringe over 30 min, and the mixture was stirred overnight under argon. Methanol (2 mL) was added to quench the reaction, and the solvent was removed under reduced pressure. The residue was dissolved in dichloromethane (100 mL). The solution was washed with 5% $NaHCO_3$ solution followed by brine and dried ($MgSO_4$). After evaporation of the solvent under reduced pressure and co-evaporation with toluene (2×40 mL), the residue was dissolved in dichloromethane (50 mL). *p*-Toluenesulfonic acid monohydrate (395 mg g, 1.2 equiv.) was added, and the mixture was stirred at rt for 1 h. The reaction mixture was then diluted with dichloromethane (120 mL), and the solution was washed with 5% $NaHCO_3$ solution followed by brine and dried ($MgSO_4$). After evaporation of the solvent under reduced pressure, the product was purified by silica gel chromatography, mobile phase *n*-hex/EtOAC 1:1. Yield (1.6 g, 80%) as a white foam. $^{1}H$ NMR (500 MHz, DMSO) $\delta$ 8.95 (s, 1H), 8.74 (s, 1H), 8.04–7.93 (m, 2H), 7.84–7.76 (m, 6H), 7.72–7.65 (m, 1H), 7.65–7.56 (m, 4H), 7.49 (dt, $J$ = 22.7, 7.7 Hz, 7H), 7.41 (t, $J$ = 7.7 Hz, 2H), 6.68 (d, $J$ = 5.9 Hz, 1H), 6.33 (t, $J$ = 5.8 Hz, 1H), 5.98 (dd, $J$ = 5.7, 3.6 Hz, 1H), 5.45 (d, $J$ = 6.1 Hz, 1H), 4.57 (q, $J$ = 3.7 Hz, 1H), 3.93–3.73 (m, 2H). $^{13}C$ NMR (126 MHz, DMSO) $\delta$ 172.00, 164.77, 164.37, 152.60, 152.03, 151.12, 145.68, 133.94, 133.88, 133.43, 133.39, 129.35, 129.27, 129.25, 129.07, 129.03, 128.83, 128.74, 128.71, 128.53, 128.23, 127.23, 86.06, 83.79, 73.68, 71.84, 60.84. HRMS calcd. for $C_{38}H_{29}N_5O_8$, $[MNa^+]$ 706.1914 (calcd.), 706.1916 (found).

##### S1.2.3 Synthesis of N6,N6,2´,3´-O-tetrabenzoyladenosine 5´-H-phosphonate triethylamine salt (3)2

To a solution of **2** (0.32 g, 0.439 mmol) in pyridine (3 mL) at 0 °C was added diphenyl phosphite (0.25 mL, 3.0 equiv.) and the mixture was stirred for 30 min at rt under argon. Then triethylamine/water (1 mL, 1:1, v/v) was added to quench the reaction, and the mixture was stirred for additional 30 min. After evaporation of the solvent under reduced pressure and co-evaporation with toluene (2×5 mL), the residue was dissolved in dichloromethane (10 mL), washed with 5% $NaHCO_3$ solution followed by brine and dried ($MgSO_4$). After evaporation of the solvent under reduced pressure, the product was purified by silica gel chromatography, eluting with 10 % methanol in dichloromethane, to give **3** (297 mg, 80%) as a white foam. $^1H$ NMR (500 MHz, DMSO) $\delta$ 10.58 (s, 1H), 10.06 (s, 1H), 9.40–9.34 (m, 2H), 9.13 (ddt, $J$ = 18.1, 6.8, 1.3 Hz, 6H), 9.08–9.02 (m, 1H), 8.99–8.92 (m, 3H), 8.92–8.86 (m, 2H), 8.85–8.80 (m, 5H), 8.78–8.73 (m, 2H), 8.67–8.58 (m, 2H), 8.42 (dq, $J$ = 7.7, 1.2 Hz, 2H), 8.35 (tq, $J$ = 7.5, 1.0 Hz, 1H), 8.03 (d, $J$ = 6.1 Hz, 1H), 7.66 (t, $J$ = 5.9 Hz, 1H), 7.34 (dd, $J$ = 5.5, 3.1 Hz, 1H), 6.06 (q, $J$ = 3.4 Hz, 1H), 5.44 (dddd, $J$ = 34.5, 11.4, 7.7, 3.6 Hz, 2H), 4.31 (q, $J$ = 7.2 Hz, 12H), 2.49 (t, $J$ = 7.3 Hz, 18H). $^{13}C$ NMR (126 MHz, DMSO) $\delta$ 171.99, 164.74, 164.31, 153.05, 152.80, 152.06, 151.00, 145.65, 133.95, 133.92, 133.40, 129.39, 129.30, 129.23, 129.20, 129.09, 129.06, 129.00, 128.87, 128.72, 128.69, 128.41, 128.13, 126.90, 122.17, 120.38, 120.34, 115.23, 85.60, 82.64, 82.58, 74.03, 72.35, 62.38, 45.27, 8.62. HRMS calcd. for $C_{38}H_{30}N_5O_{10}P$, $[MNa^+]$ 770.1628 (calcd.), 770.1629 (found).

#### S1.3 General information and instruments for oligonucleotides

#### S1.4 Synthesis and purification of oligonucleotides

Phosphoramidites of deoxyribonucleosides (Bz-dA-CE, Dmf-dG-CE, Ac-dC-CE, T-CE) were purchased from Sigma-Aldrich. Oligonucleotides (ONs) were synthesized on a 1 $\mu$mol scale using RNA SynBaseTM CPG 1000/110 and High Load Glen UnySupportTM as solid supports using an RNA automated synthesizer (Applied Biosystems 394 DNA/RNA Synthesizer) with a standard phosphoramidite chemistry. ONs were synthesized in DMT-OFF mode using DCA as a deblocking agent in $CH_2Cl_2$, BTT or Activator 42® as activator in MeCN, $Ac_2O$ as capping reagent in pyridine/THF and $I_2$ as oxidizer in pyridine/$H_2O$.

##### S1.4.1 General Procedure for preparing 5´-pDNA-CPG2

$5'$-DNA-CPG (1 mmol) was prepared by DNA synthesizer according to standard protocol. It was then coupled with chemical phosphorylation reagent, $DMTrO(CH_2)_2\text{-}SO_2(CH_2)_2OP(NPr_2\text{-}i)(OCH_2CH_2CN)$. After on synthesizer oxidation with $I_2$ solution and deprotection with 3 % DCA to remove the $5'$-end DMTr group, CPG-coupled protected oligonucleotide was obtained. After the column was dried in vacuum, the beads were transferred to a vial (2 mL) and treated with a mixture of pyridine (0.5 mL), BSA (0.5 mL) and DBU (0.1 mL) for 15 min at rt. to the free $5'$phosphate group. Then the liquid was decanted from the vial, and the beads were washed consecutively with MeOH (3×1 mL), $CH_3CN$ (3×1 mL) and $CH_2Cl_2$ (3×1 mL) to give $5'$-pDNA-CPG.

#### S1.5 General Procedure for preparing AppDNA2

To a solution of **3** (0.17 g, 0.2 mmol) in acetonitrile (3 mL) and carbon tetrachloride (3 mL) were added triethylamine (0.1 mL) and 1-(trimethylsilyl)imidazole under argon. The mixture was stirred for 30 min at rt and methanol (1 mL) was added to quench the reaction. The mixture was stirred at rt for an additional 20 min and concentrated to dryness under vacuum. The residue was co-evaporated with dichloromethane (2×10 mL) to give crude **4** as light-yellow foam. **4** was then dissolved in anhydrous DMF (2 mL) and transferred 0.5 mL to a vial containing $5'$-pDNA-CPG (0.1 mmol, BC01 or BC02).

After the vial was flushed with argon, it was incubated and sealed in a 40°C for 48 h in a thermoshaker. Then the liquid was decanted from the vial, and the beads were washed consecutively with MeOH (3×1 mL), $CH_3CN$ (3×1 mL) and $CH_2Cl_2$ (3×1 mL) followed by treatment with ammonium hydroxide (30%, 1 mL) for 3 h at 55 °C. Subsequently, the supernatant was collected, and the beads were washed with water (2×0.3 mL). The combined aqueous solutions were concentrated under reduced pressure using a SpeedVac concentrator. After that, the crude was dissolved in DMSO (100 $\mu$L) and the ON was precipitated by adding 3 M NaOAc in water (25 $\mu$L) and *n*-butanol (1 mL). The mixture was kept at -80°C for 2 h and centrifuged at 4°C for 1 h. The supernatant was removed, and the white precipitate was lyophilized. The product, which was purified by HPLC and analysed by Maldi-Tof MS.

##### S1.5.1 Purification of the synthesized ON by HPLC and desalting

The crude was purified by semi-preparative HPLC (1260 Infinity II Manual Preparative LC System from Agilent equipped with a G7114A detector) using a reverse-phase (RP) VP 250/10 Nucleodur 100-5 C18ec column from Macherey-Nagel (buffer A: 0.1 M AcOH/$Et_3N$ pH 7 in $H_2O$ and buffer B: 0.1 M AcOH/$Et_3N$ pH 7 in 20:80 $H_2O$/MeCN; Gradient: 2–40% of B in 45 min; Flow rate = 5 $mL \cdot min^{-1}$). The purified ON was analyzed by RP-HPLC (1260 Infinity II LC System from Agilent equipped with a G7165A detector) using an EC 250/4 Nucleodur 100-3 C18ec from Macherey-Nagel (Gradient: 2–40% of B in 30 min; Flow rate = 1 $mL \cdot min^{-1}$). Finally, the purified ON was desalted using a C18 RP-cartridge from Waters.

**Table S3:** Synthesised RNA-TAPS adapter

| **Sequence** | ***tR (min)*** | ***m/z calcd. for*** $[M\text{-}H]^-$ | ***found*** |
| --- | --- | --- | --- |
| **ON1: RNA-adapter-BC01:**<br>*/5rAPP/NNNN-ACT GACAGATC GGA AGA GCG TCG TG/3inverted-dT/* | 12.649 | 10110–10266 | 10150–10265 |
| **ON2: RNA-adapter-BC02:**<br>*/5rAPP/NNNN-TGC TGAAG ATCGGA AGA GCG TCG TG/3inverted-dT/* | 12.474 | 10141–10297 | 10181–10285 |

#### S1.6 Differential RNA Editing Analysis

Site-level RNA editing counts were aggregated from all annotated input files and standardized into a unified count table containing the number of edited reads ($X$) and total coverage ($N$) for each genomic position. Redundant entries within a sample were collapsed by summing edited and total read counts. Samples were assigned to either the HS or CTR group based on sample identifiers.

Prior to differential analysis, candidate editing sites were filtered using a series of coverage and quality criteria. Sites were required to have a minimum total coverage of 40 reads across all samples, at least three edited reads overall, and coverage of at least 10 reads in a minimum of two biological replicates per condition. To distinguish genuine editing events from background conversion rates, the estimated editing frequency in either condition was required to exceed the corresponding background (PB) rate by at least 0.02. Additional quality-control filters were applied to minimize expression-driven artefacts. Specifically, each condition was required to have a minimum summed coverage of 30 reads and at least two edited reads, while the absolute $\log_2$ coverage ratio between HS and CTR samples was required to be $\leq 2$.

Differentially edited loci were identified using beta-binomial regression implemented in the `VGAM` package (`vglm`, `betabinomialff` family) [Yee, 2015]. All analyses were performed in R [R Core Team, 2026], and data processing was conducted using the `data.table` package [Dowle and Srinivasan, 2024]. For each candidate site, edited and unedited read counts were modeled as a function of experimental condition (HS versus CTR), allowing for overdispersion across biological replicates. Editing rates for each condition were estimated from pooled counts using a pseudocount-adjusted proportion:

$$\text{Editing Rate} = \frac{X + 0.5}{N + 1}.$$

For each locus, the significance of the condition effect was determined from the regression coefficient associated with the HS-versus-CTR comparison. Resulting $p$-values were corrected for multiple testing using the Benjamini–Hochberg false discovery rate (FDR) procedure.

Sites were classified as significantly differentially edited when they satisfied all of the following criteria: successful model convergence, FDR $\leq 0.10$, absolute difference in editing proportion between groups greater than 0.05, and passage of the coverage-balance quality-control filter. A more stringent high-confidence subset was additionally defined by requiring total coverage greater than 500 reads, an absolute editing difference greater than 0.10, and FDR $\leq 0.05$.

Genomic and transcript annotations, including gene identifiers, transcript information, feature classifications, sequence-context annotations, and validation metadata, were consolidated across samples and merged with the statistical results to generate annotated output tables for all tested sites, significant differentially edited loci, and the high-confidence subset.

#### S1.7 Annotation and Visualization of Candidate m5C Sites

Annotated RNA-TAPS output files were merged across all samples and filtered to identify high-confidence candidate $m^5C$ sites. For tRNA and rRNA analyses, sites were required to satisfy `delta_score` $\leq -0.3$, TAPS and background coverage $\geq 20$ reads, Fisher's exact test $p \leq 0.01$, and false discovery rate (FDR) $\leq 0.05$. For protein-coding transcripts, a threshold of `delta_score` $\leq -0.2$ was applied. Candidate sites were subsequently grouped according to transcript biotype. tRNA annotations generated by tRNAscan-SE were incorporated to assign amino acid and codon identities to individual tRNA transcripts. Site-specific $m^5C$ signals were visualized using dot plots generated with the `ggplot2` package [Wickham, 2016], with signal intensity represented by the absolute conversion score. Differentially methylated loci (DMLs) identified by beta-binomial analysis were overlaid onto the corresponding transcript-class-specific visualizations and classified according to the direction of methylation change between experimental groups. Filtered site tables and publication-quality figures were exported for downstream interpretation and presentation.

### S2 Supplementary Results

#### S2.1 Tet enzyme comparison

Comparison of hpTet3 and hpTet3-T940S was carried out as follows. Dam−/Dcm− Lambda phage DNA was methylated with the GpC methyltransferase M.CviPI. Methylated DNA was oxidzed with low concentrations of either hpTet3 or hpTet3-T940S followed by a pyridine borane treatment in a 30$\mu$l reachtion containing 600mM sodiumacetate (pH 4.3) and 1M pyridine borane for 16h. Libraries were prepared using a Tn5-transposase, kindly provided by Ferdinand von Meyenn. Enrichment PCR was carried out with the KAPA U+ polymerase.

**Table S4:** Methylation percentages and total read counts across samples.

| **Sample** | **CpG** % | **CHG** % | **CHH** % | **Overall** % | $Reads_{\textbf{total}}$ |
| :--- | ---: | ---: | ---: | ---: | ---: |
| hpTet3-T940S R1 | 31.88 | 27.78 | 26.96 | 28.43 | 7,726,723 |
| hpTet3-T940S R2 | 31.20 | 27.15 | 26.52 | 27.88 | 8,171,028 |
| hpTet3-T940S R3 | 30.56 | 26.20 | 25.69 | 27.06 | 9,062,598 |
| hpTet3 R1 | 31.58 | 27.00 | 26.47 | 27.93 | 11,009,696 |
| hpTet3 R2 | 30.37 | 25.02 | 24.72 | 26.24 | 12,230,666 |
| hpTet3 R3 | 30.70 | 25.80 | 25.52 | 26.92 | 7,624,395 |

**Table S5:** Top m5C sites in rRNA.

| **Organelle** | **SubUnitType** | **SubUnit** | **TranscriptPosition** | **CTR1** | **CTR2** | **HS1** | **HS2** |
| :--- | :--- | :--- | ---: | ---: | ---: | ---: | ---: |
| Mitochondrial | LSU | 26S | 248 | 0.278 | 0.527 | 0.267 | 0.0989 |
| Mitochondrial | LSU | 26S | 1586 | 0.395 | 0.270 | 0.415 | 0.499 |
| Mitochondrial | LSU | 26S | 2100 | 0.366 | 0.551 | 0.340 | 0.0954 |
| Mitochondrial | SSU | 18S | 960 | 0.251 | 0.342 | 0.261 | 0.279 |
| Mitochondrial | SSU | 18S | 1068 | 0.559 | 0.667 | 0.601 | 0.488 |
| Mitochondrial | SSU | 18S | 1574 | 0.105 | 0.156 | 0.0891 | 0.0372 |
| Mitochondrial | SSU | 18S | 1703 | 0.397 | 0.572 | 0.541 | 0.423 |
| Mitochondrial | SSU | 18S | 1739 | 0.152 | 0.220 | 0.220 | 0.141 |
| Mitochondrial | SSU | 18S | 1923 | 0.608 | 0.736 | 0.625 | 0.493 |
| Nuclear | LSU | 25S | 1415 | 0.116 | 0.100 | 0.115 | 0.0920 |
| Nuclear | LSU | 25S | 1783 | 0.249 | 0.247 | 0.257 | 0.100 |
| Nuclear | LSU | 25S | 2027 | 0.181 | 0.206 | 0.235 | 0.109 |
| Nuclear | LSU | 25S | 2268 | 0.698 | 0.743 | 0.680 | 0.839 |
| Nuclear | LSU | 25S | 2860 | 0.905 | 0.908 | 0.905 | 0.945 |
| Nuclear | LSU | 25S | 3223 | 0.143 | 0.136 | 0.135 | 0.112 |
| Plastid | LSU | 23S | 1940 | 0.543 | 0.420 | 0.512 | 0.755 |
| Plastid | LSU | 23S | 1977 | 0.708 | 0.670 | 0.701 | 0.783 |
| Plastid | LSU | 23S | 1978 | 0.143 | 0.231 | 0.147 | 0.0814 |
| Plastid | SSU | 16S | 916 | 0.801 | 0.767 | 0.789 | 0.931 |

**Table S6:** Top m5C sites in tRNA

| SiteID | Chr | HS1 | CTR1 | HS2 | CTR2 | DML_Type |
|---|---|---|---|---|---|---|
| AT1G01270.1:47:- | 1 | 0.8633574944 | 0.8596626552 | 0.8642332802 | 0.9198604852 | no_DML |
| AT1G01270.1:48:- | 1 | 0.5575788041 | 0.5847058824 | 0.5316596745 | 0.7823778259 | Hyper_DML |
| AT1G04320.1:37:+ | 1 | 0.9310344828 | 0.6806722689 | 0.8 | 1 | no_DML |
| AT1G05390.1:49:- | 1 | 0.7097032879 | 0.413606403 | 0.4398052799 | 0.7680952381 | no_DML |
| AT1G15090.1:49:- | 1 | 0.8583626999 | 0.8210311151 | 0.7281129843 | 0.9372598087 | no_DML |
| AT1G17570.1:57:+ | 1 | 0.7451182719 | 0.769299931 | 0.7476549373 | 0.9187570134 | Hyper_DML |
| AT1G20210.1:38:+ | 1 | 0.6964285714 | 0.8 | 0.8571428571 | 0.8125 | no_DML |
| AT1G26430.1:49:+ | 1 | 0.7187248996 | 0.6522795649 | 0.639033264 | 0.9153421529 | no_DML |
| AT1G43820.1:27:- | 1 | 0.6022727273 | 0.1326530612 | -0.07792207792 | NA | no_DML |
| AT1G43820.1:47:- | 1 | 0.1931740614 | 0.2307692308 | 0.1341614907 | NA | no_DML |
| AT1G56940.1:57:+ | 1 | 0.9090909091 | 0.9642857143 | NA | 1 | no_DML |
| AT1G60840.1:37:- | 1 | 0.8103957159 | 0.8055409203 | 0.8315535215 | 0.8770558807 | no_DML |
| AT1G60840.1:46:- | 1 | 0.5422030308 | 0.5267533644 | 0.4862542955 | 0.8756063756 | no_DML |
| AT1G60840.1:47:- | 1 | 0.1470588235 | 0.1708860759 | 0.1358885017 | 0.3924050633 | no_DML |
| AT1G60840.1:48:- | 1 | 0.1089108911 | 0.0641025641 | 0.09210526316 | 0.1047497387 | no_DML |
| AT1G64120.1:35:+ | 1 | 0.7348388406 | 0.7096219931 | 0.7706068841 | 0.8388106416 | no_DML |
| AT1G64120.1:59:+ | 1 | 0.7899764921 | 0.8613684478 | 0.8482027724 | 0.9363065366 | no_DML |
| AT1G70050.1:47:- | 1 | 0.353689243 | 0.1550943029 | 0.3017638711 | 0.3106165749 | no_DML |
| AT1G70050.1:48:- | 1 | 0.3065232255 | 0.3419064583 | 0.3397640698 | 0.738075087 | no_DML |
| AT1G76330.1:57:+ | 1 | 0.8887249737 | 0.948457223 | 0.9 | 0.9735099338 | no_DML |
| AT2G03660.1:47:- | 2 | 0.8727220507 | 0.8937990066 | 0.8910451547 | 0.9161356486 | no_DML |
| AT2G03700.1:46:- | 2 | 0.1074055639 | 0.09020199401 | 0.09627431586 | 0.08423201527 | no_DML |
| AT2G03700.1:47:- | 2 | 0.8957170628 | 0.9087817259 | 0.8671957672 | 0.9745098039 | no_DML |
| AT2G22280.1:49:- | 2 | 0.1987012987 | 0.2536641732 | 0.2172331307 | 0.425188537 | no_DML |
| AT2G30850.1:49:- | 2 | 0.1204819277 | 0.1010972426 | 0.1174375212 | 0.1393442623 | no_DML |
| AT2G34985.1:22:+ | 2 | 0.7202380952 | 0.7810650888 | 0.8311170213 | 0.9818731118 | no_DML |
| AT2G38030.1:48:+ | 2 | 0.3271882084 | 0.1097348436 | 0.2675926894 | 0.1126896817 | Hypo_DML |
| AT2G38030.1:49:+ | 2 | 0.6404086768 | 0.642726446 | 0.6278550067 | 0.6945352686 | no_DML |
| AT2G38030.1:50:+ | 2 | 0.1879392096 | 0.2115586628 | 0.2085681939 | 0.5166141096 | Hyper_DML |
| AT2G43300.1:48:- | 2 | 0.4615384615 | 0.1333333333 | 0.2307692308 | 0.375 | no_DML |
| AT3G02715.1:57:+ | 3 | 0.7962369529 | 0.7636994039 | 0.7447957495 | 0.9152577782 | no_DML |
| AT3G05525.1:47:- | 3 | 0.5833333333 | NA | 0.630952381 | 0.4285714286 | no_DML |
| AT3G05755.1:48:- | 3 | 0.1478881176 | 0.1022927977 | 0.1225144988 | 0.185694147 | no_DML |
| AT3G05835.1:49:+ | 3 | 0.5354643984 | 0.5615352524 | 0.5724538619 | 0.813000471 | Hyper_DML |
| AT3G07055.1:50:- | 3 | 0.8109869646 | 0.7423595309 | 0.8019516646 | 0.7928243821 | no_DML |
| AT3G07115.1:57:- | 3 | 0.8945394539 | 0.8990384615 | 0.945088251 | 0.9494912791 | no_DML |
| AT3G07185.1:47:+ | 3 | 0.9230769231 | 0.7272727273 | NA | 0.7228070175 | no_DML |
| AT3G11395.1:50:+ | 3 | 0.3527471277 | 0.367816092 | 0.4267119411 | 0.7099236641 | no_DML |
| AT3G12585.1:48:- | 3 | 0.8942294908 | 0.9200350156 | 0.8669432918 | 0.9360380117 | no_DML |
| AT3G16552.1:48:+ | 3 | 0.9150024186 | 0.9342860366 | 0.8717873683 | 0.9278764805 | no_DML |
| AT3G20655.1:49:- | 3 | 0.1188456295 | 0.1286630037 | 0.1181723188 | 0.298245614 | Hyper_DML |
| AT3G20885.1:57:- | 3 | 0.760820678 | 0.7802022851 | 0.7594691943 | 0.9534412955 | no_DML |
| AT3G46875.1:57:+ | 3 | 0.7095639944 | 0.7619047619 | 0.7690217391 | 0.9069767442 | Hyper_DML |
| AT3G50665.1:47:+ | 3 | 0.491507431 | 0.3914410991 | 0.4911559029 | 0.3965869165 | no_DML |
| AT3G50665.1:48:+ | 3 | 0.2816091954 | 0.3361157883 | 0.2949640288 | 0.5052636907 | Hyper_DML |
| AT3G50665.1:49:+ | 3 | 0.1515151515 | 0.1326860841 | 0.1142857143 | 0.3532110092 | no_DML |
| AT3G58035.1:57:+ | 3 | 0.817025565 | 0.8164041096 | 0.7736651254 | 0.9237811066 | no_DML |
| AT3G59415.1:48:+ | 3 | 0.4163528472 | 0.300943488 | 0.3181753588 | 0.6744783307 | no_DML |
| AT3G60075.1:57:- | 3 | 0.7784511785 | 0.8227513228 | 0.8484848485 | 1 | Hyper_DML |
| AT3G61755.1:49:+ | 3 | 0.2919123428 | 0.3270735524 | 0.2597347026 | 0.5799824597 | no_DML |
| AT3G61825.1:47:+ | 3 | 0.8940670036 | 0.9285884825 | 0.8889832782 | 0.9398339108 | no_DML |
| AT3G61825.1:48:+ | 3 | 0.8127329193 | 0.9002176304 | 0.8673603505 | 0.9445504783 | no_DML |
| AT3G62245.1:49:+ | 3 | 0.3992966415 | 0.4475308642 | 0.4030313275 | 0.7040350877 | no_DML |
| AT4G02055.1:48:+ | 4 | 0.2795891394 | 0.259944727 | 0.2258834267 | 0.5364525362 | no_DML |
| AT4G02055.1:49:+ | 4 | 0.1827169275 | 0.1640449438 | 0.1064839948 | 0.3244147157 | no_DML |
| AT4G11213.1:59:- | 4 | 0.8138932375 | 0.8417298057 | 0.7758184199 | 0.9441406288 | Hyper_DML |
| AT4G12405.1:49:- | 4 | 0.9090909091 | 0.8395989975 | 0.8505747126 | 0.9166666667 | no_DML |
| AT4G18725.1:49:+ | 4 | 0.5263157895 | 0.4528301887 | 0.4074074074 | 0.4074074074 | no_DML |
| AT4G25435.1:48:- | 4 | 0.8365384615 | 0.7352941176 | 0.8181818182 | 0.717750258 | no_DML |
| AT4G34415.1:48:- | 4 | 0.8775303644 | 0.893837535 | 0.8557692308 | 0.9038610039 | no_DML |
| AT5G02025.1:37:- | 5 | 0.6111111111 | 0.3363636364 | 0.4777777778 | 0.5769230769 | no_DML |
| AT5G02025.1:46:- | 5 | 0.525974026 | 0.5789473684 | 0.5555555556 | 0.7946428571 | no_DML |
| AT5G02725.1:57:+ | 5 | 0.8175048688 | 0.8299013299 | 0.7419014759 | 0.9650465047 | no_DML |
| AT5G10525.1:48:+ | 5 | 0.1989278114 | 0.1247119816 | 0.1862204724 | 0.2010484928 | no_DML |
| AT5G23665.1:47:+ | 5 | 0.106340774 | 0.0951347891 | 0.08355102314 | 0.1290455177 | no_DML |
| AT5G23665.1:48:+ | 5 | 0.8186543265 | 0.8014013215 | 0.7905177918 | 0.9197757583 | Hyper_DML |
| AT5G32017.1:47:+ | 5 | 0.6608246787 | 0.5102534818 | 0.6151149322 | 0.6679112496 | no_DML |
| AT5G32017.1:48:+ | 5 | 0.2951444963 | 0.3007701115 | 0.2612703201 | 0.4866982038 | no_DML |
| AT5G32017.1:49:+ | 5 | 0.2460159363 | 0.2426012461 | 0.1804499267 | 0.3956925357 | no_DML |
| AT5G35605.1:48:- | 5 | 0.1616211745 | 0.06565299387 | 0.1205265323 | 0.07965043695 | no_DML |
| AT5G41675.1:47:- | 5 | 0.3503584229 | 0.1881218905 | 0.2347826087 | 0.2914141414 | no_DML |
| AT5G41675.1:48:- | 5 | 0.3476679504 | 0.3333333333 | 0.3123352351 | 0.5872093023 | Hyper_DML |
| AT5G48465.1:47:+ | 5 | 0.7583874459 | 0.8063804413 | 0.725745666 | 0.9525373134 | no_DML |
| AT5G58495.1:57:+ | 5 | 0.6924472082 | 0.6068656716 | 0.6829268293 | 0.8722527473 | no_DML |
| AT5G60285.1:56:+ | 5 | 0.8592948718 | 0.8803716609 | 0.8544020257 | 0.9138946639 | no_DML |
| AT5G64735.1:47:- | 5 | 0.1956943886 | 0.1153121831 | 0.1674242424 | 0.2163636364 | no_DML |
| AT5G64735.1:48:- | 5 | 0.6785714286 | 0.6648805157 | 0.6308458347 | 0.914678179 | no_DML |
| AT5G65015.1:49:+ | 5 | 0.2035746902 | 0.2053030303 | 0.1826784282 | 0.437397194 | no_DML |
| AT5G65445.1:57:- | 5 | 0.7595529679 | 0.8086419753 | 0.7717864924 | 0.9557497004 | no_DML |

**Table S7:** Top m5C sites in mRNA

| SiteID | Chr | HS1 | CTR1 | HS2 | CTR2 | DML_Type |
|:---|:---|---:|---:|---:|---:|:---|
| AT1G29930.1:953:+ | 1 | -0.04542177361 | 0.01536231884 | 0.2485238862 | 0.03237791932 | Hypo_DML |
| AT1G68760.1:738:+ | 1 | 0.3590012223 | 0.4464285714 | 0.3152680653 | 0.5581117021 | no_DML |
| AT1G79040.1:418:+ | 1 | 0.06536502547 | 0.3417366947 | 0.07482108003 | 0.01682484901 | no_DML |
| AT2G07777.1:808:- | 2 | 0.5185185185 | 0.4279069767 | 0.3636363636 | 0.4 | no_DML |
| AT2G07777.1:857:- | 2 | 0.983490566 | 0.9149726243 | 0.9106382979 | 0.7734513274 | no_DML |
| AT3G12580.1:1615:- | 3 | 0.4554075412 | NA | 0.5152057245 | NA | no_DML |
| AT5G45720.2:3780:- | 5 | 0.2548128418 | 0.09956174454 | 0.214808271 | 0.188714967 | no_DML |
| AT5G45720.2:3781:- | 5 | 0.233463035 | 0.295620438 | 0.2167832168 | 0.5567010309 | Hyper_DML |
| AT5G45720.2:3782:- | 5 | 0.0634305221 | 0.07881134117 | 0.07013574661 | 0.2942801673 | no_DML |
| AT5G52640.1:630:+ | 5 | 0.2428515472 | NA | 0 | NA | no_DML |
| ATCG00040.1:355:- | Pt | -0.001811594203 | 0.1757128383 | 0.00174291939 | -0.01480910803 | no_DML |
| ATCG00040.1:547:- | Pt | -0.1161616162 | 0.01651651652 | -0.09302325581 | 0.2252075142 | no_DML |
| ATCG00120.1:711:- | Pt | -0.005279034691 | 0.1194029851 | -7,51E+05 | 0.01350373764 | no_DML |
| ATCG00120.1:756:- | Pt | 0.03233830846 | 0.2893772894 | 0.06277056277 | 0.003571428571 | Hyper_DML |
| ATCG00280.1:1409:+ | Pt | 0.01539882452 | -0.009928357872 | 0.1014933628 | 0.005120877423 | no_DML |
| ATCG00730.1:212:+ | Pt | -0.01640898902 | 0.04886659234 | 0.131293553 | 0.04607158865 | no_DML |

**Table S8:** m5C sites in miRNA

| SiteID | Chr | HS1 | CTR1 | HS2 | CTR2 | DML_Type |
|:---|:---|---:|---:|---:|---:|:---|
| at2g05455:133:+ | 2 | 0.3846153846 | 0.1923076923 | 0.1111111111 | 0 | no_DML |
| at2g05455:157:+ | 2 | 0.08421052632 | 0.1111111111 | 0.06862745098 | 0.2325581395 | no_DML |

**Table S9:** m5C sites in snoRNA

| SiteID | Chr | HS1 | CTR1 | HS2 | CTR2 | DML_Type |
|:---|:---|---:|---:|---:|---:|:---|
| AT2G08375.1:60:+ | 2 | 0.2195121951 | 0.009179926561 | -0.1122736419 | 0.01630434783 | no_DML |
| AT5G51174.1:87:+ | 5 | 0.04886501473 | 0.2599078341 | 0.1153846154 | 0.1069249542 | Hyper_DML |

### S3 Supplementary Figures

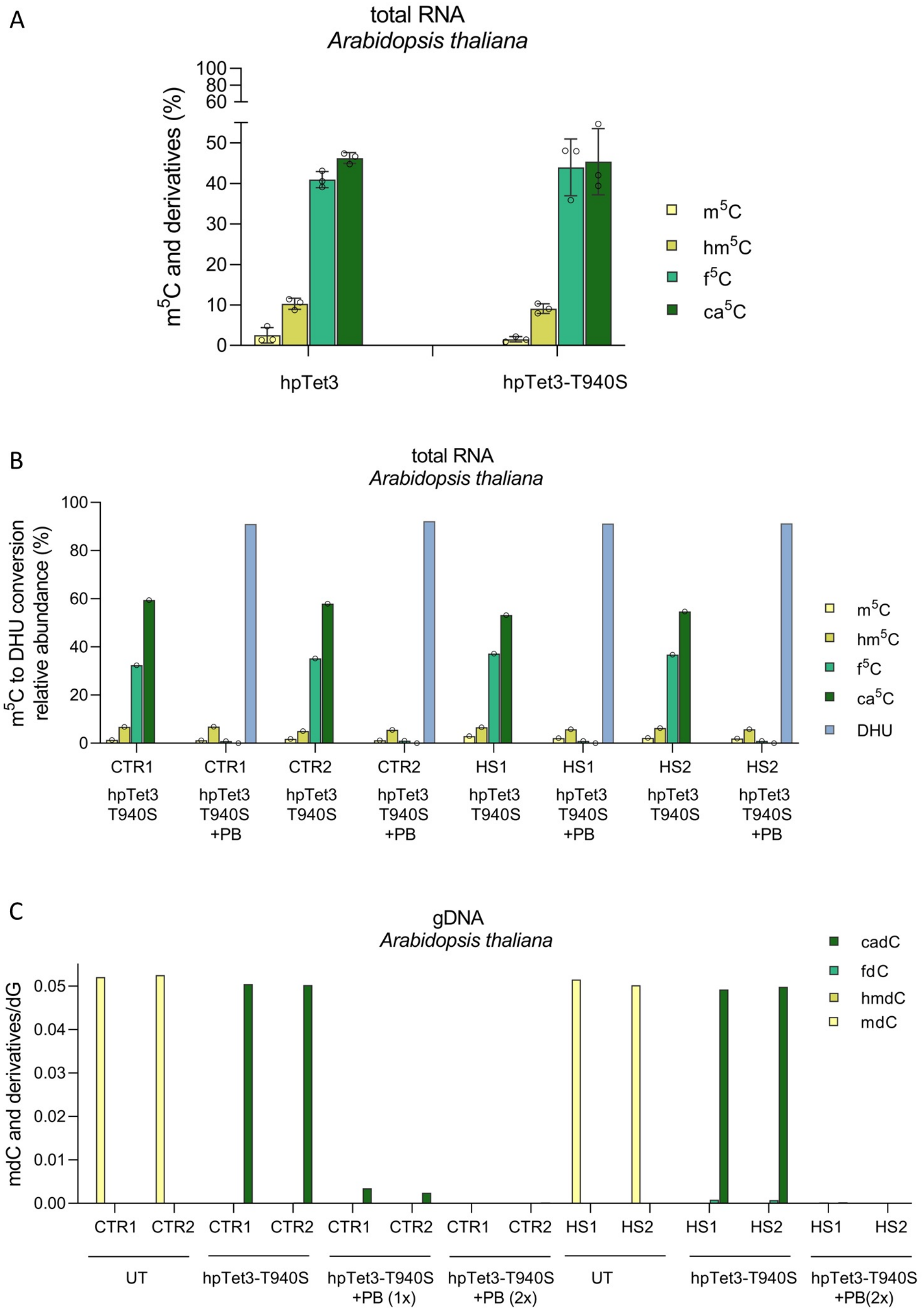



**Figure S1:** Validation and characterization of DNA- and RNA-TAPS conversion efficiency by UHPLC–QQQ–MS/MS. **(A)** Comparison of hpTet3 and hpTet3-T940S oxidation efficiencies on RNA substrates. **(B)** Analysis of RNA-TAPS libraries generated from control (CTR1, CTR2) and heat-stressed (HS1, HS2) samples. **(C)** Analysis of DNA-TAPS libraries generated from control (CTR1, CTR2) and heat-stressed (HS1, HS2) samples. Panels A–C show nucleotide conversion efficiencies determined by UHPLC–QQQ–MS/MS.

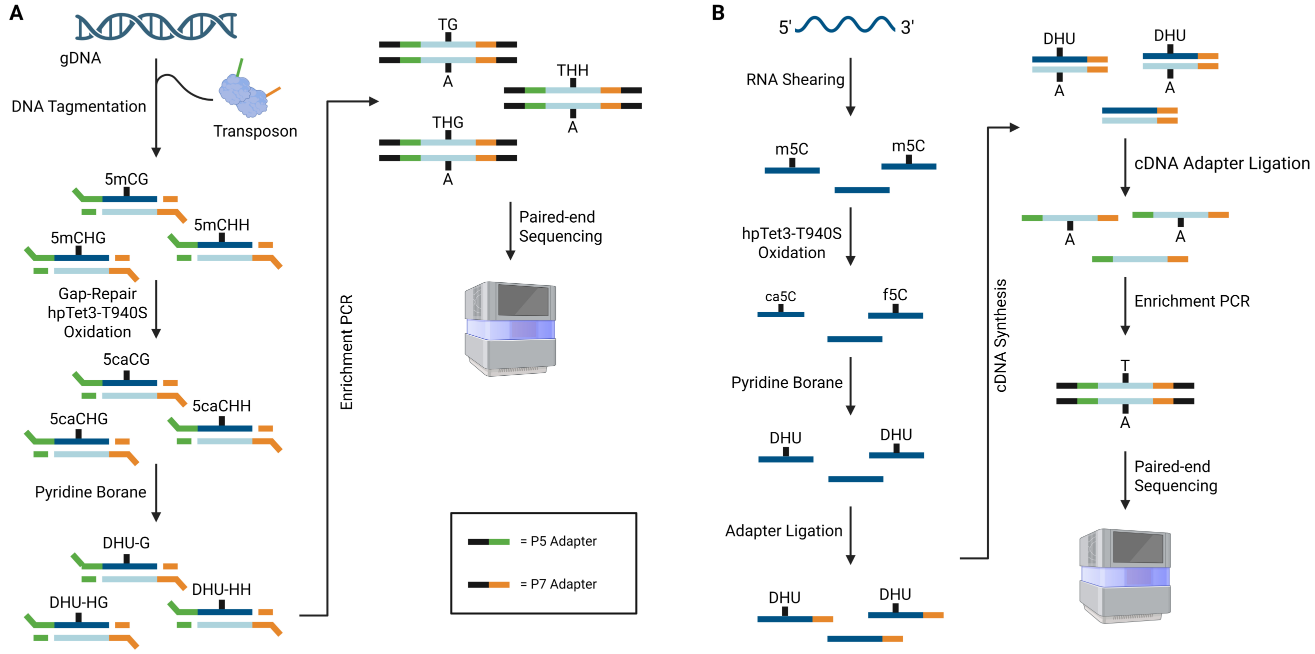


**Figure S2: Schematic Workflow of DNA** & **RNA TAPS. (A)** genomic DNA was incubated in the presence of Tn5-transposome and subsequently subjected to hpTet3-T940S oxidation, followed by pyridine borane treatment. Next, Library preparation was completed by performing an enrichment PCR with Nextera dual-index primer. Sequencing was carried out on a Illumina NextSeq100 platform with 2x 60bo paried-end sequencing. **(B)** total RNA was sheared, followed by hpTet3-T940S oxidation and pyridine borane treatment. Next, a 3’-RNA-adapter was ligated followed by reverse transcription and subsequent 5’-DNA-Adapter ligation. Library preparation was completed by performing an enrichment PCR with TruSeq dual-index primer.

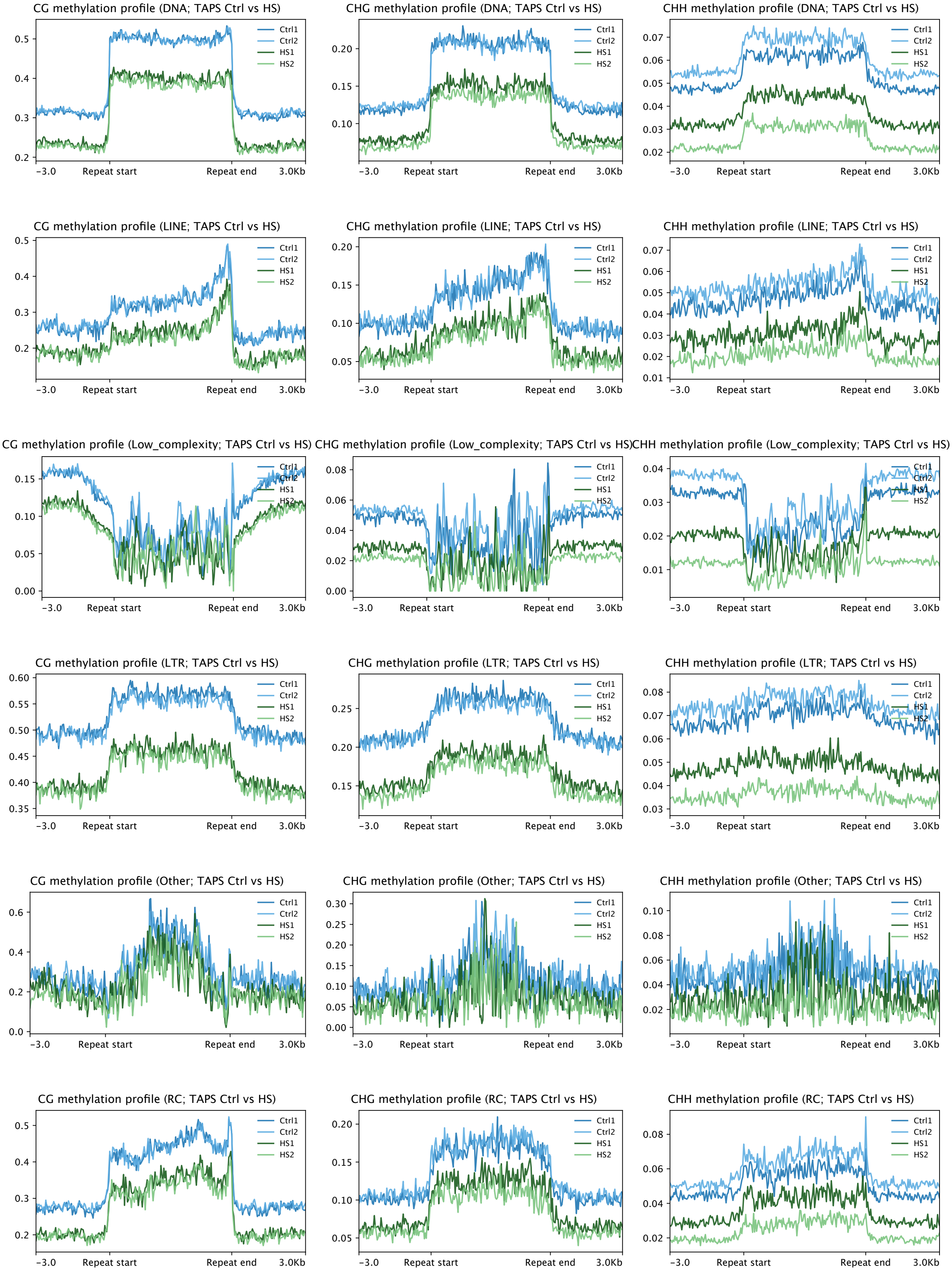


**Figure S3: DNA methylation profiles across additional classes of repetitive genomic elements.** Average methylation levels in CG, CHG, and CHH sequence contexts were calculated using deepTools over annotated genomic features in control (CTR1, CTR2) and heat-stressed (HS1, HS2) *Arabidopsis thaliana* plants. Profiles are shown for genes, LINE elements, low-complexity repeats, LTR retrotransposons, unclassified repetitive elements (Other), and rolling-circle (RC) transposons. Feature bodies are scaled to a common length and flanked by 3 kb upstream and downstream regions. Consistent with the global methylation analyses, heat-stressed samples exhibit reduced methylation across most repeat classes and sequence contexts.

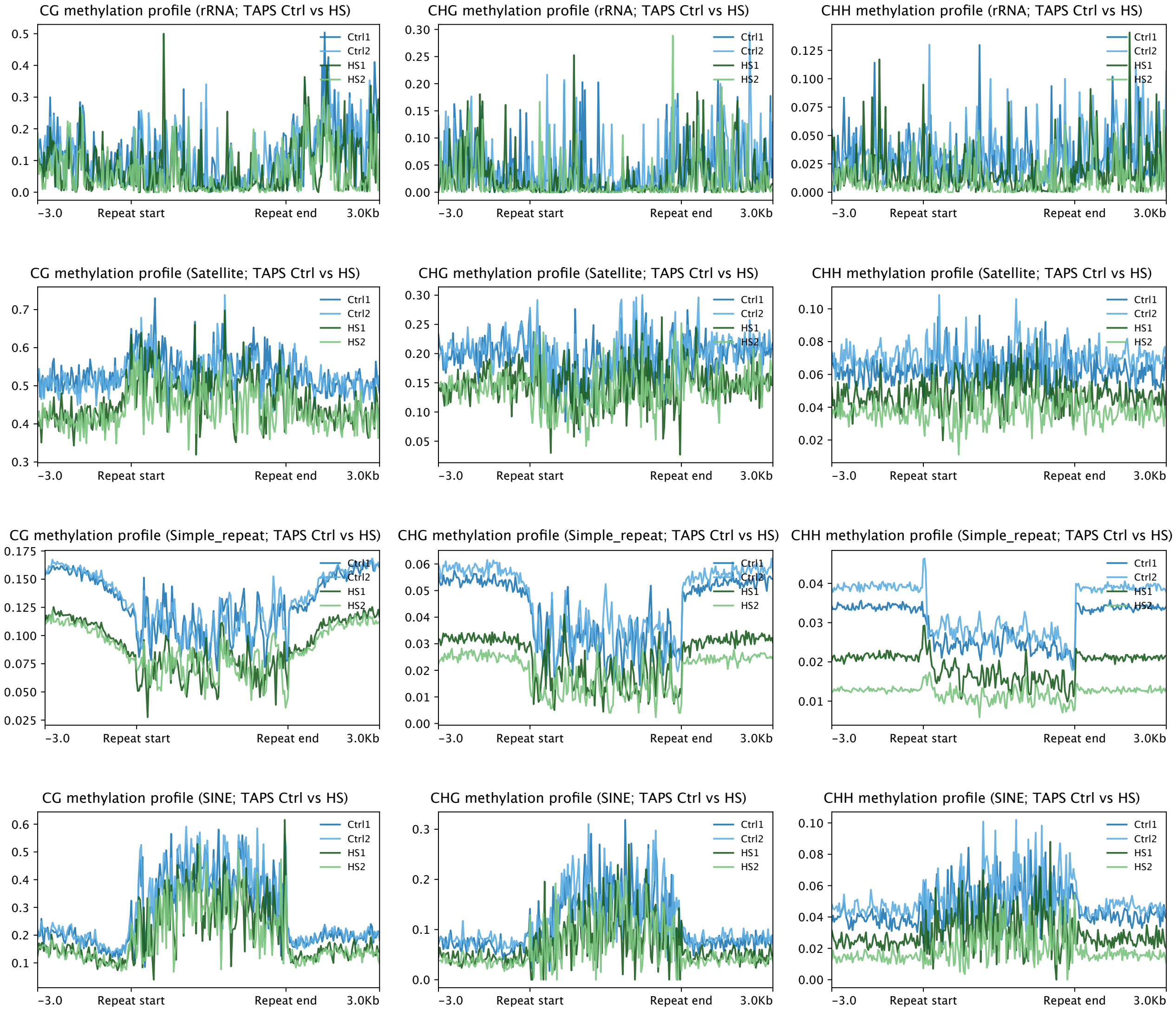


**Figure S4: DNA methylation profiles across additional classes of repetitive genomic elements.** Average methylation levels in CG, CHG, and CHH sequence contexts were calculated using deepTools over annotated repetitive elements in control (CTR1, CTR2) and heat-stressed (HS1, HS2) *Arabidopsis thaliana* plants. Profiles are shown for rRNA loci, satellite repeats, simple repeats, and SINE elements. Feature bodies are scaled to a common length and flanked by 3 kb upstream and downstream regions. Across most repeat classes, heat stress is associated with reduced methylation levels in all three sequence contexts, consistent with the genome-wide hypomethylation observed in the main analysis.

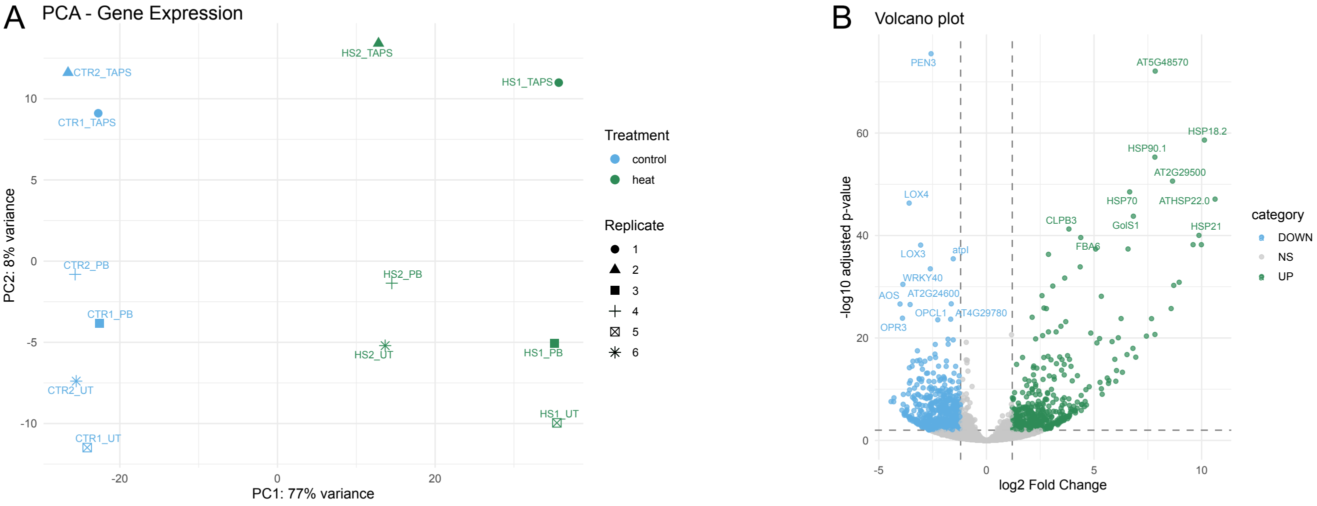


**Figure S5: Transcriptomic response of *Arabidopsis thaliana* to heat stress.** **(A)** Principal component analysis (PCA) of variance-stabilized gene expression data derived from untreated (UT), pyridine borane-only (PB), and RNA TAPS libraries. Samples cluster primarily according to biological condition (control versus heat stress) rather than library preparation method, indicating that TAPS preserves quantitative transcript abundance information. Point colors denote treatment condition, while symbols indicate individual libraries. **(B)** Volcano plot showing differential gene expression between heat-stressed and control plants. Genes significantly upregulated and downregulated under heat stress are highlighted in green and blue, respectively, whereas non-significant genes are shown in grey. Dashed lines indicate the applied significance thresholds (adjusted $P$-value $\leq 0.01$ and absolute $\log_2$ fold change $\geq 1.2$). Selected differentially expressed genes are annotated.

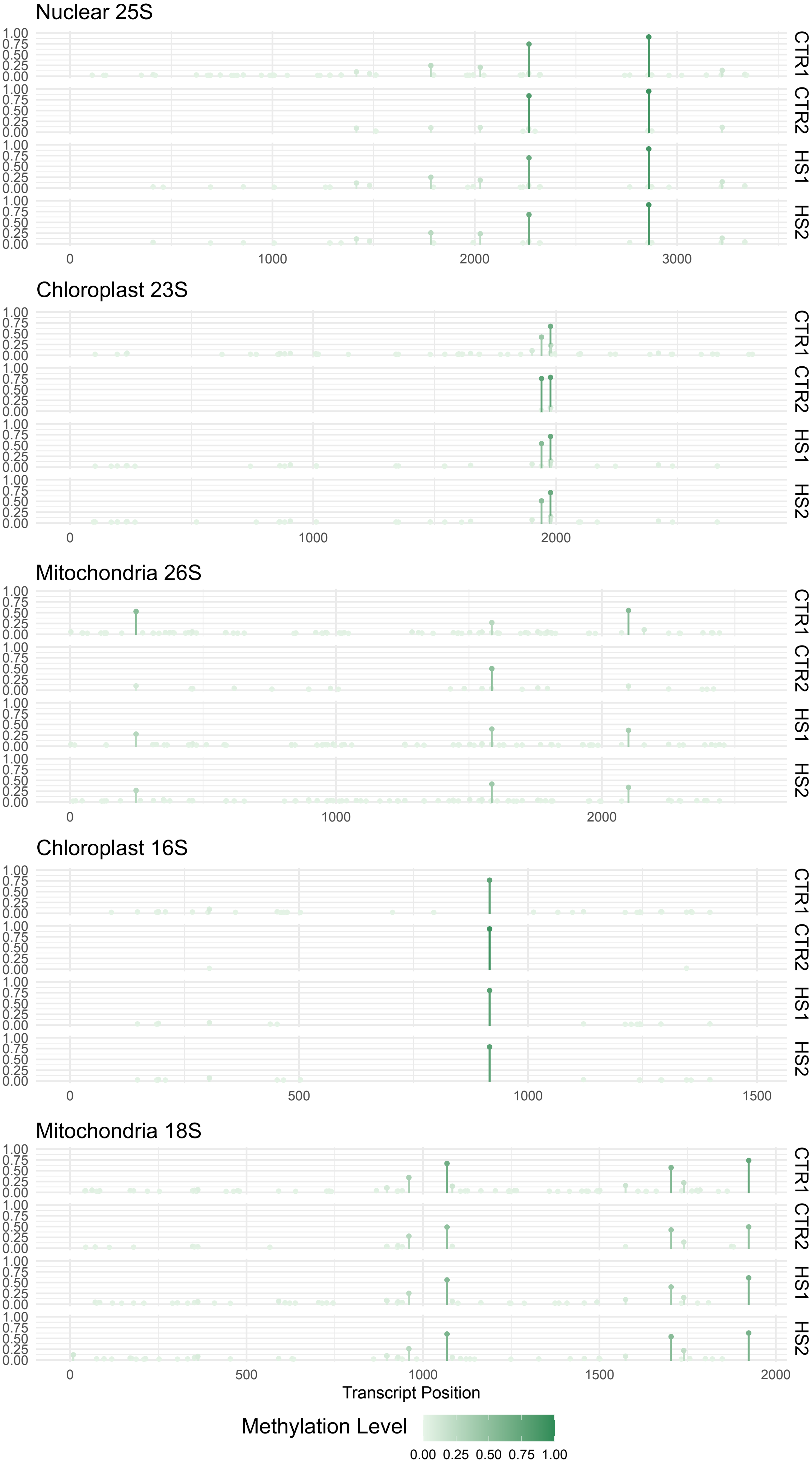


**Figure S6: Transcriptome-wide RNA TAPS profiling identifies reproducible $m^5C$ sites in *Arabidopsis thaliana* rRNAs.** Methylation levels were calculated as background-corrected TAPS conversion rates (TAPS−PB) for individual cytosine positions across nuclear, chloroplast, and mitochondrial rRNAs. Each panel represents one rRNA species and displays all four biological samples (CTR1, CTR2, HS1, and HS2). The x-axis indicates transcript position, whereas the y-axis shows the estimated methylation level.

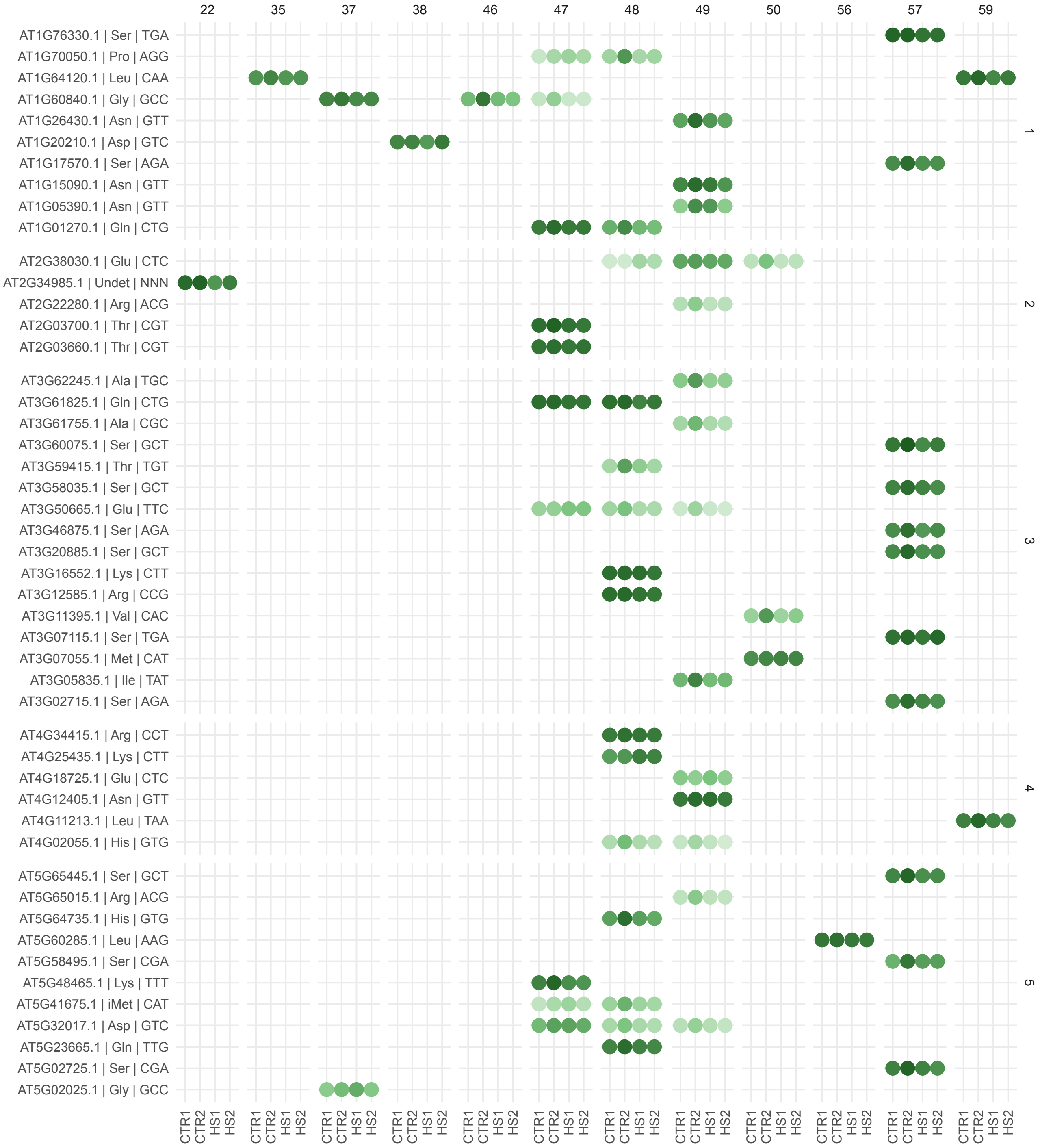


**Figure S7: Transcriptome-wide overview of tRNA $m^5C$ sites identified by RNA TAPS using sequence-based transcript coordinates.** Individual tRNAs are grouped according to their encoded amino acid and anticodon identity and are labeled by transcript ID. Columns correspond to biological replicates from control (CTR1, CTR2) and heat-stressed plants (HS1, HS2). Numbers at the top indicate the cytosine position within each individual tRNA transcript. Dots represent methylated cytosines detected by TAPS, with color intensity corresponding to the estimated methylation level (TAPS−PB).

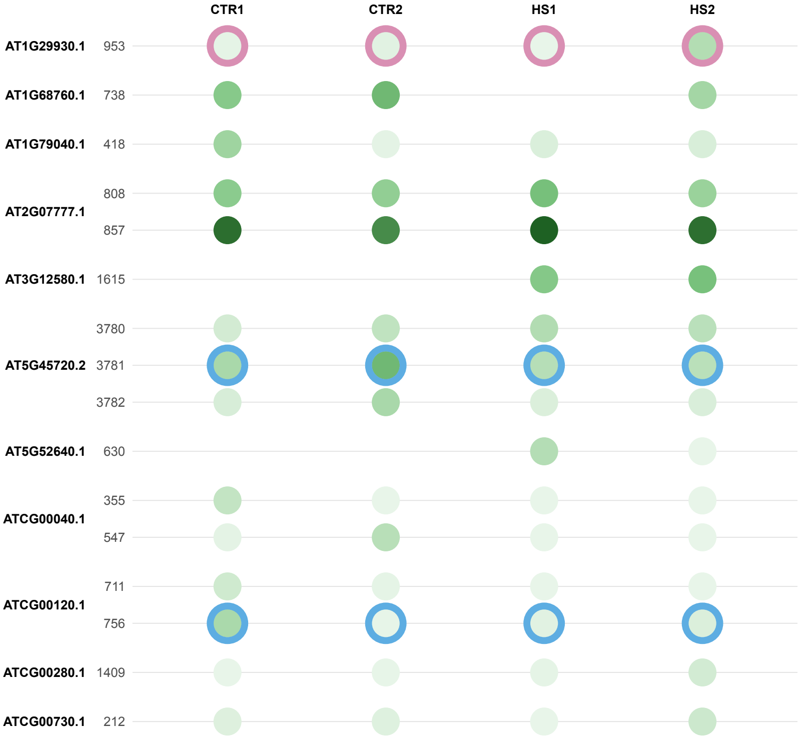



**Figure S8:** High-confidence mRNA $m^5C$ sites identified by RNA TAPS. Rows represent individual transcripts and corresponding methylated cytosine positions ($m^5C$ sites) within each transcript. Columns correspond to biological replicates from control (CTR1, CTR2) and heat-stressed plants (HS1, HS2). Dot color intensity reflects the estimated methylation frequency (%). Red circles indicate significantly hypermethylated differentially methylated loci (DMLs) under heat stress, whereas blue circles indicate significantly hypomethylated DMLs.

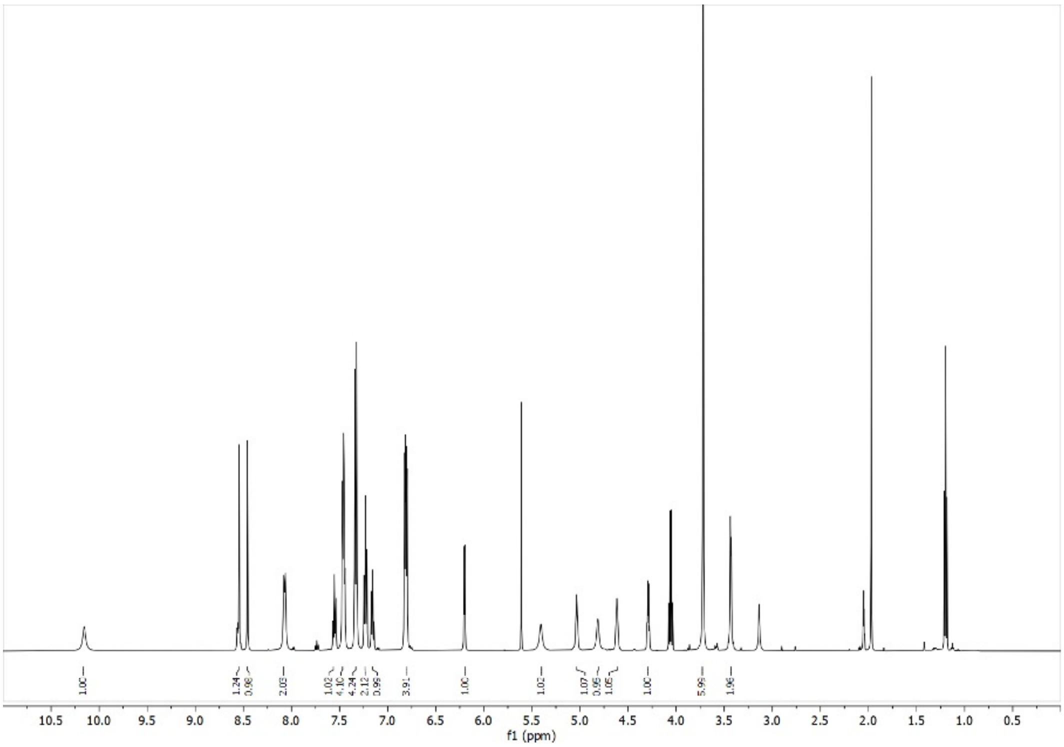



**Figure S9:** $^1H$ NMR spectrum of compound **1**

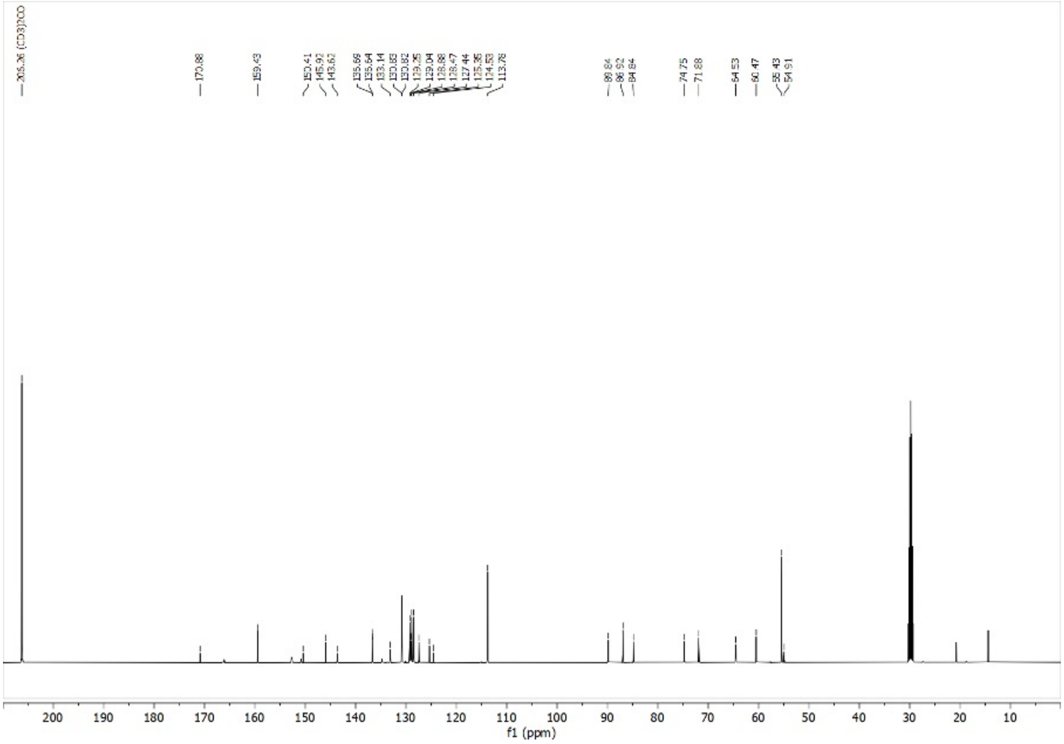


**Figure S10:** $^{13}C$ NMR spectrum of compound **1**

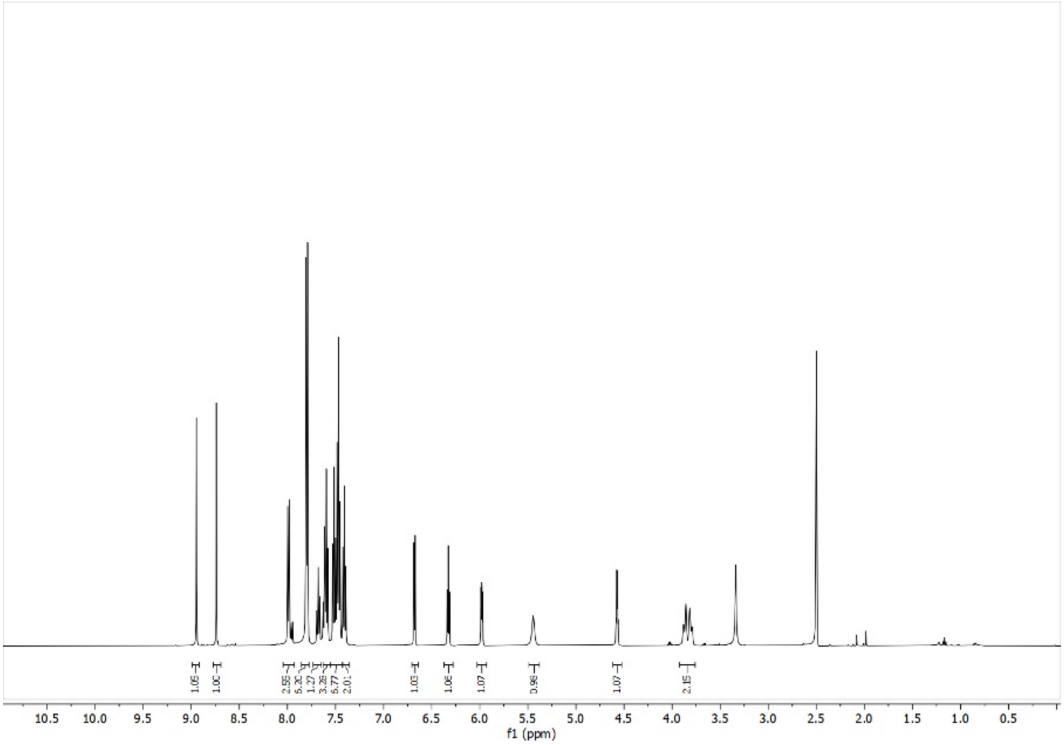


**Figure S11:** $^{1}H$ NMR spectrum of compound **2**

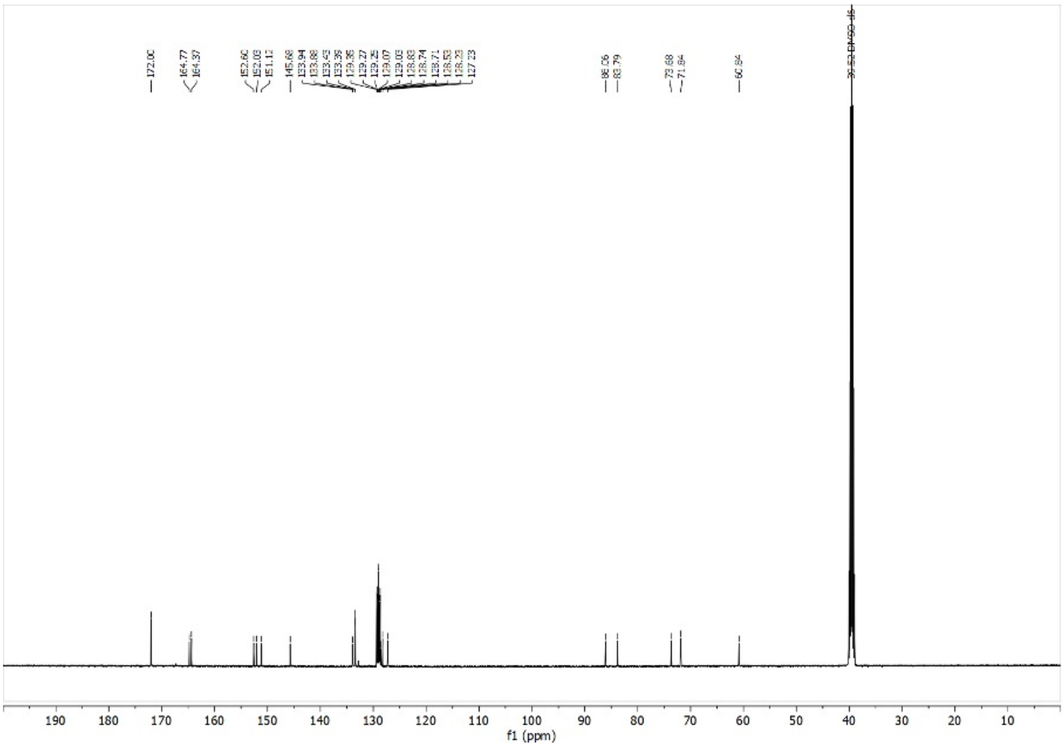



**Figure S12:** $^{13}C$ NMR spectrum of compound **2**

### References


Matt Dowle and Arun Srinivasan. data.table: Extension of ‘data.frame‘. *R package version*, 2024.

R Core Team. *R: A Language and Environment for Statistical Computing*. R Foundation for Statistical Computing, Vienna, Austria, 2026. URL https://www.R-project.org/.

Hadley Wickham. *ggplot2: Elegant Graphics for Data Analysis*. Springer, New York, 2016. ISBN 978-3-319-24277-4.

Thomas W. Yee. *Vector Generalized Linear and Additive Models: With an Implementation in R*. Springer, New York, 2015.
