## Supplementary material for "Enhanced Tet-assisted Pyridine Borane Sequencing enables quantitative 5-methylcytosine profiling in DNA and RNA": SI_RNA-TAPS_pipeline: convert_bismark_output.py

```
#!/usr/bin/env python3
# Created by Serhiy Voychuk (svoychuk@hotmail.com), Dr. Pascal Giehr group, LMU, Munchen, 2026
"""Convert original classic Bismark CX counts to chemistry-aware native outputs."""
import argparse,csv,gzip,json,sys,tempfile,os
from pathlib import Path
from collections import defaultdict
sys.path.insert(0,str(Path(__file__).resolve().parents[1]/'utils'))
from dss_writer import DSSWriter,sha256
sys.path.insert(0,str(Path(__file__).resolve().parents[1]/"reports"))
from stage_summary import Reference

def main():
    p=argparse.ArgumentParser(description=__doc__)
    p.add_argument('--cx',type=Path,required=True);p.add_argument('--sample',required=True);p.add_argument('--chemistry',choices=['BS','TAPS'],required=True);p.add_argument('--outdir',type=Path,required=True);p.add_argument('--alignment-mode',choices=['CLASSIC'],required=True);p.add_argument('--compartments',type=Path);p.add_argument('--reference-fasta',type=Path,required=True)
    a=p.parse_args();out=a.outdir
    if out.exists():raise FileExistsError(out)
    if Path(a.sample).name!=a.sample or a.sample in ('','.','..'):raise ValueError('Invalid sample')
    out.parent.mkdir(parents=True,exist_ok=True);digest=sha256(a.cx)
    ref=Reference(a.reference_fasta);ref_digest=sha256(a.reference_fasta)
    comp=json.loads(a.compartments.read_text()) if a.compartments else {}
    if not isinstance(comp,dict) or any(k not in ref.idx or not isinstance(v,str) for k,v in comp.items()):raise ValueError('Invalid compartment mapping')
    stats=defaultdict(lambda:[0,0,0,0.]);total=0
    with tempfile.TemporaryDirectory(dir=out.parent,prefix='.native_') as tmp:
        work=Path(tmp)/'candidate';work.mkdir();s=a.sample
        with (gzip.open if str(a.cx).endswith('.gz') else open)(a.cx,'rt') as src,gzip.open(work/f'{s}_methylation_matrix.tsv.gz','wt',compresslevel=3,newline='') as dst,DSSWriter(work/f'{s}_DSS.tsv.gz',work/f'{s}_extended_DSS.tsv.gz') as dss:
            w=csv.writer(dst,delimiter='\t',lineterminator='\n');w.writerow(['chr','pos','strand','context','trinucleotide','bismark_methylated','bismark_unmethylated','modified_reads','unmodified_reads','coverage','modified_percent'])
            for line in src:
                ch,pos,st,ms,us,ctx,tri=line.rstrip('\n').split('\t');pos=int(pos);m,u=int(ms),int(us)
                if not ch or pos<1 or min(m,u)<0 or st not in ('+','-'):raise ValueError(f'Invalid CX row {ch}:{pos}')
                n=m+u
                if not n:continue
                seq=ref.get(ch)
                if pos>len(seq) or seq[pos-1]!=('C' if st=='+' else 'G'):raise ValueError(f'CX reference mismatch {ch}:{pos}:{st}')
                x=m if a.chemistry=='BS' else u;ctx='CpG' if ctx in ('CG','CpG') else ctx if ctx in ('CHG','CHH') else 'Unknown'
                w.writerow([ch,pos,st,ctx,tri,m,u,x,n-x,n,f'{100*x/n:.6f}']);dss.write(ch,pos,st,'BULK','C' if st=='+' else 'G',n,x);total+=1
                for scope,label in [('all','All'),('sequence',ch),('compartment',comp.get(ch,'Unassigned'))]:
                    for c in ('All',ctx):
                        for depth in (1,3,5,10,20):
                            if n>=depth:
                                v=stats[scope,label,c,depth];v[0]+=1;v[1]+=x;v[2]+=n;v[3]+=x/n
        if sha256(a.cx)!=digest or sha256(a.reference_fasta)!=ref_digest:raise ValueError('CX or reference changed during conversion')
        (work/'report_summary.json').write_text(json.dumps({'source':'CLASSIC_BISMARK_CX','chemistry':a.chemistry,'rows':total,'targets':[dict(scope=k[0],group=k[1],context=k[2],min_depth=k[3],sites=v[0],X=v[1],N=v[2],weighted_percent=100*v[1]/v[2],mean_site_percent=100*v[3]/v[0]) for k,v in sorted(stats.items())]},indent=2))
        (work/'provenance.json').write_text(json.dumps(dict(sample=s,chemistry=a.chemistry,input_semantics='CLASSIC_BISMARK_CX',input=str(a.cx.resolve()),input_sha256=digest,reference_sha256=ref_digest,compartments=comp,normalization='PRESERVE_MU' if a.chemistry=='BS' else 'SWAP_MU',N=dss.N,X=dss.X,rows=dss.rows,files={p.name:sha256(p) for p in work.iterdir()}),indent=2))
        os.rename(work,out)
    print(f'Native conversion complete: {out}')
if __name__=='__main__':main()
```
