## Supplementary material for "Enhanced Tet-assisted Pyridine Borane Sequencing enables quantitative 5-methylcytosine profiling in DNA and RNA": SI_RNA-TAPS_pipeline: run_bismark.sh

```
#!/bin/bash
# Created by Serhiy Voychuk (svoychuk@hotmail.com), Dr. Pascal Giehr group, LMU, Munchen, 2026
#SBATCH --job-name=BISMARK_DNA
#SBATCH --mem=32G
#SBATCH --cpus-per-task=16

if [[ "${1:-}" == --help || "${1:-}" == -h ]];then
  cat <<'WORKER_HELP'
ModTrace — Bismark DNA BS aligner
=======================================

USAGE
  bash aligners/run_bismark.sh --help
  --sample NAME --r1 FILE --r2 FILE --out DIR --reference PATH --index PATH --threads N --log-dir DIR

INPUT CONTRACT (environment variables)
  SAMPLE R1 R2 OUTDIR BISMARK_GENOME LOG_DIR SLURM_CPUS_PER_TASK
  All input/output paths are supplied by the caller; no hard-coded user directories.

OUTPUT
  Bismark BAM and methylation extraction outputs

REQUIREMENTS
  bismark samtools bowtie2
  Run in a prepared environment (or use CONFIG stage-specific *_ENV via master).

EXAMPLE
  bash aligners/run_bismark.sh --help
WORKER_HELP
  exit 0
fi
# Standalone CLI adapter. With no flags, preserve established environment-variable interface.
while (($#)); do
  case "$1" in
    --sample|--r1|--r2|--out|--reference|--index|--threads|--log-dir)
      (($# >= 2)) || { echo "Missing argument for $1" >&2; exit 2; }
      case "$1" in
        --sample) SAMPLE="$2";; --r1) R1="$2";; --r2) R2="$2";;
        --out) OUT_DIR="$2"; OUTDIR="$2";; --reference) REF_FASTA="$2"; BISMARK_GENOME="$2";;
        --index) INDEX="$2"; BISMARK_GENOME="$2";; --threads) SLURM_CPUS_PER_TASK="$2";; --log-dir) LOG_DIR="$2";;
      esac
      shift 2;;
    *) echo "Unsupported option: $1" >&2; exit 2;;
  esac
done
set -euo pipefail

trap '
echo
echo "================================================================"
echo "[ERROR] Bismark pipeline failed"
echo "Line    : $LINENO"
echo "Command : $BASH_COMMAND"
echo "================================================================"
exit 1
' ERR


# ============================================================
# ENVIRONMENT
# ============================================================

command -v bismark >/dev/null || { echo "ERROR: bismark missing from active environment" >&2; exit 127; }


# ============================================================
# REQUIRED VARIABLES
# ============================================================

: "${SAMPLE:?SAMPLE not set}"
: "${R1:?R1 not set}"
: "${R2:?R2 not set}"
: "${OUTDIR:?OUTDIR not set}"
: "${BISMARK_GENOME:?BISMARK_GENOME not set}"


# ============================================================
# VALIDATION
# ============================================================

[[ -f "$R1" ]] || {
    echo "[ERROR] R1 not found:"
    echo "        $R1"
    exit 1
}

[[ -f "$R2" ]] || {
    echo "[ERROR] R2 not found:"
    echo "        $R2"
    exit 1
}

[[ -d "$BISMARK_GENOME" ]] || {
    echo "[ERROR] Bismark genome directory not found:"
    echo "        $BISMARK_GENOME"
    exit 1
}

[[ -d "${BISMARK_GENOME}/Bisulfite_Genome" ]] || {
    echo "[ERROR] Bismark genome not prepared:"
    echo "        ${BISMARK_GENOME}/Bisulfite_Genome"
    exit 1
}


# ============================================================
# DIRECTORIES / THREADS
# ============================================================

mkdir -p \
    "$OUTDIR" \
    "${OUTDIR}/tmp" \
    "${OUTDIR}/multiqc_report" \
    "${LOG_DIR:?LOG_DIR required}"

THREADS="${SLURM_CPUS_PER_TASK:-16}"


# ============================================================
# FILE NAMES
# ============================================================
NATIVE_BAM="${OUTDIR}/${SAMPLE}_pe.bam"
DEDUP_BAM="${OUTDIR}/${SAMPLE}_pe.deduplicated.bam"
BAM="${OUTDIR}/${SAMPLE}.sorted.bam"

# Reports.
ALIGN_FLAGSTAT="${OUTDIR}/${SAMPLE}.alignment.flagstat"
ALIGN_STATS="${OUTDIR}/${SAMPLE}.alignment.stats"

DEDUP_FLAGSTAT="${OUTDIR}/${SAMPLE}.deduplicated.flagstat"
DEDUP_STATS="${OUTDIR}/${SAMPLE}.deduplicated.stats"

PIPELINE_FLAGSTAT="${BAM}.flagstat"
PIPELINE_STATS="${BAM}.stats"
PIPELINE_IDXSTATS="${BAM}.idxstats"

# ============================================================
# RUN INFO
# ============================================================

echo "================================================================"
echo "BISMARK BS PIPELINE"
echo "================================================================"
echo "Sample          : $SAMPLE"
echo "R1              : $R1"
echo "R2              : $R2"
echo "Genome          : $BISMARK_GENOME"
echo "Output          : $OUTDIR"
echo "Threads         : $THREADS"
echo "Library         : directional paired-end"
echo "Deduplication   : Bismark native paired-end"
echo "MAPQ filtering  : none inside Bismark pipeline"
echo "Started         : $(date)"
echo "================================================================"


# ============================================================
# STEP 1 / 7
# BISMARK ALIGNMENT
#
# BS library is directional paired-end.
#
# Bismark default is directional, therefore:
#
#   DO NOT add --non_directional
#
# ============================================================

echo
echo "================================================================"
echo "[1/7] BISMARK ALIGNMENT"
echo "================================================================"

bismark \
    --genome "$BISMARK_GENOME" \
    --bowtie2 \
    -p "$THREADS" \
    --temp_dir "${OUTDIR}/tmp" \
    --output_dir "$OUTDIR" \
    --basename "$SAMPLE" \
    -1 "$R1" \
    -2 "$R2"


[[ -s "$NATIVE_BAM" ]] || {
    echo "[ERROR] Expected Bismark paired-end BAM was not created:"
    echo "        $NATIVE_BAM"
    exit 1
}

echo
echo "[OK] Native Bismark BAM:"
echo "     $NATIVE_BAM"


# ============================================================
# STEP 2 / 7
# ALIGNMENT QC — BEFORE DEDUPLICATION
#
# These statistics describe the aligner itself.
# They must therefore be calculated before duplicate removal.
# ============================================================

echo
echo "================================================================"
echo "[2/7] PRE-DEDUP ALIGNMENT QC"
echo "================================================================"

samtools flagstat \
    -@ "$THREADS" \
    "$NATIVE_BAM" \
    > "$ALIGN_FLAGSTAT"

samtools stats \
    -@ "$THREADS" \
    "$NATIVE_BAM" \
    > "$ALIGN_STATS"

echo "[OK] Alignment flagstat:"
echo "     $ALIGN_FLAGSTAT"

echo "[OK] Alignment stats:"
echo "     $ALIGN_STATS"


# ============================================================
# STEP 3 / 7
# BISMARK-NATIVE PAIRED-END DEDUPLICATION
# ============================================================
echo
echo "================================================================"
echo "[3/7] BISMARK PAIRED-END DEDUPLICATION"
echo "================================================================"

DEDUP_PREFIX="${SAMPLE}_pe"

deduplicate_bismark \
    --paired \
    --bam \
    --output_dir "$OUTDIR" \
    --outfile "$DEDUP_PREFIX" \
    "$NATIVE_BAM"

[[ -s "$DEDUP_BAM" ]] || {
    echo "[ERROR] Expected deduplicated Bismark BAM was not created:"
    echo "        $DEDUP_BAM"
    echo
    echo "Files in OUTDIR:"
    ls -lh "$OUTDIR"
    exit 1
}

echo
echo "[OK] Deduplicated Bismark BAM:"
echo "     $DEDUP_BAM"


# ============================================================
# STEP 4 / 7
# DEDUPLICATED BAM QC
# ============================================================

echo
echo "================================================================"
echo "[4/7] POST-DEDUP QC"
echo "================================================================"

samtools flagstat \
    -@ "$THREADS" \
    "$DEDUP_BAM" \
    > "$DEDUP_FLAGSTAT"

samtools stats \
    -@ "$THREADS" \
    "$DEDUP_BAM" \
    > "$DEDUP_STATS"


PRE_READS=$(
    samtools view -c "$NATIVE_BAM"
)

POST_READS=$(
    samtools view -c "$DEDUP_BAM"
)

REMOVED_READS=$(( PRE_READS - POST_READS ))

if [[ "$PRE_READS" -gt 0 ]]; then

    DUP_PCT=$(
        awk \
            -v pre="$PRE_READS" \
            -v removed="$REMOVED_READS" \
            'BEGIN {
                printf "%.4f", 100.0 * removed / pre
            }'
    )

else
    DUP_PCT="NA"
fi


echo
echo "Deduplication summary:"
echo "  Reads before dedup : $PRE_READS"
echo "  Reads after dedup  : $POST_READS"
echo "  Reads removed      : $REMOVED_READS"
echo "  Removed (%)        : $DUP_PCT"

echo
echo "[OK] Deduplicated flagstat:"
echo "     $DEDUP_FLAGSTAT"

echo "[OK] Deduplicated stats:"
echo "     $DEDUP_STATS"


# ============================================================
# STEP 5 / 7
# PREPARE PIPELINE-STANDARD BAM
#
# IMPORTANT:
#
# This is built from DEDUP_BAM.
#
# The generic downstream BAM filter must NOT run markdup again
# for this Bismark branch.
# ============================================================

echo
echo "================================================================"
echo "[5/7] PREPARING PIPELINE-STANDARD DEDUPLICATED BAM"
echo "================================================================"

samtools sort \
    -@ "$THREADS" \
    -o "$BAM" \
    "$DEDUP_BAM"

samtools index \
    -@ "$THREADS" \
    "$BAM"


samtools flagstat \
    -@ "$THREADS" \
    "$BAM" \
    > "$PIPELINE_FLAGSTAT"

samtools stats \
    -@ "$THREADS" \
    "$BAM" \
    > "$PIPELINE_STATS"

samtools idxstats \
    "$BAM" \
    > "$PIPELINE_IDXSTATS"


echo
echo "[OK] Pipeline BAM:"
echo "     $BAM"

echo "[OK] Pipeline BAM index:"
echo "     ${BAM}.bai"


# ============================================================
# STEP 6 / 7
# BISMARK METHYLATION EXTRACTION
#
# CRITICAL:
#
# Extraction is performed from DEDUP_BAM.
#
# Therefore:
#
#   CG / CHG / CHH counts
#   methylation percentages
#   CX report
#   bedGraph
#
# all describe the deduplicated library.
#
# No additional MAPQ>=20 filter is applied here.
# ============================================================

echo
echo "================================================================"
echo "[6/7] BISMARK METHYLATION EXTRACTION — DEDUPLICATED BAM"
echo "================================================================"

bismark_methylation_extractor \
    --paired-end \
    --gzip \
    --bedGraph \
    --CX \
    --cytosine_report \
    --multicore "${BISMARK_EXTRACT_THREADS:-1}" \
    --genome_folder "$BISMARK_GENOME" \
    --output_dir "$OUTDIR" \
    "$DEDUP_BAM"

# ============================================================
# SANITY CHECK FOR METHYLATION OUTPUT
# ============================================================

echo
echo "[*] Checking Bismark methylation outputs..."

CX_REPORT=$(
    find "$OUTDIR" \
        -maxdepth 1 \
        -type f \
        \( \
            -name '*CX_report*.txt' \
            -o \
            -name '*CX_report*.txt.gz' \
        \) \
        | head -n 1
)

if [[ -n "${CX_REPORT:-}" ]]; then

    echo "[OK] Cytosine report:"
    echo "     $CX_REPORT"

else

    echo "[WARNING] CX report was not detected automatically."
    echo "[WARNING] Inspect:"
    echo "          $OUTDIR"
fi


# ============================================================
# STEP 7 / 7
# MULTIQC
# ============================================================

echo
echo "================================================================"
echo "[7/7] MULTIQC"
echo "================================================================"

# MultiQC is supplied by the configured Bismark environment.
command -v multiqc >/dev/null || { echo "ERROR: multiqc missing from active environment" >&2; exit 127; }

multiqc \
    "$OUTDIR" \
    -o "${OUTDIR}/multiqc_report" \
    -n "${SAMPLE}_multiqc_report" \
    --force


# ============================================================
# FINAL SUMMARY
# ============================================================

echo
echo "================================================================"
echo "BISMARK PIPELINE COMPLETED SUCCESSFULLY"
echo "================================================================"

echo
echo "Sample:"
echo "  $SAMPLE"

echo
echo "Library:"
echo "  Directional paired-end BS"

echo
echo "ALIGNMENT:"
echo "  Native BAM:"
echo "    $NATIVE_BAM"
echo
echo "  Reads:"
echo "    $PRE_READS"

echo
echo "DEDUPLICATION:"
echo "  Deduplicated BAM:"
echo "    $DEDUP_BAM"
echo
echo "  Reads retained:"
echo "    $POST_READS"
echo
echo "  Reads removed:"
echo "    $REMOVED_READS"
echo
echo "  Removed (%):"
echo "    $DUP_PCT"

echo
echo "CUSTOM-PIPELINE INPUT:"
echo "  Sorted deduplicated BAM:"
echo "    $BAM"
echo
echo "  Index:"
echo "    ${BAM}.bai"

echo
echo "QC FILES:"
echo "  Pre-dedup flagstat:"
echo "    $ALIGN_FLAGSTAT"
echo
echo "  Pre-dedup stats:"
echo "    $ALIGN_STATS"
echo
echo "  Post-dedup flagstat:"
echo "    $DEDUP_FLAGSTAT"
echo
echo "  Post-dedup stats:"
echo "    $DEDUP_STATS"
echo
echo "  Pipeline flagstat:"
echo "    $PIPELINE_FLAGSTAT"
echo
echo "  Pipeline stats:"
echo "    $PIPELINE_STATS"
echo
echo "  Pipeline idxstats:"
echo "    $PIPELINE_IDXSTATS"

echo
echo "METHYLATION:"
echo "  Extraction source:"
echo "    $DEDUP_BAM"

if [[ -n "${CX_REPORT:-}" ]]; then
    echo
    echo "  Cytosine report:"
    echo "    $CX_REPORT"
fi

echo
echo "MULTIQC:"
echo "  ${OUTDIR}/multiqc_report/${SAMPLE}_multiqc_report.html"

echo
echo "Started / finished:"
echo "  Finished: $(date)"

echo
echo "================================================================"
```
