## Supplementary material for "Enhanced Tet-assisted Pyridine Borane Sequencing enables quantitative 5-methylcytosine profiling in DNA and RNA": SI_RNA-TAPS_pipeline: run_bwa_mem2.sh

```
#!/bin/bash
# Created by Serhiy Voychuk (svoychuk@hotmail.com), Dr. Pascal Giehr group, LMU, Munchen, 2026
#SBATCH --job-name=BWA_DNA
#SBATCH --mem=32G
#SBATCH --cpus-per-task=16

if [[ "${1:-}" == --help || "${1:-}" == -h ]];then
  cat <<'WORKER_HELP'
ModTrace — BWA-MEM2 aligner
=================================

USAGE
  bash aligners/run_bwa_mem2.sh --help
  --sample NAME --r1 FILE --r2 FILE --out DIR --reference PATH --index PATH --threads N --log-dir DIR

INPUT CONTRACT (environment variables)
  SAMPLE R1 R2 OUTDIR INDEX LOG_DIR SLURM_CPUS_PER_TASK
  All input/output paths are supplied by the caller; no hard-coded user directories.

OUTPUT
  Sorted BAM in OUTDIR

REQUIREMENTS
  bwa-mem2 samtools
  Run in a prepared environment (or use CONFIG stage-specific *_ENV via master).

EXAMPLE
  bash aligners/run_bwa_mem2.sh --help
WORKER_HELP
  exit 0
fi
# Standalone CLI adapter. With no flags, preserve established environment-variable interface.
while (($#)); do
  case "$1" in
    --sample|--r1|--r2|--out|--reference|--index|--threads|--log-dir)
      (($# >= 2)) || { echo "Missing argument for $1" >&2; exit 2; }
      case "$1" in
        --sample) SAMPLE="$2";; --r1) R1="$2";; --r2) R2="$2";;
        --out) OUT_DIR="$2"; OUTDIR="$2";; --reference) REF_FASTA="$2"; BISMARK_GENOME="$2";;
        --index) INDEX="$2";; --threads) SLURM_CPUS_PER_TASK="$2";; --log-dir) LOG_DIR="$2";;
      esac
      shift 2;;
    *) echo "Unsupported option: $1" >&2; exit 2;;
  esac
done
set -eo pipefail
trap 'echo "!!! SCRIPT FAILED at line $LINENO" >&2; exit 1' ERR

# ============================================================
# ENVIRONMENT
# ============================================================


# ============================================================
# REQUIRED VARIABLES
# ============================================================

: "${SAMPLE:?SAMPLE not set}"
: "${R1:?R1 not set}"
: "${R2:?R2 not set}"
: "${OUTDIR:?OUTDIR not set}"
: "${INDEX:?INDEX not set}"

# ============================================================
# VALIDATION
# ============================================================

if [[ ! -f "$R1" ]]; then
    echo "[ERROR] R1 not found: $R1" >&2
    exit 1
fi

if [[ ! -f "$R2" ]]; then
    echo "[ERROR] R2 not found: $R2" >&2
    exit 1
fi

mkdir -p "$OUTDIR"
mkdir -p "${LOG_DIR:?LOG_DIR required}"

THREADS="${SLURM_CPUS_PER_TASK:-16}"

BAM="${OUTDIR}/${SAMPLE}.sorted.bam"


# ============================================================
# RUN INFO
# ============================================================

echo "============================================================"
echo "BWA-MEM2 DNA alignment"
echo "============================================================"
echo "Sample  : $SAMPLE"
echo "R1      : $R1"
echo "R2      : $R2"
echo "Index   : $INDEX"
echo "Output  : $OUTDIR"
echo "Threads : $THREADS"
echo "Started : $(date)"
echo "============================================================"


# ============================================================
# ALIGNMENT
#
# Query-name sort
#     ↓
# fixmate
#     ↓
# coordinate sort
# ============================================================

echo
echo "[1/4] Running BWA-MEM2 alignment..."

bwa-mem2 mem \
    -t "$THREADS" \
    -R "@RG\tID:${SAMPLE}\tSM:${SAMPLE}\tPL:ILLUMINA\tLB:${SAMPLE}" \
    "$INDEX" \
    "$R1" \
    "$R2" \
| samtools sort \
    -n \
    -@ "$THREADS" \
    - \
| samtools fixmate \
    -m \
    - \
    - \
| samtools sort \
    -@ "$THREADS" \
    -o "$BAM" \
    -


# ============================================================
# INDEX
# ============================================================

echo
echo "[2/4] Indexing BAM..."

samtools index \
    -@ "$THREADS" \
    "$BAM"


# ============================================================
# ALIGNMENT STATISTICS
# ============================================================

echo
echo "[3/4] Generating BAM statistics..."

samtools flagstat \
    -@ "$THREADS" \
    "$BAM" \
    > "${BAM}.flagstat"

samtools stats \
    -@ "$THREADS" \
    "$BAM" \
    > "${BAM}.stats"

samtools idxstats \
    "$BAM" \
    > "${BAM}.idxstats"


# ============================================================
# MULTIQC
# ============================================================

echo
echo "[4/4] Generating MultiQC report..."


mkdir -p "${OUTDIR}/multiqc_report"

multiqc \
    "$OUTDIR" \
    -o "${OUTDIR}/multiqc_report" \
    -n "${SAMPLE}_multiqc_report" \
    --force


# ============================================================
# SUMMARY
# ============================================================

echo
echo "============================================================"
echo "FLAGSTAT"
echo "============================================================"

cat "${BAM}.flagstat"

echo
echo "============================================================"
echo "BWA-MEM2 finished successfully"
echo "============================================================"
echo "Finished : $(date)"
echo "BAM      : $BAM"
echo "BAI      : ${BAM}.bai"
echo "Flagstat : ${BAM}.flagstat"
echo "Stats    : ${BAM}.stats"
echo "Idxstats : ${BAM}.idxstats"
echo "MultiQC  : ${OUTDIR}/multiqc_report/${SAMPLE}_multiqc_report.html"
echo "============================================================"
```
