## Supplementary material for "Enhanced Tet-assisted Pyridine Borane Sequencing enables quantitative 5-methylcytosine profiling in DNA and RNA": SI_RNA-TAPS_pipeline: run_bwa_meth.sh

```
#!/bin/bash
# Created by Serhiy Voychuk (svoychuk@hotmail.com), Dr. Pascal Giehr group, LMU, Munchen, 2026
#SBATCH --job-name=BWA_METH
#SBATCH --mem=32G
#SBATCH --cpus-per-task=16

if [[ "${1:-}" == --help || "${1:-}" == -h ]];then
  cat <<'WORKER_HELP'
ModTrace — bwa-meth aligner
=================================

USAGE
  bash aligners/run_bwa_meth.sh --help
  --sample NAME --r1 FILE --r2 FILE --out DIR --reference PATH --index PATH --threads N --log-dir DIR

INPUT CONTRACT (environment variables)
  SAMPLE R1 R2 OUT_DIR WORK_DIR REF_FASTA LOG_DIR SLURM_CPUS_PER_TASK
  All input/output paths are supplied by the caller; no hard-coded user directories.

OUTPUT
  Sorted BAM in OUT_DIR

REQUIREMENTS
  bwa-meth samtools
  Run in a prepared environment (or use CONFIG stage-specific *_ENV via master).

EXAMPLE
  bash aligners/run_bwa_meth.sh --help
WORKER_HELP
  exit 0
fi
# Standalone CLI adapter. With no flags, preserve established environment-variable interface.
while (($#)); do
  case "$1" in
    --sample|--r1|--r2|--out|--reference|--index|--threads|--log-dir)
      (($# >= 2)) || { echo "Missing argument for $1" >&2; exit 2; }
      case "$1" in
        --sample) SAMPLE="$2";; --r1) R1="$2";; --r2) R2="$2";;
        --out) OUT_DIR="$2"; OUTDIR="$2";; --reference) REF_FASTA="$2"; BISMARK_GENOME="$2";;
        --index) INDEX="$2";; --threads) SLURM_CPUS_PER_TASK="$2";; --log-dir) LOG_DIR="$2";;
      esac
      shift 2;;
    *) echo "Unsupported option: $1" >&2; exit 2;;
  esac
done
set -eo pipefail
trap 'echo "!!! SCRIPT FAILED at line $LINENO" >&2; exit 1' ERR


mkdir -p "$WORK_DIR"

R1="${R1:-${WORK_DIR}_R1.fastq.gz}"
R2="${R2:-${WORK_DIR}_R2.fastq.gz}"
THREADS="${SLURM_CPUS_PER_TASK:-8}"

# =========================================================
# Manage bwa-meth indexes safely
# =========================================================
# A shared reference may lack bwa-meth indexes or be read-only.
# Create a local working reference copy in the sample directory if needed.
LOCAL_REF_DIR="${OUT_DIR}/tmp/${SAMPLE}"
mkdir -p "$LOCAL_REF_DIR"
LOCAL_REF="$LOCAL_REF_DIR/$(basename "$REF_FASTA")"

if [ ! -f "$LOCAL_REF" ]; then
    echo "Copying reference to local work dir: $LOCAL_REF"
    cp "$REF_FASTA" "$LOCAL_REF"
    # Copy an existing FASTA index to save time
    if [ -f "${REF_FASTA}.fai" ]; then
        cp "${REF_FASTA}.fai" "$LOCAL_REF.fai"
    fi
fi

# Check bwa-meth indexes for the local reference
BWAMETH_INDEX="${LOCAL_REF}.bwameth.c2t"

if [ ! -f "$BWAMETH_INDEX" ]; then
    echo "=== Generating bwa-meth index for local reference... ==="
    bwameth.py index "$LOCAL_REF"
    echo "=== bwa-meth index generation completed ==="
else
    echo "Found existing bwa-meth index for reference."
    touch "${LOCAL_REF}.bwameth."* 2>/dev/null || true
fi

# Use the local reference for alignment
ACTIVE_REF="$LOCAL_REF"
# =========================================================

echo "Running bwameth.py for sample ${SAMPLE}..."
bwameth.py \
    --threads "$THREADS" \
    --reference "$ACTIVE_REF" \
    --read-group "@RG\tID:${SAMPLE}\tSM:${SAMPLE}" \
    "$R1" "$R2" | samtools sort -@ "$THREADS" -o "${OUT_DIR}/${SAMPLE}.sorted.bam"

echo "Indexing sorted BAM..."
samtools index -@ "$THREADS" "${OUT_DIR}/${SAMPLE}.sorted.bam"

# Generate statistics for inspection and MultiQC
echo "----- Generating alignment statistics -----"
samtools flagstat -@ "$THREADS" "${OUT_DIR}/${SAMPLE}.sorted.bam" > "${OUT_DIR}/${SAMPLE}.sorted.bam.flagstat"
samtools stats -@ "$THREADS" "${OUT_DIR}/${SAMPLE}.sorted.bam" > "${OUT_DIR}/${SAMPLE}.sorted.bam.stats"

# Generate the sample MultiQC report
echo "----- Generating individual MultiQC report -----"
mkdir -p "${OUT_DIR}/multiqc_report"

multiqc "${OUT_DIR}" -o "${OUT_DIR}/multiqc_report" -n "${SAMPLE}_multiqc_report" --force

cat "${OUT_DIR}/${SAMPLE}.sorted.bam.flagstat"

echo "BWA-meth finished successfully at $(date)"
echo "Output BAM   : ${OUT_DIR}/${SAMPLE}.sorted.bam"
```
