## Supplementary material for "Enhanced Tet-assisted Pyridine Borane Sequencing enables quantitative 5-methylcytosine profiling in DNA and RNA": SI_RNA-TAPS_pipeline: run_star.sh

```
#!/usr/bin/env bash
# Created by Serhiy Voychuk (svoychuk@hotmail.com), Dr. Pascal Giehr group, LMU, Munchen, 2026
#SBATCH --job-name=STAR_RNA
#SBATCH --cpus-per-task=16
#SBATCH --mem=32G
#SBATCH --time=12:00:00
if [[ "${1:-}" == --help || "${1:-}" == -h ]];then
  cat <<'WORKER_HELP'
ModTrace — STAR RNA aligner
=================================

USAGE
  bash aligners/run_star.sh --help
  --sample NAME --r1 FILE --r2 FILE --out DIR --reference PATH --index PATH --threads N --log-dir DIR

INPUT CONTRACT (environment variables)
  SAMPLE R1 R2 OUT_DIR INDEX REFERENCE SLURM_CPUS_PER_TASK
  All input/output paths are supplied by the caller; no hard-coded user directories.

OUTPUT
  STAR sorted BAM and alignment logs

REQUIREMENTS
  STAR samtools
  Run in a prepared environment (or use CONFIG stage-specific *_ENV via master).

EXAMPLE
  bash aligners/run_star.sh --help
WORKER_HELP
  exit 0
fi
# Standalone CLI adapter. With no flags, preserve established environment-variable interface.
while (($#)); do
  case "$1" in
    --sample|--r1|--r2|--out|--reference|--index|--threads|--log-dir)
      (($# >= 2)) || { echo "Missing argument for $1" >&2; exit 2; }
      case "$1" in
        --sample) SAMPLE="$2";; --r1) R1="$2";; --r2) R2="$2";;
        --out) OUT_DIR="$2"; OUTDIR="$2";; --reference) REFERENCE="$2";;
        --index) INDEX="$2";; --threads) SLURM_CPUS_PER_TASK="$2";; --log-dir) LOG_DIR="$2";;
      esac
      shift 2;;
    *) echo "Unsupported option: $1" >&2; exit 2;;
  esac
done
set -eo pipefail

# Master dispatcher -> STAR worker interface.
: "${SAMPLE:?Missing SAMPLE}"
: "${R1:?Missing R1}"
: "${R2:?Missing R2}"
: "${OUT_DIR:?Missing OUT_DIR}"
: "${INDEX:?Missing INDEX}"
: "${REFERENCE:?Missing REFERENCE (RefGenome or RefTranscriptome)}"
case "$REFERENCE" in
    RefGenome|RefTranscriptome) ;;
    *) echo "ERROR: REFERENCE must be RefGenome or RefTranscriptome, got '$REFERENCE'" >&2; exit 2 ;;
esac
for f in "$R1" "$R2" "$INDEX/genomeParameters.txt" "$INDEX/Genome" "$INDEX/SA" "$INDEX/SAindex"; do
    [[ -s "$f" ]] || { echo "ERROR: Missing/empty input $f" >&2; exit 2; }
done
[[ "$R1" == *.gz && "$R2" == *.gz ]] || { echo "ERROR: expected gzipped FASTQ" >&2; exit 2; }


command -v STAR >/dev/null
command -v samtools >/dev/null
THREADS="${SLURM_CPUS_PER_TASK:-16}"
mkdir -p "$OUT_DIR"
PREFIX="$OUT_DIR/${SAMPLE}_"
BAM="${PREFIX}Aligned.sortedByCoord.out.bam"
MARKER="$OUT_DIR/${SAMPLE}_STAR.complete"
if [[ -e "$BAM" || -e "$MARKER" ]]; then
    echo "ERROR: Existing STAR output found for $SAMPLE: $BAM; refuse overwrite (use new WORK_DIR or archive old run)" >&2
    exit 3
fi
printf 'sample\t%s\nreference\t%s\nindex\t%s\nr1\t%s\nr2\t%s\nstar_version\t%s\n' \
    "$SAMPLE" "$REFERENCE" "$INDEX" "$R1" "$R2" "$(STAR --version)" > "$OUT_DIR/${SAMPLE}_STAR_run_parameters.tsv"

args=(
 --genomeDir "$INDEX"
 --readFilesIn "$R1" "$R2"
 --readFilesCommand zcat
 --runThreadN "$THREADS"
 --outFileNamePrefix "$PREFIX"
 --outSAMtype BAM SortedByCoordinate
 --outSAMattributes NH HI AS NM MD XS
 --outSAMmapqUnique 255
 --outFilterMultimapNmax 20
 --outFilterMismatchNmax 999
 --outFilterMismatchNoverLmax 0.07
)
PROJECTION="${STAR_TRANSCRIPTOME_PROJECTION:-FALSE}"
if [[ "$REFERENCE" == "RefTranscriptome" && "$PROJECTION" == "TRUE" ]]; then
    echo "ERROR: Projection is only available for RefGenome" >&2; exit 2
fi
if [[ "$REFERENCE" == "RefTranscriptome" ]]; then
    args+=(--outFilterType Normal --alignIntronMax 1 --alignMatesGapMax 10000)
else
    args+=(--outFilterType BySJout --alignSJoverhangMin 8 --alignSJDBoverhangMin 1 \
           --alignIntronMin 20 --alignIntronMax 10000 --alignMatesGapMax 10000)
    if [[ "$PROJECTION" == "TRUE" ]]; then
        for ann in exonInfo.tab exonGeTrInfo.tab geneInfo.tab transcriptInfo.tab; do
            [[ -s "$INDEX/$ann" ]] || { echo "ERROR: Projection annotation missing: $INDEX/$ann" >&2; exit 2; }
        done
        args+=(--quantMode TranscriptomeSAM GeneCounts --quantTranscriptomeBan Singleend)
    else
        args+=(--quantMode GeneCounts)
    fi
fi
printf '%q ' STAR "${args[@]}" > "$OUT_DIR/${SAMPLE}_STAR_command.sh"
printf '\n' >> "$OUT_DIR/${SAMPLE}_STAR_command.sh"
STAR "${args[@]}"
if [[ "$REFERENCE" == "RefGenome" && "$PROJECTION" == "TRUE" ]]; then
   TXBAM="${PREFIX}Aligned.toTranscriptome.out.bam"
   [[ -s "$TXBAM" ]] || { echo "ERROR: STAR projection BAM missing" >&2; exit 4; }
   samtools quickcheck -v "$TXBAM"
   # Transcriptome-projected BAM is not coordinate sorted; sort/index separately.
   samtools sort -@ "$THREADS" -m 750M -o "${PREFIX}Aligned.toTranscriptome.sorted.bam" "$TXBAM"
   samtools index -@ "$THREADS" "${PREFIX}Aligned.toTranscriptome.sorted.bam"
fi
samtools quickcheck -v "$BAM"
samtools index -@ "$THREADS" "$BAM"
samtools flagstat -@ "$THREADS" "$BAM" > "$OUT_DIR/${SAMPLE}_STAR_flagstat.txt"
[[ -s "${PREFIX}Log.final.out" ]] || { echo 'ERROR: STAR final log missing' >&2; exit 4; }
touch "$MARKER"
echo "COMPLETE $SAMPLE $REFERENCE $BAM"
```
