## Supplementary material for "Enhanced Tet-assisted Pyridine Borane Sequencing enables quantitative 5-methylcytosine profiling in DNA and RNA": SI_RNA-TAPS_pipeline: bismark_genome.sh

```
#!/usr/bin/env bash
# Created by Serhiy Voychuk (svoychuk@hotmail.com), Dr. Pascal Giehr group, LMU, Munchen, 2026
# Example configuration for the Arabidopsis paired-end test libraries.
# Pipeline source files are selected via BASE (repository root) by run_pipeline.sh.
PROJECT_ROOT="$BASE"
# Root containing RefGen/; set MODTRACE_REFERENCE_ROOT to use existing references.
REFERENCE_ROOT="${MODTRACE_REFERENCE_ROOT:-$BASE/tests/test_data/reference}"
# LOCAL: execute directly; SLURM: submit jobs to the cluster.
EXECUTION_BACKEND=LOCAL
# DNA or RNA. Keep consistent with chemistry and aligner.
SEQ_TYPE=DNA
# BISMARK for DNA; STAR for RNA in supported workflows.
ALIGNER=BISMARK
# RefGenome or RefTranscriptome; match REFERENCE_TYPE.
REFERENCE=RefGenome
# genome or transcriptome. DNA uses genome.
REFERENCE_TYPE=genome
# DNA for DNA; RNA: AUTO, FORWARD, REVERSE or UNSTRANDED.
LIBRARY_TYPE=DNA
REPORT_TITLE="ModTrace DNA BS/TAPS RefGenome example"
# Absolute output directory. Use a new directory for each full run.
WORK_DIR="${MODTRACE_OUTPUT_ROOT:-$BASE/results}/bismark_genome"
# Reference FASTA used for counting; matching .fai index required.
REF_FASTA="$REFERENCE_ROOT/RefGen/Bismark/Arabidopsis_thaliana_TAIR10_unmasked_ensembl.fa"
# Matching GTF annotation (plain or gzip); required for RNA orientation.
ANNOTATION_GFF="$REFERENCE_ROOT/RefGen/Arabidopsis_thaliana.TAIR10.63.gtf.gz"
# STAR index directory for RNA; DNA uses BISMARK_GENOME.
ALIGN_INDEX="$REF_FASTA"
# Directory containing reference and Bisulfite_Genome index.
BISMARK_GENOME="$REFERENCE_ROOT/RefGen/Bismark"
# TRUE or FALSE; request STAR transcriptome projection for genome alignment.
STAR_TRANSCRIPTOME_PROJECTION=FALSE
# TRUE or FALSE; enable or skip trimming.
TRIMMING_REQUIRED=TRUE
# Nonnegative integer bases removed from each mate end (5P/3P).
TRIM_R1_5P=10;TRIM_R2_5P=10;TRIM_R1_3P=10;TRIM_R2_3P=10
# AUTO or NEXTERA.
TRIM_ADAPTER_MODE=AUTO
# Native Bismark deduplication is performed inside run_bismark.sh.
# Additional generic deduplication is disabled.
# RNA: CUSTOM, TRUE (SAMtools), or FALSE; DNA: FALSE (Bismark performs native deduplication).
REMOVE_DUPLICATES=FALSE
# Root containing one directory per sample; override with MODTRACE_TEST_DATA.
FASTQ_ROOT="${MODTRACE_TEST_DATA:-$BASE/tests/test_data}/DNA"
# Each entry: sample_id,group,platform,chemistry,time,fastq_directory[,aligner]. DNA chemistry: BS or TAPS.
SAMPLES=(
    "ATL1v1_BS,ATL1,Illumina,BS,0h,$FASTQ_ROOT/ATL1v1_BS,BISMARK"
    "ATL1v1_TAPS,ATL1,Illumina,TAPS,0h,$FASTQ_ROOT/ATL1v1_TAPS,BISMARK"
    "ATL2v1_BS,ATL2,Illumina,BS,0h,$FASTQ_ROOT/ATL2v1_BS,BISMARK"
    "ATL2v1_TAPS,ATL2,Illumina,TAPS,0h,$FASTQ_ROOT/ATL2v1_TAPS,BISMARK"
)
# Each entry: case_id,control_id. Both directions are evaluated.
COMPARE=(
    'ATL1v1_TAPS,ATL1v1_BS'
    'ATL2v1_TAPS,ATL2v1_BS'
)
# All filesystem paths and masks reside in this configuration (not the master).
SMOKE_TEST_ROOT=''
LOG_DIR="$WORK_DIR/logs"
SCRATCH_ROOT="$WORK_DIR/scratch"
# Positive integer maximum simultaneous jobs.
MAX_PARALLEL_JOBS=1
SLURM_PARTITION=''   # optional; omit if empty
SLURM_QOS=''         # optional; omit if empty
# SLURM CPU counts and memory requests per stage; match site resources.
SBATCH_CPUS_QC=2;SBATCH_MEM_QC=7G
SBATCH_CPUS_TRIM=2;SBATCH_MEM_TRIM=7G
SBATCH_CPUS_ALIGN=2;SBATCH_MEM_ALIGN=7G
SBATCH_CPUS_FILTER=2;SBATCH_MEM_FILTER=7G
SBATCH_CPUS_DEDUP=2;SBATCH_MEM_DEDUP=7G
SBATCH_CPUS_PARSE=2;SBATCH_MEM_PARSE=7G
SBATCH_CPUS_FIND=2;SBATCH_MEM_FIND=7G
SBATCH_CPUS_REPORT=2;SBATCH_MEM_REPORT=7G
STAGE_SCRIPT="$BASE/utils/run_stage.sh"
FASTQC_STARTER="$BASE/qc/run_fastqc.sh"
FASTQC_SCRIPT="$BASE/qc/fastqc_and_fix.sh"
TRIM_SCRIPT="$BASE/trimming/run_trimgalore.sh"
STAR_SCRIPT="$BASE/aligners/run_star.sh"
FILTER_SCRIPT="$BASE/filtering/filter_bam.sh"
BISMARK_SCRIPT="$BASE/aligners/run_bismark.sh"
BWA_MEM2_SCRIPT="$BASE/aligners/run_bwa_mem2.sh"
BWA_METH_SCRIPT="$BASE/aligners/run_bwa_meth.sh"
PARSE_SCRIPT="$BASE/parseBAM/run_parse_bam.sh"
RNA_DETECT_SCRIPT="$BASE/parseBAM/utils/detect_library.py"
TX_PARSE_SCRIPT="$BASE/parseBAM/parse_transcriptome_aligned_bam.py"
SPLIT_NH_SCRIPT="$BASE/parseBAM/utils/split_primary_nh.py"
MERGE_NH_SCRIPT="$BASE/parseBAM/utils/merge_nh_coverage.py"
MATRIX_VALIDATE_SCRIPT="$BASE/utils/validation/validate_matrices.py"
POSTPROCESS_SCRIPT="$BASE/utils/postprocess_find_edits.py"
DNA_PARSE_SCRIPT="$BASE/parseBAM/run_genome_parser.sh"
GENOME_PARSER_DIR="$BASE/parseBAM"
DEDUP_SCRIPT="$BASE/deduplicator/deduplicate_bam.py"
FINALIZE_SCRIPT="$BASE/parseBAM/utils/prepare_coverage_and_dss.py"
FINDEDITS_SCRIPT="$BASE/findEdits/find_edits.py"
REPORT_SCRIPT="$BASE/reports/build_report.py"
# Integer SAM flag exclusion mask (samtools view -F).
FILTER_TYPE=3332
# Minimum base quality, mapping quality and informative depth (nonnegative integer thresholds).
MIN_BQ=20;MIN_MAPQ=20;MIN_DEPTH=5
# FDR thresholds and minimum positive score differences (fractions, not percentages).
FDR_PERM=0.05;FDR_STRICT=0.01;DELTA_PERM=0.02;DELTA_STRICT=0.05
# Comma-separated reference sequence IDs; AUTO uses the FASTA index.
CHROMOSOMES_CSV='1,2,3,4,5,Mt,Pt'
# NONE or path to a BED file for excluded positions.
SNP_BED=NONE
# Mate filename patterns; preserve literal ${SAMPLE} placeholder.
R1_MASK_TEMPLATE='${SAMPLE}_R1.fastq.gz'
R2_MASK_TEMPLATE='${SAMPLE}_R2.fastq.gz'
# Positive integer thread counts per stage.
QC_THREADS=2;TRIM_THREADS=2;ALIGN_THREADS=2;FILTER_THREADS=2;PARSE_THREADS=2;DEDUP_THREADS=2;THREADS=2

# Validated Conda prefixes are selected by the environment registry.
# Set FALSE to use job's inherited PATH; TRUE is recommended when environments differ.
USE_STAGE_ENVS=TRUE

# Default environment registry lives in environment/env_settings.sh; override here if desired.
ENV_SETTINGS_FILE="$BASE/environment/env_settings.sh"
REPORT_COMPARTMENTS_JSON="$BASE/tests/test_data/report_compartments_tair10.json"
```
