## Supplementary material for "Enhanced Tet-assisted Pyridine Borane Sequencing enables quantitative 5-methylcytosine profiling in DNA and RNA": SI_RNA-TAPS_pipeline: deduplicate_bam.py

```
#!/usr/bin/env python3
# Created by Serhiy Voychuk (svoychuk@hotmail.com), Dr. Pascal Giehr group, LMU, Munchen, 2026
"""Disk-streaming strict sequence-aware paired-end BAM deduplication.

Only primary complete pairs are eligible. Exact identity: NH class plus the
reference/start/strand/CIGAR/query-sequence of R1 and R2. Incomplete or invalid
groups: incomplete VALID fragments are retained, whereas malformed groups,
missing/conflicting NH and strand-discordant fragments are rejected, matching
parse_star_direct_ab.py. No SQLite or in-RAM QNAME set.

IMPORTANT: Genome mode uses all-read BQ to choose representatives, by explicit
user decision; it is NOT identical to transcriptome reference-C BQ scoring.
The genome library orientation check is intentionally NOT inferred from BAM
reference strand alone: genomic gene orientation requires annotation.
"""
import argparse
import collections
import hashlib
import json
import os
import shutil
from pathlib import Path
import subprocess
import tempfile

import pysam


def run(args):
    inp = Path(args.input).resolve()
    out = Path(args.output).resolve()
    if not inp.is_file() or out.exists() or Path(str(out) + '.bai').exists():
        raise ValueError('Input missing or output already exists')
    # We must use lexicographic QNAME ordering: sort -n uses a DIFFERENT natural
    # comparator and cannot be merged with coreutils sorted winner names.
    help_cmd = subprocess.run(['samtools', 'sort', '--help'], capture_output=True,
                              text=True, check=False)
    if not any(line.lstrip().startswith('-N ') or line.lstrip().startswith('-N\t')
               for line in (help_cmd.stdout + help_cmd.stderr).splitlines()):
        raise RuntimeError('This samtools version lacks `sort -N` (lexicographic QNAME order). '
                           'Activate a newer samtools environment before deduplication; '
                           'do NOT replace -N with -n because the merge order differs.')
    out.parent.mkdir(parents=True, exist_ok=True)
    stats = collections.Counter()
    env = dict(os.environ, LC_ALL='C')
    scratch = Path(args.scratch or os.environ.get('SLURM_TMPDIR') or out.parent)
    scratch.mkdir(parents=True, exist_ok=True)
    with tempfile.TemporaryDirectory(prefix='dedupB_', dir=scratch) as tmpdir:
        tmp = Path(tmpdir)
        manifest = tmp / 'manifest.tsv'
        ordered = tmp / 'ordered.tsv'
        winners = tmp / 'winners.tsv'
        winner_names = tmp / 'winners.names'
        stage = tmp / 'kept.name.bam'

        fa = pysam.FastaFile(args.fasta) if args.reference_type == 'transcriptome' else None
        cache = {}

        def reference(chrom):
            if chrom not in cache:
                if len(cache) >= 128:
                    cache.clear()
                cache[chrom] = fa.fetch(chrom).upper()
            return cache[chrom]

        def score(records):
            if args.reference_type == 'genome':
                return sum(sum(r.query_qualities or []) for r in records)
            total = 0
            for r in records:
                ref = reference(r.reference_name)
                seq = (r.query_sequence or '').upper()
                quals = r.query_qualities
                for q, pos in r.get_aligned_pairs(matches_only=True):
                    if q is None or pos is None or q >= len(seq) or not 0 <= pos < len(ref):
                        continue
                    bq = int(quals[q]) if quals is not None else 99
                    if ref[pos] == 'C' and bq >= args.min_bq:
                        total += bq
            return total

        def strand_ok(r):
            if args.reference_type != 'transcriptome' or args.library_type == 'UNSTRANDED':
                return True
            expected = (not r.is_read2) if args.library_type == 'REVERSE' else r.is_read2
            return r.is_reverse == expected

        def classify(group):
            stats['input_fragments'] += 1
            qname = group[0].query_name
            reads = [r for r in group if not (r.is_secondary or r.is_supplementary or r.is_unmapped)]
            stats['nonprimary_records_ignored'] += len(group)-len(reads)
            if not reads:
                stats['empty_primary_groups_dropped'] += 1
                return None
            mates = ['R1' if r.is_read1 else 'R2' if r.is_read2 else 'SE' for r in reads]
            if len(reads) > 2 or len(set(mates)) != len(mates):
                stats['ambiguous_primary_groups_dropped'] += 1
                return None
            if not all(strand_ok(r) for r in reads):
                stats['strand_discordant_groups_dropped'] += 1
                return None
            if not all(r.has_tag('NH') for r in reads):
                stats['missing_nh_groups_dropped'] += 1
                return None
            nh = [int(r.get_tag('NH')) for r in reads]
            if any(n <= 0 for n in nh) or len(set(nh)) > 1:
                stats['conflicting_nh_groups_dropped'] += 1
                return None
            nhclass = 'NH1' if nh[0] == 1 else 'NHgt1'
            complete = (len(reads)==2 and set(mates)=={'R1','R2'}
                        and all(r.is_paired for r in reads))
            if not complete:
                stats['valid_incomplete_preserved'] += 1
                return 'unique:' + qname, 0, qname
            stats[nhclass + '_eligible_complete'] += 1
            reads.sort(key=lambda r: 0 if r.is_read1 else 1)
            signature = [(r.reference_name, r.reference_start, r.is_reverse,
                          r.cigarstring, (r.query_sequence or '').upper()) for r in reads]
            key = hashlib.blake2b(json.dumps((nhclass, signature), separators=(',', ':')).encode(),
                                  digest_size=24).hexdigest()
            return 'paired:' + key, score(reads), qname

        # First streaming scan: one compact line per fragment.
        cmd = ['samtools', 'collate', '-u', '-O', '-@', str(args.threads), str(inp), str(tmp / 'collate')]
        with open(tmp / 'collate.err', 'wb') as err, open(manifest, 'w', buffering=1024 * 1024) as dest:
            proc = subprocess.Popen(cmd, stdout=subprocess.PIPE, stderr=err)
            with pysam.AlignmentFile(proc.stdout, 'rb', check_sq=False) as bam:
                previous, group = None, []
                for r in bam.fetch(until_eof=True):
                    stats['input_records'] += 1
                    if previous is not None and r.query_name != previous:
                        classified = classify(group)
                        if classified is not None:
                            key, quality, qname = classified
                            dest.write(f'{key}\t{quality}\t{qname}\n')
                        group = []
                    group.append(r)
                    previous = r.query_name
                if group:
                    classified = classify(group)
                    if classified is not None:
                        key, quality, qname = classified
                        dest.write(f'{key}\t{quality}\t{qname}\n')
            proc.stdout.close()
            if proc.wait():
                raise RuntimeError((tmp / 'collate.err').read_text(errors='replace'))
        if fa:
            fa.close()

        # Best score descending; QNAME ascending for deterministic ties.
        subprocess.run(['sort', '-T', str(tmp), '-S', args.sort_memory,
                        '--parallel', str(args.threads), '-t', '\t', '-k1,1', '-k2,2nr',
                        '-k3,3', str(manifest), '-o', str(ordered)], check=True, env=env)
        last = None
        with open(ordered) as source, open(winners, 'w') as dest:
            for line in source:
                key, quality, qname = line.rstrip('\n').split('\t', 2)
                if key != last:
                    dest.write(qname + '\n')
                    stats['kept_fragments'] += 1
                else:
                    stats['removed_duplicate_fragments'] += 1
                last = key
        # SAMTOOLS sort -N and coreutils sort use the same lexicographic ordering.
        subprocess.run(['sort', '-T', str(tmp), '-S', args.sort_memory,
                        '--parallel', str(args.threads), str(winners), '-o', str(winner_names)],
                       check=True, env=env)
        namesorted_bam = tmp / 'input.namesorted.bam'
        sorted_cmd = ['samtools', 'sort', '-N', '-@', str(args.threads),
                      '-m', args.samtools_memory, '-T', str(tmp / 'namesort'),
                      '-O', 'BAM', '-o', str(namesorted_bam), str(inp)]
        sort_result = subprocess.run(sorted_cmd, capture_output=True, text=True, check=False)
        if sort_result.returncode != 0:
            raise RuntimeError(f'samtools lexicographic name sort failed '
                               f'(exit={sort_result.returncode}):\n{sort_result.stderr}')
        subprocess.run(['samtools', 'quickcheck', '-v', str(namesorted_bam)], check=True)
        stats['matched_unique_qnames'] = 0
        with open(winner_names) as name_file, \
                 pysam.AlignmentFile(str(namesorted_bam), 'rb', check_sq=False) as reader, \
                 pysam.AlignmentFile(stage, 'wb', header=reader.header) as dest:
                wanted = name_file.readline().rstrip('\n')
                previous_kept = None
                for r in reader.fetch(until_eof=True):
                    while wanted and wanted < r.query_name:
                        wanted = name_file.readline().rstrip('\n')
                    if wanted == r.query_name:
                        dest.write(r)
                        stats['output_records'] += 1
                        if r.query_name != previous_kept:
                            stats['matched_unique_qnames'] += 1
                            previous_kept = r.query_name
        if stats['matched_unique_qnames'] != stats['kept_fragments']:
            raise RuntimeError('Name-merge integrity error: expected '
                               f'{stats["kept_fragments"]} surviving QNAMEs but found '
                               f'{stats["matched_unique_qnames"]}. No BAM was published.')
        # Restore coordinate order, then publish only a complete BAM.
        final_tmp = tmp / 'coordinate.bam'
        subprocess.run(['samtools', 'sort', '-@', str(args.threads), '-m', args.samtools_memory,
                        '-T', str(tmp / 'coordsort'), '-o', str(final_tmp), str(stage)], check=True)
        subprocess.run(['samtools', 'quickcheck', '-v', str(final_tmp)], check=True)
        # The scratch filesystem may differ from the output filesystem (e.g. /tmp vs NFS).
        # Copy to a sibling temporary file, validate there, then publish atomically.
        publish_tmp = out.with_name(out.name + '.partial')
        if publish_tmp.exists():
            raise RuntimeError(f'Unfinished output exists; inspect manually: {publish_tmp}')
        try:
            with open(final_tmp, 'rb') as src, open(publish_tmp, 'xb') as dst:
                shutil.copyfileobj(src, dst, 4 * 1024 * 1024)
            subprocess.run(['samtools', 'quickcheck', '-v', str(publish_tmp)], check=True)
            os.replace(publish_tmp, out)
            subprocess.run(['samtools', 'index', '-@', str(args.threads), str(out)], check=True)
        finally:
            # Do not touch the published BAM; only clear an abandoned unpublished part.
            if publish_tmp.exists():
                publish_tmp.unlink()
    stats['reference_type'] = args.reference_type
    stats['input_bam'] = str(inp)
    stats['output_bam'] = str(out)
    stats['min_bq'] = args.min_bq
    stats['library_type'] = args.library_type
    stats['orientation_policy'] = ('transcript_orientation_checked'
                                    if args.reference_type == 'transcriptome'
                                    else 'genome_orientation_unresolved_no_gtf')
    stats['representative_scoring'] = ('reference_C_BQ' if args.reference_type == 'transcriptome'
                                       else 'all_aligned_read_BQ')
    Path(str(out) + '.qc.json').write_text(json.dumps(dict(stats), indent=2) + '\n')
    print(json.dumps(dict(stats), indent=2), flush=True)


def main():
    p = argparse.ArgumentParser(description=__doc__)
    p.add_argument('--input', required=True)
    p.add_argument('--output', required=True)
    p.add_argument('--reference-type', choices=('genome', 'transcriptome'), required=True)
    p.add_argument('--fasta', help='Required for transcriptome B scoring')
    p.add_argument('--library-type', choices=('REVERSE', 'FORWARD', 'UNSTRANDED'), default='REVERSE')
    p.add_argument('--min-bq', type=int, default=5)
    p.add_argument('--threads', type=int, default=4)
    p.add_argument('--sort-memory', default='2G')
    p.add_argument('--samtools-memory', default='1G')
    p.add_argument('--scratch')
    a = p.parse_args()
    if a.reference_type == 'transcriptome' and (not a.fasta or not Path(a.fasta).is_file()):
        p.error('Transcriptome reference FASTA is required')
    run(a)


if __name__ == '__main__':
    main()
```
