## Supplementary material for "Enhanced Tet-assisted Pyridine Borane Sequencing enables quantitative 5-methylcytosine profiling in DNA and RNA": SI_RNA-TAPS_pipeline: ModTrace_User_Guide.html

ModTrace | User Guide **ModTrace**User guide · 0.1.0-rc3Quick Start / README

Workflow at a glanceProject structureQuick StartInstallation and first runDownload and verify the sourceInstall and verify dependenciesRecommended first runUninstallPrepare input and configurationConfiguration fieldsRun an individual stageCommand helpRead your resultsFurther reading

Pipeline stages

1. Quality control2. Trimming3. Alignment4. BAM filtering5. RNA library orientation6. RNA duplicate removal7. Parse BAM8. FindEdits9. ReportWorking with existing results

Output File Formats

1. Full nucleotide matrix2. DSS matrices3. Bismark-derived methylation matrix4. FindEdits tables5. BED for genome browsing6. Genome parser observation table7. QC and provenance files

Reference Preparation

Prepare the configured indexPreflight checks

Conda Environments

Real-world Examples

Input dataDNA — Bismark genomeRNA — STAR genomeRNA — STAR transcriptomeCompare with and without RNA deduplicationCheck the reference resultExact matrix regression

Deduplication

Why remove duplicates?When do two fragments match?Which fragment is kept?How to enable or disable it

Bismark vs ModTrace

1. Overlapping read mates2. Base and mapping quality3. Cytosine interpretation4. Controlled comparisons5. Results from real test libraries

Scientific validation of ModTrace

Test design1. DNA counting and chemistry2. RNA matrix validationRNA coverage after deduplication3. Statistical comparisons4. Reference checks5. Cross-platform reproducibility6. Repeat the checks7. Reference and software identity

ModTrace documentation

### ModTrace — Quick Start

ModTrace detects nucleotide modification candidates from paired-end short-read DNA and RNA sequencing. It retains full nucleotide counts, produces DSS-compatible matrices and compares libraries using site-level statistics.

Supported workflows: bisulfite sequencing (BS) and TET-assisted pyridine borane sequencing (TAPS) DNA aligned with classic Bismark; RNA aligned with STAR to a genome or transcriptome. The workflow described here is for bulk paired-end libraries.

#### Workflow at a glance

RNA alignment groups: **ALL** (combined), **NH1** (unique alignments, NH=1) and **NHgt1** (multiple alignments, NH>1). NH is the SAM/BAM tag for the number of reported alignments.

FASTQFASTQ QCand trimmingAlignmentBAM parsingFindEditsGlobal coverage matrixAll nucleotide countsDSS-compatible matrixInformative N / target XSample-to-sample comparisonTested sites and candidatesBAM filtering, RNA orientation and optional duplicate removal precede parsing; HTML summarises the run.

#### Project structure

```
ModTrace/
├── run_pipeline.sh       Main entry point
├── configs/              Three example configurations
├── environment/          Conda profiles and registry
├── qc/                   Read quality control
├── trimming/             Adapter and end trimming
├── aligners/             Bismark and STAR workers
├── filtering/            BAM filtering
├── deduplicator/         RNA duplicate removal
├── parseBAM/             Genome and transcriptome counting
│   └── utils/            Parsing helpers and matrix preparation
├── findEdits/            Site-level comparisons
├── reports/              HTML report generation
├── utils/                Shared utilities and validation
├── tests/                Tests, fixtures and test data layout
└── docs/                 User documentation
```

#### Quick Start

Run from the ModTrace directory on Linux or WSL with Bash, Python 3 and Conda available. Prepare the FASTQ files, indexed references and configuration before running an analysis.

**Your own data**

```
bash run_pipeline.sh --install
bash run_pipeline.sh my_config.sh
```

**STAR genome example**

```
bash run_pipeline.sh --install --star
bash run_pipeline.sh star_genome.sh
```

The example requires the original RNA FASTQ files in `tests/test_data/RNA/` and the prepared TAIR10 reference tree (see Real-world examples). A bare example filename is resolved in `configs/` if no local file exists. The full run checks input paths, reference/index presence and required environments before starting stages.

#### Installation and first run

##### Download and verify the source

Linux or WSL, Bash, Python 3, GNU core utilities, `flock` (util-linux) and Conda are required. Internet access is needed to create environments. SLURM is optional and is not installed by ModTrace. Choose a new installation directory; do not overwrite an existing installation. Run the following from the directory containing the downloaded archive and its checksum (replace filenames if the release filename differs):

```
(
    set -euo pipefail
    sha256sum -c ModTrace_v0.1.0-rc3.tar.gz.sha256
    DEST="$HOME/software/ModTrace"
    test ! -e "$DEST" || { echo "Installation already exists" >&2; exit 1; }
    mkdir -p "$DEST"
    tar -xzf ModTrace_v0.1.0-rc3.tar.gz -C "$DEST" --strip-components=1
    cd "$DEST"
    sha256sum -c SOURCE_FILES.sha256
    bash run_pipeline.sh --version
)
```

##### Install and verify dependencies

```
cd "$HOME/software/ModTrace"
command -v conda
conda --version
conda env list
bash run_pipeline.sh --env-status
bash run_pipeline.sh --install
for PROFILE in core qc trim star bismark; do
    bash run_pipeline.sh --check-env "$PROFILE" || exit 1
done
bash run_pipeline.sh --env-status
```

For a cluster, additionally check `command -v sbatch` and `sinfo`. Existing environments do not need to be deleted or renamed. `--install` checks or creates the five supported profiles (core, qc, trim, star, bismark); `--install --star` and `--install --bismark` include the common profiles automatically. New prefixes are private to this installation under `.modtrace/environments/modtrace-PROFILE`; registered compatible environments are reused without ownership transfer. Use `--make_env PROFILE` to create a single private prefix, or register an existing one. Dry runs do not install packages.

```
bash run_pipeline.sh --install --star --dry-run
bash run_pipeline.sh --make_env star
bash run_pipeline.sh --set-env core /absolute/path/to/existing/environment
bash run_pipeline.sh --check-env core
```

##### Recommended first run

Before analysing your own data, run the supplied example using the matching original FASTQ subsets (20,000 paired-end fragments per library) and reference files. In our small-example tests, a run can typically complete in about 10 minutes or less on suitable hardware; this is an indicative estimate, not a guarantee, and excludes installation, reference indexing and scheduler queue time. On a cluster, run computational stages on allocated compute nodes rather than the login node.

```
bash run_pipeline.sh star_genome.sh --validate
bash run_pipeline.sh star_genome.sh
python3 tests/check_example_results.py --run results/star_genome --example star_genome
```

If the original FASTQ files or reference indexes are not present, obtain or prepare them first; see Real-world examples and Reference preparation. The data-inclusive distribution may also provide `expected_matrix_checksums.tsv`; compare exact decompressed matrix bytes with `python3 tests/check_matrix_checksums.py --run-root results --workflow star_genome`.

##### Uninstall

```
bash run_pipeline.sh --uninstall --dry-run
bash run_pipeline.sh --uninstall
bash run_pipeline.sh --uninstall --all --dry-run
bash run_pipeline.sh --uninstall --all
```

Review the plan, then type `UNINSTALL` to confirm (or explicitly use `--yes` in a controlled script). Choose either uninstall mode before removing the software; after ordinary uninstall the entry point is gone. Both modes preserve original FASTQ, external references, reference indexes, reused Conda environments, modified source files and other user files. `--all` additionally removes completed, unchanged, owned output trees created in new directories within this installation. External, pre-existing, partial, modified and untracked results are preserved. Ownership records and source checksum evidence remain. Do not uninstall while any pipeline controllers or cluster jobs from this installation are active. A moved installation is not eligible for automated removal of its recorded resources.

#### Prepare input and configuration

Prepare paired FASTQ files, an indexed reference FASTA, matching GTF and the appropriate aligner index. See Reference preparation.

Choose one of the three configurations:

| Configuration | Analysis |
| --- | --- |
| `configs/bismark_genome.sh` | DNA BS/TAPS, Bismark |
| `configs/star_genome.sh` | RNA, STAR genome |
| `configs/star_transcriptome.sh` | RNA, STAR transcriptome |

The examples use the Arabidopsis test data layout described in Real-world examples. For your own experiment, copy a configuration and edit the input paths, sample metadata, chemistry, reference, quality thresholds and output directory.

```
cp configs/star_genome.sh my_config.sh
# Edit my_config.sh before execution.
bash run_pipeline.sh my_config.sh --validate
bash run_pipeline.sh my_config.sh --dry-run
bash run_pipeline.sh my_config.sh
```

The `SAMPLES` array contains comma-separated entries in this order:

```
sample_id,group,platform,chemistry,time,fastq_directory[,aligner]
```

`group`, `platform` and `time` are sample metadata. `chemistry` identifies BS or TAPS for DNA, or the RNA library treatment such as TAPS, PB or UT. The optional seventh field selects the aligner. `COMPARE` lists pairs of sample IDs; both comparison directions are calculated. Use matching FASTQ mate masks for each sample.

Use a new output directory for a full run. `--validate` checks configured paths; `--dry-run` previews execution. Neither performs alignment. A complete run executes the applicable stages in order.

##### Configuration fields

| Field | Values / meaning |
| --- | --- |
| `SEQ_TYPE`, `ALIGNER` | DNA + BISMARK, or RNA + STAR |
| `REFERENCE`, `REFERENCE_TYPE` | RefGenome + genome, or RefTranscriptome + transcriptome (RNA) |
| `REF_FASTA`, `ANNOTATION_GFF` | Matching FASTA with `.fai`, and GTF annotation |
| `ALIGN_INDEX`, `BISMARK_GENOME` | STAR index directory or Bismark genome/index directory |
| `LIBRARY_TYPE` | DNA; RNA: AUTO, FORWARD, REVERSE, UNSTRANDED |
| `TRIMMING_REQUIRED`, `TRIM_ADAPTER_MODE` | TRUE/FALSE; AUTO/NEXTERA |
| `TRIM_R1_5P`, `TRIM_R1_3P`, `TRIM_R2_5P`, `TRIM_R2_3P` | Number of bases clipped from each end |
| `REMOVE_DUPLICATES` | RNA: CUSTOM, TRUE or FALSE; DNA: FALSE (native Bismark deduplication) |
| `FILTER_TYPE`, `MIN_BQ`, `MIN_MAPQ`, `MIN_DEPTH` | SAM exclusion mask and integer quality/depth thresholds |
| `FDR_PERM`, `FDR_STRICT`, `DELTA_PERM`, `DELTA_STRICT` | Fractions for statistical and effect-size thresholds |
| `CHROMOSOMES_CSV` | Reference sequence IDs or AUTO |
| `SNP_BED` | NONE or BED path |
| `WORK_DIR` | Absolute output directory |
| `EXECUTION_BACKEND` | LOCAL or SLURM |
| `MAX_PARALLEL_JOBS`, `*_THREADS`, `SBATCH_CPUS_*`, `SBATCH_MEM_*` | Execution resources |
| `R1_MASK_TEMPLATE`, `R2_MASK_TEMPLATE` | Filename masks containing literal `${SAMPLE}` |
| `SAMPLES`, `COMPARE` | Sample entries and sample pairs (see above) |
| `STAR_GENOME_SA_INDEX_NBASES, STAR_GENOME_CHR_BIN_NBITS` | Explicit STAR index-build settings; choose according to reference size. |
| `STAR_SJDB_OVERHANG, REFERENCE_BUILD_THREADS` | Splice-junction overhang and index-build threads; used only by --prepare-reference. |

Keep the supplied internal worker paths unchanged unless deliberately replacing a component.

#### Run an individual stage

Use the same configuration and existing intermediate files. For example:

```
bash run_pipeline.sh my_config.sh --parse-only
bash run_pipeline.sh my_config.sh --findedits-only
bash run_pipeline.sh my_config.sh --report-only
```

| Stage | Command option |
| --- | --- |
| Read quality control | `--qc-only` |
| Trimming | `--trim-only` |
| Alignment | `--align-only` |
| BAM filtering | `--filter-only` |
| RNA orientation | `--library-check-only` |
| RNA duplicate removal | `--dedup-only` |
| Parse BAM and prepare matrices | `--parse-only` |
| Site comparisons | `--findedits-only` |
| HTML report | `--report-only` |

The Pipeline stages describes each stage, its required input and output. `--sample NAME` restricts sample processing; cross-sample comparisons require both libraries. Use `--in DIR` and `--out DIR` for separate intermediate and result roots where needed. Run `bash run_pipeline.sh --help` for all options.

#### Command help

The main entry point and standalone analysis workers provide command-line help. Configuration files are sourced settings, not executable analysis commands. Run help for a worker before invoking it directly; some Python workers require their Conda environment even for help.

```
bash run_pipeline.sh --help
bash run_pipeline.sh --install --help
bash parseBAM/run_parse_bam.sh --help
bash aligners/run_star.sh --help
source environment/env_settings.sh
conda run -p "$ENV_CORE" python parseBAM/parse_genome_aligned_bam.py --help
bash run_pipeline.sh star_genome.sh --prepare-reference --help
bash run_pipeline.sh --uninstall --help
```

Example terminal output from `--install --help`:

```
$ bash run_pipeline.sh --install --help
ModTrace installation
USAGE
  bash run_pipeline.sh --install [--star] [--bismark] [--dry-run]
  --install              Install all supported workflow profiles (five).
  --install --star       Install core, qc, trim and STAR.
  --install --bismark    Install core, qc, trim and Bismark.
  --dry-run              Preview without creating or registering environments.
  --help                 Show this help.
Use --make_env PROFILE for an individual environment.
Requires Conda, Python 3 and network access for new environments.
References, indexes and FASTQ are prepared separately.
Existing compatible environments are reused; invalid ones are not overwritten.
New environments are private prefixes under .modtrace/environments/.
```

#### Read your results

| Location | Contents |
| --- | --- |
| `SAMPLE/QC/`, `SAMPLE/trimmed/` | Sequencing quality and trimming reports |
| `SAMPLE/STAR/` or `SAMPLE/ALIGNMENT/` | Alignment outputs |
| `SAMPLE/FilterBAM/` | Filtered and optional deduplicated BAM |
| `SAMPLE/LibraryQC/` | RNA library orientation |
| `SAMPLE/ALIGNMENT/Native/` | Bismark-derived methylation and DSS matrices (DNA) |
| `SAMPLE/ParseBAM/` | ModTrace nucleotide and DSS matrices |
| `FindEdits/` | Tested sites and candidate tables |
| `ModTrace_Report.html` | Run summary |

RNA outputs are separated into ALL (combined), NH1 (unique alignments, NH=1), and NHgt1 (multiple alignments, NH>1), where NH is the SAM/BAM tag for the number of reported alignments. DNA uses a single combined matrix (ALL). The full nucleotide matrix contains A, C, G, T and ambiguous base counts; DSS contains informative depth and target counts. See Output file formats for the meaning of every column.

#### Further reading

- Pipeline stages
- Output file formats
- Reference preparation
- Real-world examples
- Deduplication
- Bismark versus ModTrace

### Pipeline stages

Run commands from the ModTrace directory with a configured `my_config.sh`. Each stage uses the existing outputs of the preceding stages.

#### 1. Quality control

INPUTPaired FASTQPROCESSCheck pairing; repair ifneeded; FastQCOUTPUTQC-ready FASTQ and FastQCreports

**Input:** Paired FASTQ.

Input files are identified by the configured sample names and mate masks. FastQC warnings describe sequence properties; conversion chemistry may affect base composition.

**Command**

```
bash run_pipeline.sh my_config.sh --qc-only
```

**Output:** `SAMPLE/SAMPLE_R1.fastq.gz`, `SAMPLE/SAMPLE_R2.fastq.gz`, `SAMPLE/QC/`.

**Configuration:** `R1_MASK_TEMPLATE`, `R2_MASK_TEMPLATE`, `QC_THREADS`.

#### 2. Trimming

INPUTQC-ready FASTQ (or rawFASTQ)PROCESSTrim Galore: adapters, readends and qualityOUTPUTTrimmed paired FASTQ andMultiQC

**Input:** QC-ready FASTQ (or raw FASTQ).

Set `TRIMMING_REQUIRED=FALSE` to skip trimming. The example DNA libraries use 10 bases at each end; RNA examples use 10 bases at 5′ and 4 at 3′ for each mate. Choose settings for your library.

**Command**

```
bash run_pipeline.sh my_config.sh --trim-only
```

**Output:** `SAMPLE/SAMPLE_R1.trimmed.fastq.gz`, `SAMPLE/SAMPLE_R2.trimmed.fastq.gz`, `SAMPLE/trimmed/`.

**Configuration:** `TRIM_R1_5P`, `TRIM_R2_5P`, `TRIM_R1_3P`, `TRIM_R2_3P`, `TRIM_ADAPTER_MODE`.

#### 3. Alignment

INPUTPaired FASTQ + referenceindexPROCESSBismark DNA or STAR RNAOUTPUTCoordinate-sorted BAM andaligner QC

**Input:** Paired FASTQ + reference index.

Bismark also performs native paired-end deduplication and cytosine extraction. STAR aligns to the chosen genome or transcriptome index; use matching reference sequences.

**Command**

```
bash run_pipeline.sh my_config.sh --align-only
```

**Output:** `SAMPLE/STAR/SAMPLE_Aligned.sortedByCoord.out.bam` or `SAMPLE/ALIGNMENT/SAMPLE.sorted.bam`; Bismark CX and normalized matrices under `ALIGNMENT/Native/`.

**Configuration:** `ALIGNER`, `REFERENCE`, `ALIGN_INDEX`, `BISMARK_GENOME`, `STAR_TRANSCRIPTOME_PROJECTION`.

#### 4. BAM filtering

INPUTCoordinate-sorted BAMPROCESSRemove records by FLAG andMAPQOUTPUTFiltered indexed BAM

**Input:** Coordinate-sorted BAM.

The examples use exclusion mask 3332 and MAPQ 20 for DNA, mask 2308 and MAPQ 0 for RNA. A bit mask excludes records carrying any specified bit. Base-quality filtering is applied later during parsing.

**Command**

```
bash run_pipeline.sh my_config.sh --filter-only
```

**Output:** `SAMPLE/FilterBAM/SAMPLE_filtered.bam` and its index.

**Configuration:** `FILTER_TYPE`, `MIN_MAPQ`.

#### 5. RNA library orientation

INPUTFiltered RNA BAM +annotationPROCESSCompare NH=1 R1 alignmentswith reference orientationOUTPUTDeclared, detected and usedorientation

**Input:** Filtered RNA BAM + annotation.

RNA only. FORWARD means R1 is predominantly sense; REVERSE means R1 is predominantly antisense. AUTO uses the detected type; insufficient or ambiguous evidence stops AUTO. With an explicit declaration, a disagreement or inconclusive result is reported and the declaration is retained.

**Command**

```
bash run_pipeline.sh my_config.sh --library-check-only
```

**Output:** `SAMPLE/LibraryQC/SAMPLE.library_precheck.json` and `SAMPLE.strandedness.html`.

**Configuration:** `LIBRARY_TYPE`, `LIBRARY_MIN_INFORMATIVE`.

#### 6. RNA duplicate removal

INPUTFiltered RNA BAM +orientationPROCESSGroup exact paired-fragmentidentities; retainrepresentativeOUTPUTDeduplicated indexed BAM

**Input:** Filtered RNA BAM + orientation.

RNA deduplication is optional. `REMOVE_DUPLICATES=CUSTOM` selects the ModTrace deduplicator; `FALSE` retains duplicates. Bismark DNA deduplication is performed during alignment, not repeated here. See the deduplication page.

**Command**

```
bash run_pipeline.sh my_config.sh --dedup-only
```

**Output:** `SAMPLE/FilterBAM/SAMPLE.filtered.dedup.bam` when enabled.

**Configuration:** `REMOVE_DUPLICATES`, `DEDUP_THREADS`, `MIN_BQ`.

#### 7. Parse BAM

INPUTSelected filtered ordeduplicated BAM + FASTAPROCESSCount bases, resolveoverlaps, prepare coverageand DSSOUTPUTValidated nucleotidematrices and DSS

**Input:** Selected filtered or deduplicated BAM + FASTA.

Genome and transcriptome have separate counting engines. RNA uses NH1, NHgt1 and their combined ALL matrix. DNA reports chemistry-oriented methylation counts. At each target site only the informative bases contribute to the denominator.

**Command**

```
bash run_pipeline.sh my_config.sh --parse-only
```

**Output:** `SAMPLE/ParseBAM/*_bulk_matrix.tsv.gz`, `*_DSS.tsv.gz`, `*_extended_DSS.tsv.gz`, `*.canonical_ready.json`.

**Configuration:** `MIN_BQ`, `MIN_MAPQ`, `CHROMOSOMES_CSV`, `SNP_BED`.

#### 8. FindEdits

INPUTValidated matrices from twolibrariesPROCESSIntersect informative sites;Fisher test; BH correctionOUTPUTAll tested sites anddirectional candidates

**Input:** Validated matrices from two libraries.

Each comparison is calculated in both directions for each applicable mapping group. Default depth is 5 in each sample. Permissive: FDR ≤ 0.05 and case−control ≥ 0.02. Strict: FDR ≤ 0.01 and case−control ≥ 0.05. These are fractions, not percentages. RNA output reports observed conversion-associated counts and fractions. Biological replicate models and downstream inference are outside this workflow.

**Command**

```
bash run_pipeline.sh my_config.sh --findedits-only
```

**Output:** `FindEdits/ALL/CASE_vs_CONTROL/` and RNA `NH1/`, `NHgt1/` counterparts. Each contrast contains AllSites, UnifiedFiltered and summary files.

**Configuration:** `COMPARE`, `MIN_DEPTH`, `FDR_PERM`, `FDR_STRICT`, `DELTA_PERM`, `DELTA_STRICT`.

#### 9. Report

INPUTQC, alignment, matrix andcomparison summariesPROCESSCollect run metrics andresultsOUTPUTOffline HTML report

**Input:** QC, alignment, matrix and comparison summaries.

Rebuild the report without rerunning alignment or parsing. The report is a summary of the available run artifacts; use the full tables for analysis.

**Command**

```
bash run_pipeline.sh my_config.sh --report-only
```

**Output:** `ModTrace_Report.html`.

**Configuration:** `REPORT_TITLE`, `REPORT_COMPARTMENTS_JSON`.

#### Working with existing results

```
bash run_pipeline.sh my_config.sh --parse-only --sample SAMPLE
bash run_pipeline.sh my_config.sh --parse-only --in /path/to/input --out /path/to/output
```

For stage-only execution, provide the correct upstream artifacts. Alignment and filtering protect existing BAM outputs against overwriting. Use `--report-only` to rebuild the run summary.

### Output File Formats

All matrices are tab-separated text, usually gzip-compressed (`.tsv.gz`). The first line contains column names. Unless stated otherwise, positions are one-based. A row is a site in the indicated reference and source orientation, not necessarily an independent biological locus.

#### 1. Full nucleotide matrix

`SAMPLE_bulk_matrix.tsv.gz` contains the combined matrix. For RNA, `SAMPLE_NH1_bulk_matrix.tsv.gz` and `SAMPLE_NHgt1_bulk_matrix.tsv.gz` contain the unique and multiple alignment groups. ALL is the sum of the two groups at each matching key; do not add ALL to its component groups. In genome mode the NH split is applied to primary alignment records; the transcriptome parser classifies fragments by concordant NH tags. NH describes reported alignments, not a unique physical molecule.

| No. | Column | Meaning |
| --- | --- | --- |
| 1 | `chr` | Reference sequence identifier: chromosome, contig or transcript. |
| 2 | `pos` | One-based position in the named reference sequence. |
| 3 | `A` | Accepted adenine observations. |
| 4 | `C` | Accepted cytosine observations. |
| 5 | `G` | Accepted guanine observations. |
| 6 | `T` | Accepted thymine observations (uracil in RNA is represented as T in sequencing reads). |
| 7 | `N` | Ambiguous observed bases; not informative depth. |
| 8 | `coverage` | Sum of A+C+G+T+N. |
| 9 | `strand` | Source strand (+ or −); transcriptome coordinates use the transcript orientation. |
| 10 | `cell_id` | BULK for bulk analysis. |
| 11 | `ref_base` | Base in the reference FASTA at pos. |
| 12 | `informative_coverage` | Count of eligible nucleotide states for the target; zero for non-target rows. |
| 13 | `target_count` | Chemistry-oriented target count; zero for non-target rows. |

##### Informative depth and target counts

| Chemistry/reference | Strand / base | N | X |
| --- | --- | --- | --- |
| BS DNA | + / C | C+T | C |
| BS DNA | − / G | G+A | G |
| TAPS DNA | + / C | C+T | T |
| TAPS DNA | − / G | G+A | A |
| RNA genome | + / C | C+T | T |
| RNA genome | − / G | G+A | A |
| RNA transcriptome | + / C | C+T | T |

Example: at a plus-strand reference C, A=2, C=8, G=1, T=2, ambiguous N=1. Total coverage is 14, informative depth is 10. BS target count is 8; TAPS or RNA target count is 2. The raw counts remain unchanged.

#### 2. DSS matrices

`SAMPLE_DSS.tsv.gz` contains sites with positive informative depth. RNA file names additionally carry `_NH1` or `_NHgt1` for the separate groups.

| No. | Column | Meaning |
| --- | --- | --- |
| 1 | `chr` | Reference sequence identifier: chromosome, contig or transcript. |
| 2 | `pos` | One-based position in the named reference sequence. |
| 3 | `N` | Informative depth: target plus other informative observations; positive integer. |
| 4 | `X` | Target count, integer from 0 to N. DNA: modified observations; RNA: converted observations. |

##### Extended DSS

`SAMPLE_extended_DSS.tsv.gz` adds strand, cell and reference-base information. The N/X values match the standard representation.

| No. | Column | Meaning |
| --- | --- | --- |
| 1 | `chr` | Reference sequence identifier: chromosome, contig or transcript. |
| 2 | `pos` | One-based position in the named reference sequence. |
| 3 | `strand` | Source strand (+ or −); transcriptome coordinates use the transcript orientation. |
| 4 | `cell_id` | BULK for bulk analysis. |
| 5 | `ref_base` | Base in the reference FASTA at pos. |
| 6 | `N` | Informative depth: target plus other informative observations; positive integer. |
| 7 | `X` | Target count, integer from 0 to N. DNA: modified observations; RNA: converted observations. |

DSS refers to Dispersion Shrinkage for Sequencing data. These tables are compatible input for subsequent analyses; generating them does not run DSS differential analysis. CpG dyads are not merged.

#### 3. Bismark-derived methylation matrix

`SAMPLE/ALIGNMENT/Native/SAMPLE_methylation_matrix.tsv.gz` is based on the original Bismark cytosine report (CX). Its DSS files are separate from the ModTrace BAM-derived files in `ParseBAM/`.

| No. | Column | Meaning |
| --- | --- | --- |
| 1 | `chr` | Reference sequence identifier: chromosome, contig or transcript. |
| 2 | `pos` | One-based position in the named reference sequence. |
| 3 | `strand` | Bismark source strand. |
| 4 | `context` | Bismark cytosine context (CpG, CHG, CHH or Unknown). |
| 5 | `trinucleotide` | Context sequence reported in the Bismark CX file. |
| 6 | `bismark_methylated` | Original Bismark M count in BS-oriented convention. |
| 7 | `bismark_unmethylated` | Original Bismark U count in BS-oriented convention. |
| 8 | `modified_reads` | Chemistry-normalized target count X (M for BS; U for TAPS). |
| 9 | `unmodified_reads` | Other informative count, N−X. |
| 10 | `coverage` | Bismark M+U, not total all-base coverage. |
| 11 | `modified_percent` | 100 × modified\_reads / coverage. |

Original CX columns are chromosome, position, strand, M count, U count, context and trinucleotide. M and U follow Bismark's BS convention; for TAPS the biological interpretation is reversed. Both paths use chemistry-normalized target counts in the generated DSS files.

#### 4. FindEdits tables

`CASE_vs_CONTROL.AllSites.tsv.gz` contains all sites tested at the configured common informative depth. `CASE_vs_CONTROL.UnifiedFiltered.tsv.gz` has the same schema and contains permissive candidates, including strict candidates. The two directions are separate comparisons.

##### Coordinates and samples

| No. | Column | Meaning |
| --- | --- | --- |
| 1 | `chr` | Reference sequence identifier: chromosome, contig or transcript. |
| 2 | `pos` | One-based position in the named reference sequence. |
| 3 | `strand` | Source strand (+ or −); transcriptome coordinates use the transcript orientation. |
| 4 | `ref_base` | Base in the reference FASTA at pos. |
| 5 | `case` | Identifier of the library being compared against control. |
| 6 | `control` | Identifier of the comparison library. |

##### Coverage and signal

| No. | Column | Meaning |
| --- | --- | --- |
| 7 | `case_N` | Informative depth in case. |
| 8 | `case_X` | Target count in case. |
| 9 | `control_N` | Informative depth in control. |
| 10 | `control_X` | Target count in control. |
| 11 | `case_score` | case\_X / case\_N, fraction 0–1. |
| 12 | `control_score` | control\_X / control\_N, fraction 0–1. |
| 13 | `delta_score` | case\_score − control\_score; positive means higher case signal. |

##### Statistical tests and selection

| No. | Column | Meaning |
| --- | --- | --- |
| 14 | `fisher_pvalue` | Two-sided Fisher exact test p-value from target/other counts in the two libraries. |
| 15 | `fdr_bh` | Benjamini–Hochberg adjusted p-value across tested sites in this contrast and mapping group. |
| 16 | `pass_permissive` | True when FDR and positive delta satisfy the permissive thresholds. |
| 17 | `pass_strict` | True when FDR and positive delta satisfy the strict thresholds. |
| 18 | `classification` | Strict, Permissive\_only or Not\_candidate. |

##### Gene, transcript and reference annotations

| No. | Column | Meaning |
| --- | --- | --- |
| 19 | `gene_id` | Selected annotated gene identifier, if available. |
| 20 | `gene_name` | Name of the selected gene, if available. |
| 21 | `gene_biotype` | Biotype of the selected gene. |
| 22 | `transcript_biotype` | Biotype of the resolved transcript; empty when no transcript is resolved. |
| 23 | `transcript_id` | Resolved transcript identifier; empty for genome-level annotation without transcript assignment. |
| 24 | `genomic_chr` | Chromosome/contig in genomic coordinates. |
| 25 | `genomic_pos` | One-based genomic coordinate, projected through exons for transcriptome analysis. |
| 26 | `genomic_strand` | Source strand for genome analysis; GTF transcript strand for transcriptome projection. |
| 27 | `feature_class` | Feature annotation, e.g. gene\_overlap, ambiguous\_gene\_overlap, intergenic, exon or annotated transcript feature. Genome overlap is coordinate-based, not a strand-specific isoform assignment. |
| 28 | `motif_7mer` | Seven-base reference context, oriented to the target cytosine. Transcriptome motifs use transcript sequence and can cross exon junctions. |
| 29 | `cytosine_context` | CpG, CHG, CHH or Unknown. H denotes A, C or T. |
| 30 | `reference_validated` | Reference-context status: Yes, EDGE\_OR\_AMBIGUOUS, NO\_REFERENCE, INVALID\_CENTRAL\_BASE or MISSING\_REFERENCE. Invalid central bases or missing reference sequences stop the comparison. |

##### Original nucleotide counts

| No. | Column | Meaning |
| --- | --- | --- |
| 31 | `case_A` | Case A observation count. |
| 32 | `case_C` | Case C observation count. |
| 33 | `case_G` | Case G observation count. |
| 34 | `case_T` | Case T observation count. |
| 35 | `case_N_ambiguous` | Case ambiguous observed base count. |
| 36 | `case_coverage` | Case total accepted nucleotide coverage. |
| 37 | `control_A` | Control A observation count. |
| 38 | `control_C` | Control C observation count. |
| 39 | `control_G` | Control G observation count. |
| 40 | `control_T` | Control T observation count. |
| 41 | `control_N_ambiguous` | Control ambiguous observed base count. |
| 42 | `control_coverage` | Control total accepted nucleotide coverage. |

##### Default candidate criteria

| Tier | Adjusted p-value | Case − control |
| --- | --- | --- |
| Permissive | ≤ 0.05 | ≥ 0.02 |
| Strict | ≤ 0.01 | ≥ 0.05 |

Both libraries must have informative depth ≥ 5. All tested positions enter the FDR calculation within a comparison and mapping group. A delta of 0.02 means two percentage points. The test compares target and other informative counts at the same site in two samples. Replicate-aware modelling is outside the workflow.

#### 5. BED for genome browsing

Create a BED6 track from a candidate table:

```
python utils/tsv_to_bed.py \
  --input CASE_vs_CONTROL.UnifiedFiltered.tsv.gz \
  --output sites.bed --coordinates genome
```

| No. | Column | Meaning |
| --- | --- | --- |
| 1 | `chrom` | Reference sequence or projected genomic chromosome. |
| 2 | `chromStart` | Zero-based start (pos − 1). |
| 3 | `chromEnd` | Exclusive end (pos). |
| 4 | `name` | Case / control / gene\_id / classification, separated by vertical bars. |
| 5 | `score` | Absolute delta × 1000, rounded and bounded to 0–1000. |
| 6 | `strand` | Source or projected genomic strand. |

Use `--coordinates reference` for the original reference coordinate system and `--coordinates genome` for genomic browsing. Unprojectable sites are skipped. Load the BED and matching BAM/reference in IGV.

#### 6. Genome parser observation table

`SAMPLE_C2T_by_reads.tsv.gz` (DNA) or `SAMPLE_C2U_by_reads.tsv.gz` (RNA genome) records retained conversion observations, not all covered bases. RNA genome files are stored in `ParseBAM/ParserQC/NH1/` and `ParseBAM/ParserQC/NHgt1/`. DNA files are stored in `ParseBAM/`. The transcriptome counting engine does not produce this table.

| No. | Column | Meaning |
| --- | --- | --- |
| 1 | `ReadID` | Read identifier of the retained observation. |
| 2 | `CB` | Cell identifier (BULK in this workflow). |
| 3 | `UMI` | UMI tag value when available; otherwise the placeholder. |
| 4 | `chr` | Reference sequence identifier. |
| 5 | `position` | One-based position. |
| 6 | `EventStrand` | Source strand of the observation. |
| 7 | `RefBase` | Reference nucleotide (C on + or G on −). |
| 8 | `ObservedBase` | Observed T on + or A on −. |
| 9 | `BaseQuality` | Phred base quality of the retained observation. |

For BS, converted observations are not methylated observations. Use the normalized full matrix or DSS file to quantify methylation. With an optional SNP BED, the genome worker also produces a conversion-site BED after removing overlapping SNP intervals; this auxiliary BED is not the canonical FindEdits candidate set.

#### 7. QC and provenance files

| File | Purpose |
| --- | --- |
| `*.canonical_ready.json` | Matrix readiness, chemistry, reference and output checksums. |
| `*.report_summary.json` | Coverage, nucleotide spectrum and analytical summaries. |
| `*.library_precheck.json` | RNA orientation, supporting counts, declared and used values. |
| `*.summary.json` (FindEdits) | Thresholds, tested/candidate counts and output locations. |
| `ALIGNMENT/Native/provenance.json` | Original CX identity and chemistry normalization. |
| `ModTrace_Report.html` | Human-readable run summary. |

### Reference preparation

ModTrace requires an uncompressed indexed FASTA and matching GTF annotation.
Use exactly matching reference release and sequence identifiers. Do not silently
rename contigs or discard organelles. A GTF with gene/transcript/exon records
and transcript IDs matching the transcript FASTA is recommended; GFF3 attribute
interpretation is not accepted as equivalent without conversion and validation.
Reference and annotation files are external to this package.

#### Prepare the configured index

Set `REF_FASTA`, `ANNOTATION_GFF`, `REFERENCE_TYPE` and the index directory in your configuration. For STAR also set `STAR_GENOME_SA_INDEX_NBASES`, `STAR_GENOME_CHR_BIN_NBITS`, `STAR_SJDB_OVERHANG` and optionally `REFERENCE_BUILD_THREADS`; the supplied TAIR10 examples specify the settings used for the reference tests. For a new organism choose appropriate settings rather than copying the TAIR10 values. Use an absolute, new STAR index directory, or a dedicated Bismark folder containing exactly the configured uncompressed `.fa` or `.fasta` file (a symbolic link is acceptable). These commands run in the registered aligner environment and create a missing FASTA index if needed.

```
bash run_pipeline.sh star_genome.sh --prepare-reference --dry-run
bash run_pipeline.sh star_genome.sh --prepare-reference
bash run_pipeline.sh star_transcriptome.sh --prepare-reference
bash run_pipeline.sh bismark_genome.sh --prepare-reference
```

A normal analysis does not build missing indexes automatically. Index preparation can take substantial time, memory and storage: on a cluster execute it within a suitable allocation. No existing index is overwritten. STAR builds into a temporary sibling directory and publishes a validated index; failed builds are retained for diagnosis. Bismark writes the conversion directories in the explicitly configured folder; if a build fails, inspect or relocate the incomplete index before retrying. Reference files and prepared indexes are not removed by uninstall.

#### Preflight checks

```
bash run_pipeline.sh my_config.sh --validate
```

Checks physical presence, readability and non-empty required input files, FASTQ mate masks, FASTA and FAI, configured annotation/SNP BED, selected scripts, fresh output root and aligner-specific components. STAR requires its eight core index files; transcriptome projection additionally requires annotation/junction metadata. Sequence identifiers, lengths and order are compared with the FAI. Classic Bismark requires one complete six-file Bowtie2 (`.bt2` or `.bt2l`) index in each CT and GA conversion directory and the configured FASTA in the genome folder. These checks do not reconstruct aligner binaries, verify full FASTQ contents or prove that index sequence bytes match the FASTA. A real run additionally validates its required environments before stages start. The examples include a separate FASTQ pairing and checksum verifier.

Example shell commands (paths and thread counts are placeholders; run each in
the respective registered Conda environment):

```
samtools faidx genome.fa
# STAR genome index; provide the uncompressed matching GTF.
mkdir -p star_index
STAR --runMode genomeGenerate --runThreadN 8 \
  --genomeDir star_index --genomeFastaFiles genome.fa \
  --sjdbGTFfile annotation.gtf --sjdbOverhang 149 \
  --genomeSAindexNbases 12
# Classic Bismark index in a dedicated directory with the matching FASTA.
mkdir -p bismark
cp genome.fa bismark/genome.fa
samtools faidx bismark/genome.fa
bismark_genome_preparation --bowtie2 bismark
# Direct transcriptome alignment (one indexed transcript FASTA).
samtools faidx transcripts.fa
mkdir -p star_transcript_index
STAR --runMode genomeGenerate --runThreadN 8 \
  --genomeDir star_transcript_index --genomeFastaFiles transcripts.fa
sha256sum genome.fa annotation.gtf transcripts.fa
```

Choose STAR `sjdbOverhang` based on the intended read length, and configure
small-reference index parameters when necessary according to the installed
STAR version. For direct transcriptome alignment use `REFERENCE=RefTranscriptome`,
`REFERENCE_TYPE=transcriptome`, the transcript FASTA/index, and the original
matching genomic GTF. Use `configs/star_transcriptome.sh` for the direct transcriptome example. Do not reuse a genomic STAR index. Genome
motifs are strand-oriented genomic sequence; transcriptome motifs are in
transcript coordinate space and may differ across splice junctions.

For Bismark, use classic BS-style alignment and the original CX report;
ModTrace explicitly interprets BS/TAPS polarity during matrix preparation.
`CHROMOSOMES_CSV=AUTO` derives all contig IDs from the FASTA index. An optional
JSON compartment map may label reference sequences; labels are not inferred
from a particular organism. The integrated RNA precheck uses the configured annotation and matching reference.

### Conda environments

ModTrace uses separate Conda environments for common analysis tools, read QC, trimming and each aligner. Profiles are stored in `environment/profiles/`.

| Profile | Environment | Main tools |
| --- | --- | --- |
| core | modtrace-core | Python, pysam, SciPy, NumPy, SAMtools, MultiQC |
| qc | modtrace-qc | FastQC, fastp, MultiQC |
| trim | modtrace-trim | Trim Galore, cutadapt, FastQC, MultiQC |
| star | modtrace-star | STAR, SAMtools |
| bismark | modtrace-bismark | Bismark, Bowtie2, SAMtools, MultiQC |

Create or register a profile from the ModTrace directory:

```
bash run_pipeline.sh --install --star
bash run_pipeline.sh --make_env core
bash run_pipeline.sh --set-env star /absolute/path/to/existing/environment
bash run_pipeline.sh --check-env star
bash run_pipeline.sh --env-status
```

Install only profiles required for your analysis. The registry stores validated environment prefixes; workers use those prefixes. New environments reside in `.modtrace/environments/` and are owned by that installation. Compatible existing prefixes are reused and never automatically removed. A private environment is not automatically shared with other installations. The YAML specifications are not lockfiles. To record the exact packages used in a run:

```
source environment/env_settings.sh
conda list -p "$ENV_CORE" --explicit > modtrace-core-linux-64.lock.txt
```

### Real-world Examples

A recommended first run uses paired-end sequencing subsets from *Arabidopsis thaliana* (TAIR10), containing 20,000 paired fragments per library. Four DNA libraries and two RNA libraries are used; the RNA pair is analysed against both reference types.

#### Input data

The sample directories are included. Place the original test subsets in them using these filenames. The source-only distribution contains placeholders; the data-inclusive distribution contains the original FASTQ files and their SHA256 manifest, subject to distribution permission. Do not substitute unrelated reads when comparing with the reference results.

```
tests/test_data/
├── DNA/
│   ├── ATL1v1_BS/ATL1v1_BS_R{1,2}.fastq.gz
│   ├── ATL1v1_TAPS/ATL1v1_TAPS_R{1,2}.fastq.gz
│   ├── ATL2v1_BS/ATL2v1_BS_R{1,2}.fastq.gz
│   └── ATL2v1_TAPS/ATL2v1_TAPS_R{1,2}.fastq.gz
└── RNA/
    ├── ATL2_TAPS/ATL2_TAPS_R{1,2}.fastq.gz
    └── ATL2_PB/ATL2_PB_R{1,2}.fastq.gz
```

If you have a local directory containing the original subsets in the layout above, copy and check them with:

```
python tests/import_test_data.py --source /path/to/original_test_data
```

The import verifies paired read identifiers and 20,000 read pairs per library and records the file SHA256 values. For an already populated example tree, run `python3 tests/import_test_data.py --source tests/test_data` to verify it in place.

Prepare the matching reference FASTA and indices as described in Reference preparation. The three example configurations use the following reference tree, which can be placed outside the repository:

```
reference-root/RefGen/
├── Arabidopsis_thaliana_TAIR10_unmasked_ensembl.fa[.fai]
├── Arabidopsis_thaliana.TAIR10.63.gtf.gz
├── STAR_GENOME_EnsemblPlants_63/
├── Bismark/
│   ├── Arabidopsis_thaliana_TAIR10_unmasked_ensembl.fa[.fai]
│   └── Bisulfite_Genome/
└── EnsemblPlants_63/
    ├── TAIR10_transcriptome_all.fa[.fai]
    └── STAR_index/
```

Set the external reference root and optionally the data and output roots. If omitted, data are read from `tests/test_data/` and outputs are written to `results/`.

```
export MODTRACE_REFERENCE_ROOT=/absolute/path/to/reference-root
# Optional: export MODTRACE_TEST_DATA=/absolute/path/to/test_data
# Optional: export MODTRACE_OUTPUT_ROOT=/absolute/path/to/new/results
```

#### DNA — Bismark genome

Compare BS and TAPS for each of the two DNA extracts.

```
bash run_pipeline.sh configs/bismark_genome.sh --validate
bash run_pipeline.sh configs/bismark_genome.sh --dry-run
bash run_pipeline.sh configs/bismark_genome.sh
```

**Reference result:** 4 full matrices, 8 ModTrace DSS files and 8 Bismark-derived DSS files.

#### RNA — STAR genome

Compare ATL2\_TAPS with ATL2\_PB using genome coordinates.

```
bash run_pipeline.sh configs/star_genome.sh --validate
bash run_pipeline.sh configs/star_genome.sh --dry-run
bash run_pipeline.sh configs/star_genome.sh
```

**Reference result:** 6 full matrices, 12 DSS files, 7 strict ALL candidate rows in the TAPS > PB direction.

#### RNA — STAR transcriptome

Compare the same RNA libraries using transcript coordinates.

```
bash run_pipeline.sh configs/star_transcriptome.sh --validate
bash run_pipeline.sh configs/star_transcriptome.sh --dry-run
bash run_pipeline.sh configs/star_transcriptome.sh
```

**Reference result:** 6 full matrices, 12 DSS files, 6 strict ALL candidate rows in the TAPS > PB direction.

#### Compare with and without RNA deduplication

Copy the RNA configuration and change `REMOVE_DUPLICATES=CUSTOM` to `REMOVE_DUPLICATES=FALSE`. Use a separate output root; do not overwrite the deduplicated run.

```
cp configs/star_genome.sh star_genome_nodedup.sh
sed -i "s/^REMOVE_DUPLICATES=CUSTOM$/REMOVE_DUPLICATES=FALSE/" star_genome_nodedup.sh
bash run_pipeline.sh star_genome_nodedup.sh --out /absolute/path/to/new/nodedup_results
```

The validation page lists the expected counts and comparison outcomes from the reference experiments. Identical results require identical FASTQ, references, configuration and software versions.

#### Check the reference result

The included expected-results file records the tested-site counts, candidate counts and exact candidate keys from the reference experiments. Run this check after each example:

```
python tests/check_example_results.py --run results/bismark_genome --example bismark_genome
python tests/check_example_results.py --run results/star_genome --example star_genome
python tests/check_example_results.py --run results/star_transcriptome --example star_transcriptome
```

For the optional non-deduplicated runs use `star_genome_nodedup` or `star_transcriptome_nodedup` as the example name and the corresponding result directory. This checks candidate identity and counts; it is not a complete raw-matrix or BAM regression.

#### Exact matrix regression

If the data-inclusive distribution contains `tests/test_data/expected_matrix_checksums.tsv`, compare the example outputs using the recorded SHA256 of the decompressed matrices.

```
python3 tests/check_matrix_checksums.py --run-root results --workflow star_genome
```

Without `--workflow`, the comparator checks all five recorded workflows (including the two RNA NoDedup variants). A comparison failure means the output differs from the reference experiment; inspect versions, settings and references before interpreting it.

### ModTrace Deduplication

#### Why remove duplicates?

PCR or repeated sequencing can produce multiple reads from the same original fragment. ModTrace offers sequence-aware duplicate removal for RNA paired-end libraries. Bismark DNA uses its own deduplication step.

Exact fragment grouping and representative selectionFragment AR1 AGCCT · R2 TTGCAQuality sum 320KeepFragment BR1 AGCCT · R2 TTGCAQuality sum 298Remove duplicateFragment CR1 AGTCT · R2 TTGCADifferent sequenceKeep separatelyExample assumes the same alignment coordinates, strand, CIGAR and NH group; genome quality scoring.

#### When do two fragments match?

Complete primary read pairs are grouped by the same NH class and the same reference name, alignment start, strand, CIGAR string and query sequence for both mates. Both mates must match. An identical start alone is insufficient. NH1 and NHgt1 are never merged into the same duplicate group.

#### Which fragment is kept?

For genome alignment, the representative has the highest sum of base qualities across both mates. For transcriptome alignment, it has the highest summed base quality at aligned reference C positions meeting the minimum BQ threshold. Valid incomplete fragments are retained without exact paired deduplication; malformed groups, missing or conflicting NH and incompatible transcript orientation are excluded according to the input policy.

This is exact sequence-aware fragment grouping, not UMI-based molecular counting. Independent molecules with the same signature cannot be distinguished.

#### How to enable or disable it

Use `REMOVE_DUPLICATES=CUSTOM` in the RNA configuration to enable the ModTrace deduplicator, or `REMOVE_DUPLICATES=FALSE` to retain duplicates. The literal configuration keyword CUSTOM is required by the CLI. Run the complete workflow, or execute the stage with an existing filtered BAM:

```
bash run_pipeline.sh my_config.sh --dedup-only
```

The selected BAM is used by ParseBAM. The output is `SAMPLE/FilterBAM/SAMPLE.filtered.dedup.bam` with its index and deduplication QC. Run separate output roots to compare deduplicated and non-deduplicated results.

### Bismark and ModTrace BAM Parsing

Bismark aligns conversion-treated DNA and extracts cytosine calls. ModTrace uses the Bismark alignment and also counts the actual aligned bases independently. Both outputs are retained. This makes it possible to study differences caused by counting rules rather than alignment alone.

#### 1. Overlapping read mates

If R1 and R2 cover the same position, counting both would count the same fragment twice. ModTrace accepts one observation when both eligible bases agree, rejects that fragment at the site when the bases disagree, and accepts an eligible base when only one mate covers the site.

Paired-end overlap at a reference CAll bases shown in reference-aligned orientation. Red circle = the site being counted.A. Both mates agreeReferenceAGCATGCR1AGCATR2CATGCBismark: accepts M=1, U=0ModTrace: accepts M=1, U=0The shared C is counted once.B. Mates disagreeReferenceAGCATGCR1AGCATR2TATGCBismark: accepts R1, M=1, U=0ModTrace: excludes M=0, U=0Other sites in the fragment are retained.C. Only R2 covers the siteReferenceAGCATGCR1ATGCAR2CATGCBismark: may exclude M=0, U=0ModTrace: accepts M=1, U=0Bismark behavior depends on mate geometry.M = methylated (C retained); U = unmethylated (C converted to T) in this BS example.

In these illustrative BS examples M means methylated (C retained), and U means unmethylated (C converted to T). Bismark mate-priority behavior is shown for the tested overlap geometry; its native handling may differ with other mate geometries. Rejecting a discordant observation does not remove the entire fragment.

#### 2. Base and mapping quality

Mapping quality (MAPQ) filters alignment records. Base quality (BQ) filters individual observations. ModTrace applies quality filtering before resolving mate overlap. A high-quality observation may remain when its low-quality mate is excluded.

Base quality changes the retained observationReference C: R1 reports C (BQ12); R2 reports T (BQ40).Bismark — example without matched BQ filteringR1 C retained under mate-priority ruleAccepts M=1, U=0Illustrative native-policy comparison.ModTrace — minimum BQ 0Both C and T eligible; bases disagreeExcludes M=0, U=0Consensus rejects the fragment-site.ModTrace — minimum BQ 20R1 excluded; R2 T remainsAccepts M=0, U=1One high-quality observation is retained.

In the illustrated Bismark mate-priority example, the R1 C is retained without an equivalent base-quality cutoff. With ModTrace, the result depends on the configured BQ threshold. This is an illustrative comparison, not a claim that every Bismark version or configuration uses this policy. Bismark extraction and ModTrace can produce different counts if their filters differ. Compare the methods on the same BAM with matched policies when investigating discrepancies.

#### 3. Cytosine interpretation

ModTrace reconstructs base counts from aligned query sequence and CIGAR. Insertions and soft clips do not have a reference position; deletions and reference skips do not provide an observed base. Bismark uses its cytosine-call tags and extraction rules.

| Assay | Informative depth at +C | Target at +C | Informative depth at −G | Target at −G |
| --- | --- | --- | --- | --- |
| BS | C+T | C | G+A | G |
| TAPS | C+T | T | G+A | A |

For Bismark's original BS-oriented M/U counts, BS uses M as the target and TAPS uses U. ModTrace reports the same chemistry interpretation in both sets of DSS matrices. Other bases are retained in the full ModTrace nucleotide matrix but do not enter informative depth.

#### 4. Controlled comparisons

The following numbers illustrate Bismark and ModTrace results obtained from real Arabidopsis thaliana sequencing subsets (TAIR10; 20,000 paired fragments per library), with Bismark Rust 3.4.0 and Bowtie2 2.5.5. The diagnostic comparisons match counting conditions to investigate individual differences.

##### 4.1. BS unknown-context observations

For ATL1v1\_BS, with overlap collapse disabled and the diagnostic quality policy harmonized, the known-context native CX reconstruction contained 147,823 sites, M = 7,547 and U = 163,749. Independent reconstruction from BAM sequence (SEQ) and ModTrace counting agreed at 147,828 sites, M = 7,547 and U = 163,755. The six extra BS-convention U (unmethylated BS) observations were associated with XM `u` and insertion-containing CIGARs.

| Chromosome | Position (1-based) | Source | Reference context | Bismark M/U | ModTrace M/U |
| --- | --- | --- | --- | --- | --- |
| 1 | 12,762,686 | + | CHH | 0/0 | 0/1 |
| 3 | 6,019,102 | − | CHG | 0/0 | 0/1 |
| 5 | 4,061,827 | − | CHH | 0/0 | 0/1 |
| Mt | 14,353 | − | CHG | 0/0 | 0/1 |
| Mt | 14,354 | − | CHH | 0/0 | 0/1 |
| Pt | 44,437 | − | CG | 0/2 | 0/3 |

These coordinate/count records are transcribed from the controlled BS diagnostic summary. `0/0` means no native informative count at that key, not a measured methylation fraction of zero.

##### 4.2. Overlapping mates and quality thresholds

Independent fragment-level counting with matched mapping quality, base quality and FLAG filters reproduced the ModTrace counts on the tested libraries. Targeted Bismark overlap cases demonstrate why Bismark and ModTrace overlap policies cannot be treated as interchangeable.

##### 4.3. TAPS unknown-context observations

The diagnostic table below uses **native BS-oriented M/U fields**, before TAPS chemistry interpretation. In each sample, known-context XM reconstruction matched native CX, whereas all-context XM, SEQ and ModTrace reconstruction matched each other.

| Sample | Bismark sites | Bismark M | Bismark U | All XM / SEQ / ModTrace sites | All XM / SEQ / ModTrace M | All XM / SEQ / ModTrace U |
| --- | --- | --- | --- | --- | --- | --- |
| ATL1v1\_TAPS | 130,140 | 158,134 | 4,865 | 130,142 | 158,140 | 4,866 |
| ATL2v1\_TAPS | 128,380 | 156,173 | 5,983 | 128,385 | 156,180 | 5,985 |

The additional 16 observations comprised 13 native M-state and three native U-state observations. In TAPS biological interpretation these correspond to 13 unmodified and three modified observations. The discrepancy was attributed to unknown XM U/u near indels in the tested evidence. These examples do not establish a universal indel-exclusion rule.

#### 5. Results from real test libraries

The following results use the ordinary analysis settings, rather than the matched diagnostic settings. ModTrace BAM filtering uses FLAG mask 3332, minimum MAPQ 20 and BQ 20; the native output uses its original extraction policy. Values are computed from the integer counts reported in the canonical summaries, at minimum informative depth 1.

| Library | Bismark informative sites | Bismark N | Bismark X | ModTrace informative sites | ModTrace N | ModTrace X |
| --- | --- | --- | --- | --- | --- | --- |
| ATL1v1\_BS | 147,812 | 164,766 | 7,244 | 145,717 | 162,195 | 7,030 |
| ATL2v1\_BS | 147,025 | 163,870 | 7,365 | 144,653 | 161,119 | 7,100 |
| ATL1v1\_TAPS | 130,131 | 150,366 | 4,234 | 124,656 | 143,878 | 4,029 |
| ATL2v1\_TAPS | 128,365 | 148,395 | 5,175 | 122,759 | 141,536 | 4,964 |

Weighted methylation (%) — real FASTQ subsetsBismarkModTraceATL1v1\_BS4.397%4.334%ATL2v1\_BS4.494%4.407%ATL1v1\_TAPS2.816%2.800%ATL2v1\_TAPS3.487%3.507%

*Figure 3. Results from the real FASTQ test subsets, minimum informative depth 1. Both paths use their normal production policies; rates are calculated directly from the integer N/X totals in the table.*

**Bismark and ModTrace each reproduced their own independent DSS baseline in all 16 file comparisons.** This establishes regression equivalence of their respective normalization/export paths, not identity between the two methods. Weighted methylation is sum(X)/sum(N), and aggregate agreement alone does not establish site-level agreement.

Both methods are useful analytical products. The data demonstrate explained counting differences under the tested conditions, not superiority of either method or universal agreement.

### Scientific validation of ModTrace

#### Test design

Real paired-end FASTQ subsets from Arabidopsis thaliana (TAIR10; 20,000 pairs per library) were used to compare Bismark BS/TAPS processing and ModTrace RNA genome/transcriptome processing. The results below are the recorded reference experiments, not a new run of this documentation package. These experiments assess counting and statistical behaviour in the tested bulk libraries.

#### 1. DNA counting and chemistry

Independent reconstructions of Bismark cytosine calls and BAM sequence counts were compared under matched overlap and quality policies. BS/TAPS polarity was verified at individual sites. See Bismark versus ModTrace for coordinate-level examples and counts.

| Check | Result |
| --- | --- |
| Full nucleotide matrix regression | 4/4 files; 3,002,925 identical rows |
| Independent standard and extended DSS comparisons | 16/16 files; 2,182,236 identical rows |
| DNA directional statistical comparisons | 4/4 passed |

#### 2. RNA matrix validation

RNA was aligned to both reference types with and without ModTrace deduplication. The independent matrix audit checked raw count sums, strand-specific N/X, exact DSS agreement, ALL = NH1 + NHgt1 at each key, and deduplication monotonicity.

| Check | Result |
| --- | --- |
| Historical matrix and DSS regression | 72/72 files |
| Full nucleotide rows | 850,198 identical |
| DSS rows | 188,698 identical per format |
| Raw integrity | 24/24 |
| Standard DSS | 24/24 |
| Extended DSS | 24/24 |
| Site-level NH conservation | 8/8 |
| Deduplication monotonicity | 12/12 |
| Total independent matrix checks | 92/92 |

The independent audit reads the matrices rather than reconstructing BAM observations. The genome NoDedup baseline was generated by running the baseline parser on identical filtered BAM inputs. Rows in alternative mapping groups and formats are not independent biological sites.

##### RNA coverage after deduplication

| Reference | Library | Deduplicated coverage | Non-deduplicated coverage |
| --- | --- | --- | --- |
| Genome | ATL2\_TAPS | 958,018 | 1,089,181 |
| Genome | ATL2\_PB | 1,241,107 | 1,388,994 |
| Transcriptome | ATL2\_TAPS | 569,197 | 647,249 |
| Transcriptome | ATL2\_PB | 755,719 | 847,530 |

All 12 mapping-group/reference/sample comparisons retained the same site keys, and no nucleotide count increased after deduplication.

#### 3. Statistical comparisons

An independent audit reconstructed the tested-site intersection from DSS counts, recalculated two-sided Fisher p-values and BH-adjusted p-values, and checked delta, candidate thresholds and reverse comparisons. All 28 directional contrasts and 14 reverse-symmetry checks passed.

| Reference | Mapping group | Tested Dedup | Tested NoDedup | Strict Dedup / NoDedup |
| --- | --- | --- | --- | --- |
| Genome | ALL | 3,838 | 3,907 | 7 / 7 |
| Genome | NH1 | 865 | 945 | 1 / 1 |
| Genome | NHgt1 | 3,555 | 3,572 | 7 / 7 |
| Transcriptome | ALL | 2,997 | 3,072 | 6 / 6 |
| Transcriptome | NH1 | 317 | 378 | 0 / 0 |
| Transcriptome | NHgt1 | 2,740 | 2,766 | 6 / 6 |

All strict candidate sets matched between deduplication modes. The RNA candidates occurred in the TAPS > PB direction. The DNA tests had five eligible sites in the first library pair and three in the second; neither direction yielded candidates. These small DNA subsets do not establish genome-wide equivalence.

#### 4. Reference checks

The Bismark and STAR genome FASTA files were identical by SHA256. The following six plastid transcript-to-genome projections are present in the archived RC1 FindEdits candidate table. Reference checks were performed during the earlier validation experiments; the original GTF/FASTA retrieval logs are separate from the source distribution.

| Transcript position | Genomic position |
| --- | --- |
| ATCG00920.1:916 | Pt:101927 (+) |
| ATCG01210.1:916 | Pt:136722 (−) |
| ATCG00950.1:1940 | Pt:106630 (+) |
| ATCG01180.1:1940 | Pt:132019 (−) |
| ATCG00950.1:1977 | Pt:106667 (+) |
| ATCG01180.1:1977 | Pt:131982 (−) |

#### 5. Cross-platform reproducibility

The validated RC2 implementation was installed on an HPC Linux cluster with five newly created Conda environments and run through SLURM, including parallel sample jobs. The input FASTQ integrity and reference SHA256 checks passed. Its outputs were compared with the RC1 local WSL runs for the same libraries and settings. Every decompressed matrix SHA256 and row count matched, including the Bismark-derived matrices.

| Workflow | Exact matrix matches | FindEdits example comparisons |
| --- | --- | --- |
| DNA Bismark-derived | 12/12 | — |
| DNA ModTrace BAM parser | 12/12 | 4/4 |
| RNA genome, deduplicated | 18/18 | 6/6 |
| RNA transcriptome, deduplicated | 18/18 | 6/6 |
| RNA genome, non-deduplicated | 18/18 | 6/6 |
| RNA transcriptome, non-deduplicated | 18/18 | 6/6 |
| Total | 96/96 | 28/28 |

The 96 files contain 6,966,088 data rows, including repeated site keys across alternative mapping groups, formats and processing modes. The FindEdits example checker compares tested-site counts, permissive/strict counts and candidate identities, rather than all statistical fields. These results establish reproducibility of the tested RC1/RC2 analytical outputs; they do not establish performance on every possible library. RC3 retains the validated analytical code and adds lifecycle/preflight infrastructure; its independent full real-data acceptance is a separate check.

#### 6. Repeat the checks

Follow Real-world examples using the same data and references. Use `tests/check_example_results.py` to compare tested-site counts and candidate identities with the included expected results. With the core environment active, run the included automated tests:

```
source environment/env_settings.sh
conda run -p "$ENV_CORE" bash tests/test_cli.sh
conda run -p "$ENV_CORE" python tests/test_parse_workflow.py
conda run -p "$ENV_CORE" python tests/test_stage_summary.py
conda run -p "$ENV_CORE" python tests/test_scientific_report.py
```

The automated suite includes a small fixed count fixture with known BS/TAPS target counts; it is a matrix calculation test rather than a FASTQ benchmark. Some tests use fixture engines to verify orchestration independently of the aligner.

Validate a produced matrix directory independently of the workflow execution:

```
python utils/validation/validate_matrices.py \
  --dir results/star_genome/ATL2_TAPS/ParseBAM \
  --sample ATL2_TAPS --seq-type RNA --chemistry TAPS \
  --reference RefGenome --reference-fasta /path/to/genome.fa
```

Compare two runs with the included comparator when the reference output files are available:

```
python tests/compare_sample_regression.py \
  --old /path/to/reference/ATL2_TAPS/ParseBAM \
  --new results/star_genome/ATL2_TAPS/ParseBAM \
  --sample ATL2_TAPS --seq-type RNA --check-dss \
  --output comparison.json
```

The original independent BAM-level diagnostic evidence and full baseline files are separate from the source-only archive. The numerical tables here document the recorded experiments; exact file-level replication requires the original inputs and reference outputs.

#### 7. Reference and software identity

| Artifact | SHA256 |
| --- | --- |
| TAIR10 genome FASTA | `9eb8bf5d89b17ebd8a2ec0fe690a0fb090deb3916d32b66bd7f7d66002174cce` |
| Ensembl Plants 63 transcript FASTA | `25c1128ce5f4a26e8b3b2809abbd022236c49378223e51571674fd625ad577a7` |
| Ensembl Plants 63 GTF (gzip) | `865e4129d57814ce2746d42d08b154899e3ae0b0bf603d7ba16a2dde35b67e48` |

Reference experiments used Bismark Rust 3.4.0, Bowtie2 2.5.5, STAR 2.7.10b, SAMtools 1.25, Trim Galore 2.6.0, MultiQC 1.35, Python 3.12.16 and pysam 0.24.1. Use these versions for a closely matched reproduction; the Conda recipes are dependency specifications, not exact lockfiles.

ModTrace · DNA and RNA modification analysis 
