## Supplementary material for "Enhanced Tet-assisted Pyridine Borane Sequencing enables quantitative 5-methylcytosine profiling in DNA and RNA": SI_RNA-TAPS_pipeline: check_environment.sh

```
#!/usr/bin/env bash
# Created by Serhiy Voychuk (svoychuk@hotmail.com), Dr. Pascal Giehr group, LMU, Munchen, 2026
set -euo pipefail
help(){ cat <<'EOF'
ModTrace — environment diagnostics
=======================================

USAGE
  bash environment/check_environment.sh [--profile PROFILE]

PROFILES
  core | qc | trim | star | bismark | bwa | all
  all scans every requirement in the CURRENT shell environment.
  Missing tools in one environment do not imply they are absent in others.

OPTIONS
  --profile PROFILE      Limit the requirements checked (default: all)
  --help                 Show this guide

EXAMPLES
  conda run -n star_env bash environment/check_environment.sh --profile star
  conda run -n trimgalore_env bash environment/check_environment.sh --profile trim
  conda run -n bismark_env bash environment/check_environment.sh --profile bismark
EOF
}
profile=all
while (($#));do case "$1" in
  --profile) (($#>=2)) || exit 2;profile="$2";shift 2;;
  -h|--help)help;exit 0;;
  *)echo "Unknown option $1" >&2;exit 2;;
esac;done
[[ "$profile" =~ ^(all|core|qc|trim|star|bismark|bwa)$ ]] || { echo 'Unknown profile' >&2;exit 2; }
base=(bash python3)
case "$profile" in
 core) tools=(samtools bedtools multiqc);modules=(pysam scipy numpy);;
 qc) tools=(fastqc fastp multiqc);modules=();;
 trim) tools=(trim_galore cutadapt multiqc);modules=();;
 star) tools=(STAR samtools);modules=();;
 bismark) tools=(bismark deduplicate_bismark bismark_methylation_extractor bismark_genome_preparation bowtie2 bowtie2-inspect samtools multiqc);modules=();;
 bwa) tools=(bwa-mem2 bwameth.py samtools);modules=();;
 all) tools=(samtools bedtools multiqc fastqc fastp trim_galore cutadapt STAR bismark bowtie2 bwa-mem2 bwameth.py);modules=(pysam scipy numpy);;
esac
missing=0
for program in "${base[@]}" "${tools[@]}";do
 if command -v "$program" >/dev/null 2>&1;then printf 'OK      %-16s %s\n' "$program" "$(command -v "$program")";
 else printf 'MISSING %-16s\n' "$program";missing=1;fi
done
if ((${#modules[@]}));then
 for module in "${modules[@]}";do
  if python3 -c "import $module" >/dev/null 2>&1;then printf 'OK      python:%s\n' "$module";
  else printf 'MISSING python:%s\n' "$module";missing=1;fi
 done
fi
if ((missing));then echo 'CHECK FAILED: missing requirements in CURRENT environment' >&2;exit 1;fi
echo "CHECK PASS: $profile"
```
