## Supplementary material for "Enhanced Tet-assisted Pyridine Borane Sequencing enables quantitative 5-methylcytosine profiling in DNA and RNA": SI_RNA-TAPS_pipeline: create_env.sh

```
#!/usr/bin/env bash
# Created by Serhiy Voychuk (svoychuk@hotmail.com), Dr. Pascal Giehr group, LMU, Munchen, 2026
set -euo pipefail
HERE="$(cd "$(dirname "${BASH_SOURCE[0]}")" && pwd -P)"
help(){ cat <<'EOF'
ModTrace — environment provisioning
========================================

USAGE
  bash environment/create_env.sh PROFILE [OPTIONS]
  bash run_pipeline.sh --make_env PROFILE [OPTIONS]

PROFILES
  all        Create six SEPARATE environments: core, qc, trim, star, bismark, bwa
  core       ParseBAM, custom deduplication, FindEdits, reports and general utilities
  qc         FastQC, fastp, MultiQC
  trim       Trim Galore, cutadapt, MultiQC
  star       STAR and SAMtools
  bismark    Bismark, Bowtie2, SAMtools
  bwa        BWA-MEM2, bwa-meth and SAMtools

OPTIONS
  --dry-run             Show planned commands; never install anything
  --manager EXECUTABLE  Explicit conda/mamba executable (default: mamba, else conda)
  --settings FILE       Environment registry to update on successful validation
  --help                Show this guide

SAFETY / REPRODUCIBILITY
  Uses environment/profiles/*.yml; existing environments are not overwritten.
  The package specs are initial reproducible recipes, not lockfiles.
  Installation requires channel/network access and may require a login node.
  Does NOT install SLURM, reference genomes, or STAR/Bismark indexes.
  Adjust environment names in CONFIG after creating these profiles.

EXAMPLES
  bash run_pipeline.sh --make_env star --dry-run
  bash run_pipeline.sh --make_env all --manager /path/to/mamba
  bash environment/check_environment.sh --profile star
EOF
}
case "${1:-}" in -h|--help|'') help;exit 0;;esac
profile="$1";shift
[[ "$profile" =~ ^(all|core|qc|trim|star|bismark|bwa)$ ]] || { echo "Unsupported profile: $profile" >&2;help;exit 2; }
DRY=0;manager='';registry="$HERE/env_settings.sh"
while (($#));do
 case "$1" in
   --dry-run) DRY=1;shift;;
   --manager) (($#>=2)) || { echo 'Missing --manager value' >&2;exit 2; };manager="$2";shift 2;;
   --settings) (($#>=2)) || exit 2;registry="$2";shift 2;;
   -h|--help) help;exit 0;;
   *)echo "Unknown option: $1" >&2;exit 2;;
 esac
done
if [[ -z "$manager" ]];then
 if command -v mamba >/dev/null 2>&1;then manager="$(command -v mamba)";
 elif command -v conda >/dev/null 2>&1;then manager="$(command -v conda)";
 elif ((DRY));then manager=conda;
 else echo 'Neither conda nor mamba is available; set --manager' >&2;exit 127;fi
fi
profiles=("$profile");[[ "$profile" != all ]] || profiles=(core qc trim star bismark bwa)
for p in "${profiles[@]}";do
 yaml="$HERE/profiles/$p.yml"
 [[ -s "$yaml" ]] || { echo "Missing profile $yaml" >&2;exit 3; }
 if ((DRY));then printf 'PLAN: %q env create --file %q --prefix %q\n' "$manager" "$yaml" "$HERE/../.modtrace/environments/modtrace-$p";continue;fi
 [[ -x "$manager" ]] || { echo "Not executable: $manager" >&2;exit 127; }
 name="$(sed -nE 's/^name:[[:space:]]*//p' "$yaml" | head -1)"
 [[ "$name" == "modtrace-$p" ]] || exit 3
 ROOT="$(cd "$HERE/.." && pwd -P)"
 [[ ! -L "$ROOT/.modtrace" && ! -L "$ROOT/.modtrace/environments" ]] || exit 3
 mkdir -p "$ROOT/.modtrace/environments"
 prefix="$ROOT/.modtrace/environments/$name"
 [[ ! -e "$prefix" && ! -L "$prefix" ]] || { echo "Existing private prefix: $prefix; register it or choose a fresh installation" >&2;exit 3; }
 echo "CREATE environment profile: $p at $prefix"
 "$manager" env create --file "$yaml" --prefix "$prefix"
 python3 "$ROOT/utils/installation/resource_manifest.py" record-env "$prefix" "$manager"
 # Profile recipes specify the environment name; only record it when requirements pass.
 name="$(sed -nE 's/^name:[[:space:]]*//p' "$yaml" | head -1)"
 [[ -n "$name" ]] || { echo "Profile lacks name: $yaml" >&2;exit 3; }
 # Use the actual selected manager for validation; do not corrupt registry on failed install.
 bash "$HERE/manage_env.sh" --set "$p" "$prefix" --settings "$registry"
done
```
