## Supplementary material for "Enhanced Tet-assisted Pyridine Borane Sequencing enables quantitative 5-methylcytosine profiling in DNA and RNA": SI_RNA-TAPS_pipeline: env_registry.py

```
#!/usr/bin/env python3
# Created by Serhiy Voychuk (svoychuk@hotmail.com), Dr. Pascal Giehr group, LMU, Munchen, 2026
"""Atomically update known keys in the local environment settings registry."""
import argparse
import os
import re
import shlex
import tempfile
import json
import subprocess
from pathlib import Path

PROFILES = ('core', 'qc', 'trim', 'star', 'bismark', 'bwa')


def update(settings: Path, profile: str, name: str, validated: str):
    key = profile.upper()
    if profile not in PROFILES: raise ValueError('Unsupported profile')
    if not Path(name).is_absolute():
        raise ValueError('Environment must be an absolute prefix path')
    if '\n' in name or '\r' in name:
        raise ValueError('Invalid environment prefix')
    src = settings.read_text()
    for variable, value in ((f'ENV_{key}', shlex.quote(name)),
                            (f'ENV_{key}_VALIDATED', validated)):
        pattern = re.compile(r'(?m)^' + re.escape(variable) + r'=.*$')
        if not pattern.search(src): raise ValueError('Registry missing key: ' + variable)
        src = pattern.sub(lambda m: variable + '=' + value, src, count=1)
    fd, temp = tempfile.mkstemp(prefix='.env_registry_', dir=str(settings.parent))
    try:
        with os.fdopen(fd, 'w') as out: out.write(src)
        os.chmod(temp, settings.stat().st_mode & 0o777)
        os.replace(temp, settings)
    finally:
        if os.path.exists(temp): os.unlink(temp)


def resolve(name: str, runner: str) -> str:
    """Locate an environment by prefix or unambiguous name, independent of shell envs_dirs."""
    import shutil
    candidate = Path(name).expanduser()
    if candidate.is_absolute():
        paths = [candidate]
    else:
        if not re.fullmatch(r'[A-Za-z0-9_.-]+', name):
            raise ValueError('Use an environment name or absolute prefix')
        paths = []
        try:
            result = subprocess.run([runner, 'info', '--envs', '--json'], capture_output=True,
                                    text=True, timeout=25, check=True)
            data = json.loads(result.stdout)
            paths.extend(Path(x) for x in data.get('envs', []) if Path(x).name == name)
        except (OSError, subprocess.SubprocessError, ValueError):
            pass
        # Conda's base prefix is authoritative even when envs_dirs is wrong.
        try:
            base = subprocess.run([runner, 'info', '--base'], capture_output=True,
                                  text=True, timeout=25, check=True).stdout.strip()
            if base: paths.append(Path(base) / 'envs' / name)
        except (OSError, subprocess.SubprocessError):
            pass
        # Handle Conda installations where CLI envs_dirs has been reset by a shell init.
        runner_path = Path(shutil.which(runner) or runner).expanduser()
        if runner_path.is_absolute() and runner_path.parent.name == 'bin':
            paths.append(runner_path.parent.parent / 'envs' / name)
        for envdir in os.environ.get('CONDA_ENVS_PATH', '').split(os.pathsep):
            if envdir: paths.append(Path(envdir).expanduser() / name)
        paths.append(Path.home() / '.conda' / 'envs' / name)
    good = sorted({str(x.resolve()) for x in paths if x.is_dir() and
                   (x / 'conda-meta' / 'history').is_file()})
    if not good:
        raise ValueError(f"Cannot resolve Conda environment {name!r}; provide its absolute prefix")
    if len(good) > 1:
        raise ValueError(f"Ambiguous environment {name!r}: {', '.join(good)}; specify absolute prefix")
    return good[0]


if __name__ == '__main__':
    parser = argparse.ArgumentParser(description=__doc__)
    parser.add_argument('--settings', type=Path)
    parser.add_argument('--resolve', metavar='NAME_OR_PREFIX')
    parser.add_argument('--runner', default='conda')
    parser.add_argument('--profile', choices=PROFILES)
    parser.add_argument('--name')
    parser.add_argument('--validated', choices=('true', 'false'))
    args = parser.parse_args()
    if args.resolve is not None:
        print(resolve(args.resolve, args.runner))
    else:
        if not all((args.settings, args.profile, args.name, args.validated)):
            parser.error('--settings, --profile, --name and --validated are required for update')
        update(args.settings, args.profile, args.name, args.validated)
```
