## Supplementary material for "Enhanced Tet-assisted Pyridine Borane Sequencing enables quantitative 5-methylcytosine profiling in DNA and RNA": SI_RNA-TAPS_pipeline: env_settings.example.sh

```
#!/usr/bin/env bash
# Created by Serhiy Voychuk (svoychuk@hotmail.com), Dr. Pascal Giehr group, LMU, Munchen, 2026
# Validated profile paths are absolute Conda prefixes (not environment names).
# Local environment registry. Edit names, or use environment/manage_env.sh --set.
# Keep site-specific paths here; never put local paths in workers.
# Registry status is revalidated silently before real jobs; true is not blindly trusted.
CONDA_RUNNER=conda
ENV_CORE=''
ENV_CORE_VALIDATED=false
ENV_QC=''
ENV_QC_VALIDATED=false
ENV_TRIM=''
ENV_TRIM_VALIDATED=false
ENV_STAR=''
ENV_STAR_VALIDATED=false
ENV_BISMARK=''
ENV_BISMARK_VALIDATED=false
ENV_BWA=''
ENV_BWA_VALIDATED=false
```
