## Supplementary material for "Enhanced Tet-assisted Pyridine Borane Sequencing enables quantitative 5-methylcytosine profiling in DNA and RNA": SI_RNA-TAPS_pipeline: environment.yml

```
# Single-environment starting point. Resolve package availability for your platform.
name: modtrace
channels:
  - conda-forge
  - bioconda
  - defaults
dependencies:
  - python>=3.10
  - pysam
  - scipy
  - numpy
  - samtools
  - star
  - bismark
  - bowtie2
  - bwa-mem2
  - bwa-meth
  - trim-galore
  - fastqc
  - fastp
  - multiqc
  - bedtools
  - cutadapt
  - pigz
  - perl
  - r-base
```
