## Supplementary material for "Enhanced Tet-assisted Pyridine Borane Sequencing enables quantitative 5-methylcytosine profiling in DNA and RNA": SI_RNA-TAPS_pipeline: install.sh

```
#!/usr/bin/env bash
# Created by Serhiy Voychuk (svoychuk@hotmail.com), Dr. Pascal Giehr group, LMU, Munchen, 2026
set -euo pipefail
HERE="$(cd "$(dirname "${BASH_SOURCE[0]}")" && pwd -P)"
help(){ cat <<'HELP'
ModTrace installation
USAGE
  bash run_pipeline.sh --install [--star] [--bismark] [--dry-run]
  --install              Install all supported workflow profiles (five).
  --install --star       Install core, qc, trim and STAR.
  --install --bismark    Install core, qc, trim and Bismark.
  --dry-run              Preview without creating or registering environments.
  --help                 Show this help.
Use --make_env PROFILE for an individual environment.
Requires Conda, Python 3 and network access for new environments.
References, indexes and FASTQ are prepared separately.
Existing compatible environments are reused; invalid ones are not overwritten.
New environments are private prefixes under .modtrace/environments/.
HELP
}
star=0; bismark=0; dry=0
while (($#)); do
 case "$1" in
 --star) star=1;; --bismark) bismark=1;; --dry-run) dry=1;;
 --help|-h) help; exit 0;; *) echo "Unknown install option: $1" >&2; exit 2;; esac
 shift
done
if (( !star && !bismark )); then star=1; bismark=1; fi
profiles=(core qc trim)
if ((star)); then profiles+=(star); fi
if ((bismark)); then profiles+=(bismark); fi
registry="$HERE/env_settings.sh"
if ((dry)); then
 for p in "${profiles[@]}"; do echo "PLAN install or reuse: $p"; done
 exit 0
fi
[[ -s "$registry" ]] || { echo "Missing registry: $registry" >&2; exit 3; }
command -v python3 >/dev/null
source "$registry"
command -v "$CONDA_RUNNER" >/dev/null
for p in "${profiles[@]}"; do
 source "$registry"
 key="ENV_${p^^}"
 if [[ -n "${!key:-}" ]]; then
   echo "CHECK registered profile: $p"
   bash "$HERE/manage_env.sh" --check "$p"
 else
   name="modtrace-$p"
   # Use the existing registry resolver; never guess a prefix or overwrite an environment.
   if prefix="$(python3 "$HERE/env_registry.py" --resolve "$name" --runner "$CONDA_RUNNER" 2>/dev/null)" && [[ "$prefix" != */.modtrace/environments/* || "$prefix" == "$(cd "$HERE/.." && pwd -P)/.modtrace/environments/"* ]]; then
     echo "REUSE environment: $prefix"
     bash "$HERE/manage_env.sh" --set "$p" "$prefix"
   else
     bash "$HERE/create_env.sh" "$p" --manager "$(command -v "$CONDA_RUNNER")"
   fi
 fi
 echo "PASS: $p"
done
bash "$HERE/manage_env.sh" --status
echo 'PASS: ModTrace installation'
```
