## Supplementary material for "Enhanced Tet-assisted Pyridine Borane Sequencing enables quantitative 5-methylcytosine profiling in DNA and RNA": SI_RNA-TAPS_pipeline: manage_env.sh

```
#!/usr/bin/env bash
# Created by Serhiy Voychuk (svoychuk@hotmail.com), Dr. Pascal Giehr group, LMU, Munchen, 2026
set -euo pipefail
HERE="$(cd "$(dirname "${BASH_SOURCE[0]}")" && pwd -P)"
REGISTRY="$HERE/env_settings.sh"
help(){ cat <<'EOF'
ModTrace — environment registry
====================================

USAGE
  bash environment/manage_env.sh --status [--settings FILE]
  bash environment/manage_env.sh --set PROFILE ENV_NAME [--settings FILE]
  bash environment/manage_env.sh --check PROFILE [--settings FILE]

PROFILES
  core | qc | trim | star | bismark | bwa

BEHAVIOUR
  --set accepts an environment NAME or absolute PREFIX, resolves and validates it.
  --check re-validates a registered environment by PREFIX, silently on success, sets
          PROFILE_VALIDATED=true; failures set false and print repair advice.
  --status lists absolute prefixes and last recorded validation flags without checks.
  --settings selects a different registry (default environment/env_settings.sh).
  Use --make_env in the main pipeline to create and register environments.

EXAMPLES
  bash environment/manage_env.sh --set core modtrace-core
  bash environment/manage_env.sh --set trim /path/to/miniforge3/envs/trimgalore_env
  bash environment/manage_env.sh --check star
EOF
}
cmd="${1:---help}"; shift || true
profile='' envname=''
case "$cmd" in
 --status) ;;
 --set) (($#>=2)) || { help >&2;exit 2;};profile="$1";envname="$2";shift 2;;
 --check) (($#>=1)) || { help >&2;exit 2;};profile="$1";shift;;
 -h|--help)help;exit 0;;
 *)echo "Unknown option: $cmd" >&2;help >&2;exit 2;;
esac
while (($#));do case "$1" in
 --settings) (($#>=2)) || exit 2;REGISTRY="$2";shift 2;;
 *)echo "Unknown option $1" >&2;exit 2;;
esac;done
[[ -z "$profile" || "$profile" =~ ^(core|qc|trim|star|bismark|bwa)$ ]] || { echo "Invalid profile: $profile" >&2;exit 2; }
[[ -s "$REGISTRY" ]] || { echo "Missing environment registry $REGISTRY" >&2;exit 3; }
# Registry is a user-owned trusted shell config, same trust boundary as the pipeline CONFIG.
source "$REGISTRY"
: "${CONDA_RUNNER:=conda}"
if [[ "$cmd" == --status ]];then
 for key in core qc trim star bismark bwa;do
  upper="${key^^}";nkey="ENV_${upper}";vkey="ENV_${upper}_VALIDATED"
  printf '%-9s %-24s validated=%s\n' "$key" "${!nkey:-<unset>}" "${!vkey:-false}"
 done
 exit 0
fi
if [[ "$cmd" == --check ]];then
 key="ENV_${profile^^}";envname="${!key:-}"
 if [[ -z "$envname" ]];then
   echo "ENVIRONMENT MISSING: $profile; register an existing environment with: bash environment/manage_env.sh --set $profile NAME_OR_PREFIX" >&2
   echo "Or create one: bash run_pipeline.sh --make_env $profile" >&2
   exit 4
 fi
fi
# Conda executable may be a command on PATH or an absolute path.
if ! command -v "$CONDA_RUNNER" >/dev/null 2>&1;then
  echo "Conda runner missing: $CONDA_RUNNER; edit CONDA_RUNNER in $REGISTRY" >&2;exit 4
fi
# Resolve names once and persist real prefixes.  Do not trust CONDA_ENVS_PATH on SLURM.
if ! envprefix="$(python3 "$HERE/env_registry.py" --resolve "$envname" --runner "$CONDA_RUNNER")"; then
  echo "Cannot resolve profile=$profile environment=$envname. Supply an absolute prefix: --set $profile /path/to/env" >&2
  exit 4
fi
# Validate inside the intended prefix, not in the interactive shell's environment.
if "$CONDA_RUNNER" run --no-capture-output -p "$envprefix" bash "$HERE/check_environment.sh" --profile "$profile" >/dev/null 2>&1;then
  result=true
else
  result=false
fi
# Atomic registry edit, limited to named values (no runtime logic in registry).
python3 "$HERE/env_registry.py" --settings "$REGISTRY" --profile "$profile" --name "$envprefix" --validated "$result"
if [[ "$result" != true ]];then
 echo "ENVIRONMENT INVALID: profile=$profile prefix=$envprefix" >&2
 "$CONDA_RUNNER" run --no-capture-output -p "$envprefix" bash "$HERE/check_environment.sh" --profile "$profile" >&2 || true
 echo "Install/repair the dependencies, then run: bash environment/manage_env.sh --check $profile" >&2
 exit 5
fi
```
