## Supplementary material for "Enhanced Tet-assisted Pyridine Borane Sequencing enables quantitative 5-methylcytosine profiling in DNA and RNA": SI_RNA-TAPS_pipeline: filter_bam.sh

```
#!/bin/bash
# Created by Serhiy Voychuk (svoychuk@hotmail.com), Dr. Pascal Giehr group, LMU, Munchen, 2026
#SBATCH --job-name=filter_bam
#SBATCH --cpus-per-task=8
#SBATCH --mem=16G

if [[ "${1:-}" == --help || "${1:-}" == -h ]];then
  cat <<'WORKER_HELP'
ModTrace — SAMtools BAM filtering
=======================================

USAGE
  bash filtering/filter_bam.sh --help
  bash filtering/filter_bam.sh --sample NAME --input FILE --out DIR [-F 2308] [--min-mapq N]

INPUT CONTRACT (environment variables)
  SAMPLE INPUT_BAM OUT_DIR FILTER_TYPE MIN_MAPQ SLURM_CPUS_PER_TASK
  All input/output paths are supplied by the caller; no hard-coded user directories.

OUTPUT
  ${OUT_DIR}/${SAMPLE}_filtered.bam

REQUIREMENTS
  samtools
  Run in a prepared environment (or use CONFIG stage-specific *_ENV via master).

EXAMPLE
  bash filtering/filter_bam.sh --help
WORKER_HELP
  exit 0
fi
# Standalone adapter. CLI options take precedence over environment variables.
while (($#));do
 case "$1" in
 --sample|--input|--out|--filter-flags|-F|--min-mapq|--threads|--seq-type)
  (($#>=2)) || { echo "Missing value for $1" >&2;exit 2; }
  case "$1" in
   --sample)SAMPLE="$2";;--input)INPUT_BAM="$2";;--out)OUT_DIR="$2";;
   --filter-flags|-F)FILTER_TYPE="$2";;--min-mapq)MIN_MAPQ="$2";;
   --threads)SLURM_CPUS_PER_TASK="$2";;--seq-type)SEQ_TYPE="$2";;
  esac;shift 2;;
 *) echo "Unknown argument: $1" >&2;exit 2;;
 esac
done
set -eo pipefail


# ---------------------------------------------------------
# Parameters may be supplied through --export
# ---------------------------------------------------------
SEQ_TYPE="${SEQ_TYPE:-RNA}"          # RNA or DNA
MIN_MAPQ="${MIN_MAPQ:-0}"            # DNA default is set below when unspecified
FILTER_TYPE="${FILTER_TYPE:-3332}"
REMOVE_DUPLICATES="${REMOVE_DUPLICATES:-FALSE}"

SEQ_TYPE=$(echo "$SEQ_TYPE" | tr '[:lower:]' '[:upper:]')

# ---------------------------------------------------------
# Determine the input directory and behavior
# ---------------------------------------------------------
if [[ -n "${INPUT_BAM:-}" ]]; then
    BAM_IN="$INPUT_BAM"
    : "${OUT_DIR:?OUT_DIR required}"
else
    BAM_IN="${OUT_DIR}/${SAMPLE}_Aligned.sortedByCoord.out.bam"
    DEFAULT_MAPQ=0
fi

# Set a suitable default when MIN_MAPQ is not explicitly supplied
if [[ "$MIN_MAPQ" == "0" && "$SEQ_TYPE" == "DNA" ]]; then
    MIN_MAPQ=0
fi

BAM_MARKED="${OUT_DIR}/${SAMPLE}.marked.bam"
BAM_OUT="${OUT_DIR}/${SAMPLE}_filtered.bam"

echo "================================================"
echo "Sample          : ${SAMPLE}"
echo "SEQ_TYPE        : ${SEQ_TYPE}"
echo "Input BAM       : ${BAM_IN}"
echo "MIN_MAPQ        : ${MIN_MAPQ}"
echo "Remove dups     : ${REMOVE_DUPLICATES}"
echo "================================================"

if [ ! -f "$BAM_IN" ]; then
    echo "[X] ERROR: Input BAM not found: $BAM_IN"
    exit 1
fi

if [ ! -f "${BAM_IN}.bai" ]; then
    echo "Indexing input BAM..."
    samtools index -@ 8 "$BAM_IN"
fi

# Only use samtools markdup if explicitly requested.
case "${REMOVE_DUPLICATES^^}" in
  FALSE|NO|0)
    BAM_MARKED="$BAM_IN"
    echo "Deduplication disabled: preserve duplicate reads and flags"
    ;;
  TRUE|YES|1)
    echo "Explicit samtools markdup duplicate removal requested"
    samtools collate -u -O -@ 8 "$BAM_IN" | \
      samtools fixmate -m -u - - | \
      samtools sort -@ 8 -o "${OUT_DIR}/${SAMPLE}.fixcoord.bam"
    samtools markdup -@ 8 -r -s "${OUT_DIR}/${SAMPLE}.fixcoord.bam" "${OUT_DIR}/${SAMPLE}.deduplicated.bam"
    BAM_MARKED="${OUT_DIR}/${SAMPLE}.deduplicated.bam"
    rm -f "${OUT_DIR}/${SAMPLE}.fixcoord.bam"
    ;;
  CUSTOM)
    echo "ERROR: CUSTOM dedup is implemented downstream in NH-aware parser; do not run in BAM filter" >&2
    exit 2
    ;;
  *) echo "ERROR: invalid REMOVE_DUPLICATES=$REMOVE_DUPLICATES" >&2; exit 2 ;;
esac

# ---------------------------------------------------------
# 2. Filter BAM records
# ---------------------------------------------------------
samtools view -@ 8 -b -F "$FILTER_TYPE" -q "$MIN_MAPQ" \
    "$BAM_MARKED" -o "$BAM_OUT"

samtools index -@ 8 "$BAM_OUT"

# ---------------------------------------------------------
# Collect statistics
# ---------------------------------------------------------
TOTAL_IN=$(samtools view -c "$BAM_IN")
TOTAL_MARKED=$(samtools view -c "$BAM_MARKED")
TOTAL_OUT=$(samtools view -c "$BAM_OUT")
DUP_STATS=$(samtools flagstat "$BAM_MARKED" | grep -i duplicate || true)

echo "Stats for ${SAMPLE}:"
echo "  - Total before markdup : ${TOTAL_IN}"
echo "  - After markdup        : ${TOTAL_MARKED}"
echo "  - After filtering      : ${TOTAL_OUT}"
echo "  - Duplicate info       : ${DUP_STATS}"
echo "Filtered BAM             : ${BAM_OUT}"
echo "================================================"
echo "Filtering completed for ${SAMPLE} at $(date)"
```
