## Supplementary material for "Enhanced Tet-assisted Pyridine Borane Sequencing enables quantitative 5-methylcytosine profiling in DNA and RNA": SI_RNA-TAPS_pipeline: find_edits.py

```
#!/usr/bin/env python3
# Created by Serhiy Voychuk (svoychuk@hotmail.com), Dr. Pascal Giehr group, LMU, Munchen, 2026
"""ModTrace: paired DNA/RNA Fisher/BH calls from canonical full ParseBAM matrices.

- Streaming sorted merge of case/control (no per-transcript chrom_chunks).
- Informative depth and chemistry-aware target count are provided by ParseBAM.
- Two-sided Fisher over all matched reference-C sites with N>=min-depth in both.
- BH over ALL tested positions per pair/reference/NH branch, before delta filtering.
- Positive enrichment: permissive q<=0.05 delta>=0.02; strict q<=0.01 delta>=0.05.
- ALL tested rows written to AllSites; only statistically supported to UnifiedFiltered.
- GTF transcript biotype and exon-to-genome projection; genomic interval gene annotations.
- No deduplication, HS testing, or PB normalization performed here.

Dependencies: scipy, pysam (for reference context); Python >=3.9.
"""
import argparse
import bisect
import csv
import gzip
import json
import math
import os
import sqlite3
import tempfile
import sys
sys.path.insert(0,str(__import__("pathlib").Path(__file__).resolve().parents[1]/"utils"))
from dss_writer import sha256
from collections import Counter, defaultdict
from pathlib import Path
from scipy.stats import fisher_exact

COLS = ('chr','pos','strand','ref_base','case','control','case_N','case_X',
        'control_N','control_X','case_score','control_score','delta_score',
        'fisher_pvalue','fdr_bh','pass_permissive','pass_strict','classification',
        'gene_id','gene_name','gene_biotype','transcript_biotype','transcript_id',
        'genomic_chr','genomic_pos','genomic_strand','feature_class','motif_7mer',
        'cytosine_context','reference_validated') + tuple(f'{side}_{b}' for side in ('case','control') for b in ('A','C','G','T','N_ambiguous','coverage'))


def opener(path,mode='rt'):
    return gzip.open(path,mode,newline='') if str(path).endswith('.gz') else open(path,mode,newline='')


def attrs(s):
    # Ensembl GTF attributes: key "value";
    import re
    return dict(re.findall(r'(\S+)\s+"([^"]*)"',s))


class Annotation:
    def __init__(self,gtf,reference_type):
        self.ref_type=reference_type
        self.tx={}
        self.genes=defaultdict(list)
        self.starts={}
        self.max_end_prefix={}
        if gtf:
            self.load(gtf)

    def load(self,gtf):
        with opener(gtf) as fh:
            for line in fh:
                if line.startswith('#'): continue
                x=line.rstrip('\n').split('\t')
                if len(x)<9: continue
                chrom,feature,strand=x[0],x[2].lower(),x[6]
                if feature not in ('gene','transcript','exon','cds','five_prime_utr','three_prime_utr','five_prime_utr','3utr','5utr','utr'):
                    continue
                a,b=int(x[3]),int(x[4]);at=attrs(x[8]);tid=at.get('transcript_id');gid=at.get('gene_id','')
                if feature=='gene':
                    if gid:
                        self.genes[chrom].append((a,b,gid,at.get('gene_name',''),at.get('gene_biotype',at.get('gene_type',''))))
                    continue
                if not tid:continue
                rec=self.tx.setdefault(tid,{'gene_id':gid,'gene_name':'','gene_biotype':'',
                    'transcript_biotype':'','genomic_chr':chrom,'genomic_strand':strand,'exons':[],'features':[]})
                for k in ('gene_name','gene_biotype','transcript_biotype'):
                    v=at.get(k,at.get('gene_type' if k=='gene_biotype' else 'transcript_type',''))
                    if v:rec[k]=v
                if feature=='exon':rec['exons'].append((a,b))
                elif feature not in ('transcript',):rec['features'].append((a,b,feature))
        # GTF may only give gene biotype on gene features.
        by_gene={r[2]:r for chrom,arr in self.genes.items() for r in arr}
        for t in self.tx.values():
            gene=by_gene.get(t['gene_id'])
            if gene:
                if not t['gene_name']:t['gene_name']=gene[3]
                if not t['gene_biotype']:t['gene_biotype']=gene[4]
            if not t['transcript_biotype']:t['transcript_biotype']=t['gene_biotype']
            t['exons'].sort(reverse=t['genomic_strand']=='-')
        for chrom,arr in self.genes.items():
            arr.sort()
            self.starts[chrom]=[r[0] for r in arr]
            mx=0; prefix=[]
            for r in arr:
                mx=max(mx,r[1]);prefix.append(mx)
            self.max_end_prefix[chrom]=prefix

    def get(self,chrom,pos):
        out=dict(gene_id='',gene_name='',gene_biotype='',transcript_biotype='',
                 transcript_id='',genomic_chr='',genomic_pos='',genomic_strand='',feature_class='intergenic')
        if self.ref_type=='transcriptome':
            t=self.tx.get(chrom)
            if not t:
                out['feature_class']='unannotated_transcript'
                return out
            for k in ('gene_id','gene_name','gene_biotype','transcript_biotype','genomic_chr','genomic_strand'):
                out[k]=t[k]
            out['transcript_id']=chrom
            p=pos
            for a,b in t['exons']:
                length=b-a+1
                if p<=length:
                    gp=a+p-1 if t['genomic_strand']=='+' else b-p+1
                    out['genomic_pos']=gp
                    out['feature_class']='exon'
                    for c,d,ft in t['features']:
                        if c<=gp<=d:
                            out['feature_class']=ft
                            break
                    break
                p-=length
            if out['genomic_pos']=='':out['feature_class']='no_exon_projection'
            return out
        out.update(genomic_chr=chrom,genomic_pos=pos)
        arr=self.genes.get(chrom,[])
        starts=self.starts.get(chrom,[])
        i=bisect.bisect_right(starts,pos)-1
        hits=[]
        # Scan earlier starts for overlaps; do not truncate at arbitrary 25 genes.
        while i>=0 and self.max_end_prefix[chrom][i]>=pos:
            a,b,gid,name,bt=arr[i]
            if a<=pos<=b:hits.append((a,b,gid,name,bt))
            i-=1
        if hits:
            hits.sort(key=lambda x:(x[1]-x[0],x[0],x[2]))
            x=hits[0]
            out.update(gene_id=x[2],gene_name=x[3],gene_biotype=x[4],transcript_biotype='',feature_class='gene_overlap')
            if len(hits)>1:out['feature_class']='ambiguous_gene_overlap'
        return out


class Reference:
    def __init__(self,fa):
        self.fa=None
        if fa:
            import pysam
            path=Path(fa)
            if not Path(str(path)+'.fai').exists():
                raise FileNotFoundError(f'FASTA index missing; run samtools faidx {path}')
            self.fa=pysam.FastaFile(str(path))
    def annotate(self,chrom,pos,ref,rt):
        d={'motif_7mer':'NNNNNNN','cytosine_context':'Unknown','reference_validated':'NO_REFERENCE'}
        if self.fa is None:return d
        try:
            ln=self.fa.get_reference_length(chrom)
            start=pos-4;end=pos+3 # 0-based fa fetch: pos-1 center
            seq='N'*max(0,-start)+self.fa.fetch(chrom,max(0,start),min(ln,end)).upper()+'N'*max(0,end-ln)
            if rt=='genome' and ref=='G':seq=seq.translate(str.maketrans('ACGTN','TGCAN'))[::-1]
            d['motif_7mer']=seq
            if len(seq)!=7 or seq[3]!='C':
                d['reference_validated']='INVALID_CENTRAL_BASE';return d
            d['reference_validated']='Yes' if set(seq)<=set('ACGT') else 'EDGE_OR_AMBIGUOUS'
            a,b=seq[4:6]
            d['cytosine_context']='CpG' if a=='G' else 'CHG' if a in 'ACT' and b=='G' else 'CHH' if a in 'ACT' and b in 'ACT' else 'Unknown'
        except (KeyError,ValueError):
            d['reference_validated']='MISSING_REFERENCE'
        return d
    def close(self):
        if self.fa:self.fa.close()


def read_next(reader,prev,label):
    try:r=next(reader)
    except StopIteration:return None
    key=(r['chr'],int(r['pos']),r['strand'],r['ref_base'].upper())
    if prev is not None and key<=prev:
        raise ValueError(f'{label}: unsorted or duplicate key: {prev} -> {key}. Use canonical sorted ParseBAM bulk.')
    if r.get('cell_id','BULK')!='BULK':raise ValueError(f'{label}: FindEdits requires BULK cell_id; SingleCell needs explicit aggregation')
    vals={b:int(r[b]) for b in ('A','C','G','T','N')}
    cov=int(r['coverage'])
    if any(x<0 for x in vals.values()) or sum(vals.values())!=cov:
        raise ValueError(f'{label}: invalid coverage at {key}')
    n,x=int(r['informative_coverage']),int(r['target_count'])
    if not 0<=x<=n<=cov:raise ValueError(f'{label}: invalid canonical counts at {key}')
    return key,n,x,tuple(vals[b] for b in 'ACGTN')+(cov,)


def merge_matrices(casefile,ctrlfile,reference_type="genome"):
    with opener(casefile) as ca,opener(ctrlfile) as co:
        rca=csv.DictReader(ca,delimiter='\t');rco=csv.DictReader(co,delimiter='\t')
        req=set('chr pos strand cell_id ref_base A C G T N coverage informative_coverage target_count'.split())
        for rr,path in ((rca,casefile),(rco,ctrlfile)):
            if not req.issubset(rr.fieldnames or []):raise ValueError(f'{path} missing canonical columns')
        a=read_next(rca,None,casefile);b=read_next(rco,None,ctrlfile);zero=(0,0,(0,)*6)
        while a is not None or b is not None:
            if b is None or (a is not None and a[0]<b[0]):
                key=a[0];v1=a[1:];v0=zero;a=read_next(rca,key,casefile)
            elif a is None or b[0]<a[0]:
                key=b[0];v0=b[1:];v1=zero;b=read_next(rco,key,ctrlfile)
            else:
                key=a[0];v1=a[1:];v0=b[1:];a=read_next(rca,key,casefile);b=read_next(rco,key,ctrlfile)
            if (key[2],key[3])!=("+","C") and not (reference_type=="genome" and (key[2],key[3])==("-","G")):continue
            yield key,v1[0],v1[1],v0[0],v0[1],v1[2],v0[2]


def init_db(db):
    db.executescript('''PRAGMA journal_mode=OFF;PRAGMA synchronous=OFF;PRAGMA temp_store=FILE;
    CREATE TABLE sites(id INTEGER PRIMARY KEY,chr TEXT,pos INTEGER,strand TEXT,ref TEXT,
    case_n INTEGER,case_x INTEGER,control_n INTEGER,control_x INTEGER,
    p REAL,q REAL,delta REAL,raw_counts TEXT);''')


def fisher(n1,x1,n0,x0,alternative):
    return float(fisher_exact([[x1,n1-x1],[x0,n0-x0]],alternative=alternative).pvalue)


def calculate_bh(db):
    m=db.execute('SELECT COUNT(*) FROM sites').fetchone()[0]
    if not m:return 0
    # Descending scan and running minimum is exact Benjamini-Hochberg adjustment.
    previous=1.0;batch=[]
    for index,(idx,p) in enumerate(db.execute('SELECT id,p FROM sites ORDER BY p DESC,id DESC')):
        rank=m-index
        previous=min(previous,min(1.,p*m/rank))
        batch.append((previous,idx))
        if len(batch)==10000:
            db.executemany('UPDATE sites SET q=? WHERE id=?',batch);batch=[]
    if batch:db.executemany('UPDATE sites SET q=? WHERE id=?',batch)
    db.commit()
    return m


def write_results(db,annotation,reference,args,stats):
    prefix=f'{args.sample}_vs_{args.control}'
    allpath=args.outdir/f'{prefix}.AllSites.tsv.gz'
    filtered=args.outdir/f'{prefix}.UnifiedFiltered.tsv.gz'
    cnt=Counter()
    with opener(allpath,'wt') as fh,opener(filtered,'wt') as ff:
        wa=csv.DictWriter(fh,fieldnames=COLS,delimiter='\t',lineterminator='\n')
        wf=csv.DictWriter(ff,fieldnames=COLS,delimiter='\t',lineterminator='\n')
        wa.writeheader();wf.writeheader()
        for chrom,pos,strand,ref,n1,x1,n0,x0,p,q,delta,raw_counts in db.execute('''
          SELECT chr,pos,strand,ref,case_n,case_x,control_n,control_x,p,q,delta,raw_counts
          FROM sites ORDER BY id'''):
            perm=(q<=args.fdr_perm and delta>=args.delta_perm)
            strict=(q<=args.fdr_strict and delta>=args.delta_strict)
            # Guarantee nested classification under normal thresholds.
            if strict and not perm:raise AssertionError('Strict must be subset of Permissive')
            r=dict(chr=chrom,pos=pos,strand=strand,ref_base=ref,
                   case=args.sample,control=args.control,case_N=n1,case_X=x1,
                   control_N=n0,control_X=x0,case_score=f'{x1/n1:.10g}',
                   control_score=f'{x0/n0:.10g}',delta_score=f'{delta:.10g}',
                   fisher_pvalue=f'{p:.12g}',fdr_bh=f'{q:.12g}',
                   pass_permissive=str(perm),pass_strict=str(strict),
                   classification='Strict' if strict else 'Permissive_only' if perm else 'Not_candidate')
            r.update(dict(zip(COLS[-12:],json.loads(raw_counts))))
            r.update(annotation.get(chrom,pos))
            if args.reference_type == 'genome':
                r['genomic_strand'] = strand
            # FASTA verification is required for candidates, and recorded for all tested rows.
            r.update(reference.annotate(chrom,pos,ref,args.reference_type))
            if r['reference_validated'] in ('INVALID_CENTRAL_BASE','MISSING_REFERENCE'):
                raise ValueError(f'Reference-C mismatch at {chrom}:{pos}:{strand}:{ref}')
            wa.writerow(r)
            cnt['tested']+=1
            if perm:
                wf.writerow(r);cnt['permissive']+=1
                cnt['strict' if strict else 'permissive_only']+=1
                cnt['biotype:'+str(r['transcript_biotype'] or 'unannotated')]+=1
    stats.update(cnt)
    return allpath,filtered


def main():
    a=argparse.ArgumentParser(description=__doc__,formatter_class=argparse.ArgumentDefaultsHelpFormatter)
    a.add_argument('--seq-type',choices=['DNA','RNA'],required=True)
    a.add_argument('--case-chemistry',required=True);a.add_argument('--control-chemistry',required=True)
    a.add_argument('--root',type=Path,required=True,help='ModTrace result directory')
    a.add_argument('--reference-type',choices=('genome','transcriptome'),required=True)
    a.add_argument('--sample',required=True);a.add_argument('--control',required=True)
    a.add_argument('--nh',choices=('NH1','NHgt1','ALL'),required=True)
    a.add_argument('--outdir',type=Path,required=True)
    a.add_argument('--ref',type=Path,required=True)
    a.add_argument('--annotation',type=Path,required=True)
    a.add_argument('--min-depth',type=int,default=5)
    a.add_argument('--fdr-perm',type=float,default=0.05)
    a.add_argument('--fdr-strict',type=float,default=0.01)
    a.add_argument('--delta-perm',type=float,default=0.02)
    a.add_argument('--delta-strict',type=float,default=0.05)
    a.add_argument('--alternative',choices=('two-sided','greater'),default='two-sided')
    a.add_argument('--force',action='store_true',help='Explicitly overwrite existing FindEdits output in outdir')
    args=a.parse_args()
    if not 1<=args.min_depth or not(0<=args.fdr_strict<=args.fdr_perm<=1) or not(0<=args.delta_perm<=args.delta_strict<=1):a.error('Invalid thresholds')
    if args.sample==args.control:a.error('sample and control must differ')
    if not args.ref.exists() or not args.annotation.exists():a.error('Reference FASTA/GTF missing')
    if args.seq_type=='DNA' and (args.nh!='ALL' or args.reference_type!='genome' or {args.case_chemistry,args.control_chemistry}-{'BS','TAPS'}):a.error('DNA requires ALL genome and explicit BS/TAPS chemistry')
    reference_id='RefGenome' if args.reference_type=='genome' else 'RefTranscriptome'
    ref_digest=sha256(args.ref);suffix='' if args.nh=='ALL' else '_'+args.nh
    def verified(sample,chem):
        d=args.root/sample/'ParseBAM';path=d/f'{sample}{suffix}_bulk_matrix.tsv.gz'
        info=json.loads((d/f'{sample}.canonical_ready.json').read_text())
        expected=dict(status='READY',schema_version=2,sample=sample,seq_type=args.seq_type,chemistry=chem,reference=reference_id,reference_sha256=ref_digest,target_semantics='METHYLATED' if args.seq_type=='DNA' else 'OBSERVED_CONVERSION')
        if any(info.get(k)!=v for k,v in expected.items()) or args.nh not in info['mapping_classes']:raise ValueError(f'Incompatible manifest: {sample}')
        if sha256(path)!=info['files'].get(path.name):raise ValueError(f'Input checksum mismatch: {path}')
        return path
    p1=verified(args.sample,args.case_chemistry);p0=verified(args.control,args.control_chemistry)
    args.outdir.mkdir(parents=True,exist_ok=True)
    prefix=f'{args.sample}_vs_{args.control}'
    for suffix in ('AllSites.tsv.gz','UnifiedFiltered.tsv.gz','summary.json'):
        fn=args.outdir/f'{prefix}.{suffix}'
        if fn.exists() and not args.force:a.error('Output already exists; use --force: '+str(fn))
    stats=Counter()
    tmp=tempfile.NamedTemporaryFile(prefix='find_edits_',suffix='.sqlite',dir=args.outdir,delete=False)
    tmppath=Path(tmp.name);tmp.close()
    db=sqlite3.connect(str(tmppath))
    try:
        init_db(db)
        batch=[]
        for key,n1,x1,n0,x0,raw1,raw0 in merge_matrices(p1,p0,args.reference_type):
            stats['union_informative_or_C_site']+=1
            if n1==0 or n0==0:
                stats['missing_informative_in_one_sample']+=1;continue
            if min(n1,n0)<args.min_depth:
                stats['not_tested_depth']+=1;continue
            chrom,pos,strand,ref=key
            p=fisher(n1,x1,n0,x0,args.alternative)
            delta=x1/n1-x0/n0
            batch.append((chrom,pos,strand,ref,n1,x1,n0,x0,p,None,delta,json.dumps(raw1+raw0)))
            if len(batch)==10000:
                db.executemany('INSERT INTO sites(chr,pos,strand,ref,case_n,case_x,control_n,control_x,p,q,delta,raw_counts) VALUES(?,?,?,?,?,?,?,?,?,?,?,?)',batch)
                batch=[]
        if batch:db.executemany('INSERT INTO sites(chr,pos,strand,ref,case_n,case_x,control_n,control_x,p,q,delta,raw_counts) VALUES(?,?,?,?,?,?,?,?,?,?,?,?)',batch)
        db.commit()
        m=calculate_bh(db)
        anno=Annotation(args.annotation,args.reference_type)
        ref=Reference(args.ref)
        try:allpath,filtered=write_results(db,anno,ref,args,stats)
        finally:ref.close()
        summary=dict(version='ModTrace_'+(Path(__file__).resolve().parents[1]/'VERSION').read_text().strip(),sample=args.sample,control=args.control,nh=args.nh,
            reference_type=args.reference_type,case_matrix=str(p1),control_matrix=str(p0),
            reference=str(args.ref),gtf=str(args.annotation),
            statistical_test=f'Fisher exact {args.alternative}',
            fdr='BH across all common reference-C sites with informative N>=min_depth in BOTH libraries',
            n_semantics='Canonical informative_coverage and target_count; no inversion in FindEdits',seq_type=args.seq_type,case_chemistry=args.case_chemistry,control_chemistry=args.control_chemistry,target_semantics='METHYLATED' if args.seq_type=='DNA' else 'OBSERVED_CONVERSION',
            multiplicity_note='One pair/NH analysis; read-level significance, not plant-level differential m5C',
            thresholds={'min_depth':args.min_depth,'fdr_perm':args.fdr_perm,'fdr_strict':args.fdr_strict,
                'delta_perm':args.delta_perm,'delta_strict':args.delta_strict},
            counts=dict(stats),outputs={'all_sites':str(allpath),'unified_filtered':str(filtered)})
        (args.outdir/f'{prefix}.summary.json').write_text(json.dumps(summary,indent=2)+'\n')
        print(json.dumps(summary,indent=2),flush=True)
    finally:
        db.close()
        tmppath.unlink(missing_ok=True)

if __name__=='__main__':main()
```
