## Supplementary material for "Enhanced Tet-assisted Pyridine Borane Sequencing enables quantitative 5-methylcytosine profiling in DNA and RNA": SI_RNA-TAPS_pipeline: parse_genome_aligned_bam.py

```
#!/usr/bin/env python3
# Created by Serhiy Voychuk (svoychuk@hotmail.com), Dr. Pascal Giehr group, LMU, Munchen, 2026
"""
parseBAM v4.5.1 — aligner-aware DNA production (asTair-compatible BWA-MEM2)
==========================

Fragment-aware BAM parser for RNA C2U/C2T and DNA C2T analysis:

            BAM
             ↓
            raw observations
             ↓
            external sort by fragment/site
             ↓
            group R1/R2
             ↓
            concordant → one observation
            discordant → discard
             ↓
            external sort again
             ↓
            coverage aggregation

Coverage matrix (WITH HEADER):
    chr pos A C G T N coverage strand cell_id ref_base

Candidate matrix (WITH HEADER):
    ReadID CB UMI chr position EventStrand RefBase ObservedBase BaseQuality

Validated semantics
-------------------
RNA:
    strand = biological transcript strand according to library geometry
    + / ref C / obs T -> target C2T
    - / ref G / obs A -> target G2A

DNA source strand:
    BWAMETH:
        YD=f -> strand +
        YD=r -> strand -

    BWA_MEM2 / asTair-compatible canonical PE semantics:
        FLAG 99  -> strand +
        FLAG 147 -> strand +
        FLAG 83  -> strand -
        FLAG 163 -> strand -
        Other flags are unresolved for strand-specific DNA calling.

    BISMARK:
        Source strand is taken from XG so both mates of a physical fragment
        receive the same source strand:
          XG=CT -> strand +
          XG=GA -> strand -
        XR+XG is additionally classified as OT/CTOT/CTOB/OB for QC:
          XR=CT, XG=CT -> OT
          XR=CT, XG=GA -> OB
          XR=GA, XG=CT -> CTOT
          XR=GA, XG=GA -> CTOB
        XR is NOT used alone for source-strand assignment.

    v4.5 fragment-level source-strand validation (paired-end DNA):
        both mates + -> valid + fragment
        both mates - -> valid - fragment
        conflicting mate source assignments -> discard whole fragment

    If only one mate is observed inside the requested --region, retain it
    with its valid YD. This avoids artificial losses at region boundaries.

    + / ref C / obs T -> target C2T
    - / ref G / obs A -> target G2A

Full coverage:
    All high-quality A/C/G/T/N observations are retained.

Paired-end overlap:
    same fragment/site/strand/cell + same observed base -> count once
    discordant observed bases -> discard fragment/site

Outputs:
    *_coverage_matrix.tsv.gz
    *_C2T_by_reads.tsv.gz / *_C2U_by_reads.tsv.gz
    *_stats.json

The JSON is intentionally machine-readable for downstream MultiQC aggregation.
"""

import argparse
import csv
import gzip
import json
import os
import subprocess
import sys
import time
import traceback
from pathlib import Path

import pysam


BASE_INDEX = {"A": 0, "C": 1, "G": 2, "T": 3, "N": 4}
VALID_BASES = set(BASE_INDEX)


# ----------------------------------------------------------------------
# Helpers
# ----------------------------------------------------------------------

def get_tag(rec, tag):
    if not tag:
        return None
    try:
        value = rec.get_tag(tag)
        return None if value is None else str(value)
    except (KeyError, ValueError):
        return None


def get_rna_strand(rec, library_type):
    """Biological transcript strand."""
    if library_type == "UNSTRANDED":
        return "-" if rec.is_reverse else "+"

    is_r2 = rec.is_paired and rec.is_read2

    if library_type == "REVERSE":
        if is_r2:
            return "-" if rec.is_reverse else "+"
        return "+" if rec.is_reverse else "-"

    # FORWARD
    if is_r2:
        return "+" if rec.is_reverse else "-"
    return "-" if rec.is_reverse else "+"


# asTair-style canonical paired-end source-strand semantics, independently
# validated against bwa-meth YD in the S20.2 audits:
#   99/147 -> YD=f -> source +
#   83/163 -> YD=r -> source -
ASTAIR_CANONICAL_FLAG_TO_SOURCE = {
    99: ("+", "f"),
    147: ("+", "f"),
    83: ("-", "r"),
    163: ("-", "r"),
}

def bismark_strand_identity(xr, xg):
    return {
        ("CT", "CT"): "OT",
        ("GA", "CT"): "CTOT",
        ("CT", "GA"): "OB",
        ("GA", "GA"): "CTOB",
    }.get((xr, xg), "UNRESOLVED")


def detect_dna_aligner(bam_path, region=None, max_records=5000):
    """
    Detect DNA aligner semantics from BAM tags.

    Priority:
      YD=f/r       -> BWAMETH
      XG=CT/GA     -> BISMARK
      otherwise    -> BWA_MEM2

    Ordinary BWA-MEM2 does not emit bisulfite/conversion tags.
    """
    with pysam.AlignmentFile(bam_path, "rb") as bam:
        iterator = bam.fetch(region=region) if region else bam.fetch(until_eof=True)
        seen = 0
        for rec in iterator:
            if rec.is_unmapped or rec.is_secondary or rec.is_supplementary:
                continue
            seen += 1

            yd = get_tag(rec, "YD")
            if yd in {"f", "r"}:
                return "BWAMETH"

            xg = get_tag(rec, "XG")
            if xg in {"CT", "GA"}:
                return "BISMARK"

            if seen >= max_records:
                break

    return "BWA_MEM2"


def get_dna_source(rec, dna_aligner):
    """
    Return (strand, source_code, metadata).

    source_code is kept as f/r internally for backward compatibility:
      f == source strand +
      r == source strand -

    BWAMETH:
      YD=f/r is authoritative.

    BWA_MEM2:
      Use validated asTair-style canonical PE flag semantics.
      Noncanonical flags are unresolved rather than guessed.

    BISMARK:
      XG determines original genome/source side and therefore gives the
      same source strand to both mates of one physical fragment.
      XR+XG identity is retained for QC only.
    """
    meta = {
        "YD": get_tag(rec, "YD"),
        "YC": get_tag(rec, "YC"),
        "XR": get_tag(rec, "XR"),
        "XG": get_tag(rec, "XG"),
        "BISMARK_ID": None,
        "SAM_FLAG": rec.flag,
    }

    if dna_aligner == "BWAMETH":
        yd = meta["YD"]
        if yd == "f":
            return "+", "f", meta
        if yd == "r":
            return "-", "r", meta
        return None, None, meta

    if dna_aligner == "BISMARK":
        xr = meta["XR"]
        xg = meta["XG"]
        meta["BISMARK_ID"] = bismark_strand_identity(xr, xg)

        # XG is deliberately used for source assignment. In paired-end
        # Bismark BAMs XR may differ between mates while XG remains the
        # same, e.g. XR=CT/XG=CT for R1 and XR=GA/XG=CT for R2.
        if xg == "CT":
            return "+", "f", meta
        if xg == "GA":
            return "-", "r", meta
        return None, None, meta

    if dna_aligner == "BWA_MEM2":
        resolved = ASTAIR_CANONICAL_FLAG_TO_SOURCE.get(rec.flag)
        if resolved is None:
            return None, None, meta
        strand, source_code = resolved
        return strand, source_code, meta

    raise ValueError(f"Unsupported DNA aligner: {dna_aligner}")

def is_target_callable(ref_base, strand):
    return (strand == "+" and ref_base == "C") or (
            strand == "-" and ref_base == "G"
    )


def classify_target(ref_base, obs_base, strand):
    if strand == "+" and ref_base == "C" and obs_base == "T":
        return "C2T"
    if strand == "-" and ref_base == "G" and obs_base == "A":
        return "G2A"
    return None


def add_spectrum(spectrum, strand, ref_base, obs_base):
    spectrum.setdefault(strand, {})
    spectrum[strand].setdefault(ref_base, {})
    spectrum[strand][ref_base][obs_base] = (
            spectrum[strand][ref_base].get(obs_base, 0) + 1
    )


def run_sort(input_path, output_path, keys, memory):
    cmd = ["sort", "-S", memory] + keys + [
        str(input_path), "-o", str(output_path)
    ]
    subprocess.run(cmd, check=True)


# ----------------------------------------------------------------------
# Arguments
# ----------------------------------------------------------------------

def parse_args():
    p = argparse.ArgumentParser(
        description="parseBAM v4.5.1: aligner-aware full coverage + fragment-aware C2U/C2T calling"
    )

    p.add_argument("--bam", required=True)
    p.add_argument("--genome", required=True)
    p.add_argument("--region", required=True)
    p.add_argument("--outdir", required=True)
    p.add_argument("--sample_name", required=True)

    p.add_argument("--chrs", nargs="+", default=["ALL"])
    p.add_argument("--single_cell", nargs=2, metavar=("CB_TAG", "UMI_TAG"))

    p.add_argument(
        "--library_type",
        choices=["FORWARD", "REVERSE", "UNSTRANDED", "DNA"],
        default="FORWARD",
    )
    p.add_argument("--seq_type", choices=["RNA", "DNA"], default="RNA")
    p.add_argument(
        "--dna_aligner",
        choices=["AUTO", "BWAMETH", "BWA_MEM2", "BISMARK"],
        default="AUTO",
        help="DNA strand semantics. AUTO detects YD -> BWAMETH, XG -> BISMARK, otherwise BWA_MEM2.",
    )
    p.add_argument("--edit_type", choices=["C2U", "C2T"], default="C2U")

    p.add_argument("--min_bq", type=int, default=0)
    p.add_argument("--min_mapq", type=int, default=0)
    p.add_argument(
        "--max_reads",
        type=int,
        default=int(os.environ.get("PYTHON_MAX_READS", 0)),
    )
    p.add_argument("--sort_memory", default="2G")

    # Production default: collapse PE overlaps.
    p.add_argument(
        "--no-collapse-overlapping-mates",
        action="store_true",
        help="Disable PE fragment/site collapse (diagnostic use only)",
    )

    # Production default: reject paired-end DNA fragments whose
    # observed R1 and R2 carry conflicting source-strand assignments.
    p.add_argument(
        "--no-dna-fragment-yd-validation",
        "--no-dna-fragment-source-validation",
        dest="no_dna_fragment_yd_validation",
        action="store_true",
        help=(
            "Disable fragment-level DNA source-strand consistency validation "
            "(diagnostic/backward-comparison use only)"
        ),
    )

    return p.parse_args()


# ----------------------------------------------------------------------
# Main
# ----------------------------------------------------------------------

def main():
    args = parse_args()

    seq_type = args.seq_type.upper()
    edit_type = "C2T" if seq_type == "DNA" else args.edit_type.upper()
    if seq_type == "DNA":
        args.library_type = "DNA"

    resolved_dna_aligner = None
    if seq_type == "DNA":
        resolved_dna_aligner = args.dna_aligner
        if resolved_dna_aligner == "AUTO":
            resolved_dna_aligner = detect_dna_aligner(
                args.bam, region=args.region
            )
        print(f"[*] DNA aligner semantics: {resolved_dna_aligner}")

    collapse = not args.no_collapse_overlapping_mates
    dna_fragment_yd_validation = (
            seq_type == "DNA" and not args.no_dna_fragment_yd_validation
    )
    chrom = args.region.split(":")[0]

    if "ALL" not in args.chrs and chrom not in args.chrs:
        print(f"[*] {chrom} not in --chrs; skipping {args.region}.")
        return

    outdir = Path(args.outdir)
    outdir.mkdir(parents=True, exist_ok=True)

    region_id = args.region.replace(":", "_").replace("-", "_")
    prefix = f"{args.sample_name}_{region_id}"

    coverage_path = outdir / f"{prefix}_coverage_matrix.tsv.gz"
    candidate_path = outdir / f"{prefix}_{edit_type}_by_reads.tsv.gz"
    stats_path = outdir / f"{prefix}_stats.json"

    pid = os.getpid()
    raw_path = outdir / f".{prefix}.{pid}.raw.tmp"
    frag_sorted_path = outdir / f".{prefix}.{pid}.frag.sorted.tmp"
    retained_path = outdir / f".{prefix}.{pid}.retained.tmp"
    cov_sorted_path = outdir / f".{prefix}.{pid}.cov.sorted.tmp"
    tmp_paths = [raw_path, frag_sorted_path, retained_path, cov_sorted_path]

    is_sc = bool(
        args.single_cell
        and args.single_cell[0].upper() not in {"NONE", "NA", "NULL"}
        and args.single_cell[1].upper() not in {"NONE", "NA", "NULL"}
    )
    cb_tag, umi_tag = args.single_cell if is_sc else (None, None)
    cb_fallbacks = ["CB", "CR", "CY", "XC"]
    umi_fallbacks = ["UB", "XM", "UR", "UY", "XU"]

    # ------------------------------------------------------------------
    # QC counters
    # ------------------------------------------------------------------

    qc = {
        "total_reads": 0,
        "passed_filter_reads": 0,
        "raw_base_observations": 0,
        "raw_target_callable_observations": 0,
        "retained_fragment_site_observations": 0,
        "retained_target_callable_observations": 0,
        "overlap_fragment_sites": 0,
        "concordant_overlaps": 0,
        "discordant_overlaps": 0,
        "candidate_events": 0,
        "C2T_events": 0,
        "G2A_events": 0,
    }

    dna_qc = {
        "aligner": resolved_dna_aligner,
        "source_plus_reads": 0,
        "source_minus_reads": 0,
        "missing_source_reads": 0,
        "invalid_source_reads": 0,

        # Backward-compatible bwa-meth fields. For BWAMETH these are
        # literal YD counts; for other aligners they remain zero.
        "YD_f_reads": 0,
        "YD_r_reads": 0,
        "missing_YD_reads": 0,
        "invalid_YD_reads": 0,
        "YC_CT_reads": 0,
        "YC_GA_reads": 0,
        "YC_other_reads": 0,
        "missing_YC_reads": 0,
        "BISMARK_XG_CT_reads": 0,
        "BISMARK_XG_GA_reads": 0,
        "BISMARK_XG_missing": 0,
        "BISMARK_XR_CT_reads": 0,
        "BISMARK_XR_GA_reads": 0,
        "BISMARK_XR_missing": 0,
        "BISMARK_OT_reads": 0,
        "BISMARK_OB_reads": 0,
        "BISMARK_CTOT_reads": 0,
        "BISMARK_CTOB_reads": 0,
        "BISMARK_unresolved_identity_reads": 0,

        "BWA_MEM2_flag_99_reads": 0,
        "BWA_MEM2_flag_147_reads": 0,
        "BWA_MEM2_flag_83_reads": 0,
        "BWA_MEM2_flag_163_reads": 0,
        "BWA_MEM2_noncanonical_flag_reads": 0,
        "fragment_YD": {
            "FF": 0,
            "RR": 0,
            "FR_conflict": 0,
            "RF_conflict": 0,
            "unresolved_conflict": 0,
            "single_mate_f": 0,
            "single_mate_r": 0,
            "SE_f": 0,
            "SE_r": 0,
            "conflict_fragments_discarded": 0,
            "conflict_base_observations_discarded": 0,
        },
        "raw": {
            "YD_f_C2T_consistent": 0,
            "YD_f_G2A_opposite": 0,
            "YD_r_C2T_opposite": 0,
            "YD_r_G2A_consistent": 0,
        },
        "collapsed": {
            "YD_f_C2T_consistent": 0,
            "YD_f_G2A_opposite": 0,
            "YD_r_C2T_opposite": 0,
            "YD_r_G2A_consistent": 0,
        },
    }

    spectrum = {"+": {}, "-": {}}
    start = time.time()

    def cleanup():
        for path in tmp_paths:
            try:
                path.unlink(missing_ok=True)
            except Exception:
                pass

    try:
        # ==============================================================
        # Reference
        # ==============================================================

        print(f"[*] Loading reference sequence for {chrom}...")
        with pysam.FastaFile(args.genome) as fasta:
            ref_seq = fasta.fetch(chrom).upper()
        ref_len = len(ref_seq)

        # ==============================================================
        # Step 1 — BAM -> raw observations
        # ==============================================================

        print(
            f"[*] [Step 1/4] Parsing BAM reads "
            f"(Mode={'Single-Cell' if is_sc else 'Bulk'}, "
            f"seq_type={seq_type}, edit_type={edit_type}, "
            f"collapse_overlapping_mates={collapse})..."
        )

        detected_cb, detected_umi = cb_tag, umi_tag
        warned_tags = False

        with pysam.AlignmentFile(args.bam, "rb") as bam, \
                open(raw_path, "w", buffering=1024 * 1024) as raw_out:

            for rec in bam.fetch(region=args.region):
                qc["total_reads"] += 1

                if (
                        rec.is_unmapped
                        or rec.is_secondary
                        or rec.is_supplementary
                        or rec.mapping_quality < args.min_mapq
                ):
                    continue

                if args.max_reads > 0 and qc["passed_filter_reads"] >= args.max_reads:
                    break

                # Cell barcode / UMI
                if is_sc:
                    cb = get_tag(rec, detected_cb)
                    umi = get_tag(rec, detected_umi)

                    if cb is None:
                        for tag in cb_fallbacks:
                            cb = get_tag(rec, tag)
                            if cb not in (None, "-", "NA"):
                                detected_cb = tag
                                break

                    if umi is None:
                        for tag in umi_fallbacks:
                            umi = get_tag(rec, tag)
                            if umi not in (None, "-", "NA"):
                                detected_umi = tag
                                break

                    if cb in (None, "-", "NA"):
                        if not warned_tags:
                            print(
                                "[WARNING] Missing requested CB tag; "
                                f"detected CB={detected_cb}, UMI={detected_umi}",
                                file=sys.stderr,
                            )
                            warned_tags = True
                        continue

                    if umi in (None, "-", "NA"):
                        umi = "NA"
                else:
                    cb, umi = "BULK", "NA"

                if not rec.query_sequence or not rec.cigartuples:
                    continue

                seq = rec.query_sequence.upper()
                qual = rec.query_qualities

                if seq_type == "DNA":
                    strand, yd, dna_meta = get_dna_source(
                        rec, resolved_dna_aligner
                    )

                    # Always define conversion metadata for the raw record.
                    # bwa-meth may provide YC; BWA-MEM2/Bismark normally do not.
                    yc = dna_meta.get("YC")

                    # Aligner-specific QC metadata.
                    if resolved_dna_aligner == "BWAMETH":
                        yc = dna_meta["YC"]
                        if yc is None:
                            dna_qc["missing_YC_reads"] += 1
                        elif yc == "CT":
                            dna_qc["YC_CT_reads"] += 1
                        elif yc == "GA":
                            dna_qc["YC_GA_reads"] += 1
                        else:
                            dna_qc["YC_other_reads"] += 1

                        literal_yd = dna_meta["YD"]
                        if literal_yd is None:
                            dna_qc["missing_YD_reads"] += 1
                        elif literal_yd not in {"f", "r"}:
                            dna_qc["invalid_YD_reads"] += 1

                    elif resolved_dna_aligner == "BISMARK":
                        xg = dna_meta["XG"]
                        xr = dna_meta["XR"]
                        bid = dna_meta["BISMARK_ID"]

                        if xg == "CT":
                            dna_qc["BISMARK_XG_CT_reads"] += 1
                        elif xg == "GA":
                            dna_qc["BISMARK_XG_GA_reads"] += 1
                        else:
                            dna_qc["BISMARK_XG_missing"] += 1

                        if xr == "CT":
                            dna_qc["BISMARK_XR_CT_reads"] += 1
                        elif xr == "GA":
                            dna_qc["BISMARK_XR_GA_reads"] += 1
                        else:
                            dna_qc["BISMARK_XR_missing"] += 1

                        key = {
                            "OT": "BISMARK_OT_reads",
                            "OB": "BISMARK_OB_reads",
                            "CTOT": "BISMARK_CTOT_reads",
                            "CTOB": "BISMARK_CTOB_reads",
                        }.get(bid, "BISMARK_unresolved_identity_reads")
                        dna_qc[key] += 1

                    elif resolved_dna_aligner == "BWA_MEM2":
                        flag_key = {
                            99: "BWA_MEM2_flag_99_reads",
                            147: "BWA_MEM2_flag_147_reads",
                            83: "BWA_MEM2_flag_83_reads",
                            163: "BWA_MEM2_flag_163_reads",
                        }.get(rec.flag, "BWA_MEM2_noncanonical_flag_reads")
                        dna_qc[flag_key] += 1

                    if yd is None:
                        if (
                                resolved_dna_aligner == "BWA_MEM2"
                                and rec.flag not in ASTAIR_CANONICAL_FLAG_TO_SOURCE
                        ):
                            # Source is not missing; the SAM flag is simply
                            # outside the validated asTair-compatible canonical set.
                            dna_qc["invalid_source_reads"] += 1
                        else:
                            dna_qc["missing_source_reads"] += 1
                        continue
                    if strand not in {"+", "-"}:
                        dna_qc["invalid_source_reads"] += 1
                        continue

                    if strand == "+":
                        dna_qc["source_plus_reads"] += 1
                    else:
                        dna_qc["source_minus_reads"] += 1

                    # Literal YD counters are only meaningful for BWAMETH.
                    if resolved_dna_aligner == "BWAMETH":
                        dna_qc["YD_f_reads" if yd == "f" else "YD_r_reads"] += 1
                else:
                    strand = get_rna_strand(rec, args.library_type)
                    yd = "NA"
                    yc = "NA"
                    dna_meta = {}

                qc["passed_filter_reads"] += 1

                fragment_id = rec.query_name
                mate = "R1" if rec.is_read1 else "R2" if rec.is_read2 else "SE"
                aln_strand = "-" if rec.is_reverse else "+"

                ref_pos = rec.reference_start
                query_pos = 0

                for op, length in rec.cigartuples:
                    if op in (0, 7, 8):  # M, =, X
                        for i in range(length):
                            qpos, rpos = query_pos + i, ref_pos + i

                            if rpos < 0 or rpos >= ref_len or qpos >= len(seq):
                                continue

                            bq = (
                                qual[qpos]
                                if qual is not None and qpos < len(qual)
                                else 99
                            )
                            if args.min_bq > 0 and bq < args.min_bq:
                                continue

                            # IMPORTANT: no complementation of reverse reads.
                            obs = seq[qpos]
                            if obs == "=":
                                obs = ref_seq[rpos]
                            if obs not in VALID_BASES:
                                obs = "N"

                            ref = ref_seq[rpos]
                            if ref not in VALID_BASES:
                                continue

                            pos = rpos + 1
                            qc["raw_base_observations"] += 1

                            if is_target_callable(ref, strand):
                                qc["raw_target_callable_observations"] += 1

                            if seq_type == "DNA":
                                raw = dna_qc["raw"]
                                if yd == "f" and ref == "C" and obs == "T":
                                    raw["YD_f_C2T_consistent"] += 1
                                elif yd == "f" and ref == "G" and obs == "A":
                                    raw["YD_f_G2A_opposite"] += 1
                                elif yd == "r" and ref == "C" and obs == "T":
                                    raw["YD_r_C2T_opposite"] += 1
                                elif yd == "r" and ref == "G" and obs == "A":
                                    raw["YD_r_G2A_consistent"] += 1

                            # fragment chrom pos strand cell obs ref BQ
                            # read UMI mate alnstrand YC YD
                            raw_out.write(
                                f"{fragment_id}\t{chrom}\t{pos}\t{strand}\t{cb}\t"
                                f"{obs}\t{ref}\t{bq}\t{rec.query_name}\t{umi}\t"
                                f"{mate}\t{aln_strand}\t{yc or 'NA'}\t{yd or 'NA'}\n"
                            )

                        ref_pos += length
                        query_pos += length

                    elif op in (1, 4):  # insertion, soft clip
                        query_pos += length
                    elif op in (2, 3):  # deletion, N
                        ref_pos += length
                    elif op in (5, 6):  # hard clip, pad
                        pass

        print(
            f"[*] Region {args.region}: Fetched = {qc['total_reads']:,}, "
            f"Passed filters = {qc['passed_filter_reads']:,}"
        )
        print(f"[*] Raw aligned base observations: {qc['raw_base_observations']:,}")
        print(
            "[*] Target-callable raw observations: "
            f"{qc['raw_target_callable_observations']:,}"
        )

        # ==============================================================
        # Step 2 — sort by fragment/site
        # ==============================================================

        print("[*] [Step 2/4] Sorting full fragment/site observations...")
        run_sort(
            raw_path,
            frag_sorted_path,
            ["-k1,1", "-k2,2", "-k3,3n", "-k4,4", "-k5,5"],
            args.sort_memory,
        )
        raw_path.unlink(missing_ok=True)

        # ==============================================================
        # Step 3 — DNA fragment-YD validation + PE overlap collapse
        #          + candidate output
        # ==============================================================

        print(
            "[*] [Step 3/4] Validating DNA fragment source strand (when enabled), "
            "collapsing fragment/site observations, and writing target candidates..."
        )

        with open(frag_sorted_path, "r", buffering=1024 * 1024) as fin, \
                open(retained_path, "w", buffering=1024 * 1024) as rout, \
                gzip.open(candidate_path, "wt", compresslevel=3) as cout:

            candidate_writer = csv.writer(
                cout, delimiter="\t", lineterminator="\n"
            )
            candidate_writer.writerow([
                "ReadID", "CB", "UMI", "chr", "position",
                "EventStrand", "RefBase", "ObservedBase", "BaseQuality",
            ])

            def retain(key, obs):
                _, cchrom, pos, strand, cell = key
                base, ref, bq, read_id, umi = (
                    obs["obs"], obs["ref"], obs["bq"], obs["read"], obs["umi"]
                )

                qc["retained_fragment_site_observations"] += 1
                if is_target_callable(ref, strand):
                    qc["retained_target_callable_observations"] += 1

                rout.write(f"{cchrom}\t{pos}\t{strand}\t{cell}\t{base}\n")
                add_spectrum(spectrum, strand, ref, base)

                if seq_type == "DNA":
                    collapsed = dna_qc["collapsed"]
                    if strand == "+" and ref == "C" and base == "T":
                        collapsed["YD_f_C2T_consistent"] += 1
                    elif strand == "+" and ref == "G" and base == "A":
                        collapsed["YD_f_G2A_opposite"] += 1
                    elif strand == "-" and ref == "C" and base == "T":
                        collapsed["YD_r_C2T_opposite"] += 1
                    elif strand == "-" and ref == "G" and base == "A":
                        collapsed["YD_r_G2A_consistent"] += 1

                event = classify_target(ref, base, strand)
                if event:
                    qc["candidate_events"] += 1
                    qc[f"{event}_events"] += 1
                    candidate_writer.writerow([
                        read_id, cell, umi, cchrom, pos,
                        strand, ref, base, bq,
                    ])

            def flush_site_group(key, group):
                if not key or not group:
                    return

                if not collapse:
                    for obs in group:
                        retain(key, obs)
                    return

                if len(group) == 1:
                    retain(key, group[0])
                    return

                qc["overlap_fragment_sites"] += 1
                bases = {x["obs"] for x in group}

                if len(bases) == 1:
                    qc["concordant_overlaps"] += 1
                    retain(key, group[0])
                else:
                    qc["discordant_overlaps"] += 1

            def parse_raw_line(line):
                p = line.rstrip("\n").split("\t")
                if len(p) < 14:
                    return None
                return {
                    "fragment": p[0],
                    "chrom": p[1],
                    "pos": int(p[2]),
                    "strand": p[3],
                    "cell": p[4],
                    "obs": p[5],
                    "ref": p[6],
                    "bq": int(p[7]),
                    "read": p[8],
                    "umi": p[9],
                    "mate": p[10],
                    "alnstrand": p[11],
                    "YC": p[12],
                    "YD": p[13],
                }

            def dna_fragment_status(fragment_rows):
                """
                Validate DNA source-strand code at physical-fragment level.

                Both mates observed:
                    FF/RR -> valid
                    FR/RF -> reject whole fragment

                Only one mate observed in this --region:
                    retain using that mate's valid YD. This is required for
                    region-boundary safety. Missing/invalid source-strand reads were
                    already excluded in Step 1.
                """
                mate_yd = {"R1": set(), "R2": set(), "SE": set()}
                for row in fragment_rows:
                    mate = row["mate"]
                    yd = row["YD"]
                    if mate in mate_yd and yd in {"f", "r"}:
                        mate_yd[mate].add(yd)

                r1 = mate_yd["R1"]
                r2 = mate_yd["R2"]
                se = mate_yd["SE"]

                if r1 and r2:
                    if len(r1) != 1 or len(r2) != 1:
                        return False, "unresolved_conflict"
                    y1 = next(iter(r1))
                    y2 = next(iter(r2))
                    if y1 == "f" and y2 == "f":
                        return True, "FF"
                    if y1 == "r" and y2 == "r":
                        return True, "RR"
                    if y1 == "f" and y2 == "r":
                        return False, "FR_conflict"
                    if y1 == "r" and y2 == "f":
                        return False, "RF_conflict"
                    return False, "unresolved_conflict"

                if r1 or r2:
                    observed = r1 if r1 else r2
                    if len(observed) != 1:
                        return False, "unresolved_conflict"
                    yd = next(iter(observed))
                    return True, f"single_mate_{yd}"

                if se:
                    if len(se) != 1:
                        return False, "unresolved_conflict"
                    yd = next(iter(se))
                    return True, f"SE_{yd}"

                return False, "unresolved_conflict"

            def process_fragment(fragment_rows):
                if not fragment_rows:
                    return

                if seq_type == "DNA":
                    valid, status = dna_fragment_status(fragment_rows)
                    dna_qc["fragment_YD"][status] += 1

                    if dna_fragment_yd_validation and not valid:
                        dna_qc["fragment_YD"][
                            "conflict_fragments_discarded"
                        ] += 1
                        dna_qc["fragment_YD"][
                            "conflict_base_observations_discarded"
                        ] += len(fragment_rows)
                        return

                # Rows are already sorted by fragment/chrom/pos/strand/cell.
                # After a fragment passes YD validation, collapse each
                # fragment/site/strand/cell group exactly as in v4.2.
                current_key = None
                site_group = []

                for row in fragment_rows:
                    key = (
                        row["fragment"], row["chrom"], row["pos"],
                        row["strand"], row["cell"]
                    )
                    obs = {
                        "obs": row["obs"],
                        "ref": row["ref"],
                        "bq": row["bq"],
                        "read": row["read"],
                        "umi": row["umi"],
                    }

                    if current_key is None:
                        current_key, site_group = key, [obs]
                    elif key == current_key:
                        site_group.append(obs)
                    else:
                        flush_site_group(current_key, site_group)
                        current_key, site_group = key, [obs]

                flush_site_group(current_key, site_group)

            current_fragment = None
            fragment_rows = []

            for line in fin:
                row = parse_raw_line(line)
                if row is None:
                    continue

                fragment = row["fragment"]
                if current_fragment is None:
                    current_fragment = fragment
                    fragment_rows = [row]
                elif fragment == current_fragment:
                    fragment_rows.append(row)
                else:
                    process_fragment(fragment_rows)
                    current_fragment = fragment
                    fragment_rows = [row]

            process_fragment(fragment_rows)

        frag_sorted_path.unlink(missing_ok=True)

        # ==============================================================
        # Step 4 — aggregate FULL coverage
        # ==============================================================

        print("[*] Sorting retained full-coverage observations...")
        run_sort(
            retained_path,
            cov_sorted_path,
            ["-k1,1", "-k2,2n", "-k3,3", "-k4,4"],
            args.sort_memory,
        )
        retained_path.unlink(missing_ok=True)

        print("[*] [Step 4/4] Aggregating FULL coverage matrix...")

        matrix_records = 0

        with open(cov_sorted_path, "r", buffering=1024 * 1024) as fin, \
                gzip.open(coverage_path, "wt", compresslevel=3) as fout:

            writer = csv.writer(fout, delimiter="\t", lineterminator="\n")

            # ORIGINAL downstream-compatible header.
            writer.writerow([
                "chr", "pos", "A", "C", "G", "T", "N",
                "coverage", "strand", "cell_id", "ref_base",
            ])

            current_key = None
            counts = [0, 0, 0, 0, 0]

            def flush_coverage(key, cnt):
                nonlocal matrix_records
                if key is None:
                    return

                cchrom, pos, strand, cell = key
                ref = ref_seq[pos - 1] if 0 < pos <= ref_len else "N"

                writer.writerow([
                    cchrom, pos, *cnt, sum(cnt), strand, cell, ref
                ])
                matrix_records += 1

            for line in fin:
                p = line.rstrip("\n").split("\t")
                if len(p) < 5:
                    continue

                key = (p[0], int(p[1]), p[2], p[3])
                base = p[4] if p[4] in BASE_INDEX else "N"

                if key != current_key:
                    flush_coverage(current_key, counts)
                    current_key = key
                    counts = [0, 0, 0, 0, 0]

                counts[BASE_INDEX[base]] += 1

            flush_coverage(current_key, counts)

        cov_sorted_path.unlink(missing_ok=True)

        # ==============================================================
        # Derived QC + MultiQC-ready JSON
        # ==============================================================

        elapsed = time.time() - start

        raw = qc["raw_base_observations"]
        retained = qc["retained_fragment_site_observations"]
        raw_callable = qc["raw_target_callable_observations"]
        retained_callable = qc["retained_target_callable_observations"]
        overlaps = qc["overlap_fragment_sites"]

        qc["overlap_concordance_percent"] = (
            100.0 * qc["concordant_overlaps"] / overlaps if overlaps else None
        )
        qc["full_observation_reduction_percent"] = (
            100.0 * (raw - retained) / raw if raw else 0.0
        )
        qc["callable_observation_reduction_percent"] = (
            100.0 * (raw_callable - retained_callable) / raw_callable
            if raw_callable else 0.0
        )
        qc["coverage_matrix_records"] = matrix_records

        # --------------------------------------------------------------
        # Stable QC schema.
        #
        # "multiqc" contains flat scalar values that are particularly
        # easy for the later MultiQC aggregator to collect across samples.
        #
        # Detailed nested structures remain available under other keys.
        # --------------------------------------------------------------

        result = {
            "schema": "parseBAM_qc_v1",
            "parser": {
                "name": "parseBAM",
                "version": "4.5.1",
            },
            "sample": {
                "sample_name": args.sample_name,
                "region": args.region,
                "analysis_mode": "Single-Cell" if is_sc else "Bulk",
                "seq_type": seq_type,
                "edit_type": edit_type,
                "library_type": args.library_type,
                "dna_aligner": resolved_dna_aligner,
                "CB_tag": detected_cb if is_sc else None,
                "UMI_tag": detected_umi if is_sc else None,
            },
            "settings": {
                "min_mapq": args.min_mapq,
                "min_bq": args.min_bq,
                "collapse_overlapping_mates": collapse,
                "dna_aligner": resolved_dna_aligner,
                "dna_fragment_source_validation": dna_fragment_yd_validation,
                "dna_fragment_yd_validation": dna_fragment_yd_validation,
                "dna_fragment_yd_boundary_policy": (
                    "retain_single_observed_mate" if seq_type == "DNA" else None
                ),
            },
            "reads": {
                "total": qc["total_reads"],
                "passed": qc["passed_filter_reads"],
            },
            "coverage": {
                "raw_observations": raw,
                "retained_fragment_observations": retained,
                "observation_reduction_percent":
                    qc["full_observation_reduction_percent"],
                "matrix_records": matrix_records,
            },
            "target_callable": {
                "raw_observations": raw_callable,
                "retained_fragment_observations": retained_callable,
                "observation_reduction_percent":
                    qc["callable_observation_reduction_percent"],
            },
            "overlap": {
                "fragment_sites": qc["overlap_fragment_sites"],
                "concordant": qc["concordant_overlaps"],
                "discordant": qc["discordant_overlaps"],
                "concordance_percent": qc["overlap_concordance_percent"],
            },
            "target_events": {
                "total": qc["candidate_events"],
                "C2T": qc["C2T_events"],
                "G2A": qc["G2A_events"],
            },
            "substitution_spectrum_fragment_collapsed": spectrum,
            "elapsed_seconds": elapsed,

            # Flat fields specifically intended for easy MultiQC import.
            "multiqc": {
                "total_reads": qc["total_reads"],
                "passed_reads": qc["passed_filter_reads"],
                "raw_observations": raw,
                "retained_observations": retained,
                "full_reduction_pct":
                    qc["full_observation_reduction_percent"],
                "raw_callable": raw_callable,
                "retained_callable": retained_callable,
                "callable_reduction_pct":
                    qc["callable_observation_reduction_percent"],
                "overlap_sites": qc["overlap_fragment_sites"],
                "overlap_concordant": qc["concordant_overlaps"],
                "overlap_discordant": qc["discordant_overlaps"],
                "overlap_concordance_pct":
                    qc["overlap_concordance_percent"],
                "target_events": qc["candidate_events"],
                "target_C2T": qc["C2T_events"],
                "target_G2A": qc["G2A_events"],
                "matrix_records": matrix_records,
                "DNA_source_plus_reads": dna_qc["source_plus_reads"] if seq_type == "DNA" else 0,
                "DNA_source_minus_reads": dna_qc["source_minus_reads"] if seq_type == "DNA" else 0,
                "DNA_source_missing": dna_qc["missing_source_reads"] if seq_type == "DNA" else 0,
                "DNA_source_invalid": dna_qc["invalid_source_reads"] if seq_type == "DNA" else 0,
            },
        }

        if seq_type == "DNA":
            # Generic production key.
            result["dna_strand_qc"] = dna_qc
            # Backward-compatible alias for older consumers.
            result["bwameth"] = dna_qc
            result["multiqc"].update({
                "YD_f_reads": dna_qc["YD_f_reads"],
                "YD_r_reads": dna_qc["YD_r_reads"],
                "YD_missing": dna_qc["missing_YD_reads"],
                "YD_invalid": dna_qc["invalid_YD_reads"],
                "YC_CT_reads": dna_qc["YC_CT_reads"],
                "YC_GA_reads": dna_qc["YC_GA_reads"],
                "YC_missing": dna_qc["missing_YC_reads"],
                "YD_frag_FF": dna_qc["fragment_YD"]["FF"],
                "YD_frag_RR": dna_qc["fragment_YD"]["RR"],
                "YD_frag_FR_conflict": dna_qc["fragment_YD"]["FR_conflict"],
                "YD_frag_RF_conflict": dna_qc["fragment_YD"]["RF_conflict"],
                "YD_frag_unresolved": dna_qc["fragment_YD"]["unresolved_conflict"],
                "YD_frag_single_mate_f": dna_qc["fragment_YD"]["single_mate_f"],
                "YD_frag_single_mate_r": dna_qc["fragment_YD"]["single_mate_r"],
                "YD_conflict_fragments_discarded":
                    dna_qc["fragment_YD"]["conflict_fragments_discarded"],
                "YD_conflict_observations_discarded":
                    dna_qc["fragment_YD"]["conflict_base_observations_discarded"],
                "raw_f_C2T": dna_qc["raw"]["YD_f_C2T_consistent"],
                "raw_f_G2A_opposite": dna_qc["raw"]["YD_f_G2A_opposite"],
                "raw_r_C2T_opposite": dna_qc["raw"]["YD_r_C2T_opposite"],
                "raw_r_G2A": dna_qc["raw"]["YD_r_G2A_consistent"],
                "collapsed_f_C2T":
                    dna_qc["collapsed"]["YD_f_C2T_consistent"],
                "collapsed_f_G2A_opposite":
                    dna_qc["collapsed"]["YD_f_G2A_opposite"],
                "collapsed_r_C2T_opposite":
                    dna_qc["collapsed"]["YD_r_C2T_opposite"],
                "collapsed_r_G2A":
                    dna_qc["collapsed"]["YD_r_G2A_consistent"],

                # Generic aliases for aligner-aware MultiQC.
                "DNA_raw_plus_C2T":
                    dna_qc["raw"]["YD_f_C2T_consistent"],
                "DNA_raw_plus_G2A_opposite":
                    dna_qc["raw"]["YD_f_G2A_opposite"],
                "DNA_raw_minus_C2T_opposite":
                    dna_qc["raw"]["YD_r_C2T_opposite"],
                "DNA_raw_minus_G2A":
                    dna_qc["raw"]["YD_r_G2A_consistent"],
                "DNA_collapsed_plus_C2T":
                    dna_qc["collapsed"]["YD_f_C2T_consistent"],
                "DNA_collapsed_plus_G2A_opposite":
                    dna_qc["collapsed"]["YD_f_G2A_opposite"],
                "DNA_collapsed_minus_C2T_opposite":
                    dna_qc["collapsed"]["YD_r_C2T_opposite"],
                "DNA_collapsed_minus_G2A":
                    dna_qc["collapsed"]["YD_r_G2A_consistent"],
                "BISMARK_XG_CT_reads": dna_qc["BISMARK_XG_CT_reads"],
                "BISMARK_XG_GA_reads": dna_qc["BISMARK_XG_GA_reads"],
                "BISMARK_XR_CT_reads": dna_qc["BISMARK_XR_CT_reads"],
                "BISMARK_XR_GA_reads": dna_qc["BISMARK_XR_GA_reads"],
                "BISMARK_OT_reads": dna_qc["BISMARK_OT_reads"],
                "BISMARK_OB_reads": dna_qc["BISMARK_OB_reads"],
                "BISMARK_CTOT_reads": dna_qc["BISMARK_CTOT_reads"],
                "BISMARK_CTOB_reads": dna_qc["BISMARK_CTOB_reads"],
                "BISMARK_unresolved_identity_reads":
                    dna_qc["BISMARK_unresolved_identity_reads"],
                "BWA_MEM2_flag_99_reads": dna_qc["BWA_MEM2_flag_99_reads"],
                "BWA_MEM2_flag_147_reads": dna_qc["BWA_MEM2_flag_147_reads"],
                "BWA_MEM2_flag_83_reads": dna_qc["BWA_MEM2_flag_83_reads"],
                "BWA_MEM2_flag_163_reads": dna_qc["BWA_MEM2_flag_163_reads"],
                "BWA_MEM2_noncanonical_flag_reads":
                    dna_qc["BWA_MEM2_noncanonical_flag_reads"],
            })

        with open(stats_path, "w") as fout:
            json.dump(result, fout, indent=2)

        # ==============================================================
        # Human-readable log
        # ==============================================================

        print("\n" + "=" * 80)
        print("FINAL SUMMARY — parseBAM v4.5.1")
        print("=" * 80)
        print(f"Fetched reads:                       {qc['total_reads']:,}")
        print(f"Passed reads:                        {qc['passed_filter_reads']:,}")

        print("\nFULL COVERAGE:")
        print(f"  Raw base observations:             {raw:,}")
        print(f"  Retained fragment-site obs.:       {retained:,}")
        print(
            f"  Full observation reduction:        "
            f"{qc['full_observation_reduction_percent']:.4f}%"
        )
        print(f"  Coverage matrix records:           {matrix_records:,}")

        print("\nTARGET-CALLABLE COVERAGE:")
        print(f"  Raw callable observations:         {raw_callable:,}")
        print(f"  Retained callable observations:    {retained_callable:,}")
        print(
            f"  Callable observation reduction:    "
            f"{qc['callable_observation_reduction_percent']:.4f}%"
        )

        print("\nOVERLAPPING MATES:")
        print(f"  Overlap fragment sites:            {qc['overlap_fragment_sites']:,}")
        print(f"  Concordant overlaps:               {qc['concordant_overlaps']:,}")
        print(f"  Discordant overlaps:               {qc['discordant_overlaps']:,}")
        if qc["overlap_concordance_percent"] is not None:
            print(
                f"  Overlap concordance:               "
                f"{qc['overlap_concordance_percent']:.4f}%"
            )

        print("\nTARGET EVENTS:")
        print(f"  Candidate events:                  {qc['candidate_events']:,}")
        print(f"  C2T events:                        {qc['C2T_events']:,}")
        print(f"  G2A events:                        {qc['G2A_events']:,}")

        if seq_type == "DNA":
            print(f"\nDNA SOURCE-STRAND QC ({resolved_dna_aligner}):")
            print(f"  Source + reads:                    {dna_qc['source_plus_reads']:,}")
            print(f"  Source - reads:                    {dna_qc['source_minus_reads']:,}")
            print(
                f"  Missing/invalid source:            "
                f"{dna_qc['missing_source_reads'] + dna_qc['invalid_source_reads']:,}"
            )
            if resolved_dna_aligner == "BWAMETH":
                print(f"  Literal YD=f reads:                {dna_qc['YD_f_reads']:,}")
                print(f"  Literal YD=r reads:                {dna_qc['YD_r_reads']:,}")
            elif resolved_dna_aligner == "BISMARK":
                print(f"  XG=CT reads:                       {dna_qc['BISMARK_XG_CT_reads']:,}")
                print(f"  XG=GA reads:                       {dna_qc['BISMARK_XG_GA_reads']:,}")
                print(f"  OT reads:                          {dna_qc['BISMARK_OT_reads']:,}")
                print(f"  OB reads:                          {dna_qc['BISMARK_OB_reads']:,}")
                print(f"  CTOT reads:                        {dna_qc['BISMARK_CTOT_reads']:,}")
                print(f"  CTOB reads:                        {dna_qc['BISMARK_CTOB_reads']:,}")
            elif resolved_dna_aligner == "BWA_MEM2":
                print(f"  FLAG 99 reads (+):                 {dna_qc['BWA_MEM2_flag_99_reads']:,}")
                print(f"  FLAG 147 reads (+):                {dna_qc['BWA_MEM2_flag_147_reads']:,}")
                print(f"  FLAG 83 reads (-):                 {dna_qc['BWA_MEM2_flag_83_reads']:,}")
                print(f"  FLAG 163 reads (-):                {dna_qc['BWA_MEM2_flag_163_reads']:,}")
                print(f"  Noncanonical flag reads:           {dna_qc['BWA_MEM2_noncanonical_flag_reads']:,}")

            fy = dna_qc["fragment_YD"]
            print("\nDNA FRAGMENT-LEVEL SOURCE QC:")
            print(f"  FF fragments:                      {fy['FF']:,}")
            print(f"  RR fragments:                      {fy['RR']:,}")
            print(f"  FR conflicts:                      {fy['FR_conflict']:,}")
            print(f"  RF conflicts:                      {fy['RF_conflict']:,}")
            print(f"  Unresolved conflicts:              {fy['unresolved_conflict']:,}")
            print(f"  Single-mate f (region-safe):       {fy['single_mate_f']:,}")
            print(f"  Single-mate r (region-safe):       {fy['single_mate_r']:,}")
            print(f"  Conflict fragments discarded:      {fy['conflict_fragments_discarded']:,}")
            print(f"  Conflict observations discarded:   {fy['conflict_base_observations_discarded']:,}")

            print("\nRAW DNA C2T/G2A QC:")
            for key, value in dna_qc["raw"].items():
                print(f"  {key:<34} {value:,}")

            print("\nFRAGMENT-COLLAPSED DNA C2T/G2A QC:")
            for key, value in dna_qc["collapsed"].items():
                print(f"  {key:<34} {value:,}")

        print("\nOUTPUTS:")
        print(f"  Coverage:    {coverage_path}")
        print(f"  Candidates:  {candidate_path}")
        print(f"  QC JSON:     {stats_path}")

        print("\nFULL MATRIX SEMANTICS:")
        if seq_type == "DNA":
            print(f"  DNA aligner semantics = {resolved_dna_aligner}")
            if resolved_dna_aligner == "BWAMETH":
                print("  strand + = bwa-meth YD=f")
                print("  strand - = bwa-meth YD=r")
            elif resolved_dna_aligner == "BISMARK":
                print("  strand + = Bismark XG=CT")
                print("  strand - = Bismark XG=GA")
                print("  XR+XG OT/OB/CTOT/CTOB retained for QC")
            else:
                print("  strand + = asTair-compatible canonical flags 99/147")
                print("  strand - = asTair-compatible canonical flags 83/163")
                print("  noncanonical BWA-MEM2 flags are unresolved and excluded")
            print("  PE DNA fragments with conflicting source-strand assignments are discarded")
            print("  Single observed mate in a region is retained (boundary-safe)")
        else:
            print("  strand +/- = biological RNA strand")
        print("  All high-quality ref/observed bases are retained.")

        print("\nTARGET MODIFICATION INVARIANT:")
        print("  strand + / ref C / obs T -> C2T")
        print("  strand - / ref G / obs A -> G2A")
        print(f"\n[✓] Success! {args.region} processed in {elapsed:.2f}s.")

    except Exception as exc:
        print(
            f"[ERROR] Critical failure processing {args.region}: {exc}",
            file=sys.stderr,
        )
        traceback.print_exc(file=sys.stderr)
        cleanup()
        sys.exit(1)


if __name__ == "__main__":
    main()
```
