## Supplementary material for "Enhanced Tet-assisted Pyridine Borane Sequencing enables quantitative 5-methylcytosine profiling in DNA and RNA": SI_RNA-TAPS_pipeline: parse_transcriptome_aligned_bam.py

```
#!/usr/bin/env python3
# Created by Serhiy Voychuk (svoychuk@hotmail.com), Dr. Pascal Giehr group, LMU, Munchen, 2026
"""Direct transcriptome: full A/C/G/T/N observations; PE overlap resolution; NO deduplication."""
import argparse,collections,csv,gzip,json,os,subprocess,tempfile
from pathlib import Path
import pysam
p=argparse.ArgumentParser()
for x in ('bam','fasta','sample','outdir','library-type'):p.add_argument('--'+x,required=True)
p.add_argument('--min-bq',type=int,default=5);p.add_argument('--threads',type=int,default=4)
a=p.parse_args();out=Path(a.outdir);out.mkdir(parents=True,exist_ok=True)
assert a.library_type in ('REVERSE','FORWARD','UNSTRANDED')
counts=collections.Counter();B='ACGTN';env={**os.environ,'LC_ALL':'C'}
with tempfile.TemporaryDirectory(prefix='tx_parse_',dir=out) as d,pysam.FastaFile(a.fasta) as fa:
  temp=Path(d);events={k:open(temp/f'{k}.events','w') for k in ('NH1','NHgt1')};cache={}
  def ref(ch):
    if ch not in cache:
      if len(cache)>400:cache.clear()
      cache[ch]=fa.fetch(ch).upper()
    return cache[ch]
  def ok(r):
    if a.library_type=='UNSTRANDED':return True
    expected=(not r.is_read2) if a.library_type=='REVERSE' else r.is_read2
    return r.is_reverse==expected
  def handle(group):
    counts['qnames']+=1
    rs=[r for r in group if not(r.is_unmapped or r.is_secondary or r.is_supplementary)]
    if not rs:return
    mates=['R1' if r.is_read1 else 'R2' if r.is_read2 else 'SE' for r in rs]
    if len(rs)>2 or len(set(mates))<len(mates):counts['ambiguous_fragment']+=1;return
    nh=[int(r.get_tag('NH')) for r in rs if r.has_tag('NH')]
    if len(nh)!=len(rs) or len(set(nh))!=1 or nh[0]<1:counts['conflicting_or_missing_NH']+=1;return
    if not all(ok(r) for r in rs):counts['strand_discordant_fragment']+=1;return
    cls='NH1' if nh[0]==1 else 'NHgt1';obs=collections.defaultdict(list)
    for r in rs:
      try:seq=ref(r.reference_name)
      except (KeyError,ValueError):counts['missing_reference']+=1;continue
      qb=r.query_sequence or '';qual=r.query_qualities
      for q,idx in r.get_aligned_pairs(matches_only=True):
        if q is None or idx is None or not(0<=idx<len(seq)) or q>=len(qb):continue
        if qual is not None and qual[q]<a.min_bq:continue
        v=qb[q].upper();v=v if v in B else 'N'
        obs[(r.reference_name,idx+1,seq[idx])].append(v)
    for (ch,pos,rb),vals in obs.items():
      if len(set(vals))!=1:counts['discordant_overlap_site']+=1;continue
      events[cls].write(f'{ch}\t{pos}\t{rb}\t{vals[0]}\n');counts[cls+'_bases']+=1
  cmd=['samtools','collate','-u','-O','-@',str(a.threads),a.bam,str(temp/'collate')]
  proc=subprocess.Popen(cmd,stdout=subprocess.PIPE,stderr=subprocess.PIPE)
  with pysam.AlignmentFile(proc.stdout,'rb',check_sq=False) as inp:
    old=None;grp=[]
    for r in inp.fetch(until_eof=True):
      if old is not None and r.query_name!=old:handle(grp);grp=[]
      grp.append(r);old=r.query_name
    if grp:handle(grp)
  proc.stdout.close();err=proc.stderr.read().decode(errors='replace');rc=proc.wait()
  if rc:raise RuntimeError('samtools collate failed: '+err)
  for f in events.values():f.close()
  for cls in ('NH1','NHgt1'):
    src=temp/f'{cls}.events';sortedp=temp/f'{cls}.sorted'
    subprocess.run(['sort','-T',d,'-S','2G','--parallel',str(a.threads),'-t','\t','-k1,1','-k2,2n','-k3,3',str(src),'-o',str(sortedp)],env=env,check=True)
    target=out/f'{a.sample}_{cls}_bulk_matrix.tsv.gz'
    with open(sortedp) as inp,gzip.open(target,'wt',compresslevel=3) as dst:
      w=csv.writer(dst,delimiter='\t',lineterminator='\n');w.writerow(['chr','pos','A','C','G','T','N','coverage','strand','cell_id','ref_base'])
      prev=None;cc=collections.Counter()
      def flush():
        if prev is None:return
        ch,pos,rb=prev; nums=[cc[k] for k in B];w.writerow([ch,pos,*nums,sum(nums),'+','BULK',rb]);counts[cls+'_sites']+=1
      for ln in inp:
        ch,pos,rb,b=ln.rstrip('\n').split('\t');key=(ch,pos,rb)
        if key!=prev:flush();prev=key;cc=collections.Counter()
        cc[b]+=1
      flush()
(out/f'{a.sample}.parse_qc.json').write_text(json.dumps({'source':a.bam,'library_type':a.library_type,'no_dedup':True,'statistics':dict(counts)},indent=2))
```
