## Supplementary material for "Enhanced Tet-assisted Pyridine Borane Sequencing enables quantitative 5-methylcytosine profiling in DNA and RNA": SI_RNA-TAPS_pipeline: run_genome_parser.sh

```
#!/bin/bash
# Created by Serhiy Voychuk (svoychuk@hotmail.com), Dr. Pascal Giehr group, LMU, Munchen, 2026
#SBATCH --job-name=parse_bam
#SBATCH --mem=32G
#SBATCH --cpus-per-task=12

if [[ "${1:-}" == --help || "${1:-}" == -h ]];then
  cat <<'WORKER_HELP'
ModTrace — genome DNA/RNA parser
=======================================

USAGE
  bash parseBAM/run_genome_parser.sh SEQ_TYPE EDIT_TYPE \
    BAM REFGEN GTF SNP_BED OUT_DIR SAMPLE CELL PLATFORM SCRIPTS_DIR \
    [MIN_BQ] [MIN_MAPQ] [CB_TAG] [UMI_TAG] [REPORT_TITLE] [CHROMOSOMES ...]

INPUTS (positional)
  SEQ_TYPE            RNA or DNA
  EDIT_TYPE           Conversion type used by the existing parser
  BAM                 Input aligned/filtered BAM
  REFGEN              Reference FASTA
  GTF                 Annotation file
  SNP_BED             SNP BED, or configured sentinel value
  OUT_DIR             Output directory
  SAMPLE              Sample identifier
  CELL / PLATFORM     Metadata
  SCRIPTS_DIR         Directory containing dependent genome parser scripts
  MIN_BQ / MIN_MAPQ   Optional quality thresholds
  CHROMOSOMES         Required sequence identifiers (one or more)

OUTPUT
  Conversion/coverage matrix files and sample reports in OUT_DIR.

ENVIRONMENT
  Runs in the caller's prepared environment; no embedded conda activation.
  See environment/check_environment.sh --profile core.

EXAMPLE
  bash parseBAM/run_genome_parser.sh --help
WORKER_HELP
  exit 0
fi
set -eo pipefail
export LC_ALL=C

# ============================================================
# ENVIRONMENT
# ============================================================


# Prevent each parallel Python process
# from creating its own BLAS/OpenMP thread pool.
export OPENBLAS_NUM_THREADS=1
export MKL_NUM_THREADS=1
export OMP_NUM_THREADS=1
export NUMEXPR_NUM_THREADS=1


# ============================================================
# INPUT ARGUMENTS
# ============================================================

SEQ_TYPE="$1"
EDIT_TYPE="$2"
BAM="$3"
REFGEN="$4"
GTF="$5"
SNP_BED="$6"
OUT_DIR="$7"
SAMPLE="$8"
CELL="$9"
PLATFORM="${10}"
SCRIPTS_DIR="${11}"

MIN_BQ="${12:-5}"
MIN_MAPQ="${13:-20}"

CB_TAG="${14:-}"
UMI_TAG="${15:-}"

REPORT_TITLE="${16:-${EDIT_TYPE} Analysis}"

shift 16
CHROMOSOMES=("$@")


# ============================================================
# BASIC INPUT VALIDATION
# ============================================================

if [ -z "$BAM" ] || \
   [ -z "$REFGEN" ] || \
   [ -z "$OUT_DIR" ] || \
   [ -z "$SAMPLE" ] || \
   [ ${#CHROMOSOMES[@]} -eq 0 ]; then

    echo "[X] ERROR: Missing required arguments!"
    exit 1
fi


if [ ! -f "$BAM" ]; then
    echo "[X] ERROR: BAM not found:"
    echo "    $BAM"
    exit 1
fi


if [ ! -f "$REFGEN" ]; then
    echo "[X] ERROR: Reference FASTA not found:"
    echo "    $REFGEN"
    exit 1
fi


if [ ! -d "$SCRIPTS_DIR" ]; then
    echo "[X] ERROR: Scripts directory not found:"
    echo "    $SCRIPTS_DIR"
    exit 1
fi


PARSER="$SCRIPTS_DIR/parse_genome_aligned_bam.py"
SC_MULTIQC="$SCRIPTS_DIR/utils/multiqc_report_singlecell.py"
BULK_MULTIQC="$SCRIPTS_DIR/utils/multiqc_report_bulk.py"
AUTODETECT="$SCRIPTS_DIR/utils/detect_library.py"


if [ ! -f "$PARSER" ]; then
    echo "[X] ERROR: Parser not found:"
    echo "    $PARSER"
    exit 1
fi


# ============================================================
# NORMALIZE PARAMETERS
# ============================================================

SEQ_TYPE=$(echo "$SEQ_TYPE" | tr '[:lower:]' '[:upper:]')
EDIT_TYPE=$(echo "$EDIT_TYPE" | tr '[:lower:]' '[:upper:]')

DNA_ALIGNER="${DNA_ALIGNER:-AUTO}"
DNA_ALIGNER=$(echo "$DNA_ALIGNER" | tr '[:lower:]' '[:upper:]')
if [[ "$DNA_ALIGNER" == "BWA-MEM2" ]]; then
    DNA_ALIGNER="BWA_MEM2"
elif [[ "$DNA_ALIGNER" == "BWA-METH" ]]; then
    DNA_ALIGNER="BWAMETH"
fi


if [[ "$SEQ_TYPE" == "DNA" ]]; then
    EDIT_TYPE="C2T"
fi


if [[ "$SEQ_TYPE" != "DNA" && "$SEQ_TYPE" != "RNA" ]]; then
    echo "[X] ERROR: SEQ_TYPE must be DNA or RNA."
    exit 1
fi


if [[ "$EDIT_TYPE" != "C2T" && "$EDIT_TYPE" != "C2U" ]]; then
    echo "[X] ERROR: EDIT_TYPE must be C2T or C2U."
    exit 1
fi


if [ "$SNP_BED" = "NONE" ]; then
    SNP_BED=""
fi


# ============================================================
# DETECT SINGLE-CELL / BULK
# ============================================================

IS_SINGLE_CELL=false
SC_CLI_ARGS=()


if [ -n "$CB_TAG" ] && \
   [ "$CB_TAG" != "NONE" ] && \
   [ -n "$UMI_TAG" ] && \
   [ "$UMI_TAG" != "NONE" ]; then

    IS_SINGLE_CELL=true

    SC_CLI_ARGS=(
        "--single_cell"
        "$CB_TAG"
        "$UMI_TAG"
    )
fi


# ============================================================
# OUTPUT DIRECTORIES
# ============================================================

mkdir -p "$OUT_DIR"
mkdir -p "${LOG_DIR:?LOG_DIR required}"


REPORT="$OUT_DIR/REPORT_${SAMPLE}.txt"

TMP_CHUNKS_DIR="$OUT_DIR/tmp_chunks_${SAMPLE}"

# Clean leftovers from previous failed/incomplete run.
rm -rf "$TMP_CHUNKS_DIR"
mkdir -p "$TMP_CHUNKS_DIR"


START_TIME=$(date +%s)


# ============================================================
# RUN REPORT
# ============================================================

{
    echo "=================================================="
    echo "${EDIT_TYPE} PIPELINE RUN REPORT: $SAMPLE"
    echo "=================================================="
    echo
    echo "Date: $(date)"
    echo
    echo "SEQ_TYPE:       $SEQ_TYPE"
    echo "EDIT_TYPE:      $EDIT_TYPE"
    echo "Platform:       $PLATFORM"
    echo "Cell/Group:     $CELL"
    echo "Sample:         $SAMPLE"
    echo
    echo "MIN_BQ:         $MIN_BQ"
    echo "MIN_MAPQ:       $MIN_MAPQ"
    echo "DNA_ALIGNER:    $DNA_ALIGNER"
    echo
    echo "Chromosomes:    ${CHROMOSOMES[*]}"

    if [ "$IS_SINGLE_CELL" = true ]; then
        echo "Mode:           Single-Cell"
        echo "CB tag:         $CB_TAG"
        echo "UMI tag:        $UMI_TAG"
    else
        echo "Mode:           Bulk"
    fi

    echo
    echo "=================================================="

} > "$REPORT"


# ============================================================
# BAM INDEX
# ============================================================

if [ ! -f "${BAM}.bai" ] && \
   [ ! -f "${BAM%.bam}.bai" ]; then

    echo "[!] BAM index missing. Indexing $BAM..." \
        | tee -a "$REPORT"

    samtools index \
        -@ "${SLURM_CPUS_PER_TASK:-12}" \
        "$BAM"
fi


# ============================================================
# LIBRARY TYPE
# ============================================================

echo "[*] Determining library type..." \
    | tee -a "$REPORT"


if [[ "$SEQ_TYPE" == "DNA" ]]; then

    LIB_TYPE="DNA"

else

    if [ ! -f "$GTF" ]; then
        echo "[X] ERROR: RNA analysis requires GTF:" \
            | tee -a "$REPORT"
        echo "    $GTF" \
            | tee -a "$REPORT"
        exit 1
    fi

    if [ ! -f "$AUTODETECT" ]; then
        echo "[X] ERROR: Library autodetection script not found:" \
            | tee -a "$REPORT"
        echo "    $AUTODETECT" \
            | tee -a "$REPORT"
        exit 1
    fi

    if [[ -n "${LIBRARY_TYPE:-}" && "${LIBRARY_TYPE^^}" != "AUTO" ]]; then
        LIB_TYPE="${LIBRARY_TYPE^^}"
        echo "[INFO] Library type set by master: $LIB_TYPE" | tee -a "$REPORT"
    else
        LIB_TYPE=$(
            python "$AUTODETECT" --bam "$BAM" --gtf "$GTF" --reference RefGenome --out "$OUT_DIR/${SAMPLE}.library_detection.json"
        )
        case "$LIB_TYPE" in
            FORWARD|REVERSE|UNSTRANDED) ;;
            *) echo "ERROR: Library orientation is inconclusive; set LIBRARY_TYPE explicitly." >&2; exit 3;;
        esac
    fi
fi


echo "[*] library_type: $LIB_TYPE" \
    | tee -a "$REPORT"


# ============================================================
# STEP 1
# PARSE BAM IN PARALLEL ACROSS CHROMOSOMES
# ============================================================

echo | tee -a "$REPORT"

echo "[*] Step 1: Processing BAM in parallel across chromosomes..." \
    | tee -a "$REPORT"


MAX_JOBS="${SLURM_CPUS_PER_TASK:-12}"

PIDS=()


for CHROM in "${CHROMOSOMES[@]}"; do

    echo "[*] Starting chromosome: $CHROM" \
        | tee -a "$REPORT"

    python "$PARSER" \
        --bam "$BAM" \
        --genome "$REFGEN" \
        --region "$CHROM" \
        --outdir "$TMP_CHUNKS_DIR" \
        --sample_name "$SAMPLE" \
        --chrs "${CHROMOSOMES[@]}" \
        --library_type "$LIB_TYPE" \
        --seq_type "$SEQ_TYPE" \
        --edit_type "$EDIT_TYPE" \
        --dna_aligner "$DNA_ALIGNER" \
        "${SC_CLI_ARGS[@]}" \
        --min_bq "$MIN_BQ" \
        --min_mapq "$MIN_MAPQ" \
        > "$TMP_CHUNKS_DIR/${CHROM}.log" 2>&1 &

    PIDS+=($!)


    # Do not start more parser processes than allocated CPUs.
    while [ "$(jobs -r -p | wc -l)" -ge "$MAX_JOBS" ]; do
        sleep 1
    done

done


# ============================================================
# WAIT FOR ALL CHROMOSOME PARSERS
# ============================================================

echo "[*] All chromosome parsers submitted." \
    | tee -a "$REPORT"

echo "[*] Waiting for all chromosome parser jobs to finish..." \
    | tee -a "$REPORT"


FAIL=0


for PID in "${PIDS[@]}"; do

    wait "$PID" || FAIL=1

done


if [ "$FAIL" -ne 0 ]; then

    echo "[X] ERROR: Processing failed on one or more chromosomes!" \
        | tee -a "$REPORT"

    echo "[X] Check chromosome logs in:" \
        | tee -a "$REPORT"

    echo "    $TMP_CHUNKS_DIR" \
        | tee -a "$REPORT"

    exit 1
fi


echo "[✓] All chromosome parsers finished successfully." \
    | tee -a "$REPORT"


# ============================================================
# MERGE CHROMOSOME RESULTS
#
# IMPORTANT:
#
# There is deliberately NO separate validation phase here.
#
# Rules:
#
#   parser exit != 0
#       -> ERROR
#
#   expected chunk file absent
#       -> ERROR
#
#   chunk contains header only / zero observations
#       -> NORMAL
#
# This allows chromosomes/contigs such as mC_RNA to contain
# zero reads without failing the pipeline.
# ============================================================

echo | tee -a "$REPORT"

echo "[*] Merging chromosome results..." \
    | tee -a "$REPORT"


FINAL_SC_MATRIX="$OUT_DIR/${SAMPLE}_sc_coverage_bullseye.tsv.gz"

FINAL_BULK_MATRIX="$OUT_DIR/${SAMPLE}_bulk_matrix.tsv.gz"

FINAL_EDITED_READS="$OUT_DIR/${SAMPLE}_${EDIT_TYPE}_by_reads.tsv.gz"


# ============================================================
# 1. MERGE TARGET CANDIDATE EVENTS
# ============================================================

echo "[*] Merging target candidate events..." \
    | tee -a "$REPORT"


CAND_HEADER=$'ReadID\tCB\tUMI\tchr\tposition\tEventStrand\tRefBase\tObservedBase\tBaseQuality'


{
    # Always create one valid final header.
    printf '%s\n' "$CAND_HEADER"

    for CHROM in "${CHROMOSOMES[@]}"; do

        CHUNK_CAND="$TMP_CHUNKS_DIR/${SAMPLE}_${CHROM}_${EDIT_TYPE}_by_reads.tsv.gz"


        # Missing file = real error.
        if [ ! -f "$CHUNK_CAND" ]; then

            echo "[X] ERROR: Missing candidate chunk:" >&2
            echo "    $CHUNK_CAND" >&2

            exit 1
        fi


        # IMPORTANT:
        #
        # If the chromosome has zero candidate events,
        # parser writes only the header.
        #
        # sed '1d' then outputs zero lines.
        # This is NORMAL and must not fail the pipeline.

        gzip -cd "$CHUNK_CAND" | sed '1d'

    done

} | gzip -3 > "$FINAL_EDITED_READS"


echo "[✓] Target candidate files merged." \
    | tee -a "$REPORT"


# ============================================================
# 2. MERGE FULL COVERAGE MATRICES
#
# parseBAM v4.2 chromosome coverage format:
#
# chr
# pos
# A
# C
# G
# T
# N
# coverage
# strand
# cell_id
# ref_base
#
# Every chromosome chunk contains its own header.
#
# A chromosome with zero observations therefore contains
# ONLY the header. This is a valid parser output.
# ============================================================

echo "[*] Merging FULL coverage matrices..." \
    | tee -a "$REPORT"


COV_HEADER=$'chr\tpos\tA\tC\tG\tT\tN\tcoverage\tstrand\tcell_id\tref_base'


if [ "$IS_SINGLE_CELL" = true ]; then

    FINAL_MATRIX="$FINAL_SC_MATRIX"

else

    FINAL_MATRIX="$FINAL_BULK_MATRIX"

fi


{
    # Exactly one header in the final matrix.
    printf '%s\n' "$COV_HEADER"

    for CHROM in "${CHROMOSOMES[@]}"; do

        CHUNK_COV="$TMP_CHUNKS_DIR/${SAMPLE}_${CHROM}_coverage_matrix.tsv.gz"


        # Missing file = real error.
        if [ ! -f "$CHUNK_COV" ]; then

            echo "[X] ERROR: Missing coverage chunk:" >&2
            echo "    $CHUNK_COV" >&2

            exit 1
        fi


        # Header-only chunks are explicitly allowed.
        #
        # Normal chromosome:
        #
        #   header
        #   record1
        #   record2
        #
        # -> records are appended.
        #
        # Empty chromosome:
        #
        #   header
        #
        # -> zero records are appended.

        gzip -cd "$CHUNK_COV" | sed '1d'

    done

} | gzip -3 > "$FINAL_MATRIX"


echo "[✓] FULL coverage matrices merged." \
    | tee -a "$REPORT"


# ============================================================
# SAMPLE-LEVEL PARSER SANITY GUARD
# ============================================================
# A genomic BAM with parser-passed reads must not silently produce a
# header-only FULL matrix. This catches strand-semantics/configuration
# failures before the pipeline reports SUCCESS.
read -r PARSER_FETCHED PARSER_PASSED <<< "$(
python - "$TMP_CHUNKS_DIR" <<'PY'
import glob, json, sys
root = sys.argv[1]
fetched = 0
passed = 0
for fn in glob.glob(root + "/*_stats.json"):
    try:
        with open(fn) as fh:
            d = json.load(fh)
    except Exception:
        continue
    mq = d.get("multiqc", {})
    if mq:
        fetched += int(mq.get("total_reads", 0) or 0)
        passed += int(mq.get("passed_reads", 0) or 0)
    else:
        fetched += int(d.get("total_reads", 0) or 0)
        passed += int(d.get("passed_filter_reads", 0) or 0)
print(fetched, passed)
PY
)"

MATRIX_HAS_DATA="$(
python - "$FINAL_MATRIX" <<'PY'
import gzip, sys
with gzip.open(sys.argv[1], "rt") as fh:
    fh.readline()  # header
    print(1 if fh.readline() else 0)
PY
)"

echo "[*] Parser sanity: fetched=$PARSER_FETCHED passed=$PARSER_PASSED matrix_has_data=$MATRIX_HAS_DATA" \
    | tee -a "$REPORT"

if [[ "$PARSER_FETCHED" -gt 0 && "$PARSER_PASSED" -eq 0 ]]; then
    echo "[X] ERROR: BAM contained reads, but parser passed zero reads." \
        | tee -a "$REPORT"
    echo "[X] Check DNA_ALIGNER/source-strand semantics and chromosome logs." \
        | tee -a "$REPORT"
    exit 1
fi

if [[ "$PARSER_PASSED" -gt 0 && "$MATRIX_HAS_DATA" -eq 0 ]]; then
    echo "[X] ERROR: Parser passed reads, but merged FULL matrix is header-only." \
        | tee -a "$REPORT"
    exit 1
fi


# ============================================================
# STEP 2
# TARGET CANDIDATE SITES + OPTIONAL SNP FILTER
# ============================================================

echo | tee -a "$REPORT"

echo "[*] Step 2: Processing target candidate sites..." \
    | tee -a "$REPORT"


GENOME_SIZES="$OUT_DIR/genome.sizes"


if [ ! -f "${REFGEN}.fai" ]; then

    echo "[*] FASTA index missing. Creating..." \
        | tee -a "$REPORT"

    samtools faidx "$REFGEN"

fi


cut -f1,2 "${REFGEN}.fai" > "$GENOME_SIZES"


TMP_BED_UNSORTED="$OUT_DIR/${SAMPLE}_candidates_unsorted.bed"

TMP_BED_SORTED="$OUT_DIR/${SAMPLE}_candidates_sorted.bed"

EDITS_NOSNP_BED="$OUT_DIR/${SAMPLE}_${EDIT_TYPE}_sites_SNP_Filtered.bed"


# ============================================================
# CREATE UNIQUE TARGET-SITE BED
#
# This works even if FINAL_EDITED_READS contains only a header.
# In that case TMP_BED_UNSORTED is simply empty.
# ============================================================

gzip -cd "$FINAL_EDITED_READS" | \
awk -v et="$EDIT_TYPE" '

    NR > 1 {

        OFS = "\t"

        print \
            $4, \
            $5 - 1, \
            $5, \
            et, \
            ".", \
            $6
    }

' | \
sort -u \
> "$TMP_BED_UNSORTED"


if [ ! -s "$TMP_BED_UNSORTED" ]; then

    echo "[!] No ${EDIT_TYPE} target candidates found." \
        | tee -a "$REPORT"

    echo "[!] This is allowed; pipeline will continue." \
        | tee -a "$REPORT"

else

    N_CANDIDATE_SITES=$(wc -l < "$TMP_BED_UNSORTED")

    echo "[*] Unique target candidate sites before SNP filtering: $N_CANDIDATE_SITES" \
        | tee -a "$REPORT"

fi


# ============================================================
# OPTIONAL SNP FILTER
# ============================================================

if [ -n "$SNP_BED" ] && \
   [ -f "$SNP_BED" ] && \
   [ -s "$SNP_BED" ]; then


    if [ ! -s "$TMP_BED_UNSORTED" ]; then

        echo "[!] Candidate BED is empty. SNP filtering skipped." \
            | tee -a "$REPORT"

        # Create valid empty output.
        : > "$EDITS_NOSNP_BED"


    else

        bedtools sort \
            -i "$TMP_BED_UNSORTED" \
            -faidx "$GENOME_SIZES" \
            > "$TMP_BED_SORTED"


        bedtools intersect \
            -sorted \
            -g "$GENOME_SIZES" \
            -v \
            -a "$TMP_BED_SORTED" \
            -b "$SNP_BED" \
            > "$EDITS_NOSNP_BED"


        echo "[✓] SNP filtering applied using:" \
            | tee -a "$REPORT"

        echo "    $SNP_BED" \
            | tee -a "$REPORT"

    fi


    BED_NOSNP_FLAG="$EDITS_NOSNP_BED"


else

    echo "[!] SNP BED missing or NONE. SNP filtering disabled." \
        | tee -a "$REPORT"

    rm -f "$EDITS_NOSNP_BED"

    BED_NOSNP_FLAG="NONE"

fi


rm -f \
    "$TMP_BED_UNSORTED" \
    "$TMP_BED_SORTED" \
    "$GENOME_SIZES"


if [ -f "$EDITS_NOSNP_BED" ]; then

    TOTAL_CANDIDATES=$(wc -l < "$EDITS_NOSNP_BED")

else

    TOTAL_CANDIDATES=0

fi


echo "[*] SNP-filtered target sites: $TOTAL_CANDIDATES" \
    | tee -a "$REPORT"


# ============================================================
# STEP 3
# SINGLE-CELL -> BULK AGGREGATION
# ============================================================

if [ "$IS_SINGLE_CELL" = true ]; then

    echo | tee -a "$REPORT"

    echo "[*] Step 3: Aggregating Bulk matrix from Single-Cell matrix..." \
        | tee -a "$REPORT"


    REF_CONFLICTS_LOG="$OUT_DIR/${SAMPLE}_ref_base_conflicts.txt"


    echo -e "chr\tpos\tstrand\tconflicting_refs" \
        > "$REF_CONFLICTS_LOG"


    # --------------------------------------------------------
    # SC FULL matrix:
    #
    # chr pos A C G T N coverage strand cell_id ref_base
    #
    # Aggregate over cell_id using:
    #
    #     chr + pos + strand
    #
    # ref_base must remain consistent for the same genomic
    # position.
    #
    # If SC matrix contains only a header, awk receives zero
    # records and still emits a valid Bulk header.
    # --------------------------------------------------------

    gzip -cd "$FINAL_SC_MATRIX" | \
    sed '1d' | \
    sort \
        --parallel="${SLURM_CPUS_PER_TASK:-12}" \
        -S 8G \
        -T "$OUT_DIR" \
        -t$'\t' \
        -k1,1V \
        -k2,2n \
        -k9,9 | \
    awk -v conflict_log="$REF_CONFLICTS_LOG" '

        BEGIN {

            FS = "\t"
            OFS = "\t"

            print \
                "chr", \
                "pos", \
                "A", \
                "C", \
                "G", \
                "T", \
                "N", \
                "coverage", \
                "strand", \
                "ref_base"

            initialized = 0
        }


        {
            current_key = $1 FS $2 FS $9


            if (!initialized) {

                p_chr = $1
                p_pos = $2
                p_strand = $9

                chosen_ref = $11

                sum_A = $3
                sum_C = $4
                sum_G = $5
                sum_T = $6
                sum_N = $7
                sum_cov = $8

                delete seen_refs

                seen_refs[$11] = 1

                refs_seen = 1
                ref_list = $11

                prev_key = current_key

                initialized = 1

                next
            }


            if (current_key != prev_key) {

                if (refs_seen > 1) {

                    print \
                        p_chr, \
                        p_pos, \
                        p_strand, \
                        ref_list \
                        >> conflict_log
                }


                print \
                    p_chr, \
                    p_pos, \
                    sum_A, \
                    sum_C, \
                    sum_G, \
                    sum_T, \
                    sum_N, \
                    sum_cov, \
                    p_strand, \
                    chosen_ref


                p_chr = $1
                p_pos = $2
                p_strand = $9

                chosen_ref = $11

                sum_A = 0
                sum_C = 0
                sum_G = 0
                sum_T = 0
                sum_N = 0
                sum_cov = 0

                delete seen_refs

                refs_seen = 0
                ref_list = ""
            }


            sum_A += $3
            sum_C += $4
            sum_G += $5
            sum_T += $6
            sum_N += $7
            sum_cov += $8


            if (!($11 in seen_refs)) {

                seen_refs[$11] = 1

                refs_seen++

                ref_list = \
                    (ref_list == "") \
                    ? $11 \
                    : ref_list "," $11
            }


            prev_key = current_key
        }


        END {

            if (initialized) {

                if (refs_seen > 1) {

                    print \
                        p_chr, \
                        p_pos, \
                        p_strand, \
                        ref_list \
                        >> conflict_log
                }


                print \
                    p_chr, \
                    p_pos, \
                    sum_A, \
                    sum_C, \
                    sum_G, \
                    sum_T, \
                    sum_N, \
                    sum_cov, \
                    p_strand, \
                    chosen_ref
            }
        }

    ' | gzip -3 > "$FINAL_BULK_MATRIX"


    # --------------------------------------------------------
    # Report ref_base conflicts only.
    #
    # This is not a heavy matrix validation.
    # --------------------------------------------------------

    REF_CONFLICT_COUNT=$(
        awk 'NR > 1 {n++} END {print n+0}' \
            "$REF_CONFLICTS_LOG"
    )


    if [ "$REF_CONFLICT_COUNT" -gt 0 ]; then

        echo "[!] WARNING: Found $REF_CONFLICT_COUNT reference-base conflicts." \
            | tee -a "$REPORT"

        echo "    $REF_CONFLICTS_LOG" \
            | tee -a "$REPORT"

    else

        echo "[✓] No reference-base conflicts detected." \
            | tee -a "$REPORT"

    fi


else

    echo | tee -a "$REPORT"

    echo "[*] Step 3: Skipped — input already Bulk." \
        | tee -a "$REPORT"

fi


# ============================================================
# STEP 4
# MULTIQC SAMPLE + MASTER REPORT
# ============================================================

echo | tee -a "$REPORT"

echo "[*] Step 4: Generating sample and master MultiQC reports..." \
    | tee -a "$REPORT"


OUT_HOME_DIR="${PARSER_QC_ROOT:-$(dirname "$(dirname "$OUT_DIR")")}"

MASTER_JSON_DIR="$OUT_HOME_DIR/multiqc_master_inputs"

MASTER_OUT="$OUT_HOME_DIR/master_multiqc_report"

LOCK_FILE="$OUT_HOME_DIR/multiqc_master.lock"


mkdir -p \
    "$MASTER_JSON_DIR" \
    "$MASTER_OUT"


MULTIQC_JSON="$OUT_DIR/${SAMPLE}_${EDIT_TYPE}_pipeline_mqc.json"


# ============================================================
# IMPORTANT
#
# The lock covers:
#
#   1. Python update of shared master JSON
#   2. Master MultiQC rebuild
#
# This prevents concurrent sample jobs from overwriting the
# shared MultiQC state.
# ============================================================

(
    flock -x 200


    # --------------------------------------------------------
    # SINGLE-CELL
    # --------------------------------------------------------

    if [ "$IS_SINGLE_CELL" = true ]; then

        echo "[*] Running Single-Cell MultiQC generator..." \
            | tee -a "$REPORT"


        if [ ! -f "$SC_MULTIQC" ]; then

            echo "[X] ERROR: Single-Cell MultiQC generator not found:" \
                | tee -a "$REPORT"

            echo "    $SC_MULTIQC" \
                | tee -a "$REPORT"

            exit 1
        fi


        python3 "$SC_MULTIQC" \
            --sc_matrix "$FINAL_SC_MATRIX" \
            --bulk_matrix "$FINAL_BULK_MATRIX" \
            --bed_nosnp "$BED_NOSNP_FLAG" \
            --chunks_dir "$TMP_CHUNKS_DIR" \
            --out_json "$MULTIQC_JSON" \
            --master_dir "$MASTER_JSON_DIR" \
            --cell "$CELL" \
            --platform "$PLATFORM" \
            --sample "$SAMPLE" \
            --total_candidates "${TOTAL_CANDIDATES:-0}" \
            --library_type "$LIB_TYPE" \
            --analysis_mode "Single-Cell"


    # --------------------------------------------------------
    # BULK
    # --------------------------------------------------------

    else

        echo "[*] Running Bulk MultiQC generator..." \
            | tee -a "$REPORT"


        if [ ! -f "$BULK_MULTIQC" ]; then

            echo "[X] ERROR: Bulk MultiQC generator not found:" \
                | tee -a "$REPORT"

            echo "    $BULK_MULTIQC" \
                | tee -a "$REPORT"

            exit 1
        fi


        python3 "$BULK_MULTIQC" \
            --bulk_matrix "$FINAL_BULK_MATRIX" \
            --bed_nosnp "$BED_NOSNP_FLAG" \
            --chunks_dir "$TMP_CHUNKS_DIR" \
            --out_json "$MULTIQC_JSON" \
            --master_dir "$MASTER_JSON_DIR" \
            --cell "$CELL" \
            --platform "$PLATFORM" \
            --sample "$SAMPLE" \
            --total_candidates "${TOTAL_CANDIDATES:-0}" \
            --library_type "$LIB_TYPE" \
            --analysis_mode "Bulk"

    fi


    # --------------------------------------------------------
    # MASTER MULTIQC
    # --------------------------------------------------------

    echo "[*] Rebuilding Master MultiQC..." \
        | tee -a "$REPORT"


    multiqc \
        "$MASTER_JSON_DIR" \
        -o "$MASTER_OUT" \
        --title "$REPORT_TITLE" \
        -f


) 200> "$LOCK_FILE"


# ============================================================
# CLEANUP
# ============================================================

echo | tee -a "$REPORT"

echo "[*] MultiQC completed successfully." \
    | tee -a "$REPORT"


echo "[*] Removing temporary chromosome files..." \
    | tee -a "$REPORT"


rm -rf "$TMP_CHUNKS_DIR"


# ============================================================
# FINAL SUMMARY
# ============================================================

END_TIME=$(date +%s)

ELAPSED=$((END_TIME - START_TIME))


echo | tee -a "$REPORT"

echo "==================================================" \
    | tee -a "$REPORT"

echo "PIPELINE COMPLETED SUCCESSFULLY" \
    | tee -a "$REPORT"

echo "==================================================" \
    | tee -a "$REPORT"

echo "Elapsed: $ELAPSED seconds" \
    | tee -a "$REPORT"

echo | tee -a "$REPORT"


echo "Final target reads:" \
    | tee -a "$REPORT"

echo "  $FINAL_EDITED_READS" \
    | tee -a "$REPORT"


if [ "$IS_SINGLE_CELL" = true ]; then

    echo "Final SC matrix:" \
        | tee -a "$REPORT"

    echo "  $FINAL_SC_MATRIX" \
        | tee -a "$REPORT"

fi


echo "Final Bulk matrix:" \
    | tee -a "$REPORT"

echo "  $FINAL_BULK_MATRIX" \
    | tee -a "$REPORT"


echo "SNP-filtered BED:" \
    | tee -a "$REPORT"

echo "  $BED_NOSNP_FLAG" \
    | tee -a "$REPORT"


echo "Sample MultiQC JSON:" \
    | tee -a "$REPORT"

echo "  $MULTIQC_JSON" \
    | tee -a "$REPORT"


echo "Master MultiQC:" \
    | tee -a "$REPORT"

echo "  $MASTER_OUT" \
    | tee -a "$REPORT"


echo "==================================================" \
    | tee -a "$REPORT"
```
