## Supplementary material for "Enhanced Tet-assisted Pyridine Borane Sequencing enables quantitative 5-methylcytosine profiling in DNA and RNA": SI_RNA-TAPS_pipeline: run_parse_bam.sh

```
#!/usr/bin/env bash
# Created by Serhiy Voychuk (svoychuk@hotmail.com), Dr. Pascal Giehr group, LMU, Munchen, 2026
#SBATCH --job-name=modtrace_parse
#SBATCH --cpus-per-task=12
#SBATCH --mem=48G
#SBATCH --time=24:00:00
if [[ "${1:-}" == --help || "${1:-}" == -h ]];then
  cat <<'WORKER_HELP'
ModTrace — shared DNA/RNA BAM parsing workflow
===============================

USAGE
  bash parseBAM/run_parse_bam.sh --help
  bash parseBAM/run_parse_bam.sh --config CONFIG --sample NAME --input BAM --ref FASTA --annotation GTF --out DIR [--library-type AUTO|REVERSE|FORWARD|UNSTRANDED]

INPUT CONTRACT (environment variables)
  SAMPLE INPUT_BAM REF_FASTA ANNOTATION_GFF OUT_DIR REFERENCE LIBRARY_TYPE
  Additional helpers from CONFIG: RNA_DETECT_SCRIPT, TX_PARSE_SCRIPT, etc.
  All input/output paths are supplied by the caller; no hard-coded user directories.

OUTPUT
  DNA ALL; RNA ALL/NH1/NHgt1 full coverage and DSS matrices

REQUIREMENTS
  python3 samtools
  Run in a prepared environment (or use CONFIG stage-specific *_ENV via master).

EXAMPLE
  bash parseBAM/run_parse_bam.sh --help
WORKER_HELP
  exit 0
fi
# Standalone CLI adapter: config supplies paths to existing parsing sub-tools,
# and explicit flags take precedence over configuration values.
# No changes to biological parsing logic below this block.
[[ "${1:-}" != --config ]] || { [[ $# -ge 2 ]] || exit 2; CFG="$2";shift 2;
  ROOT="$(cd "$(dirname "${BASH_SOURCE[0]}")/.." && pwd -P)";BASE="$ROOT";
  [[ -s "$CFG" ]] || { echo "Missing configuration: $CFG" >&2;exit 2; }
  source "$CFG";
}
while (($#));do
 case "$1" in
 --sample|--input|--ref|--annotation|--out|--reference-type|--library-type|--threads|--min-bq|--min-mapq)
  (($#>=2)) || { echo "Missing value for $1" >&2;exit 2; }
  case "$1" in
   --sample)SAMPLE="$2";;--input)INPUT_BAM="$2";;--ref)REF_FASTA="$2";;
   --annotation)ANNOTATION_GFF="$2";;--out)OUT_DIR="$2";;
   --reference-type)REFERENCE="$2";;--library-type)LIBRARY_TYPE="$2";;
   --threads)SLURM_CPUS_PER_TASK="$2";;--min-bq)MIN_BQ="$2";;
   --min-mapq)MIN_MAPQ="$2";;
  esac;shift 2;;
 *)echo "Unknown option: $1" >&2;exit 2;;
 esac
done
set -euo pipefail
: "${SAMPLE:?}" "${INPUT_BAM:?}" "${REF_FASTA:?}" "${ANNOTATION_GFF:?}" "${OUT_DIR:?}" "${REFERENCE:?}"
BASE="$(cd "$(dirname "${BASH_SOURCE[0]}")" && pwd)"
if [[ "${CHROMOSOMES_CSV:-AUTO}" == AUTO ]];then
 CHROMOSOMES_CSV=$(cut -f1 "${REF_FASTA}.fai" | paste -sd, -)
fi
if [[ "${CELL_MODE:-BULK}" != BULK || "${CB_TAG:-NONE}" != NONE || "${UMI_TAG:-NONE}" != NONE ]];then
 echo 'Integrated SingleCell is outside this release acceptance scope; the historical standalone genome wrapper is retained.' >&2;exit 3
fi
if [[ "${SEQ_TYPE:-RNA}" == DNA ]];then
 [[ "$REFERENCE" == RefGenome && "${DNA_ALIGNER:-}" == BISMARK ]] || { echo 'DNA production supports classic Bismark genome only' >&2;exit 3; }
 mkdir -p "$OUT_DIR"
 rm -f "$OUT_DIR/${SAMPLE}.canonical_ready.json"
 TMP=$(mktemp -d "$OUT_DIR/.prepare.XXXXXXXX");trap 'rm -rf "$TMP"' EXIT
 IFS=',' read -r -a CONTIGS <<< "${CHROMOSOMES_CSV:?}"
 PARSER_QC_ROOT="$OUT_DIR" LIBRARY_TYPE=DNA bash "${DNA_PARSE_SCRIPT:?}" DNA C2T "$INPUT_BAM" "$REF_FASTA" "$ANNOTATION_GFF" "${SNP_BED:-NONE}" "$TMP/raw" "$SAMPLE" "${CELL:-BULK}" "${PLATFORM:-Illumina}" "${GENOME_PARSER_DIR:?}" "${MIN_BQ:-5}" "${MIN_MAPQ:-0}" NONE NONE "${REPORT_TITLE:-DNA}" "${CONTIGS[@]}"
 python3 "${FINALIZE_SCRIPT:?}" --indir "$TMP/raw" --outdir "$TMP/canonical" --sample "$SAMPLE" --reference "$REFERENCE" --seq-type DNA --chemistry "${CHEMISTRY:?}"
 # Keep original parser QC and read-level evidence, but not a second raw bulk copy.
 for f in "$TMP/raw/"*;do [[ -f "$f" && "$f" != *"_bulk_matrix.tsv.gz" ]] || continue;mv "$f" "$OUT_DIR/";done
 python3 "${MATRIX_VALIDATE_SCRIPT:?}" --dir "$TMP/canonical" --sample "$SAMPLE" --seq-type DNA --chemistry "$CHEMISTRY" --reference "$REFERENCE" --reference-fasta "$REF_FASTA" --publish "$OUT_DIR"
 exit 0
fi
[[ "${SEQ_TYPE:-RNA}" == RNA && "${EDIT_TYPE:-C2U}" == C2U ]] || { echo 'Invalid RNA parsing mode' >&2;exit 3; }
# Conda/Mamba activation hooks may reference unset SYS_SYSROOT variables.
# Preserve strict shell mode for all actual processing steps.

export LC_ALL=C OPENBLAS_NUM_THREADS=1 MKL_NUM_THREADS=1 OMP_NUM_THREADS=1
mkdir -p "$OUT_DIR"
[[ -s "$INPUT_BAM" && -s "$REF_FASTA" ]] || { echo 'Missing BAM/FASTA';exit 2; }
# Fresh per-sample workspace: ensures no mixing with older matrices
TMP=$(mktemp -d "$OUT_DIR/.parse_stage.XXXXXXXX")
RAW="$TMP/raw_matrices";CANONICAL="$TMP/canonical_candidate"
rm -f "$OUT_DIR/${SAMPLE}.canonical_ready.json"
mkdir -p "$RAW";rm -f "$RAW/${SAMPLE}"*"_bulk_matrix.tsv.gz"
rm -rf "$CANONICAL";mkdir -p "$CANONICAL"
# The mandatory upstream precheck evaluates filtered BAM before Logic B dedup.
# It is also invoked automatically for standalone --parse-only in the stage dispatcher.
: "${LIBRARY_PRECHECK_JSON:?RNA strandedness precheck JSON required}"
[[ -s "$LIBRARY_PRECHECK_JSON" ]] || { echo "Missing upstream library precheck: $LIBRARY_PRECHECK_JSON" >&2;exit 3; }
cp "$LIBRARY_PRECHECK_JSON" "$OUT_DIR/${SAMPLE}.library_autodetect.json"
python - "$LIBRARY_PRECHECK_JSON" "$OUT_DIR/${SAMPLE}.strandedness.html" <<'PYSUM'
import html,json,sys
q=json.load(open(sys.argv[1]));warnings=q.get('warnings',[])
body='WARNING: '+ '; '.join(warnings) if warnings else 'Library strandedness independently confirmed'
open(sys.argv[2],'w').write('<html><body><h2>RNA strandedness pre-dedup check</h2><p>'+html.escape(body)+'</p><pre>'+html.escape(json.dumps(q,indent=2))+'</pre></body></html>')
print('Strandedness:',q['used'],'detected:',q['detected'],'informative:',q['informative'])
PYSUM
USED=$(python -c 'import json,sys;print(json.load(open(sys.argv[1]))["used"])' "$LIBRARY_PRECHECK_JSON")
if [[ "$REFERENCE" == RefTranscriptome ]];then
  python "${TX_PARSE_SCRIPT:?TX_PARSE_SCRIPT required}" --bam "$INPUT_BAM" --fasta "$REF_FASTA" --sample "$SAMPLE" --outdir "$RAW" --library-type "$USED" --min-bq "${MIN_BQ:-5}" --threads "${SLURM_CPUS_PER_TASK:-12}"
elif [[ "$REFERENCE" == RefGenome ]];then
  python "${SPLIT_NH_SCRIPT:?SPLIT_NH_SCRIPT required}" --bam "$INPUT_BAM" --out-prefix "$TMP/$SAMPLE"
  for CLASS in NH1 NHgt1;do
    B="$TMP/${SAMPLE}_${CLASS}.bam";DEST="$TMP/$CLASS";mkdir -p "$DEST"
    # Existing genome parser wrapper, no dedup. This keeps its base counting / mate overlap rules.
    IFS=',' read -r -a CONTIGS <<< "${CHROMOSOMES_CSV:?}"
    PARSER_QC_ROOT="$TMP/$CLASS" LIBRARY_TYPE="$USED" bash "${DNA_PARSE_SCRIPT:?DNA_PARSE_SCRIPT required}" RNA C2U "$B" "$REF_FASTA" "$ANNOTATION_GFF" "${SNP_BED:-NONE}" "$DEST" "$SAMPLE" "${CELL:-BULK}" "${PLATFORM:-Illumina}" "${GENOME_PARSER_DIR:?GENOME_PARSER_DIR required}" "${MIN_BQ:-5}" "${MIN_MAPQ:-0}" NONE NONE "${REPORT_TITLE:-RNA C2U}" "${CONTIGS[@]}"
    cp "$DEST/${SAMPLE}_bulk_matrix.tsv.gz" "$RAW/${SAMPLE}_${CLASS}_bulk_matrix.tsv.gz"
    QC_DEST="$OUT_DIR/ParserQC/$CLASS";mkdir -p "$QC_DEST"
    for f in "$DEST/"*;do [[ -f "$f" && "$f" != *"_bulk_matrix.tsv.gz" ]] || continue;cp "$f" "$QC_DEST/";done
    for name in master_multiqc_report multiqc_master_inputs;do
      if [[ -d "$DEST/$name" ]];then cp -a "$DEST/$name" "$QC_DEST/";fi
    done
  done
else echo "Unknown REFERENCE $REFERENCE";exit 2;fi
# Intrinsic finalization: normalize and validate first, publish canonical files last.
python "${FINALIZE_SCRIPT:?FINALIZE_SCRIPT required}" --indir "$RAW" --outdir "$CANONICAL" --sample "$SAMPLE" --reference "$REFERENCE" --seq-type RNA --chemistry "${CHEMISTRY:-UT}"
python "${MATRIX_VALIDATE_SCRIPT:?MATRIX_VALIDATE_SCRIPT required}" --dir "$CANONICAL" --sample "$SAMPLE" --seq-type RNA --chemistry "${CHEMISTRY:-UT}" --reference "$REFERENCE" --reference-fasta "$REF_FASTA" --publish "$OUT_DIR"
if [[ -f "$RAW/${SAMPLE}.parse_qc.json" ]];then cp "$RAW/${SAMPLE}.parse_qc.json" "$OUT_DIR/";fi
rm -rf "$TMP"
echo "[SUCCESS] $SAMPLE canonical matrices published in $OUT_DIR"
```
