## Supplementary material for "Enhanced Tet-assisted Pyridine Borane Sequencing enables quantitative 5-methylcytosine profiling in DNA and RNA": SI_RNA-TAPS_pipeline: detect_library.py

```
#!/usr/bin/env python3
# Created by Serhiy Voychuk (svoychuk@hotmail.com), Dr. Pascal Giehr group, LMU, Munchen, 2026
"""Independent RNA strandedness assessment. No forced default on insufficient evidence.

Genome: all exon annotations; only uniquely stranded intervals, NH=1 primary R1,
count each fragment once. Transcriptome: sense-oriented transcripts, NH=1 R1.
"""
import argparse
import bisect
import collections
import gzip
import json
import math
from pathlib import Path
import pysam


def build_exon_map(gtf):
    events = collections.defaultdict(list)
    op = gzip.open if str(gtf).endswith('.gz') else open
    with op(gtf, 'rt') as fh:
        for line in fh:
            if not line.strip() or line.startswith('#'):
                continue
            c = line.rstrip('\n').split('\t')
            if len(c) < 9 or c[2] != 'exon' or c[6] not in ('+', '-'):
                continue
            try:
                start, end = int(c[3])-1, int(c[4])
            except ValueError:
                continue
            if start < 0 or end <= start:
                continue
            bit = 0 if c[6] == '+' else 1
            events[c[0]].append((start, bit, 1))
            events[c[0]].append((end, bit, -1))
    intervals = {}
    for chrom, ev in events.items():
        ev.sort(key=lambda v:v[0])
        plus = minus = 0
        last = None
        unique=[]
        i=0
        while i < len(ev):
            pos=ev[i][0]
            if last is not None and pos > last and (plus > 0) != (minus > 0):
                strand = 1 if plus > 0 else -1
                if unique and unique[-1][1] == last and unique[-1][2] == strand:
                    unique[-1]=(unique[-1][0], pos, strand)
                else:
                    unique.append((last,pos,strand))
            while i < len(ev) and ev[i][0] == pos:
                _,bit,delta=ev[i]
                if bit==0: plus+=delta
                else: minus+=delta
                i+=1
            last=pos
        intervals[chrom]=(tuple(x[0] for x in unique), unique)
    return intervals


def identify_chrom(name, mapping):
    if name in mapping: return name
    alt = name[3:] if name.startswith('chr') else 'chr'+name
    return alt if alt in mapping else None


def exon_strand(rec, mapping):
    chrom=identify_chrom(rec.reference_name, mapping)
    if chrom is None:return 0
    starts, iv=mapping[chrom]
    evidence=set()
    for b,e in rec.get_blocks():
        idx=bisect.bisect_right(starts,b)-1
        if idx < 0:idx=0
        while idx < len(iv) and iv[idx][0] < e:
            s,t,strand=iv[idx]
            if t > b:evidence.add(strand)
            idx+=1
            if len(evidence)>1:return 0
    return next(iter(evidence)) if len(evidence)==1 else 0


def assess(args):
    if args.reference not in ('RefGenome','RefTranscriptome'):
        raise ValueError('reference must be RefGenome or RefTranscriptome')
    genome=args.reference=='RefGenome'
    mapping=build_exon_map(args.gtf) if genome else None
    counters=collections.Counter()
    sense=antisense=0
    seen=set()
    with pysam.AlignmentFile(args.bam,'rb') as bam:
        for rec in bam.fetch(until_eof=True):
            if rec.is_unmapped or rec.is_secondary or rec.is_supplementary or not rec.is_read1:
                continue
            counters['primary_R1_examined']+=1
            if not rec.has_tag('NH') or rec.get_tag('NH')!=1:
                counters['excluded_non_NH1']+=1
                continue
            if rec.query_name in seen:
                counters['repeated_qnames_ignored']+=1
                continue
            seen.add(rec.query_name)
            counters['NH1_R1_examined']+=1
            strand=exon_strand(rec,mapping) if genome else 1
            if not strand:
                counters['no_unambiguous_exon_strand']+=1
                continue
            read_strand=-1 if rec.is_reverse else 1
            if strand==read_strand:sense+=1
            else:antisense+=1
            if sense+antisense>=args.max_informative:break
    n=sense+antisense
    ratio=sense/n if n else None
    detected='INCONCLUSIVE'
    if n >= args.min_informative:
        if ratio >= args.sense_threshold: detected='FORWARD'
        elif ratio <= 1-args.sense_threshold:detected='REVERSE'
        else:detected='UNSTRANDED' if args.unstranded_lower <= ratio <= args.unstranded_upper else 'INCONCLUSIVE'
    confidence='INSUFFICIENT_DATA' if n < args.min_informative else ('HIGH' if detected!='INCONCLUSIVE' else 'AMBIGUOUS')
    return dict(reference=args.reference, method='all_GTF_exons_unique_strand_NH1_R1' if genome else 'sense_transcripts_NH1_R1', detected=detected,
        informative=n, sense=sense, antisense=antisense, sense_fraction=ratio,
        confidence=confidence, min_informative=args.min_informative, max_informative=args.max_informative,
        sense_threshold=args.sense_threshold, unstranded_window=[args.unstranded_lower,args.unstranded_upper],
        counts=dict(counters), annotation=str(args.gtf) if genome else None)


def main():
    p=argparse.ArgumentParser(description=__doc__)
    p.add_argument('--bam',required=True)
    p.add_argument('--reference',required=True,choices=('RefGenome','RefTranscriptome'))
    p.add_argument('--gtf',required=True)
    p.add_argument('--legacy-script',help='Backward-compatible ignored argument; legacy detector is unsafe for low coverage')
    p.add_argument('--out',required=True)
    p.add_argument('--min-informative',type=int,default=100)
    p.add_argument('--max-informative',type=int,default=20000)
    p.add_argument('--sense-threshold',type=float,default=.70)
    p.add_argument('--unstranded-lower',type=float,default=.40)
    p.add_argument('--unstranded-upper',type=float,default=.60)
    a=p.parse_args()
    if not 0.5<a.sense_threshold<1 or not 0<a.unstranded_lower<a.unstranded_upper<1 or a.min_informative<1: p.error('invalid threshold')
    info=assess(a)
    Path(a.out).parent.mkdir(parents=True,exist_ok=True)
    Path(a.out).write_text(json.dumps(info,indent=2)+'\n')
    print(info['detected'])
if __name__=='__main__':main()
```
