## Supplementary material for "Enhanced Tet-assisted Pyridine Borane Sequencing enables quantitative 5-methylcytosine profiling in DNA and RNA": SI_RNA-TAPS_pipeline: library_precheck.py

```
#!/usr/bin/env python3
# Created by Serhiy Voychuk (svoychuk@hotmail.com), Dr. Pascal Giehr group, LMU, Munchen, 2026
"""RNA pre-dedup strandedness: detect, resolve declared type, and emit provenance HTML.

Preserves a declared type on INCONCLUSIVE, with explicit warning; AUTO requires evidence.
"""
import argparse, html, json, subprocess, sys
from pathlib import Path
p=argparse.ArgumentParser(description=__doc__)
p.add_argument('--bam',required=True)
p.add_argument('--reference',required=True)
p.add_argument('--gtf',required=True)
p.add_argument('--declared',default='AUTO')
p.add_argument('--detector',required=True)
p.add_argument('--out',required=True)
p.add_argument('--html',required=True)
p.add_argument('--min-informative',type=int,default=100)
a=p.parse_args()
declared=a.declared.upper()
if declared not in ('AUTO','FORWARD','REVERSE','UNSTRANDED'):p.error('invalid declared type')
base=Path(a.out)
base.parent.mkdir(parents=True,exist_ok=True)
result=subprocess.run([sys.executable,a.detector,'--bam',a.bam,'--gtf',a.gtf,'--reference',a.reference,'--out',str(base)+'.detector.tmp','--min-informative',str(a.min_informative)],capture_output=True,text=True)
if result.returncode:
    p.error('detector failed: '+result.stderr[-2000:])
try:
    detector=json.loads(Path(str(base)+'.detector.tmp').read_text())
finally:
    Path(str(base)+'.detector.tmp').unlink(missing_ok=True)
detected=detector['detected']
if declared=='AUTO' and detected=='INCONCLUSIVE':p.error('AUTO requires confident detection; declare library type explicitly or provide more NH1 reads')
used=detected if declared=='AUTO' else declared
warnings=[]
if detected=='INCONCLUSIVE': warnings.append('INCONCLUSIVE: insufficient or ambiguous NH1 exon evidence; declared type retained, NOT independently validated')
elif declared!='AUTO' and detected!=declared:warnings.append('MISMATCH: declared '+declared+' differs from detected '+detected+'; declared type retained')
path=Path(a.bam).resolve();stat=path.stat();gtf=Path(a.gtf).resolve();gtfstat=gtf.stat()
payload={**detector,'declared':declared,'used':used,'warnings':warnings,'source_bam':str(path),'source_bam_size':stat.st_size,'source_bam_mtime_ns':stat.st_mtime_ns,'source_gtf':str(gtf),'source_gtf_size':gtfstat.st_size,'source_gtf_mtime_ns':gtfstat.st_mtime_ns,'precheck_version':2}
base.write_text(json.dumps(payload,indent=2)+'\n')
(Path(a.html)).write_text('<!doctype html><html><meta charset="utf-8"><h2>RNA library strandedness precheck</h2><p>'+html.escape(' | '.join(warnings) if warnings else 'Consistent / detected')+'</p><pre>'+html.escape(json.dumps(payload,indent=2))+'</pre></html>')
for w in warnings:print('WARNING: '+w,file=sys.stderr)
print('Library type used:',used,'| detected:',detected,'| informative:',detector['informative'])
```
