## Supplementary material for "Enhanced Tet-assisted Pyridine Borane Sequencing enables quantitative 5-methylcytosine profiling in DNA and RNA": SI_RNA-TAPS_pipeline: merge_nh_coverage.py

```
#!/usr/bin/env python3
# Created by Serhiy Voychuk (svoychuk@hotmail.com), Dr. Pascal Giehr group, LMU, Munchen, 2026
"""Merge two NH-split legacy coverage matrices; ASSUMES grouped by identical coordinate keys."""
import csv,gzip,argparse
from pathlib import Path
p=argparse.ArgumentParser();p.add_argument('--nh1',required=True);p.add_argument('--nhgt1',required=True);p.add_argument('--out',required=True);a=p.parse_args()
cols=['chr','pos','A','C','G','T','N','coverage','strand','cell_id','ref_base'];counts=['A','C','G','T','N','coverage']
# Input legacy output is grouped by chromosome, with coordinates sorted within each chromosome.
# Use external GNU sort on normalized TSV to avoid memory blow-up.
import subprocess,tempfile,os
with tempfile.TemporaryDirectory(prefix='nh_merge_') as temp:
    raw=Path(temp)/'raw.tsv'; sortedfile=Path(temp)/'sorted.tsv'
    with raw.open('w') as dst:
        for path in (a.nh1,a.nhgt1):
            with gzip.open(path,'rt') as inp:
                r=csv.DictReader(inp,delimiter='\t'); assert r.fieldnames==cols,(path,r.fieldnames)
                for row in r:
                    key=[row['chr'],row['pos'],row['strand'],row['cell_id'],row['ref_base']]
                    dst.write('\t'.join(key+[row[c] for c in counts])+'\n')
    env={**os.environ,'LC_ALL':'C'}
    subprocess.run(['sort','-T',temp,'-S','1G','-t','\t','-k1,1','-k2,2n','-k3,3','-k4,4','-k5,5',str(raw),'-o',str(sortedfile)],check=True,env=env)
    with sortedfile.open() as inp,gzip.open(a.out,'wt') as dst:
        w=csv.writer(dst,delimiter='\t',lineterminator='\n');w.writerow(cols)
        prev=None;acc=[0]*6
        def flush():
            if prev is not None:
                ch,pos,strand,cell,ref=prev
                w.writerow([ch,pos,*acc,strand,cell,ref])
        for line in inp:
            f=line.rstrip('\n').split('\t');key=tuple(f[:5]);v=list(map(int,f[5:]))
            if key!=prev:flush();prev=key;acc=[0]*6
            acc=[x+y for x,y in zip(acc,v)]
        flush()
print(a.out)
```
