## Supplementary material for "Enhanced Tet-assisted Pyridine Borane Sequencing enables quantitative 5-methylcytosine profiling in DNA and RNA": SI_RNA-TAPS_pipeline: multiqc_report_bulk.py

```
#!/usr/bin/env python3
# Created by Serhiy Voychuk (svoychuk@hotmail.com), Dr. Pascal Giehr group, LMU, Munchen, 2026
"""
MultiQC generator for parseBAM v4.5.1 + Bulk C2U/C2T pipeline.

Inputs
------
--bulk_matrix
    Full parseBAM coverage matrix WITH header:

    chr pos A C G T N coverage strand cell_id ref_base

--chunks_dir
    Directory containing parseBAM *_stats.json files.

--bed_nosnp
    Optional BED containing retained/non-SNP sites.

Outputs
-------
1. Per-sample MultiQC JSON files.
2. Master MultiQC JSON files combining samples into shared sections.

Main report layers
------------------
A. Parser QC
B. DNA bwa-meth strand QC
C. Full substitution spectrum
D. Unique substitution sites
E. Strand-consistent target events:
       + / C>T
       - / G>A
F. Target editing-depth tiers

Important semantics
-------------------
All 12 mismatch classes are reported as SUBSTITUTIONS, not automatically
as biological modifications.

Target C2U/C2T signal is defined separately:

    strand + / ref C / obs T -> target C>T
    strand - / ref G / obs A -> target G>A
"""

import argparse
import glob
import gzip
import json
from pathlib import Path


SUBSTITUTIONS = [
    "A>C", "A>G", "A>T",
    "C>A", "C>G", "C>T",
    "G>A", "G>C", "G>T",
    "T>A", "T>C", "T>G",
]

TARGETS = ["C>T (+)", "G>A (-)"]

TIERS = [
    ("1–9", 1, 9),
    ("10–49", 10, 49),
    ("50–99", 50, 99),
    ("100–999", 100, 999),
    (">=1000", 1000, float("inf")),
]


# ======================================================================
# CLI
# ======================================================================

def parse_args():
    p = argparse.ArgumentParser(
        description="Generate MultiQC JSON for parseBAM v4.5.1 Bulk pipeline"
    )

    p.add_argument("--bulk_matrix", required=True)
    p.add_argument("--bed_nosnp", default="")
    p.add_argument("--chunks_dir", required=True)
    p.add_argument("--out_json", required=True)
    p.add_argument("--master_dir", required=True)

    p.add_argument("--cell", required=True)
    p.add_argument("--platform", required=True)
    p.add_argument("--sample", required=True)

    # Retained for pipeline CLI compatibility.
    p.add_argument("--total_candidates", type=int, default=0)
    p.add_argument("--library_type", default="UNKNOWN")
    p.add_argument("--analysis_mode", default="Bulk")

    return p.parse_args()


# ======================================================================
# JSON
# ======================================================================

def write_json(path, data):
    path = Path(path)
    path.parent.mkdir(parents=True, exist_ok=True)

    with open(path, "w") as fout:
        json.dump(data, fout, indent=4)


def update_master(path, template, sample_id, sample_data):
    """
    Add/update one sample in a shared MultiQC custom-content JSON.

    All samples therefore appear in the same table/graph.
    """
    path = Path(path)
    path.parent.mkdir(parents=True, exist_ok=True)

    if path.exists():
        with open(path) as fin:
            master = json.load(fin)
    else:
        master = template.copy()
        master["data"] = {}

    master["data"][sample_id] = sample_data
    write_json(path, master)


# ======================================================================
# SNP BED
# ======================================================================

def load_non_snp_sites(path):
    """
    Load BED sites as genomic 1-based coordinates.

    Expected BED representation:
        chrom   start(0-based)   end(1-based)

    For a single-base BED interval:
        genomic position = end
    """
    sites = set()

    if not path or path.upper() == "NONE":
        return sites, False

    bed = Path(path)

    if not bed.exists() or bed.stat().st_size == 0:
        return sites, False

    with open(bed) as fin:
        for line in fin:
            if not line.strip() or line.startswith("#"):
                continue

            p = line.rstrip("\n").split("\t")

            if len(p) < 3:
                continue

            try:
                sites.add((p[0], int(p[2])))
            except ValueError:
                continue

    return sites, bool(sites)


# ======================================================================
# PARSER QC
# ======================================================================

def load_parser_qc(chunks_dir):
    """
    Aggregate parseBAM per-chunk QC JSON.

    Supports:
      - v4.2 parseBAM_qc_v1
      - legacy flat JSON fallback

    Percentages are recomputed from aggregated raw counts rather than
    averaged across chunks.
    """

    totals = {
        "total_reads": 0,
        "passed_reads": 0,

        "raw_observations": 0,
        "retained_observations": 0,

        "raw_callable": 0,
        "retained_callable": 0,

        "overlap_sites": 0,
        "overlap_concordant": 0,
        "overlap_discordant": 0,

        "target_events": 0,
        "target_C2T": 0,
        "target_G2A": 0,

        "matrix_records": 0,

        "DNA_source_plus_reads": 0,
        "DNA_source_minus_reads": 0,
        "DNA_source_missing": 0,
        "DNA_source_invalid": 0,

        "DNA_collapsed_plus_C2T": 0,
        "DNA_collapsed_plus_G2A_opposite": 0,
        "DNA_collapsed_minus_C2T_opposite": 0,
        "DNA_collapsed_minus_G2A": 0,


        # Aligner-specific DNA diagnostics (parseBAM v4.5+).
        "BISMARK_XG_CT_reads": 0,
        "BISMARK_XG_GA_reads": 0,
        "BISMARK_XR_CT_reads": 0,
        "BISMARK_XR_GA_reads": 0,
        "BISMARK_OT_reads": 0,
        "BISMARK_OB_reads": 0,
        "BISMARK_CTOT_reads": 0,
        "BISMARK_CTOB_reads": 0,
        "BISMARK_unresolved_identity_reads": 0,

        "BWA_MEM2_flag_99_reads": 0,
        "BWA_MEM2_flag_147_reads": 0,
        "BWA_MEM2_flag_83_reads": 0,
        "BWA_MEM2_flag_163_reads": 0,
        "BWA_MEM2_noncanonical_flag_reads": 0,

        "YD_f_reads": 0,
        "YD_r_reads": 0,
        "YD_missing": 0,
        "YD_invalid": 0,

        "YC_CT_reads": 0,
        "YC_GA_reads": 0,
        "YC_missing": 0,

        "raw_f_C2T": 0,
        "raw_f_G2A_opposite": 0,
        "raw_r_C2T_opposite": 0,
        "raw_r_G2A": 0,

        "collapsed_f_C2T": 0,
        "collapsed_f_G2A_opposite": 0,
        "collapsed_r_C2T_opposite": 0,
        "collapsed_r_G2A": 0,
    }

    found = 0
    schemas = set()
    seq_types = set()

    for sf in glob.glob(str(Path(chunks_dir) / "*_stats.json")):
        try:
            with open(sf) as fin:
                d = json.load(fin)
        except (OSError, json.JSONDecodeError):
            continue

        found += 1

        if d.get("schema") == "parseBAM_qc_v1":
            schemas.add(d.get("schema"))
            seq_types.add(d.get("sample", {}).get("seq_type", "UNKNOWN"))

            mq = d.get("multiqc", {})

            # Generic aligner-aware DNA fields were added in parseBAM v4.4.
            # For older parseBAM outputs, transparently map legacy bwa-meth
            # fields into the generic source-strand names.
            if "DNA_source_plus_reads" not in mq:
                mq["DNA_source_plus_reads"] = mq.get("YD_f_reads", 0)
                mq["DNA_source_minus_reads"] = mq.get("YD_r_reads", 0)
                mq["DNA_source_missing"] = mq.get("YD_missing", 0)
                mq["DNA_source_invalid"] = mq.get("YD_invalid", 0)

                mq["DNA_collapsed_plus_C2T"] = mq.get("collapsed_f_C2T", 0)
                mq["DNA_collapsed_plus_G2A_opposite"] = mq.get("collapsed_f_G2A_opposite", 0)
                mq["DNA_collapsed_minus_C2T_opposite"] = mq.get("collapsed_r_C2T_opposite", 0)
                mq["DNA_collapsed_minus_G2A"] = mq.get("collapsed_r_G2A", 0)

            for key in totals:
                value = mq.get(key, 0)
                if isinstance(value, (int, float)):
                    totals[key] += value

        else:
            schemas.add("legacy")

            totals["total_reads"] += d.get("total_reads", 0)
            totals["passed_reads"] += d.get("passed_filter_reads", 0)

            totals["raw_observations"] += d.get(
                "raw_base_observations", 0
            )
            totals["retained_observations"] += d.get(
                "retained_fragment_site_observations", 0
            )

            totals["raw_callable"] += d.get(
                "raw_target_callable_observations",
                d.get("callable_raw_observations", 0),
            )
            totals["retained_callable"] += d.get(
                "retained_target_callable_observations", 0
            )

            totals["overlap_sites"] += d.get(
                "overlap_fragment_sites", 0
            )
            totals["overlap_concordant"] += d.get(
                "concordant_overlaps", 0
            )
            totals["overlap_discordant"] += d.get(
                "discordant_overlaps", 0
            )

            totals["target_events"] += d.get(
                "edit_candidate_events",
                d.get("c2u_candidate_events", 0),
            )
            totals["target_C2T"] += d.get("C2T_events", 0)
            totals["target_G2A"] += d.get("G2A_events", 0)

            totals["matrix_records"] += d.get(
                "coverage_matrix_records", 0
            )

    # Recompute percentages globally.
    raw = totals["raw_observations"]
    retained = totals["retained_observations"]

    totals["full_reduction_pct"] = (
        100.0 * (raw - retained) / raw
        if raw else 0.0
    )

    raw_callable = totals["raw_callable"]
    retained_callable = totals["retained_callable"]

    totals["callable_reduction_pct"] = (
        100.0 * (raw_callable - retained_callable) / raw_callable
        if raw_callable else 0.0
    )

    overlap_sites = totals["overlap_sites"]

    totals["overlap_concordance_pct"] = (
        100.0 * totals["overlap_concordant"] / overlap_sites
        if overlap_sites else 0.0
    )

    totals["_files_found"] = found
    totals["_schemas"] = sorted(schemas)
    totals["_seq_types"] = sorted(seq_types)

    return totals


# ======================================================================
# FULL MATRIX
# ======================================================================

def analyse_matrix(matrix_path, valid_no_snp_sites, has_snp_filter):
    mutations_all = {k: 0 for k in SUBSTITUTIONS}
    mutations_filtered = {k: 0 for k in SUBSTITUTIONS}

    sites_all = {k: set() for k in SUBSTITUTIONS}
    sites_filtered = {k: set() for k in SUBSTITUTIONS}

    target_events_all = {k: 0 for k in TARGETS}
    target_events_filtered = {k: 0 for k in TARGETS}

    target_sites_all = {k: set() for k in TARGETS}
    target_sites_filtered = {k: set() for k in TARGETS}

    target_depth_all = {k: {} for k in TARGETS}
    target_depth_filtered = {k: {} for k in TARGETS}

    covered_positions = set()
    matrix_records = 0
    total_coverage = 0

    with gzip.open(matrix_path, "rt") as fin:
        header = fin.readline().rstrip("\n").split("\t")
        col = {name: i for i, name in enumerate(header)}

        required = [
            "chr", "pos", "A", "C", "G", "T",
            "coverage", "strand", "ref_base",
        ]

        missing = [x for x in required if x not in col]

        if missing:
            raise ValueError(
                "Coverage matrix missing required columns: "
                + ", ".join(missing)
            )

        for line in fin:
            p = line.rstrip("\n").split("\t")

            if len(p) < len(header):
                continue

            try:
                chrom = p[col["chr"]]
                pos = int(p[col["pos"]])

                counts = {
                    "A": int(p[col["A"]]),
                    "C": int(p[col["C"]]),
                    "G": int(p[col["G"]]),
                    "T": int(p[col["T"]]),
                }

                coverage = int(p[col["coverage"]])
                strand = p[col["strand"]]
                ref = p[col["ref_base"]].upper()

            except (ValueError, IndexError):
                continue

            matrix_records += 1
            total_coverage += coverage
            covered_positions.add((chrom, pos))

            if ref not in counts:
                continue

            site = (chrom, pos)

            is_clean = (
                site in valid_no_snp_sites
                if has_snp_filter
                else True
            )

            # ----------------------------------------------------------
            # Full 12-class substitution spectrum
            # ----------------------------------------------------------

            for alt, n in counts.items():
                if alt == ref or n <= 0:
                    continue

                mut = f"{ref}>{alt}"

                if mut not in mutations_all:
                    continue

                mutations_all[mut] += n
                sites_all[mut].add(site)

                if is_clean:
                    mutations_filtered[mut] += n
                    sites_filtered[mut].add(site)

            # ----------------------------------------------------------
            # Target strand-consistent signal ONLY
            # ----------------------------------------------------------

            if strand == "+" and ref == "C":
                n = counts["T"]

                if n > 0:
                    key = "C>T (+)"

                    target_events_all[key] += n
                    target_sites_all[key].add(site)
                    target_depth_all[key][site] = (
                            target_depth_all[key].get(site, 0) + n
                    )

                    if is_clean:
                        target_events_filtered[key] += n
                        target_sites_filtered[key].add(site)
                        target_depth_filtered[key][site] = (
                                target_depth_filtered[key].get(site, 0) + n
                        )

            elif strand == "-" and ref == "G":
                n = counts["A"]

                if n > 0:
                    key = "G>A (-)"

                    target_events_all[key] += n
                    target_sites_all[key].add(site)
                    target_depth_all[key][site] = (
                            target_depth_all[key].get(site, 0) + n
                    )

                    if is_clean:
                        target_events_filtered[key] += n
                        target_sites_filtered[key].add(site)
                        target_depth_filtered[key][site] = (
                                target_depth_filtered[key].get(site, 0) + n
                        )

    return {
        "mutations_all": mutations_all,
        "mutations_filtered": mutations_filtered,

        "sites_all": {
            k: len(v)
            for k, v in sites_all.items()
        },
        "sites_filtered": {
            k: len(v)
            for k, v in sites_filtered.items()
        },

        "target_events_all": target_events_all,
        "target_events_filtered": target_events_filtered,

        "target_sites_all": {
            k: len(v)
            for k, v in target_sites_all.items()
        },
        "target_sites_filtered": {
            k: len(v)
            for k, v in target_sites_filtered.items()
        },

        "target_depth_all": target_depth_all,
        "target_depth_filtered": target_depth_filtered,

        "covered_positions": len(covered_positions),
        "matrix_records": matrix_records,
        "total_coverage": total_coverage,
    }


# ======================================================================
# TIER COUNTS
# ======================================================================

def make_tiers(target_depth):
    data = {}

    for target in TARGETS:
        values = target_depth[target].values()

        for name, low, high in TIERS:
            data[f"{target} ({name} events)"] = sum(
                1
                for n in values
                if low <= n <= high
            )

    return data


# ======================================================================
# MAIN
# ======================================================================

def main():
    args = parse_args()

    sample_id = f"{args.cell}__{args.platform}__{args.sample}"
    suffix = f"{args.platform.lower()}_{args.cell.lower()}"

    base_out = Path(args.out_json).parent
    base_out.mkdir(parents=True, exist_ok=True)

    stem = Path(args.out_json).stem.replace("_mqc", "")

    master = Path(args.master_dir)
    master.mkdir(parents=True, exist_ok=True)

    # ------------------------------------------------------------------
    # SNP
    # ------------------------------------------------------------------

    no_snp_sites, has_snp_filter = load_non_snp_sites(args.bed_nosnp)

    filter_label = (
        "SNP-Filtered"
        if has_snp_filter
        else "Unfiltered / No SNP BED"
    )

    # ------------------------------------------------------------------
    # Parser QC + matrix
    # ------------------------------------------------------------------

    parser_qc = load_parser_qc(args.chunks_dir)

    matrix = analyse_matrix(
        args.bulk_matrix,
        no_snp_sites,
        has_snp_filter,
    )

    target_events = (
        matrix["target_events_filtered"]
        if has_snp_filter
        else matrix["target_events_all"]
    )

    target_sites = (
        matrix["target_sites_filtered"]
        if has_snp_filter
        else matrix["target_sites_all"]
    )

    target_depth = (
        matrix["target_depth_filtered"]
        if has_snp_filter
        else matrix["target_depth_all"]
    )

    target_c2t = target_events["C>T (+)"]
    target_g2a = target_events["G>A (-)"]

    target_c2t_sites = target_sites["C>T (+)"]
    target_g2a_sites = target_sites["G>A (-)"]

    total_target_events = target_c2t + target_g2a
    total_target_sites = target_c2t_sites + target_g2a_sites

    # ==================================================================
    # 1. General statistics
    # ==================================================================

    general = {
        "id": "bam_parsing_general_stats",
        "title": "BAM Parsing & Target Editing Summary",
        "section_name": "BAM Parsing — General",
        "description": (
            "Summary of BAM parsing, full coverage and strand-consistent "
            f"target C2U/C2T signal. Target-site status: {filter_label}."
        ),
        "plot_type": "generalstats",

        "pconfig": {
            "cell_line": {"title": "Sample Group"},
            "platform": {"title": "Platform"},
            "sample_type": {"title": "Sample"},
            "analysis_mode": {"title": "Mode"},
            "library_type": {"title": "Library"},

            "total_reads": {
                "title": "Reads",
                "min": 0,
                "format": "{:,.0f}",
            },
            "passed_reads": {
                "title": "Passed",
                "min": 0,
                "format": "{:,.0f}",
            },
            "covered_pos": {
                "title": "Unique Covered Sites",
                "min": 0,
                "format": "{:,.0f}",
            },
            "matrix_records": {
                "title": "Matrix Records",
                "min": 0,
                "format": "{:,.0f}",
            },
            "target_events": {
                "title": f"Target Events ({filter_label})",
                "min": 0,
                "format": "{:,.0f}",
            },
            "target_sites": {
                "title": f"Target Sites ({filter_label})",
                "min": 0,
                "format": "{:,.0f}",
            },
            "target_c2t": {
                "title": "C>T (+)",
                "min": 0,
                "format": "{:,.0f}",
            },
            "target_g2a": {
                "title": "G>A (-)",
                "min": 0,
                "format": "{:,.0f}",
            },
        },

        "data": {
            sample_id: {
                "cell_line": args.cell,
                "platform": args.platform,
                "sample_type": args.sample,
                "analysis_mode": args.analysis_mode,
                "library_type": args.library_type,

                "total_reads": parser_qc["total_reads"],
                "passed_reads": parser_qc["passed_reads"],

                "covered_pos": matrix["covered_positions"],
                "matrix_records": matrix["matrix_records"],

                "target_events": total_target_events,
                "target_sites": total_target_sites,

                "target_c2t": target_c2t,
                "target_g2a": target_g2a,
            }
        },
    }

    write_json(args.out_json, general)

    update_master(
        master / "bam_parsing_general_stats_mqc.json",
        general,
        sample_id,
        general["data"][sample_id],
        )

    # ==================================================================
    # 2. Parser / fragment QC
    # ==================================================================

    parser_table = {
        "id": "parsebam_fragment_qc",
        "title": "parseBAM Fragment & Coverage QC",
        "section_name": "BAM Parsing — Fragment QC",
        "description": (
            "Read/base retention and overlapping paired-end mate QC. "
            "Percentages are calculated after aggregating chunk counts."
        ),
        "plot_type": "table",

        "pconfig": {
            "id": "parsebam_fragment_qc_table",
            "title": "parseBAM Fragment QC",
        },

        "headers": {
            "raw_observations": {
                "title": "Raw observations",
                "format": "{:,.0f}",
            },
            "retained_observations": {
                "title": "Retained",
                "format": "{:,.0f}",
            },
            "full_reduction_pct": {
                "title": "Reduction %",
                "format": "{:.2f}",
            },
            "raw_callable": {
                "title": "Callable raw",
                "format": "{:,.0f}",
            },
            "retained_callable": {
                "title": "Callable retained",
                "format": "{:,.0f}",
            },
            "overlap_sites": {
                "title": "PE overlap sites",
                "format": "{:,.0f}",
            },
            "overlap_concordant": {
                "title": "Concordant",
                "format": "{:,.0f}",
            },
            "overlap_discordant": {
                "title": "Discordant",
                "format": "{:,.0f}",
            },
            "overlap_concordance_pct": {
                "title": "Concordance %",
                "format": "{:.3f}",
            },
        },

        "data": {
            sample_id: {
                k: parser_qc[k]
                for k in [
                    "raw_observations",
                    "retained_observations",
                    "full_reduction_pct",
                    "raw_callable",
                    "retained_callable",
                    "overlap_sites",
                    "overlap_concordant",
                    "overlap_discordant",
                    "overlap_concordance_pct",
                ]
            }
        },
    }

    local_parser = base_out / f"{stem}_parser_qc_mqc.json"
    write_json(local_parser, parser_table)

    update_master(
        master / "parsebam_fragment_qc_mqc.json",
        parser_table,
        sample_id,
        parser_table["data"][sample_id],
        )

    # ==================================================================
    # 3. DNA aligner-aware strand QC
    # ==================================================================

    has_dna_qc = (
                         parser_qc["DNA_source_plus_reads"]
                         + parser_qc["DNA_source_minus_reads"]
                         + parser_qc["DNA_source_missing"]
                         + parser_qc["DNA_source_invalid"]
                 ) > 0

    if has_dna_qc:
        dna_table = {
            "id": "parsebam_bwameth_qc",
            "title": "DNA Source-Strand QC",
            "section_name": "BAM Parsing — DNA Strand QC",
            "description": (
                "Aligner-aware DNA source-strand diagnostics. Source + / - is "
                "derived from bwa-meth YD, Bismark XG, or validated asTair-compatible "
                "BWA-MEM2 canonical SAM flags."
            ),
            "plot_type": "table",

            "pconfig": {
                "id": "parsebam_bwameth_qc_table",
                "title": "DNA Source-Strand QC",
            },

            "headers": {
                "DNA_source_plus_reads": {
                    "title": "Source +",
                    "format": "{:,.0f}",
                },
                "DNA_source_minus_reads": {
                    "title": "Source -",
                    "format": "{:,.0f}",
                },
                "DNA_source_missing": {
                    "title": "Source missing",
                    "format": "{:,.0f}",
                },
                "DNA_source_invalid": {
                    "title": "Source invalid",
                    "format": "{:,.0f}",
                },
                "YC_CT_reads": {
                    "title": "YC=CT",
                    "format": "{:,.0f}",
                },
                "YC_GA_reads": {
                    "title": "YC=GA",
                    "format": "{:,.0f}",
                },
                "YC_missing": {
                    "title": "YC missing",
                    "format": "{:,.0f}",
                },
            },

            "data": {
                sample_id: {
                    k: parser_qc[k]
                    for k in [
                        "DNA_source_plus_reads",
                        "DNA_source_minus_reads",
                        "DNA_source_missing",
                        "DNA_source_invalid",
                        "YC_CT_reads",
                        "YC_GA_reads",
                        "YC_missing",
                    ]
                }
            },
        }

        write_json(
            base_out / f"{stem}_bwameth_qc_mqc.json",
            dna_table,
            )

        update_master(
            master / "parsebam_bwameth_qc_mqc.json",
            dna_table,
            sample_id,
            dna_table["data"][sample_id],
            )

        # --------------------------------------------------------------
        # Consistent versus opposite C>T/G>A observations
        # --------------------------------------------------------------

        dna_events = {
            "id": "parsebam_dna_strand_events",
            "title": "DNA Strand-Specific C>T / G>A Observations",
            "section_name": "BAM Parsing — DNA C>T/G>A QC",
            "description": (
                "Fragment-collapsed C>T/G>A observations separated by "
                "DNA source strand. 'Opposite' is a descriptive "
                "orientation category and is not automatically interpreted "
                "as technical background."
            ),
            "plot_type": "bargraph",

            "pconfig": {
                "id": "parsebam_dna_strand_events_bar",
                "title": "Fragment-Collapsed C>T/G>A by DNA Source Strand",
                "ylab": "Observations",
                "stacking": "group",
            },

            "data": {
                sample_id: {
                    "+ C>T target": parser_qc["DNA_collapsed_plus_C2T"],
                    "+ G>A opposite": parser_qc[
                        "collapsed_f_G2A_opposite"
                    ],
                    "- C>T opposite": parser_qc[
                        "collapsed_r_C2T_opposite"
                    ],
                    "- G>A target": parser_qc["DNA_collapsed_minus_G2A"],
                }
            },
        }

        write_json(
            base_out / f"{stem}_dna_strand_events_mqc.json",
            dna_events,
            )

        update_master(
            master / "parsebam_dna_strand_events_mqc.json",
            dna_events,
            sample_id,
            dna_events["data"][sample_id],
            )

    # ==================================================================
    # 4. Full substitution spectrum — events
    # ==================================================================

    spectrum_source = (
        matrix["mutations_filtered"]
        if has_snp_filter
        else matrix["mutations_all"]
    )

    spectrum = {
        "id": "bulk_substitution_spectrum",
        "title": f"Bulk Substitution Spectrum ({filter_label})",
        "section_name": "Bulk — Substitution Spectrum",
        "description": (
            "Observed non-reference base counts across the full coverage "
            "matrix. These classes are substitutions/mismatches and are "
            "not automatically interpreted as biological modifications."
        ),
        "plot_type": "bargraph",

        "pconfig": {
            "id": "bulk_substitution_spectrum_bar",
            "title": "Full Substitution Spectrum",
            "ylab": "Observed Alternate Bases",
            "stacking": "group",
        },

        "data": {
            sample_id: spectrum_source
        },
    }

    write_json(
        base_out / f"{stem}_substitution_spectrum_mqc.json",
        spectrum,
        )

    update_master(
        master / "bulk_substitution_spectrum_mqc.json",
        spectrum,
        sample_id,
        spectrum_source,
        )

    # ==================================================================
    # 5. Full substitution spectrum — unique sites
    # ==================================================================

    site_source = (
        matrix["sites_filtered"]
        if has_snp_filter
        else matrix["sites_all"]
    )

    site_spectrum = {
        "id": "bulk_substitution_sites",
        "title": f"Bulk Unique Substitution Sites ({filter_label})",
        "section_name": "Bulk — Unique Substitution Sites",
        "description": (
            "Number of unique genomic coordinates containing each "
            "observed substitution class."
        ),
        "plot_type": "bargraph",

        "pconfig": {
            "id": "bulk_substitution_sites_bar",
            "title": "Unique Sites by Substitution Class",
            "ylab": "Unique Genomic Sites",
            "stacking": "group",
        },

        "data": {
            sample_id: site_source
        },
    }

    write_json(
        base_out / f"{stem}_substitution_sites_mqc.json",
        site_spectrum,
        )

    update_master(
        master / "bulk_substitution_sites_mqc.json",
        site_spectrum,
        sample_id,
        site_source,
        )

    # ==================================================================
    # 6. Target strand-consistent editing
    # ==================================================================

    target_plot = {
        "id": "bulk_target_editing",
        "title": f"Strand-Consistent Target Editing ({filter_label})",
        "section_name": "Bulk — Target C2U/C2T",
        "description": (
            "Target signal only: + / reference C / observed T and "
            "- / reference G / observed A."
        ),
        "plot_type": "bargraph",

        "pconfig": {
            "id": "bulk_target_editing_bar",
            "title": "Target Editing Events",
            "ylab": "Fragment-Collapsed Events",
            "stacking": "group",
        },

        "data": {
            sample_id: {
                "C>T (+)": target_c2t,
                "G>A (-)": target_g2a,
            }
        },
    }

    write_json(
        base_out / f"{stem}_target_editing_mqc.json",
        target_plot,
        )

    update_master(
        master / "bulk_target_editing_mqc.json",
        target_plot,
        sample_id,
        target_plot["data"][sample_id],
        )

    # ==================================================================
    # 7. Target unique sites
    # ==================================================================

    target_sites_plot = {
        "id": "bulk_target_editing_sites",
        "title": f"Target Editing Sites ({filter_label})",
        "section_name": "Bulk — Target C2U/C2T Sites",
        "description": (
            "Unique genomic sites containing strand-consistent target "
            "C>T (+) or G>A (-) observations."
        ),
        "plot_type": "bargraph",

        "pconfig": {
            "id": "bulk_target_editing_sites_bar",
            "title": "Target Editing Sites",
            "ylab": "Unique Genomic Sites",
            "stacking": "group",
        },

        "data": {
            sample_id: {
                "C>T (+)": target_c2t_sites,
                "G>A (-)": target_g2a_sites,
            }
        },
    }

    write_json(
        base_out / f"{stem}_target_sites_mqc.json",
        target_sites_plot,
        )

    update_master(
        master / "bulk_target_editing_sites_mqc.json",
        target_sites_plot,
        sample_id,
        target_sites_plot["data"][sample_id],
        )

    # ==================================================================
    # 8. Target depth tiers
    # ==================================================================

    tier_data = make_tiers(target_depth)

    tiers = {
        "id": "bulk_target_depth_tiers",
        "title": f"Target Editing Depth Tiers ({filter_label})",
        "section_name": "Bulk — Target Editing Depth",
        "description": (
            "Distribution of strand-consistent target sites according "
            "to the number of fragment-collapsed alternate observations."
        ),
        "plot_type": "bargraph",

        "pconfig": {
            "id": "bulk_target_depth_tiers_bar",
            "title": "Target Sites by Event Depth",
            "ylab": "Unique Genomic Sites",
            "stacking": "normal",
        },

        "data": {
            sample_id: tier_data
        },
    }

    write_json(
        base_out / f"{stem}_target_depth_tiers_mqc.json",
        tiers,
        )

    update_master(
        master / "bulk_target_depth_tiers_mqc.json",
        tiers,
        sample_id,
        tier_data,
        )

    # ==================================================================
    # Console
    # ==================================================================

    print("=" * 80)
    print("MultiQC data generation complete")
    print("=" * 80)

    print(f"Sample:                       {sample_id}")
    print(f"Parser QC files:              {parser_qc['_files_found']:,}")
    print(f"SNP status:                   {filter_label}")

    print()
    print("FULL MATRIX:")
    print(f"  Matrix records:             {matrix['matrix_records']:,}")
    print(f"  Unique covered positions:   {matrix['covered_positions']:,}")
    print(f"  Total retained coverage:    {matrix['total_coverage']:,}")

    print()
    print("TARGET SIGNAL:")
    print(f"  C>T (+) events:             {target_c2t:,}")
    print(f"  G>A (-) events:             {target_g2a:,}")
    print(f"  Total target events:        {total_target_events:,}")
    print(f"  C>T (+) sites:              {target_c2t_sites:,}")
    print(f"  G>A (-) sites:              {target_g2a_sites:,}")
    print(f"  Total target sites:         {total_target_sites:,}")

    print()
    print("PARSER QC:")
    print(f"  Raw observations:           {parser_qc['raw_observations']:,}")
    print(f"  Retained observations:      {parser_qc['retained_observations']:,}")
    print(f"  PE overlap sites:           {parser_qc['overlap_sites']:,}")
    print(
        f"  PE concordance:             "
        f"{parser_qc['overlap_concordance_pct']:.4f}%"
    )

    print()
    print(f"[✓] Master MultiQC inputs: {master}")


if __name__ == "__main__":
    main()
```
