## Supplementary material for "Enhanced Tet-assisted Pyridine Borane Sequencing enables quantitative 5-methylcytosine profiling in DNA and RNA": SI_RNA-TAPS_pipeline: prepare_coverage_and_dss.py

```
#!/usr/bin/env python3
# Created by Serhiy Voychuk (svoychuk@hotmail.com), Dr. Pascal Giehr group, LMU, Munchen, 2026
"""Normalize NH bulk matrices with external sort, reconcile ALL, then export DSS.

Does not assume identical-coordinate records represent disjoint molecules: this
is a conservation/normalization repair, not proof of biological independence.
Never modifies original inputs. Requires POSIX sort and Python 3.8+.
"""
import argparse, collections, csv, gzip, json, os, shutil, subprocess, sys, tempfile
from pathlib import Path
sys.path.insert(0,str(Path(__file__).resolve().parents[2]/"utils"))
from dss_writer import DSSWriter,sha256

COLS = ['chr','pos','A','C','G','T','N','coverage','strand','cell_id','ref_base']
BASES = ['A','C','G','T','N']
COUNTS = BASES + ['coverage']

def die(s): raise RuntimeError(s)

def cmd_sort(src, dest, tmpdir):
    subprocess.run(['sort','-T',str(tmpdir),'-S','1G','-t','\t',
                    '-k1,1','-k2,2n','-k3,3','-k4,4','-k5,5',str(src),'-o',str(dest)],
                   check=True,env={**os.environ,'LC_ALL':'C'})

def verify_row(row, path):
    if len(row)!=len(COLS):die(f'{path}: bad column count {len(row)}: {row[:3]}')
    if not row[0] or int(row[1])<1:die(f'{path}: invalid coordinate {row[:2]}')
    nums=[int(x) for x in row[2:8]]
    if min(nums)<0 or sum(nums[:5])!=nums[5]:die(f'{path}: counts do not reconcile: {row[:8]}')
    return nums

def normalize(inp, out, work, reference):
    """Convert bulk to sorted full-key rows; sum identical keys and record conflicts."""
    raw=work/'raw.tsv'; sortedp=work/'sorted.tsv'
    audit=collections.Counter()
    with gzip.open(inp,'rt',newline='') as source,raw.open('w',newline='') as target:
        reader=csv.reader(source,delimiter='\t'); header=next(reader,None)
        if header!=COLS:die(f'Invalid header: {inp}: {header}')
        for row in reader:
            values=verify_row(row,inp)
            key=[row[0],row[1],row[8],row[9],row[10]]
            target.write('\t'.join(key+[str(x) for x in values])+'\n')
            audit['input_rows']+=1
            audit['input_total_coverage']+=values[5]
    cmd_sort(raw,sortedp,work)
    with sortedp.open() as source,gzip.open(out,'wt',compresslevel=3,newline='') as target:
        writer=csv.writer(target,delimiter='\t',lineterminator='\n');writer.writerow(COLS)
        prev=None; acc=None; last_position=None; metadata=None
        def emit():
            if prev is None:return
            ch,pos,strand,cell,ref=prev
            writer.writerow([ch,pos,*acc,strand,cell,ref]);audit['output_rows']+=1
            audit['output_total_coverage']+=acc[5]
        for line in source:
            f=line.rstrip('\n').split('\t')
            key=(f[0],int(f[1]),f[2],f[3],f[4]);vals=list(map(int,f[5:]))
            if key!=prev:
                emit()
                pos_key=(key[0],key[1])
                if pos_key==last_position and key[2:]!=metadata:
                    audit['same_position_different_metadata']+=1
                    if reference=='RefTranscriptome':
                        die(f'Conflicting metadata for same transcript position {pos_key}: {metadata} vs {key[2:]}')
                last_position=pos_key;metadata=key[2:]
                prev=key;acc=vals
            else:
                acc=[a+b for a,b in zip(acc,vals)];audit['duplicate_extra_rows']+=1
        emit()
    if audit['input_total_coverage']!=audit['output_total_coverage']:
        die('Coverage conservation failed during normalization: '+str(inp))
    raw.unlink();sortedp.unlink()
    return dict(audit)

def merge(nh1,nhgt1,out,work,reference):
    raw=work/'merge.raw';sortedp=work/'merge.sorted'
    with raw.open('w') as dst:
        for path in (nh1,nhgt1):
            with gzip.open(path,'rt') as src:
                r=csv.DictReader(src,delimiter='\t')
                if r.fieldnames!=COLS:die(f'Invalid header {path}')
                for row in r:
                    key=[row['chr'],row['pos'],row['strand'],row['cell_id'],row['ref_base']]
                    dst.write('\t'.join(key+[row[c] for c in COUNTS])+'\n')
    cmd_sort(raw,sortedp,work)
    with sortedp.open() as src,gzip.open(out,'wt',compresslevel=3,newline='') as dst:
        w=csv.writer(dst,delimiter='\t',lineterminator='\n');w.writerow(COLS)
        prev=None;acc=None;last_position=None;metadata=None
        def flush():
            if prev is not None:
                ch,pos,strand,cell,ref=prev;w.writerow([ch,pos,*acc,strand,cell,ref])
        for line in src:
            f=line.rstrip('\n').split('\t');key=(f[0],int(f[1]),f[2],f[3],f[4]);v=list(map(int,f[5:]))
            if key!=prev:
                flush()
                poskey=key[:2]
                if reference=='RefTranscriptome' and poskey==last_position and key[2:]!=metadata:
                    die(f'Metadata conflict in merged ALL at {poskey}')
                last_position=poskey;metadata=key[2:];prev=key;acc=v
            else:acc=[a+b for a,b in zip(acc,v)]
        flush()
    raw.unlink();sortedp.unlink()

def dss(bulk,out,extended,reference,seq_type='RNA',chemistry='UT'):
    """Append analytical counts while exporting both DSS formats in one pass."""
    temp=bulk.with_name(bulk.name+'.partial')
    with gzip.open(bulk,'rt') as src,gzip.open(temp,'wt',compresslevel=3,newline='') as dst,DSSWriter(out,extended) as writer:
        r=csv.DictReader(src,delimiter='\t')
        if r.fieldnames!=COLS:die('Invalid raw matrix header: '+str(bulk))
        w=csv.DictWriter(dst,fieldnames=COLS+['informative_coverage','target_count'],delimiter='\t',lineterminator='\n');w.writeheader()
        for z in r:
            rb,st=z['ref_base'],z['strand'];n=x=0
            if rb=='C' and st=='+':n=int(z['C'])+int(z['T']);x=int(z['T'])
            elif reference=='RefGenome' and rb=='G' and st=='-':n=int(z['G'])+int(z['A']);x=int(z['A'])
            if seq_type=='DNA' and chemistry=='BS':x=n-x
            if z['cell_id']!='BULK':die('Standard DSS requires BULK input')
            z.update(informative_coverage=n,target_count=x);w.writerow(z)
            if n:writer.write(z['chr'],z['pos'],st,z['cell_id'],rb,n,x)
    os.replace(temp,bulk)
    return writer.rows

def compare_bulk(a,b):
    """Compare by exact rows, after canonical normalization of both sources."""
    with gzip.open(a,'rt') as ia,gzip.open(b,'rt') as ib:
        for num,(ra,rb) in enumerate(__import__('itertools').zip_longest(ia,ib),1):
            if ra!=rb:return {'equal':False,'first_different_line':num,'expected':(ra or '')[:150].strip(),'observed':(rb or '')[:150].strip()}
    return {'equal':True}

def main():
    p=argparse.ArgumentParser(description=__doc__)
    p.add_argument('--indir',required=True);p.add_argument('--outdir',required=True)
    p.add_argument('--sample',required=True)
    p.add_argument('--reference',choices=['RefTranscriptome','RefGenome'],required=True)
    p.add_argument('--compare-original-all',action='store_true')
    p.add_argument('--seq-type',choices=['RNA','DNA'],default='RNA');p.add_argument('--chemistry',default='UT')
    p.add_argument('--reference-fasta',type=Path)
    a=p.parse_args();base=Path(a.indir).resolve();out=Path(a.outdir).resolve()
    if out==base:die('outdir must differ from indir: originals must not be overwritten')
    out.mkdir(parents=True,exist_ok=True)
    if a.seq_type=='DNA' and (a.chemistry not in ('BS','TAPS') or a.reference!='RefGenome'):die('DNA requires BS/TAPS and genome reference')
    if a.seq_type=='DNA':
        with tempfile.TemporaryDirectory(dir=out) as td:
            target=out/f'{a.sample}_bulk_matrix.tsv.gz'
            audit=normalize(base/target.name,target,Path(td),a.reference)
            n=dss(target,out/f'{a.sample}_DSS.tsv.gz',out/f'{a.sample}_extended_DSS.tsv.gz',a.reference,a.seq_type,a.chemistry)
            (out/f'{a.sample}.finalize_audit.json').write_text(json.dumps({'ALL':audit,'ALL_dss_sites':n},indent=2))
        return
    for cl in ('NH1','NHgt1'):
        path=base/f'{a.sample}_{cl}_bulk_matrix.tsv.gz'
        if not path.is_file():die(f'Missing input {path}')
    with tempfile.TemporaryDirectory(prefix='bulk_finalize_',dir=out) as d:
        work=Path(d);report={'sample':a.sample,'reference':a.reference,'original_directory':str(base),'normalized_directory':str(out),'classes':{}}
        for cl in ('NH1','NHgt1'):
            src=base/f'{a.sample}_{cl}_bulk_matrix.tsv.gz';target=out/src.name
            report['classes'][cl]=normalize(src,target,work,a.reference)
            print(f'[NORMALIZE] {cl} {report["classes"][cl]}',flush=True)
        target=out/f'{a.sample}_bulk_matrix.tsv.gz'
        merge(out/f'{a.sample}_NH1_bulk_matrix.tsv.gz',out/f'{a.sample}_NHgt1_bulk_matrix.tsv.gz',target,work,a.reference)
        if a.compare_original_all:
            original=base/target.name
            if not original.is_file():die('Cannot compare: original ALL missing: '+str(original))
            canonical=work/'old_all.tsv.gz'
            report['original_ALL_normalization']=normalize(original,canonical,work,a.reference)
            report['original_ALL_vs_rebuilt_ALL']=compare_bulk(target,canonical)
            if not report['original_ALL_vs_rebuilt_ALL']['equal']:
                (out/f'{a.sample}.finalize_audit.json').write_text(json.dumps(report,indent=2))
                die('Original ALL differs from recalculated NH1+NHgt1! Investigate provenance; outputs in separate dir.')
        for cl in ('NH1','NHgt1','ALL'):
            bulk=target if cl=='ALL' else out/f'{a.sample}_{cl}_bulk_matrix.tsv.gz'
            dst=out/(f'{a.sample}_DSS.tsv.gz' if cl=='ALL' else f'{a.sample}_{cl}_DSS.tsv.gz')
            report[cl+'_dss_sites']=dss(bulk,dst,out/(dst.name.replace('_DSS.tsv.gz','_extended_DSS.tsv.gz')),a.reference,a.seq_type,a.chemistry)
        (out/f'{a.sample}.finalize_audit.json').write_text(json.dumps(report,indent=2))
        print('[SUCCESS]',json.dumps(report,indent=2))

if __name__=='__main__':
    try:main()
    except (RuntimeError,ValueError,OSError,subprocess.CalledProcessError) as exc:
        print('[ERROR]',exc,file=sys.stderr);sys.exit(2)
```
