## Supplementary material for "Enhanced Tet-assisted Pyridine Borane Sequencing enables quantitative 5-methylcytosine profiling in DNA and RNA": SI_RNA-TAPS_pipeline: split_primary_nh.py

```
#!/usr/bin/env python3
# Created by Serhiy Voychuk (svoychuk@hotmail.com), Dr. Pascal Giehr group, LMU, Munchen, 2026
"""Temporary NH partition for reusing legacy parser unchanged; not duplicate removal."""
import argparse, json
from pathlib import Path
import pysam
p=argparse.ArgumentParser(); p.add_argument('--bam',required=True);p.add_argument('--out-prefix',required=True);a=p.parse_args()
prefix=Path(a.out_prefix);prefix.parent.mkdir(parents=True,exist_ok=True)
paths={k:str(prefix)+f'_{k}.bam' for k in ('NH1','NHgt1')}
counts={'NH1':0,'NHgt1':0,'missing_NH':0,'non_primary':0}
with pysam.AlignmentFile(a.bam,'rb') as src:
    with pysam.AlignmentFile(paths['NH1'],'wb',template=src) as one, pysam.AlignmentFile(paths['NHgt1'],'wb',template=src) as many:
        for rec in src.fetch(until_eof=True):
            if rec.is_unmapped or rec.is_secondary or rec.is_supplementary:
                counts['non_primary']+=1;continue
            try: nh=rec.get_tag('NH')
            except KeyError: counts['missing_NH']+=1;continue
            if nh==1: one.write(rec);counts['NH1']+=1
            elif nh>1: many.write(rec);counts['NHgt1']+=1
            else: counts['missing_NH']+=1
for path in paths.values():pysam.index(path)
Path(str(prefix)+'_nh_audit.json').write_text(json.dumps(counts,indent=2)+'\n')
print(json.dumps(counts))
if counts['missing_NH'] or counts['non_primary']:raise SystemExit('ERROR: Unexpected BAM records; see NH audit')
```
