## Supplementary material for "Enhanced Tet-assisted Pyridine Borane Sequencing enables quantitative 5-methylcytosine profiling in DNA and RNA": SI_RNA-TAPS_pipeline: fastqc_and_fix.sh

```
#!/bin/bash
# Created by Serhiy Voychuk (svoychuk@hotmail.com), Dr. Pascal Giehr group, LMU, Munchen, 2026
#SBATCH --job-name=ModTrace_QC
#SBATCH --mem=32G
#SBATCH --cpus-per-task=8

if [[ "${1:-}" == --help || "${1:-}" == -h ]];then
  cat <<'WORKER_HELP'
ModTrace — FASTQ QC and repair
====================================

USAGE
  bash qc/fastqc_and_fix.sh --help
  bash qc/fastqc_and_fix.sh --sample NAME --fastq-dir DIR --r1-mask GLOB --r2-mask GLOB --out DIR [--threads N]

INPUT CONTRACT (environment variables)
  SAMPLE FASTQ_DIR WORK_DIR R1_MASK R2_MASK
  All input/output paths are supplied by the caller; no hard-coded user directories.

OUTPUT
  ${WORK_DIR}/${SAMPLE}_R1.fastq.gz and R2; QC reports

REQUIREMENTS
  fastqc fastp gzip
  Run in a prepared environment (or use CONFIG stage-specific *_ENV via master).

EXAMPLE
  bash qc/fastqc_and_fix.sh --help
WORKER_HELP
  exit 0
fi
# Optional standalone CLI; flags override inherited values. Existing algorithm unchanged.
while (($#)); do
  case "$1" in
    --sample|--fastq-dir|--out|--r1-mask|--r2-mask|--threads|--log-dir)
      (($#>=2)) || { echo "Missing value for $1" >&2;exit 2; }
      case "$1" in
       --sample) SAMPLE="$2";; --fastq-dir) FASTQ_DIR="$2";;
       --out) WORK_DIR="$2";; --r1-mask) R1_MASK="$2";;
       --r2-mask) R2_MASK="$2";; --threads) SLURM_CPUS_PER_TASK="$2";;
       --log-dir) LOG_DIR="$2";;
      esac;shift 2;;
    *) echo "Unknown argument: $1" >&2;exit 2;;
  esac
done
set -euo pipefail

trap 'echo "!!! SCRIPT FAILED at line $LINENO" >&2; exit 1' ERR

command -v fastqc >/dev/null || { echo "ERROR: fastqc not installed in active environment" >&2; exit 127; }
command -v fastp >/dev/null || echo "NOTE: fastp unavailable; required if repair is needed" >&2

: "${SAMPLE:?SAMPLE not set}"
: "${FASTQ_DIR:?FASTQ_DIR not set}"
: "${WORK_DIR:?WORK_DIR not set}"
: "${R1_MASK:?R1_MASK not set}"
: "${R2_MASK:?R2_MASK not set}"

mkdir -p "$WORK_DIR"
QC_DIR="$WORK_DIR/QC"
mkdir -p "$QC_DIR"

echo "Starting validation for Sample ${SAMPLE} at $(date)"

# 1. Locate input files using configured glob patterns
R1_files=( ${FASTQ_DIR}/${R1_MASK} )
R2_files=( ${FASTQ_DIR}/${R2_MASK} )

R1_RAW="${R1_files[0]}"
R2_RAW="${R2_files[0]}"

if [ -z "$R1_RAW" ] || [ ! -f "$R1_RAW" ]; then
    echo "!!! CRITICAL: No R1 file found for pattern: ${FASTQ_DIR}/${R1_MASK}"
    exit 1
fi

if [ -z "$R2_RAW" ] || [ ! -f "$R2_RAW" ]; then
    echo "!!! CRITICAL: No R2 file found for pattern: ${FASTQ_DIR}/${R2_MASK}"
    exit 1
fi

echo "------------------------------------------------"
echo "Processing R1: $(basename "$R1_RAW")"
echo "Processing R2: $(basename "$R2_RAW")"

NEED_FIX=false

# 2. Check gzip integrity and FASTQ structure
if ! gzip -t "$R1_RAW" || ! gzip -t "$R2_RAW"; then
    echo "CRITICAL: gzip corruption detected → marking for repair"
    NEED_FIX=true
else
    echo "Counting lines..."
    R1_LINES=$(zcat "$R1_RAW" | wc -l)
    R2_LINES=$(zcat "$R2_RAW" | wc -l)
    echo "R1 lines: $R1_LINES | R2 lines: $R2_LINES"

    if [ $((R1_LINES % 4)) -ne 0 ] || [ $((R2_LINES % 4)) -ne 0 ] || [ "$R1_LINES" -ne "$R2_LINES" ]; then
        echo "CRITICAL: FASTQ structure mismatch → marking for repair"
        NEED_FIX=true
    fi
fi

R1_READY="$WORK_DIR/${SAMPLE}_R1.fastq.gz"
R2_READY="$WORK_DIR/${SAMPLE}_R2.fastq.gz"

# 3. Repair if necessary
if [ "$NEED_FIX" = true ]; then
    R1_FIXED="$WORK_DIR/${SAMPLE}_R1_fixed.fastq.gz"
    R2_FIXED="$WORK_DIR/${SAMPLE}_R2_fixed.fastq.gz"

    echo "Running fastp repair..."
    fastp -i "$R1_RAW" -I "$R2_RAW" \
          -o "$R1_FIXED" -O "$R2_FIXED" \
          --disable_quality_filtering \
          --disable_length_filtering \
          --disable_adapter_trimming \
          --thread "${SLURM_CPUS_PER_TASK:-8}" \
          -j "$WORK_DIR/${SAMPLE}_fastp.json" \
          -h "$WORK_DIR/${SAMPLE}_fastp.html" || {
        echo "!!! fastp repair FAILED"
        exit 1
    }

    if [ ! -s "$R1_FIXED" ] || [ ! -s "$R2_FIXED" ]; then
        echo "!!! CRITICAL: Fix FAILED — empty output"
        exit 1
    fi

    mv -f "$R1_FIXED" "$R1_READY"
    mv -f "$R2_FIXED" "$R2_READY"
    echo "Fix OK."
else
    echo "Data healthy → creating symlinks"
    ln -sf "$R1_RAW" "$R1_READY"
    ln -sf "$R2_RAW" "$R2_READY"
fi

sleep 3

if [ ! -e "$R1_READY" ] || [ ! -e "$R2_READY" ]; then
    echo "!!! CRITICAL: ready files do not exist after creation"
    exit 1
fi

echo "Ready files OK in $WORK_DIR"

# 4. Run FastQC on validated files
echo "------------------------------------------------"
echo "Running FastQC for ${SAMPLE}..."
fastqc -t "${SLURM_CPUS_PER_TASK:-8}" --outdir "$QC_DIR" "$R1_READY" "$R2_READY"

echo "Validation and FastQC completed for ${SAMPLE} at $(date)"
```
