## Supplementary material for "Enhanced Tet-assisted Pyridine Borane Sequencing enables quantitative 5-methylcytosine profiling in DNA and RNA": SI_RNA-TAPS_pipeline: run_fastqc.sh

```
#!/bin/bash
# Created by Serhiy Voychuk (svoychuk@hotmail.com), Dr. Pascal Giehr group, LMU, Munchen, 2026
#SBATCH --job-name=ModTrace_QC
#SBATCH --mem=4G
#SBATCH --cpus-per-task=2

if [[ "${1:-}" == --help || "${1:-}" == -h ]];then
  cat <<'WORKER_HELP'
ModTrace — FastQC SLURM starter
=====================================

USAGE
  bash qc/run_fastqc.sh --help
  bash qc/run_fastqc.sh --sample NAME --fastq-dir DIR --r1-mask GLOB --r2-mask GLOB --out DIR --worker FILE --log-dir DIR

INPUT CONTRACT (environment variables)
  SAMPLE FASTQ_DIR WORK_DIR R1_MASK R2_MASK SCRIPT LOG_DIR
  All input/output paths are supplied by the caller; no hard-coded user directories.

OUTPUT
  Worker job status and QC logs

REQUIREMENTS
  sbatch
  Run in a prepared environment (or use CONFIG stage-specific *_ENV via master).

EXAMPLE
  bash qc/run_fastqc.sh --help
WORKER_HELP
  exit 0
fi
# Standalone argument adapter for the existing SLURM worker.
while (($#));do
 case "$1" in
 --sample|--fastq-dir|--out|--r1-mask|--r2-mask|--worker|--log-dir)
  (($#>=2)) || { echo "Missing value for $1" >&2;exit 2; }
  case "$1" in
   --sample)SAMPLE="$2";;--fastq-dir)FASTQ_DIR="$2";;--out)WORK_DIR="$2";;
   --r1-mask)R1_MASK="$2";;--r2-mask)R2_MASK="$2";;
   --worker)SCRIPT="$2";;--log-dir)LOG_DIR="$2";;
  esac;shift 2;;
 *)echo "Unknown argument: $1" >&2;exit 2;;
 esac
done
set -eo pipefail

mkdir -p "${LOG_DIR:?LOG_DIR required}"

echo "Submitting FastQC & Fix job for sample: ${SAMPLE}"
echo "Using R1 mask: ${R1_MASK}"
echo "Using R2 mask: ${R2_MASK}"

# Submit the child job and wait for completion, forwarding all input masks
sbatch --wait \
       --job-name="fastqc_${SAMPLE}" \
       --output="${LOG_DIR:?LOG_DIR required}/%j_fastqc_${SAMPLE}.out" \
       --error="${LOG_DIR:?LOG_DIR required}/%j_fastqc_${SAMPLE}.err" \
       --export=ALL,SAMPLE="$SAMPLE",FASTQ_DIR="$FASTQ_DIR",WORK_DIR="$WORK_DIR",R1_MASK="$R1_MASK",R2_MASK="$R2_MASK" \
       "$SCRIPT"

echo "FastQC & Fix completed successfully for sample: ${SAMPLE} at $(date)"
```
