## Supplementary material for "Enhanced Tet-assisted Pyridine Borane Sequencing enables quantitative 5-methylcytosine profiling in DNA and RNA": SI_RNA-TAPS_pipeline: build_report.py

```
#!/usr/bin/env python3
# Created by Serhiy Voychuk (svoychuk@hotmail.com), Dr. Pascal Giehr group, LMU, Munchen, 2026
"""ModTrace: self-contained scientific run report (stdlib only).
Read existing canonical worker artifacts; never re-compute biological calls.
"""
import argparse
import csv
import datetime as dt
import gzip
import html
import json
import os
import re
import tempfile
import zipfile
from collections import Counter
from stage_summary import comparison, identity
from pathlib import Path

MAX_PLOT_SITES = 12000
MAX_TABLE_SITES = 12000
STAGES = ('QC','trimmed','STAR','FilterBAM','LibraryQC','ParseBAM','FindEdits')

def read_json(path):
    try:
        if path.is_file():
            return json.loads(path.read_text(encoding='utf-8'))
    except (ValueError, OSError, UnicodeError):
        return {'_read_error': str(path)}
    return None

def read_text(path):
    try: return path.read_text(encoding='utf-8',errors='replace') if path.is_file() else ''
    except OSError: return ''

def lines_tsv(path, limit=None):
    if not path.is_file(): return [],0
    opener = gzip.open if path.suffix == '.gz' else open
    rows=[]; total=0
    try:
        with opener(path,'rt',encoding='utf-8',errors='replace',newline='') as handle:
            reader=csv.DictReader(handle,delimiter='\t')
            for row in reader:
                total+=1
                if limit is None or len(rows)<limit:rows.append(row)
    except (OSError,UnicodeError,EOFError,csv.Error):return [],-1
    return rows,total

def num(v):
    try:
        x=float(v)
        return x if x==x and abs(x)!=float('inf') else None
    except (ValueError,TypeError): return None

def valint(v):
    n=num(v)
    return int(n) if n is not None else None

def config_snapshot(path):
    if not path or not path.is_file(): return {'present':False,'name':None,'parameters':{}}
    entries={}
    # Parse only literal assignment fragments; never source the config.
    # Preserve semicolons within quoted strings and escaped characters.
    def fragments(line):
        quote=None; escaped=False; start=0
        for i,ch in enumerate(line):
            if escaped:
                escaped=False;continue
            if ch=="\\" and quote!="'":
                escaped=True;continue
            if quote:
                if ch==quote:quote=None
            elif ch in ("'",'"'):quote=ch
            elif ch=='#' and (i==0 or line[i-1].isspace()):
                yield line[start:i];return
            elif ch==';':
                yield line[start:i];start=i+1
        yield line[start:]
    for line in (part for line in read_text(path).splitlines() for part in fragments(line)):
        if re.match(r'^\s*(#|$)',line):continue
        m=re.match(r'^\s*([A-Z][A-Z0-9_]*)=(.*)$',line)
        if not m: continue
        key,value=m.groups()
        if re.search('SECRET|PASSWORD|TOKEN|CREDENTIAL|PRIVATE|API_KEY|AUTH|COOKIE',key,re.I):continue
        if key in ('ENV_SETTINGS_FILE','PROJECT_ROOT','BASE','REPORT_SCRIPT','REF_FASTA','ANNOTATION_GFF','ALIGN_INDEX','WORK_DIR','R1_MASK_TEMPLATE','R2_MASK_TEMPLATE','EXECUTION_BACKEND','SEQ_TYPE','REFERENCE','REFERENCE_TYPE','ALIGNER','LIBRARY_TYPE','MAX_PARALLEL_JOBS','REMOVE_DUPLICATES','FILTER_TYPE','MIN_BQ','MIN_MAPQ','MIN_DEPTH','FDR_PERM','FDR_STRICT','DELTA_PERM','DELTA_STRICT','STAR_TRANSCRIPTOME_PROJECTION','TRIM_R1_5P','TRIM_R2_5P','TRIM_R1_3P','TRIM_R2_3P','TRIM_ADAPTER_MODE','QC_THREADS','TRIM_THREADS','ALIGN_THREADS','PARSE_THREADS','THREADS','CHROMOSOMES_CSV'):
            entries[key]=value.strip().strip('"\'')
    return {'present':True,'name':path.name,'parameters':entries}

def star_metrics(path):
    result={}
    for line in read_text(path).splitlines():
        if '|' not in line:continue
        key,value=(x.strip() for x in line.split('|',1))
        if key in ('Number of input reads','Uniquely mapped reads number','Uniquely mapped reads %','Number of reads mapped to multiple loci','% of reads mapped to multiple loci','Number of reads mapped to too many loci','% of reads mapped to too many loci','% of reads unmapped: too many mismatches','% of reads unmapped: too short','% of reads unmapped: other','Average input read length'):
            result[key]=num(value.rstrip('%'))
    return result

def fastqc_modules(sample_dir):
    result={}
    for mate in ('R1','R2'):
        z=sample_dir/'QC'/f'{sample_dir.name}_{mate}_fastqc.zip'
        try:
            with zipfile.ZipFile(z) as archive:
                member=next((n for n in archive.namelist() if n.endswith('/summary.txt')),None)
                if member:
                    status={}
                    for line in archive.read(member).decode('utf-8','replace').splitlines():
                        cells=line.split('\t')
                        if len(cells)>1:status[cells[1]]=cells[0]
                    result[mate]=status
        except (OSError,zipfile.BadZipFile,StopIteration):pass
    return result

def trim_metrics(sample_dir):
    result={}
    t=sample_dir/'trimmed'
    for mate in ('R1','R2'):
        f=t/f'{sample_dir.name}_{mate}.fastq.gz_trimming_report.json'
        data=read_json(f)
        if data is not None:result[mate]=data
    return result

def sample_metrics(sdir,root):
    name=sdir.name
    parsed=sdir/'ParseBAM'
    lib=read_json(sdir/'LibraryQC'/f'{name}.library_precheck.json')
    dedup=read_json(sdir/'FilterBAM'/f'{name}.filtered.dedup.bam.qc.json')
    validation=read_json(parsed/f'{name}.matrix_validation.json')
    audit=read_json(parsed/f'{name}.finalize_audit.json')
    marker=read_json(parsed/f'{name}.canonical_ready.json')
    summary=read_json(parsed/f'{name}.report_summary.json')
    if summary and 'classes' in summary:
        try:
            if summary['sample']!=name:raise ValueError('wrong sample')
            for cls,v in summary['classes'].items():
                prefix='' if cls=='ALL' else cls+'_'
                if identity(parsed/f'{name}_{prefix}bulk_matrix.tsv.gz')!=v['input']:raise ValueError('stale matrix')
            if identity(summary['reference_input']['path'])!=summary['reference_input']:raise ValueError('stale reference')
            if 'native' in summary and identity(summary['native']['input']['path'])!=summary['native']['input']:raise ValueError('stale native CX')
        except (OSError,ValueError,KeyError):summary={'_read_error':'stale or inaccessible summary inputs'}
    matrix={}
    for nh,suffix in (('ALL',''),('NH1','NH1_'),('NHgt1','NHgt1_')):
        f=parsed/f'{name}_{suffix}bulk_matrix.tsv.gz'
        dss=parsed/f'{name}_{suffix}DSS.tsv.gz'
        if f.is_file():
            cached=(summary or {}).get('classes',{}).get(nh)
            total=cached['rows'] if cached else lines_tsv(f,0)[1]
            matrix[nh]={'sites':total,'exists':True,'dss_exists':dss.is_file()}
        else:matrix[nh]={'sites':None,'exists':False,'dss_exists':dss.is_file()}
    slogs={}
    for stage in ('qc','trim','align','filter','detect','dedup','parse','find'):
        found=sorted((root/'logs').glob(f'local_{stage}_{name}.*')) if (root/'logs').exists() else []
        if found:slogs[stage]=[str(f.relative_to(root)) for f in found]
    aln=sdir/'ALIGNMENT'
    native={}
    for file in sorted(aln.glob('*report.txt')):
        text=read_text(file)
        for key,label in [('input_pairs','Sequence pairs analysed in total:'),('unique_best_pairs','Number of paired-end alignments with a unique best hit:'),('unmapped_pairs','Sequence pairs with no alignments under any condition:'),('ambiguous_pairs','Sequence pairs did not map uniquely:')]:
            m=re.search(re.escape(label)+r'\s*([\d,]+)',text)
            if m:native[key]=int(m.group(1).replace(',',''))
    for key,file in [('pre_dedup_records',aln/f'{name}.alignment.flagstat'),('post_dedup_records',aln/f'{name}.deduplicated.flagstat')]:
        m=re.search(r'^(\d+) \+ (\d+) in total',read_text(file),re.M)
        if m:native[key]=sum(map(int,m.groups()))
    native['cx_present']=any(aln.glob('*CX_report*.txt*'))
    idx=aln/f'{name}.sorted.bam.idxstats'
    native['idxstats']=[]
    for line in read_text(idx).splitlines():
        f=line.split('\t')
        if len(f)==4 and f[0]!='*' and all(v.isdigit() for v in f[1:]):
            native['idxstats'].append(dict(sequence=f[0],length=int(f[1]),mapped=int(f[2]),unmapped=int(f[3])))
    filt={}
    for log in (root/'logs').glob(f'local_filter_{name}.out'):
        text=read_text(log)
        for key,label in [('input_records','Total before markdup'),('after_markdup','After markdup'),('output_records','After filtering')]:
            m=re.search(re.escape(label)+r'\s*:\s*(\d+)',text)
            if m:filt[key]=int(m.group(1))
    if summary and 'classes' in summary:
        # Keep full per-sequence summaries on disk; bound embedded browser payload.
        for v in summary['classes'].values():
            for key,limit in [('coverage',500),('targets',1000),('spectrum',500)]:
                keep=[r for r in v[key] if r['scope']!='sequence']; detail=[r for r in v[key] if r['scope']=='sequence']
                v[key+'_sequence_total']=len(detail);v[key]=keep+detail[:limit]
    return {'filter_qc':filt,'summary':summary,'native_alignment':native,'sample':name,'star':star_metrics(sdir/'STAR'/f'{name}_Log.final.out'),
        'fastqc':fastqc_modules(sdir),'trimming':trim_metrics(sdir),'library':lib,
        'dedup':dedup,'matrix':matrix,'matrix_validation':validation,'finalize_audit':audit,
        'canonical_ready':marker, 'logs':slogs,
        'reports':{'fastqc':{mate:str((sdir/'QC'/f'{name}_{mate}_fastqc.html').relative_to(root)) for mate in ('R1','R2') if (sdir/'QC'/f'{name}_{mate}_fastqc.html').exists()},
        'trim_multiqc':str((sdir/'trimmed'/'multiqc_report'/f'{name}_trimgalore_multiqc_report.html').relative_to(root)) if (sdir/'trimmed'/'multiqc_report'/f'{name}_trimgalore_multiqc_report.html').exists() else None,
        'parse_multiqc':next((str(f.relative_to(root)) for f in sorted(parsed.rglob('*multiqc_report.html')) if 'FINALIZED' not in f.parts and not any(x.startswith('.parse_stage.') for x in f.parts)),None), 'parse_multiqc_all':{str(f.relative_to(parsed)):str(f.relative_to(root)) for f in sorted(parsed.rglob('*multiqc_report.html')) if 'FINALIZED' not in f.parts and not any(x.startswith('.parse_stage.') for x in f.parts)}}}

def versions(root,samples):
    result={}
    for name in samples:
        s=root/name
        f=s/'STAR'/f'{name}_Log.out'
        for line in read_text(f).splitlines()[:120]:
            m=re.search(r'STAR version[=\s]+([^\s]+)',line,re.I)
            if m:result.setdefault('STAR',m.group(1));break
        for f in (s/'trimmed'/'multiqc_report'/f'{name}_trimgalore_multiqc_report_data'/'multiqc_software_versions.txt',s/'ParseBAM'/'master_multiqc_report'/'RNA-C2U_multiqc_report_data'/'multiqc_software_versions.txt'):
            for line in read_text(f).splitlines():
                parts=line.split('\t')
                if len(parts)>=2 and len(parts[0])<75 and not parts[0].startswith(('#','Sample:')) and re.match(r'^v?[0-9]',parts[-1]):
                    result.setdefault(parts[0],parts[-1])
        for z in (s/'QC'/f'{name}_R1_fastqc.zip',):
            try:
                with zipfile.ZipFile(z) as archive:
                    member=next((x for x in archive.namelist() if x.endswith('/fastqc_data.txt')),None)
                    if member:
                        first=archive.read(member).decode('utf-8','replace').splitlines()[0]
                        m=re.search(r'FastQC\s+([0-9][\w.]+)',first)
                        if m:result.setdefault('FastQC',m.group(1))
            except (OSError,zipfile.BadZipFile):pass
    return result

def conda_versions():
    """Best-effort package versions from registered Conda prefixes; never executes binaries."""
    registry=Path(__file__).resolve().parents[1]/'environment'/'env_settings.sh'
    config=read_text(registry)
    known={'fastqc':'FastQC','fastp':'fastp','multiqc':'MultiQC','trim-galore':'Trim Galore',
           'cutadapt':'cutadapt','star':'STAR','samtools':'SAMtools','bedtools':'BEDtools',
           'pysam':'pysam','bismark':'Bismark','bowtie2':'Bowtie2','bwa-mem2':'BWA-MEM2',
           'bwa-meth':'bwa-meth','scipy':'SciPy','numpy':'NumPy','python':'Python','pigz':'pigz'}
    found={}
    for line in config.splitlines():
        m=re.match(r'^ENV_(CORE|QC|TRIM|STAR|BISMARK|BWA)=(.+)$',line.strip())
        if not m:continue
        profile,prefix=m.groups()
        prefix=prefix.strip().strip('"\'')
        if not prefix.startswith('/'):continue
        metadata=Path(prefix)/'conda-meta'
        if not metadata.is_dir():continue
        for f in metadata.glob('*.json'):
            try:
                d=json.loads(f.read_text(encoding='utf-8'))
                name=d.get('name','').lower()
                if name in known and d.get('version'):
                    found.setdefault(known[name],str(d['version']))
            except (ValueError,OSError,UnicodeError):pass
    return found

def candidates(root):
    arr=[]; aggregates=[]
    sroot=root/'FindEdits'
    if not sroot.is_dir():return arr,aggregates
    for f in sorted(sroot.glob('**/*.AllSites.tsv.gz')):
        if 'FINALIZED' in f.parts:continue
        relative=f.relative_to(sroot)
        nh=relative.parts[0] if len(relative.parts)>=3 else 'DNA'
        contrast=f.name.replace('.AllSites.tsv.gz','')
        summ=read_json(f.with_name(contrast+'.summary.json'))
        if summ is None:summ={}
        nrrows,nrtotal=lines_tsv(f,MAX_PLOT_SITES)
        filtered= f.with_name(contrast+'.UnifiedFiltered.tsv.gz')
        filtrows,filttotal=lines_tsv(filtered,MAX_TABLE_SITES)
        if filttotal==-1:filttotal=None
        group_summary=read_json(f.with_name(contrast+'.report_summary.json'))
        if filtered.is_file() and filttotal is not None and (not group_summary or 'strict_total' not in group_summary or group_summary.get('input')!=identity(filtered)):
            group_summary=comparison(filtered)
        if group_summary and 'groups' in group_summary:
            group_summary['group_total']=len(group_summary['groups'])
            by_dimension={}
            for row in group_summary['groups']:by_dimension.setdefault(row['dimension'],[]).append(row)
            group_summary['group_totals_by_dimension']={k:len(v) for k,v in by_dimension.items()}
            group_summary['groups']=[r for k,v in sorted(by_dimension.items()) for r in sorted(v,key=lambda r:(-r['count'],r['value']))[:250]]
        stat= {'nh':nh,'contrast':contrast,'allsites':nrtotal,'plotted':len(nrrows),
            'filtered_total':filttotal,'filtered':filtrows,'summary':summ,
            'group_summary':group_summary,'strict_total':group_summary.get('strict_total') if group_summary else None,
            'plot':[{k:r.get(k,'') for k in ('chr','pos','delta_score','fdr_bh','case_N','control_N')} for r in nrrows]}
        aggregates.append(stat)
        for row in filtrows:
            rec=dict(row);rec['_nh']=nh;rec['_contrast']=contrast
            arr.append(rec)
    return arr,aggregates

def discover(root):
    sample_dirs=[]
    for directory in root.iterdir():
        if not directory.is_dir() or directory.name in ('FindEdits','logs','scratch','_tmp','Reports'):continue
        if any((directory/stage).exists() for stage in ('QC','STAR','ALIGNMENT','FilterBAM','ParseBAM','LibraryQC','trimmed')):sample_dirs.append(directory)
    return sorted(sample_dirs)

def warnings_for(data):
    warnings=[]
    for s in data['samples']:
        n=s['sample']; l=s['library']; d=s['dedup']
        if s['matrix']['ALL']['exists'] and not (s.get('summary') or {}).get('classes'):warnings.append(f'{n}: detailed reporting summary missing or stale')
        if l is None and not s['native_alignment'].get('input_pairs'):warnings.append(f'{n}: library-type precheck missing')
        elif l is not None:
            if l.get('detected')=='INCONCLUSIVE':warnings.append(f'{n}: strandedness inconclusive')
            for w in l.get('warnings',[]) or []:warnings.append(f'{n}: {w}')
        if s['matrix']['ALL']['exists'] and not s['canonical_ready']:
            warnings.append(f'{n}: canonical completion marker missing (verify canonical output)')
        if s['matrix_validation'] and s['matrix_validation'].get('_read_error'): warnings.append(f'{n}: unreadable matrix validation')
        if str(data.get('config',{}).get('parameters',{}).get('REMOVE_DUPLICATES','')).upper() != 'FALSE' and d is None and s['matrix']['ALL']['exists'] and 'post_dedup_records' not in s['native_alignment']:warnings.append(f'{n}: dedup QC unavailable (may be non-deduplicated run)')
    if any(x['filtered_total'] is None for x in data['comparisons']):warnings.append('One or more UnifiedFiltered files are missing or unreadable')
    if not data['comparisons']:warnings.append('FindEdits comparison outputs are missing')
    if data['legacy_finalized']:warnings.append('Legacy FINALIZED artifacts are present but deliberately excluded from metrics')
    if data['truncated']:warnings.append('Some plots/tables are sampled at safe HTML size limits; downloadable original TSV files remain authoritative')
    return warnings

HTML_TEMPLATE=r'''<!doctype html>
<html lang="en"><head><meta charset="utf-8"><meta name="viewport" content="width=device-width, initial-scale=1">
<title>__TITLE__</title><style>
:root{--bg:#f5f7fb;--panel:#fff;--ink:#17283b;--muted:#617286;--edge:#dce4ed;--teal:#087c8c;--blue:#375bb9;--orange:#e58a40;--mint:#e1f4f1;--warn:#b16b15;--good:#168065;--dark:#112a40}
*{box-sizing:border-box}body{margin:0;color:var(--ink);background:var(--bg);font:14px/1.5 system-ui,-apple-system,Segoe UI,sans-serif}header{background:linear-gradient(110deg,#112e46,#205a67);color:white;padding:24px 34px}header .eyebrow{letter-spacing:.14em;text-transform:uppercase;font-size:11px;opacity:.75}h1{margin:5px 0 6px;font-size:29px;letter-spacing:-.04em}header p{margin:0;color:#d6ebed}.meta{display:flex;flex-wrap:wrap;gap:10px;margin-top:14px}.meta span{padding:4px 11px;background:#ffffff1b;border:1px solid #ffffff33;border-radius:20px;font-size:12px}
.shell{display:flex;min-height:calc(100vh - 140px)}aside{width:236px;flex-shrink:0;background:#fff;border-right:1px solid var(--edge);padding:19px 13px;position:sticky;top:0;height:100vh;overflow-y:auto}aside strong{display:block;padding:5px 12px 12px;font-size:11px;letter-spacing:.14em;color:var(--muted);text-transform:uppercase}.nav{border:0;background:transparent;width:100%;padding:10px 12px;text-align:left;border-radius:8px;cursor:pointer;font:inherit;color:var(--ink);display:flex;gap:9px;align-items:center}.nav:hover{background:#eef5f7}.nav.active{background:var(--mint);color:#075d69;font-weight:750}.subnav{border-top:1px solid var(--edge);margin-top:18px;padding:12px}.subnav a{display:block;color:var(--muted);text-decoration:none;margin:8px 0;font-size:12px}.subnav a:hover{color:var(--teal)}main{min-width:0;flex:1;padding:26px 30px 60px;max-width:1650px}.tab{display:none}.tab.active{display:block}.tab-title{font-size:23px;letter-spacing:-.03em;margin:2px 0 4px}.lead{color:var(--muted);margin:0 0 18px}.grid{display:grid;grid-template-columns:repeat(4,minmax(0,1fr));gap:12px;margin:15px 0 20px}.grid.two{grid-template-columns:repeat(2,minmax(0,1fr))}.grid.three{grid-template-columns:repeat(3,minmax(0,1fr))}.card,.panel{background:#fff;border:1px solid var(--edge);border-radius:12px;padding:17px;min-width:0}.metric{font-size:26px;font-weight:750;letter-spacing:-.04em}.metric-label{color:var(--muted);font-size:12px}.metric-note{font-size:11px;color:var(--muted)}.section{margin:24px 0 12px;font-size:17px}.panel{margin:12px 0 18px}.panel h3{margin:0 0 10px;font-size:15px}.caption{font-size:11px;color:var(--muted)}.muted{color:var(--muted)}.warn{padding:9px 12px;border-left:3px solid var(--orange);background:#fff5e8;margin:8px 0;border-radius:4px}.good{color:var(--good)}.missing{color:var(--warn)}.status{font-size:11px;padding:3px 8px;border-radius:14px;background:#eef5f6}.flex{display:flex;gap:12px;flex-wrap:wrap;align-items:center;justify-content:space-between}.toggle{border:1px solid #cddde3;background:white;border-radius:7px;padding:5px 9px;cursor:pointer}.toggle.active{background:var(--dark);color:white}.chart{min-height:80px}#scatter{min-height:240px}#scatter svg{display:block;width:100%;max-width:900px;height:auto}.barrow{display:grid;grid-template-columns:minmax(100px,155px) 1fr 70px;align-items:center;gap:10px;margin:9px 0}.bars{display:flex;overflow:hidden;height:19px;border-radius:4px;background:#e8edf3}.bars i{height:100%;display:block}.barlegend{display:flex;flex-wrap:wrap;gap:16px;font-size:12px;color:var(--muted);margin-top:12px}.barlegend b{display:inline-block;width:10px;height:10px;border-radius:2px;margin-right:4px}.twocol{display:grid;grid-template-columns:repeat(2,minmax(0,1fr));gap:12px}.scroll{overflow:auto;max-height:560px;border:1px solid var(--edge);border-radius:8px}table{border-collapse:collapse;width:100%;font-size:12px;white-space:nowrap}th,td{padding:8px 10px;border-bottom:1px solid #e8edf2;text-align:left}th{background:#edf3f7;position:sticky;top:0;z-index:1;cursor:pointer}tr:hover td{background:#f8fbfd}td.max{background:#dff5e7!important;font-weight:700}td.numeric{text-align:right;font-variant-numeric:tabular-nums}.toolbar{display:flex;gap:8px;flex-wrap:wrap;align-items:center;margin-bottom:10px}input,select{border:1px solid #cad7e1;border-radius:7px;padding:8px;font:inherit;background:white;color:var(--ink)}input[type=search]{min-width:240px;max-width:100%}details{border:1px solid var(--edge);border-radius:7px;background:#fff;margin:8px 0;padding:8px 12px}summary{cursor:pointer;font-weight:600}pre{white-space:pre-wrap;word-break:break-word;font:11px/1.6 ui-monospace,SFMono-Regular,Consolas,monospace;color:#304356;max-height:430px;overflow:auto}a{color:var(--teal)}.pill{font-size:11px;color:#38687b;background:#eaf3f7;padding:4px 9px;border-radius:20px}.chart svg{width:100%;height:auto;max-height:360px}.legend-box{display:inline-block;width:9px;height:9px;margin-right:5px}footer{color:var(--muted);margin-top:25px;font-size:12px}@media(max-width:1100px){.grid{grid-template-columns:repeat(2,minmax(0,1fr))}.twocol{grid-template-columns:1fr}}@media(max-width:760px){aside{width:60px;padding:12px 4px}.nav span,.subnav,aside strong{display:none}main{padding:16px}.grid,.grid.two,.grid.three{grid-template-columns:1fr}header{padding:18px}}
</style></head><body>
<header><div class="eyebrow">ModTrace • DNA/RNA analysis • Scientific report</div><h1 id="reportTitle"></h1><p>Run-level overview · stage diagnostics · strand-aware nucleotide analysis · reproducibility</p><div class="meta" id="meta"></div></header>
<div class="shell"><aside><strong>Explore analysis</strong><div id="nav"></div><div id="subnav" class="subnav"></div></aside><main id="content"></main></div>
<script id="payload" type="application/json">__DATA__</script><script>
'use strict';const D=JSON.parse(document.getElementById('payload').textContent);const $=s=>document.querySelector(s),fmt=(n,d=0)=>n===null||n===undefined||n===''?'—':Number.isFinite(+n)?Number(n).toLocaleString('en-US',{maximumFractionDigits:d}):String(n),pct=(n,d=1)=>n===null||n===undefined?'—':fmt(n,d)+'%',esc=s=>String(s??'').replace(/[&<>"']/g,c=>({'&':'&amp;','<':'&lt;','>':'&gt;','"':'&quot;',"'":'&#39;'}[c]));
const MAX_TABLE_SITES=12000;const num=v=>{if(v===null||v===undefined||String(v).trim()==='')return null;const x=Number(v);return Number.isFinite(x)?x:null};
const names=['Overview','FindEdits','ParseBAM & DSS','Library & dedup','Alignment','Trimming','QC','Reproducibility'];let current=0,mode='percentage',nh='ALL',selectedSort={};const c=['#12889a','#4776c9','#e89940','#9a8eae','#81ae80'];
function h(tag,html='',cls=''){return `<${tag}${cls?` class="${cls}"`:''}>${html}</${tag}>`};function metric(label,value,note=''){return `<div class="card"><div class="metric-label">${esc(label)}</div><div class="metric">${esc(value)}</div><div class="metric-note">${esc(note)}</div></div>`}function section(id,title,body){return `<section id="${id}"><h2 class="section">${esc(title)}</h2>${body}</section>`};function panel(title,body,note=''){return `<div class="panel"><h3>${esc(title)}</h3>${body}${note?`<p class="caption">${esc(note)}</p>`:''}</div>`}
// Original worker reports are optional drill-downs. All primary QC metrics are embedded above.
function link(path,label){if(!path)return '';const safe=String(path).split('/').map(encodeURIComponent).join('/');return `<p class="caption">Supplementary original: <a href="${safe}" target="_blank" rel="noopener noreferrer">${esc(label)}</a> (requires original Results directory alongside this HTML; key results above are embedded)</p>`}
function links(reports){return Object.entries(reports||{}).map(([mate,path])=>link(path,`FastQC ${mate}`)).join('')}
function table(rows,cols,maxCols=[]){if(!rows?.length)return '<p class="muted">No data available.</p>';const maxima={};for(const k of maxCols){const v=rows.map(x=>+x[k]).filter(Number.isFinite);if(v.length)maxima[k]=Math.max(...v)}return `<div class="scroll"><table><thead><tr>${cols.map(x=>`<th>${esc(x[1])}</th>`).join('')}</tr></thead><tbody>${rows.map(r=>'<tr>'+cols.map(([key])=>{let value=r[key];const isNum=typeof value==='number'&&Number.isFinite(value),max=isNum&&maxima[key]===value;return `<td class="${isNum?'numeric ':''}${max?'max':''}">${esc(isNum?fmt(value,2):value??'—')}</td>`}).join('')+'</tr>').join('')}</tbody></table></div>`}
function bars(rows,labels,max=100){const globalMax=Math.max(1,...rows.map(row=>labels.reduce((a,l)=>a+(+(row[l]||0)),0)));return `<div class="chart">${rows.map(row=>{const entries=labels.map((l,i)=>({value:+(row[l]||0),label:l,color:c[i%c.length]})),total=entries.reduce((a,e)=>a+e.value,0),denom=mode==='percentage'?(labels.includes('Unique')?100:total):globalMax;return `<div class="barrow"><span>${esc(row.name)}</span><div class="bars">${entries.map(e=>`<i title="${esc(e.label)}: ${fmt(e.value,2)}" style="width:${Math.max(0,100*e.value/(denom||1))}%;background:${e.color}"></i>`).join('')}</div><b>${mode==='percentage'?pct(total):fmt(total)}</b></div>`}).join('')}<div class="barlegend">${labels.map((l,i)=>`<span><b style="background:${c[i%c.length]}"></b>${esc(l)}</span>`).join('')}</div></div>`}
function chartToggle(){return `<div class="toolbar"><span class="muted">Display:</span><button class="toggle ${mode==='percentage'?'active':''}" data-mode="percentage">%</button><button class="toggle ${mode==='absolute'?'active':''}" data-mode="absolute">Counts</button></div>`}
const stageKeys={
 'FindEdits':['MIN_DEPTH','FDR_PERM','FDR_STRICT','DELTA_PERM','DELTA_STRICT','REFERENCE_TYPE'],
 'ParseBAM & DSS':['MIN_BQ','MIN_MAPQ','LIBRARY_TYPE','REFERENCE','REFERENCE_TYPE','CHROMOSOMES_CSV','PARSE_THREADS'],
 'Library & dedup':['LIBRARY_TYPE','REMOVE_DUPLICATES','MIN_BQ','DEDUP_THREADS'],
 'Alignment':['ALIGNER','REFERENCE','REFERENCE_TYPE','ALIGN_INDEX','REF_FASTA','ANNOTATION_GFF','ALIGN_THREADS','STAR_TRANSCRIPTOME_PROJECTION'],
 'Trimming':['TRIM_R1_5P','TRIM_R2_5P','TRIM_R1_3P','TRIM_R2_3P','TRIM_ADAPTER_MODE','TRIM_THREADS'],
 'QC':['QC_THREADS','R1_MASK_TEMPLATE','R2_MASK_TEMPLATE'],
};
function stageParameters(tab){const cfg=D.config?.parameters||{},keys=stageKeys[tab]||[];const rows=keys.filter(k=>Object.prototype.hasOwnProperty.call(cfg,k)).map(k=>({key:k,value:cfg[k]}));return section('stage-parameters','Parameters for this stage',`<details><summary>Show captured configuration (${rows.length} parameters)</summary>${rows.length?table(rows,[['key','Parameter'],['value','Configured value']]):'<p class="muted">No stage-specific configuration captured; consult worker logs.</p>'}</details>`)}
function dnorm(s,k){return s.star?.[k]??null}function ncomp(key){return D.comparisons.filter(x=>x.nh===key)}
function overview(){const comps=D.comparisons;const strict=D.candidates.filter(x=>x.pass_strict==='True');const samples=D.samples.length;let text= `<div class="grid">${metric('Samples',samples,'Discovered from run artifacts')}${metric('FindEdits contrasts',comps.length,'NH class × case/control direction')}${metric('Filtered rows',fmt(comps.reduce((a,x)=>a+(x.filtered_total||0),0)),'Across all comparisons')}${metric('Strict rows',fmt(comps.reduce((a,x)=>a+(x.strict_total||0),0)),'From complete UnifiedFiltered files; missing files are warned')}</div>`;
text+=section('overview-health','Readiness & warnings',D.warnings.length?D.warnings.map(x=>`<div class="warn">${esc(x)}</div>`).join(''):'<p class="good">No warnings generated by report checks. This is not biological validation.</p>');
text+=section('overview-stage','Workflow status',table(D.samples.map(s=>({sample:s.sample,qc:Object.keys(s.fastqc).length?'Present':'Missing',trim:Object.keys(s.trimming).length?'Present':'Missing',align:s.native_alignment?.input_pairs!=null?'Bismark':dnorm(s,'Number of input reads')!==null?'STAR':'Missing',library:s.summary?.seq_type==='DNA'?'Not applicable':s.library?.confidence||'Missing',parse:s.canonical_ready?'Ready':s.matrix.ALL.exists?'Unverified':'Missing'})),[['sample','Sample'],['qc','QC'],['trim','Trimming'],['align','Alignment tool'],['library','Library check'],['parse','Canonical matrix']]));
if(D.samples.some(s=>s.matrix.NH1.exists||s.matrix.NHgt1.exists))text+=section('overview-nh','NH1 and NH>1 — side-by-side',`<div class="twocol">${['NH1','NHgt1'].map(x=>panel(x,`<div class="grid two">${metric('AllSites',fmt(ncomp(x).reduce((a,v)=>a+(v.allsites||0),0)))}${metric('Filtered',fmt(ncomp(x).reduce((a,v)=>a+(v.filtered_total||0),0)))}</div>`)).join('')}</div>`);
text+=section('overview-top','Top strict candidates',table(D.candidates.filter(x=>x.pass_strict==='True').slice(0,20).map(r=>({nh:r._nh,site:`${r.chr}:${r.pos}`,delta:num(r.delta_score),fdr:num(r.fdr_bh),context:r.cytosine_context,feature:r.feature_class})),[['nh','NH'],['site','Site'],['delta','Δ conversion'],['fdr','FDR'],['context','Context'],['feature','Annotation']],['delta']));return text}
function qc(){const rows=D.samples.map(s=>({name:s.sample,fastqc:Object.keys(s.fastqc).length}));const details=D.samples.map(s=>panel(s.sample,table(Object.entries(s.fastqc).flatMap(([mate,modules])=>Object.entries(modules).map(([module,status])=>({mate,module,status}))),[['mate','Mate'],['module','Metric'],['status','Status']])+links(s.reports.fastqc))).join('');return section('qc-summary','FastQC file availability',table(rows,[['name','Sample'],['fastqc','FastQC mates']]))+section('qc-metrics','FastQC module status',details)}
function trimming(){return section('trim-summary','Trimming provenance',table(D.samples.map(s=>({sample:s.sample,reports:Object.keys(s.trimming).length,postTrim:s.native_alignment?.input_pairs??dnorm(s,'Number of input reads')})),[['sample','Sample'],['reports','Trimming reports'],['postTrim','Alignment input pairs / reads']],['postTrim']))+section('trim-details','Trim Galore details',D.samples.map(s=>panel(s.sample,Object.entries(s.trimming).map(([mate,data])=>`<details><summary>${esc(mate)} Trim Galore metrics</summary><pre>${esc(JSON.stringify(data,null,2))}</pre></details>`).join('')+link(s.reports.trim_multiqc,'Trim Galore MultiQC'))).join(''))}
function alignment(){if(D.samples.some(s=>s.native_alignment?.input_pairs)){return section('aln-table','Native Bismark alignment and deduplication',chartToggle()+table(D.samples.map(s=>({sample:s.sample,...s.native_alignment,unique_display:s.native_alignment.input_pairs&&s.native_alignment.unique_best_pairs!=null?(mode==='percentage'?100*s.native_alignment.unique_best_pairs/s.native_alignment.input_pairs:s.native_alignment.unique_best_pairs):null})),[['sample','Sample'],['input_pairs','Input pairs'],['unique_display',mode==='percentage'?'Unique-best %':'Unique-best pairs'],['unmapped_pairs','Unmapped pairs'],['ambiguous_pairs','Ambiguous pairs'],['pre_dedup_records','Pre-dedup records'],['post_dedup_records','Post-dedup records'],['cx_present','CX present']]))+D.samples.map(s=>panel(s.sample,`<details><summary>Alignment per reference sequence (post native dedup)</summary>${table(s.native_alignment.idxstats,[['sequence','Sequence'],['length','Length'],['mapped','Mapped records'],['unmapped','Unmapped records']])}</details>`)).join('')}let names=mode==='percentage'?['Unique','Multiple','Too many loci','Too short','Mismatches','Other']:['Unique reads','Multimapped reads','Too-many-loci reads'];let keys=mode==='percentage'?['Uniquely mapped reads %','% of reads mapped to multiple loci','% of reads mapped to too many loci','% of reads unmapped: too short','% of reads unmapped: too many mismatches','% of reads unmapped: other']:['Uniquely mapped reads number','Number of reads mapped to multiple loci','Number of reads mapped to too many loci'];let rows=D.samples.map(s=>{let row={name:s.sample};keys.forEach((x,i)=>row[names[i]]=dnorm(s,x));return row});let nrows=D.samples.map(s=>({'Sample':s.sample,'Input reads':dnorm(s,'Number of input reads'),'Unique reads':dnorm(s,'Uniquely mapped reads number'),'Unique %':dnorm(s,'Uniquely mapped reads %'),'Multimapped %':dnorm(s,'% of reads mapped to multiple loci'),'Too short %':dnorm(s,'% of reads unmapped: too short')}));return section('aln-chart','STAR alignment profile',panel('Read classification',chartToggle()+bars(rows,names),'From STAR Log.final.out. Counts view shows only explicitly reported counts; unmapped classes have percentage-only provenance.'))+section('aln-table','Alignment metrics',table(nrows,[['Sample','Sample'],['Input reads','Input reads'],['Unique reads','Unique reads'],['Unique %','Unique %'],['Multimapped %','Multi %'],['Too short %','Too short %']],['Unique %']))}
function library(){if(D.samples.some(s=>s.native_alignment?.input_pairs)){return section('lib-dedup','Native deduplication and filtering',table(D.samples.map(s=>({sample:s.sample,...s.native_alignment,...s.filter_qc})),[['sample','Sample'],['pre_dedup_records','Before native dedup'],['post_dedup_records','After native dedup'],['input_records','Before filter'],['output_records','After filter']]))}
let out=section('lib-detection','Independent strand assessment',table(D.samples.map(s=>({sample:s.sample,declared:s.library?.declared,detected:s.library?.detected,used:s.library?.used,confidence:s.library?.confidence,informative:s.library?.informative,antisense:s.library?.antisense})),[['sample','Sample'],['declared','Declared'],['detected','Detected'],['used','Used'],['confidence','Confidence'],['informative','Informative'],['antisense','Antisense']],['informative']));
const chart=panel('Input and kept fragments',chartToggle()+bars(D.samples.map(s=>({name:s.sample,Kept:s.dedup?.kept_fragments||0,Removed:s.dedup?.removed_duplicate_fragments||0})),['Kept','Removed']),'Dedup counts are from worker QC JSON; missing values are not interpreted as no duplicates.');
const details=table(D.samples.map(s=>({sample:s.sample,input:s.dedup?.input_fragments,kept:s.dedup?.kept_fragments,removed:s.dedup?.removed_duplicate_fragments,policy:s.dedup?.orientation_policy})),[['sample','Sample'],['input','Input fragments'],['kept','Kept'],['removed','Removed'],['policy','Orientation policy']],['kept']);
out+=section('lib-dedup','Custom deduplication',chart+details);return out}


function matrixLandscape(){return section('parse-landscape','Coverage and conversion landscape',`<div class="toolbar"><label>Sample <select id="landSample"></select></label><label>Mapping class <select id="landClass"></select></label><label>Source <select id="landSource"><option>Custom</option><option>Native</option></select></label><label>Scope <select id="landScope"><option value="all">Global</option><option value="compartment">Compartment</option><option value="sequence">Reference sequence</option></select></label><label>Context <select id="landContext"><option>All</option><option>CpG</option><option>CHG</option><option>CHH</option><option>Unknown</option></select></label><label>Min N <select id="landDepth">${[1,3,5,10,20].map(n=>`<option>${n}</option>`).join('')}</select></label></div><div id="landscapeTable"></div>`);}
function setupLandscape(){const sel=$('#landSample');if(!sel)return;const ready=D.samples.filter(s=>s.summary?.classes);sel.innerHTML=ready.map(s=>`<option>${esc(s.sample)}</option>`).join('');function draw(){const s=ready.find(s=>s.sample===sel.value),q=s?.summary;if(!q){$('#landscapeTable').textContent='No collected summary available.';return;}const cls=$('#landClass').value,src=$('#landSource').value;const data=src==='Native'?q.native:q.classes[cls];if(!data){$('#landscapeTable').textContent='Selected source is not available.';return;}const rows=data.targets.filter(r=>r.scope===$('#landScope').value&&r.context===$('#landContext').value&&r.min_depth===+$('#landDepth').value);$('#landscapeTable').innerHTML=`<p class="caption">${esc(q.signal)}. Exact aggregates; missing groups are not inferred to have zero coverage. Browser sequence detail is bounded.</p>`+table(rows,[['group','Group'],['sites','Sites'],['N','Informative N'],['X','Target X'],['weighted_percent','Weighted %'],['mean_site_percent','Mean site %']],['sites','weighted_percent']);}function update(){const q=ready.find(s=>s.sample===sel.value)?.summary;$('#landClass').innerHTML=Object.keys(q?.classes||{}).map(c=>`<option>${esc(c)}</option>`).join('');$('#landSource').innerHTML=q?.native?'<option>Custom</option><option>Native</option>':'<option>Custom</option>';draw();}sel.onchange=update;for(const k of ['landClass','landSource','landScope','landContext','landDepth'])$('#'+k).onchange=draw;update();}
function detailedSummary(){let out='';for(const s of D.samples){const q=s.summary;if(!q?.classes){out+=panel(s.sample,'<p class="muted">Detailed summary missing or stale. Run ParseBAM summary collection.</p>');continue;}for(const [cls,v] of Object.entries(q.classes)){const prefix=s.sample+' · '+cls;out+=panel(prefix,`<details open><summary>Coverage and target signal (${esc(q.signal)})</summary>${table(v.targets.filter(r=>r.scope==='all'),[['context','Context'],['min_depth','Min N'],['sites','Sites'],['N','Informative N'],['X','Target X'],['weighted_percent','Weighted %'],['mean_site_percent','Mean site %']])}</details><details><summary>Reference sequence / compartment coverage</summary>${table(v.coverage.slice(0,500),[['scope','Scope'],['group','Group'],['rows','Rows'],['coverage','Total coverage']])}<p class="caption">First 500 groups; full summary JSON remains authoritative.</p></details><details><summary>Per-sequence and compartment target signal</summary>${table(v.targets.filter(r=>r.scope!=='all').slice(0,1000),[['scope','Scope'],['group','Group'],['context','Context'],['min_depth','Min N'],['sites','Sites'],['N','N'],['X','X'],['weighted_percent','Weighted %']])}<p class="caption">First 1,000 rows; full summary JSON remains authoritative.</p></details><details><summary>Substitution spectrum (all sequences)</summary>${table(v.spectrum.filter(r=>r.scope==='all'),[['strand','Strand'],['reference','Reference'],['observed','Observed'],['count','Observations']])}</details><details><summary>Target fraction histogram (0–10%, …, 90–100%)</summary>${table(v.fraction_histogram.map((count,i)=>({bin:(10*i)+'–'+(10*i+10)+'%',count})),[['bin','Fraction'],['count','Sites']])}</details>`);}if(q.native){const rows=[...q.native.targets.map(r=>({...r,source:'Native'})),...(q.classes.ALL?.targets||[]).filter(r=>r.scope!=='sequence').map(r=>({...r,source:'Custom'}))];out+=panel(s.sample+' · Native vs Custom',`<p class="caption">Native CX includes Bismark extraction policies; Custom uses filtered BAM and strict overlap consensus. Aggregates are not site-matched agreement tests.</p><details open><summary>Global signal by context and informative depth</summary>${table(rows.filter(r=>r.scope==='all'),[['source','Source'],['context','Context'],['min_depth','Min N'],['sites','Sites'],['N','N'],['X','X'],['weighted_percent','Weighted %']])}</details><details><summary>Native sequence and compartment summaries</summary>${table(q.native.targets.filter(r=>r.scope!=='all').slice(0,1000),[['scope','Scope'],['group','Group'],['context','Context'],['min_depth','Min N'],['sites','Sites'],['N','N'],['X','X'],['weighted_percent','Weighted %']])}</details>`);}}return section('parse-detail','Detailed matrix summaries',out);}
function parse(){const matrixRows=D.samples.flatMap(s=>(s.summary?.seq_type==='DNA'||s.native_alignment?.input_pairs?['ALL']:['NH1','NHgt1','ALL']).map(nh=>({sample:s.sample,nh,sites:s.matrix[nh].sites,standard_dss:s.matrix[nh].dss_exists?'Present':'Missing'})));let out=section('parse-summary','Canonical site matrices',(D.samples.some(s=>s.matrix.NH1.exists||s.matrix.NHgt1.exists)?`<div class="twocol">${['NH1','NHgt1'].map(nh=>panel(nh,table(D.samples.map(s=>({sample:s.sample,sites:s.matrix[nh].sites})),[['sample','Sample'],['sites','Site rows']],['sites']))).join('')}</div>`:'')+table(matrixRows,[['sample','Sample'],['nh','Mapping group'],['sites','Full Matrix sites'],['standard_dss','DSS input file']],['sites']));out+=section('parse-audits','Validation & normalization audit',D.samples.map(s=>panel(s.sample,`<details><summary>Matrix validation</summary><pre>${esc(JSON.stringify(s.matrix_validation,null,2))}</pre></details><details><summary>Finalization audit</summary><pre>${esc(JSON.stringify(s.finalize_audit,null,2))}</pre></details><details><summary>Canonical publication marker</summary><pre>${esc(JSON.stringify(s.canonical_ready,null,2))}</pre></details>${links(s.reports.parse_multiqc_all||{})}`)).join(''));return out+matrixLandscape()+detailedSummary()}
let filterQuery='',filterNH='ALL',filterContext='ALL';function findedits(){let out=section('find-overview','Comparison statistics',table(D.comparisons.map(r=>({nh:r.nh,contrast:r.contrast,allsites:r.allsites,filtered:r.filtered_total,plotted:r.plotted})),[['nh','NH'],['contrast','Contrast'],['allsites','AllSites'],['filtered','UnifiedFiltered'],['plotted','Plot points']],['filtered']));out+=section('find-plots','Δ against FDR',panel('FDR scatter plot',`<div class="toolbar"><label>NH <select id="plotNH"><option>ALL</option><option>NH1</option><option>NHgt1</option><option>DNA</option></select></label><label>Contrast <select id="plotContrast"></select></label></div><div class="chart" id="scatter"></div>`,'The chart samples at most 12,000 AllSites records per comparison; exact statistics remain in exported files.'));
out+=section('find-candidates','Filtered modification candidates',panel('Site-level results',`<div class="toolbar"><input id="candidateSearch" type="search" placeholder="Search site, gene, feature..."><select id="candidateNH"><option value="ANY">All mapping groups</option><option value="ALL" selected>ALL (combined)</option><option>NH1</option><option>NHgt1</option></select><select id="candidateContext"><option value="ALL">All contexts</option><option>CpG</option><option>CHG</option><option>CHH</option></select><button class="toggle" id="exportCSV">Export visible CSV</button></div><div id="candidateTable"></div>`,'Green cells highlight the maximum numeric value within the visible table. A row is a candidate in one NH class, not an independent biological replication.'));
out+=section('find-method','Methods / thresholds',D.comparisons.map(x=>panel(`${x.nh} · ${x.contrast}`,`<details><summary>FindEdits summary and parameters</summary><pre>${esc(JSON.stringify(x.summary,null,2))}</pre></details>`)).join(''));return out+section('find-groups','Exact candidate distributions',D.comparisons.map(x=>panel(`${x.nh} · ${x.contrast}`,`<details><summary>Context, motif, reference sequence and feature counts</summary>${table((x.group_summary?.groups||[]).slice(0,2000),[['dimension','Dimension'],['value','Value'],['count','Count']])}<p class="caption">Counts computed from all UnifiedFiltered rows. Display limited to 250 groups per dimension; complete summary remains on disk.</p></details>`)).join(''))}
function reproducibility(){let out=section('repro-date','Run provenance',table([{key:'Report generated',value:D.generated},{key:'Data root',value:D.root},{key:'Config',value:D.config.name||'Not supplied'},{key:'Canonical schema',value:'2 / strand-cell aware full matrix'}],[['key','Parameter'],['value','Value']]));out+=section('repro-tools','Software versions (installed or observed)',table([...Object.entries(D.observed_versions||{}).map(([name,version])=>({name,version,source:'Run artifact'})),...Object.entries(D.installed_versions||{}).map(([name,version])=>({name,version,source:'Registered environment; use not established'}))],[['name','Software'],['version','Version'],['source','Evidence']]));if(!Object.keys(D.versions).length)out+=`<p class="warn">Tool versions cannot be reconstructed from available provenance. No versions have been assumed.</p>`;out+=section('repro-config','Run parameters',`<details><summary>Configuration parameters (reviewed non-secret allowlist)</summary><pre>${esc(JSON.stringify(D.config.parameters,null,2))}</pre></details>`);out+=section('repro-audit','Worker audits',D.samples.map(s=>panel(s.sample,`<details><summary>Library type and QC JSON</summary><pre>${esc(JSON.stringify(s.library,null,2))}</pre></details><details><summary>Dedup QC JSON</summary><pre>${esc(JSON.stringify(s.dedup,null,2))}</pre></details>`)).join(''));return out}
const renderers=[overview,findedits,parse,library,alignment,trimming,qc,reproducibility];
const ids=[['overview-health','overview-stage','overview-nh','overview-top'],['find-overview','find-plots','find-candidates','find-method','find-groups','stage-parameters'],['parse-summary','parse-audits','parse-landscape','parse-detail','stage-parameters'],['lib-detection','lib-dedup','stage-parameters'],['aln-chart','aln-table','stage-parameters'],['trim-summary','trim-details','stage-parameters'],['qc-summary','qc-metrics','stage-parameters'],['repro-date','repro-tools','repro-config','repro-audit']];
const leads=['Key results, stage completion, statistical candidates','Bidirectional statistical comparisons and candidate inspection','Canonical matrices, coverage and DSS quality','Strand detection and deduplication','Aligner-specific mapping and read classification','Read trimming and retention','Input quality and FastQC metrics','Versions and full reproducibility records'];
function activate(i){try{current=i;document.querySelectorAll('.nav').forEach((x,j)=>x.classList.toggle('active',i===j));$('#content').innerHTML=`<h2 class="tab-title">${esc(names[i])}</h2><p class="lead">${esc(leads[i])}</p>`+renderers[i]()+((stageKeys[names[i]])?stageParameters(names[i]):'')+`<footer>ModTrace • Metrics from current artifacts; biological interpretation needs independent validation.</footer>`;$('#subnav').innerHTML='<strong>On this tab</strong>'+ids[i].filter(id=>$('#'+id)).map(id=>`<a href="#${id}">${esc($('#'+id)?.querySelector('h2')?.textContent||id)}</a>`).join('');document.querySelectorAll('[data-mode]').forEach(el=>el.onclick=()=>{mode=el.dataset.mode;activate(current)});if(i===1)setupFind();if(i===2)setupLandscape();}catch(err){console.error('Report rendering failed',err);$('#content').innerHTML=`<div class="warn"><b>Unable to display this tab:</b> ${esc(err.message)}. Other report tabs may still be available.</div>`;}}
function setupFind(){const contrasts=[...new Set(D.comparisons.map(x=>x.contrast))];$('#plotContrast').innerHTML=contrasts.map(x=>`<option>${esc(x)}</option>`).join('');$('#plotNH').innerHTML=[...new Set(D.comparisons.map(x=>x.nh))].map(x=>`<option>${esc(x)}</option>`).join('');const primary=contrasts.find(x=>x.includes('TAPS_vs_')&&x.includes('PB'));if(primary)$('#plotContrast').value=primary;$('#plotNH').onchange=drawScatter;$('#plotContrast').onchange=drawScatter;drawScatter();$('#candidateSearch').value=filterQuery;$('#candidateNH').value=filterNH;$('#candidateContext').value=filterContext;$('#candidateSearch').oninput=e=>{filterQuery=e.target.value.toLowerCase();drawCandidates()};$('#candidateNH').onchange=e=>{filterNH=e.target.value;drawCandidates()};$('#candidateContext').onchange=e=>{filterContext=e.target.value;drawCandidates()};$('#exportCSV').onclick=exportCandidates;drawCandidates()}
function drawScatter(){const d=D.comparisons.find(x=>x.nh===$('#plotNH').value&&x.contrast===$('#plotContrast').value);if(!d){$('#scatter').textContent='No data';return}const pts=d.plot.map(p=>({x:num(p.delta_score),y:num(p.fdr_bh)})).filter(p=>p.x!==null&&p.y!==null);if(!pts.length){$('#scatter').textContent='No numeric sites available';return}const W=700,H=270,L=62,T=20,R=15,B=36,maxY=Math.max(1,...pts.map(p=>Math.min(60,-Math.log10(Math.max(p.y,1e-300))))),xscale=x=>L+(Math.max(-1,Math.min(1,x))+1)*(W-L-R)/2,yscale=y=>H-B-y*(H-T-B)/maxY;let svg=`<svg viewBox="0 0 ${W} ${H}" role="img" aria-label="Delta versus negative log10 FDR"><rect x="${L}" y="${T}" width="${W-L-R}" height="${H-B-T}" fill="#f7fafc"/>`;for(let i=0;i<=4;i++){const yy=(maxY*i/4);svg+=`<line x1="${L}" x2="${W-R}" y1="${yscale(yy)}" y2="${yscale(yy)}" stroke="#dee5ec"/><text x="${L-10}" y="${yscale(yy)+4}" text-anchor="end" font-size="11" fill="#697a8c">${fmt(yy,1)}</text>`}svg+=`<line x1="${xscale(0)}" x2="${xscale(0)}" y1="${T}" y2="${H-B}" stroke="#99acbb" stroke-dasharray="3 3"/>`+pts.map(p=>`<circle cx="${xscale(p.x).toFixed(1)}" cy="${yscale(Math.min(60,-Math.log10(Math.max(p.y,1e-300)))).toFixed(1)}" r="2.1" fill="${p.x>=0?'#118599':'#e3934c'}" opacity=".48"/>`).join('')+`<text x="${W/2}" y="${H-7}" font-size="12" text-anchor="middle" fill="#617286">Δ (case − control)</text><text x="10" y="${T+9}" font-size="11" fill="#617286">−log10(FDR)</text></svg>`;$('#scatter').innerHTML=svg}
function visibleCandidates(){return D.candidates.filter(r=>(filterNH==='ANY'||r._nh===filterNH)&&(filterContext==='ALL'||r.cytosine_context===filterContext)&&(!filterQuery||Object.values(r).join(' ').toLowerCase().includes(filterQuery))).slice(0,MAX_TABLE_SITES)}
const candCols=[['site','Coordinate'],['_nh','NH'],['_contrast','Contrast'],['case_N','Case N'],['case_X','Case X'],['control_N','Control N'],['control_X','Control X'],['case_score','Case %'],['control_score','Control %'],['delta_score','Δ (pp)'],['fdr_bh','FDR'],['classification','Class'],['feature_class','Feature'],['gene_id','Gene'],['cytosine_context','Context']];
function drawCandidates(){const rows=visibleCandidates();const transformed=rows.map(r=>({...r,site:r.chr+':'+r.pos,...Object.fromEntries(['case_N','case_X','control_N','control_X','delta_score','fdr_bh'].map(k=>[k,num(r[k])])),case_score:num(r.case_score)!==null?100*+r.case_score:null,control_score:num(r.control_score)!==null?100*+r.control_score:null,delta_score:num(r.delta_score)!==null?100*+r.delta_score:null}));$('#candidateTable').innerHTML=`<p class="caption">Showing ${fmt(rows.length)} candidate rows (${fmt(D.candidates.length)} loaded)</p>`+table(transformed,candCols,['case_score','delta_score']);}
function exportCandidates(){let rows=visibleCandidates();let cols=[...new Set(rows.flatMap(x=>Object.keys(x)))];const quote=v=>'"'+String(v??'').replace(/"/g,'""')+'"';const csv=[cols.map(quote).join(','),...rows.map(x=>cols.map(k=>quote(x[k])).join(','))].join('\r\n');const blob=new Blob([csv],{type:'text/csv;charset=utf-8'}),url=URL.createObjectURL(blob),a=document.createElement('a');a.href=url;a.download='ModTrace_filtered_candidates.csv';a.click();setTimeout(()=>URL.revokeObjectURL(url),1500)}
$('#reportTitle').textContent=D.title;$('#meta').innerHTML=[D.generated,`${D.samples.length} samples`,`${D.comparisons.length} comparisons`,D.config?.parameters?.SEQ_TYPE||'RNA / DNA (not specified)'].map(x=>`<span>${esc(x)}</span>`).join('');$('#nav').innerHTML=names.map((n,i)=>`<button class="nav" data-tab="${i}"><b>${i+1}. </b><span>${esc(n)}</span></button>`).join('');document.querySelectorAll('.nav').forEach(b=>b.onclick=()=>activate(+b.dataset.tab));activate(0);
</script></body></html>'''

def build(root,title,config):
    samples={s.name:sample_metrics(s,root) for s in discover(root)}
    candidates_, comparisons=candidates(root)
    result={'title':title,'root':str(root),'generated':dt.datetime.now(dt.timezone.utc).astimezone().isoformat(timespec='seconds'),
        'samples':list(samples.values()),'candidates':candidates_,'comparisons':comparisons,'versions':{**conda_versions(),**versions(root,samples)},
        'installed_versions':conda_versions(),'observed_versions':versions(root,samples),
        'config':config_snapshot(config),'legacy_finalized':any(root.glob('*/ParseBAM/FINALIZED/*')),
        'truncated':any(x['plotted']<x['allsites'] or (x['filtered_total'] is not None and len(x['filtered'])<x['filtered_total']) for x in comparisons)}
    result['warnings']=warnings_for(result)
    return result

def main():
    p=argparse.ArgumentParser(description=__doc__)
    p.add_argument('--root',type=Path,required=True);p.add_argument('--output',type=Path,required=True)
    p.add_argument('--title',default='ModTrace — scientific report')
    p.add_argument('--config',type=Path,help='Trusted pipeline config text, optional provenance (never executed)')
    a=p.parse_args()
    if not a.root.is_dir():p.error(f'Missing result directory: {a.root}')
    data=build(a.root.resolve(),a.title,a.config)
    payload=json.dumps(data,ensure_ascii=False,separators=(',',':')).replace('<','\\u003c').replace('>','\\u003e').replace('&','\\u0026')
    page=HTML_TEMPLATE.replace('__TITLE__',html.escape(a.title,quote=True)).replace('__DATA__',payload)
    a.output.parent.mkdir(parents=True,exist_ok=True)
    tmp=None
    try:
        with tempfile.NamedTemporaryFile('w',dir=a.output.parent,prefix='.modtrace-report-',suffix='.html',delete=False,encoding='utf-8') as f:
            f.write(page);tmp=Path(f.name)
        os.replace(tmp,a.output)
    finally:
        if tmp and tmp.exists():tmp.unlink()
    print(a.output)
    print(f'ModTrace REPORT: samples={len(data["samples"])} comparisons={len(data["comparisons"])} candidates={len(data["candidates"])} warnings={len(data["warnings"])}')

if __name__=='__main__':main()
```
