## Supplementary material for "Enhanced Tet-assisted Pyridine Borane Sequencing enables quantitative 5-methylcytosine profiling in DNA and RNA": SI_RNA-TAPS_pipeline: stage_summary.py

```
#!/usr/bin/env python3
# Created by Serhiy Voychuk (svoychuk@hotmail.com), Dr. Pascal Giehr group, LMU, Munchen, 2026
"""Compact, exact summaries of existing matrices; never reads BAM or changes calls."""
import argparse,csv,gzip,json,os,tempfile,sys
sys.path.insert(0,str(__import__("pathlib").Path(__file__).resolve().parents[1]/"utils"))
from dss_writer import sha256
from pathlib import Path
from collections import defaultdict,Counter

DEPTHS=(1,3,5,10,20)
TRANS=str.maketrans('ACGTN','TGCAN')

def rows(path):
    with (gzip.open if str(path).endswith('.gz') else open)(path,'rt',newline='') as f:
        yield from csv.DictReader(f,delimiter='\t')

def atomic(path,data):
    path=Path(path);path.parent.mkdir(parents=True,exist_ok=True)
    with tempfile.NamedTemporaryFile('w',dir=path.parent,delete=False) as f:
        tmp=Path(f.name);json.dump(data,f,indent=2,allow_nan=False)
    try: os.replace(tmp,path)
    finally: tmp.unlink(missing_ok=True)

def identity(path):
    p=Path(path);s=p.stat();return {'path':str(p.resolve()),'size':s.st_size,'mtime_ns':s.st_mtime_ns}

class Reference:
    """Indexed uncompressed FASTA; cache one contig, not all genome sequences."""
    def __init__(self,path):
        self.path=Path(path);self.idx={};self.cached=None;self.seq=''
        if self.path.suffix=='.gz':raise ValueError('Use an uncompressed indexed FASTA for reporting')
        with open(str(path)+'.fai') as f:
            for line in f:
                name,n,offset,bases,width,*_=line.split('\t');self.idx[name]=tuple(map(int,(n,offset,bases,width)))
    def get(self,ch):
        if ch!=self.cached:
            n,o,b,w=self.idx[ch]
            with self.path.open('rb') as f:
                f.seek(o);self.seq=f.read(((n+b-1)//b)*w).replace(b'\n',b'').replace(b'\r',b'')[:n].decode('ascii').upper()
            if len(self.seq)!=n:raise ValueError(f'FASTA index mismatch: {ch}')
            self.cached=ch
        return self.seq

def context(seq,pos,strand):
    i=pos-1; tri=seq[i:i+3] if strand=='+' else seq[max(0,i-2):i+1].translate(TRANS)[::-1]
    if len(tri)<2 or tri[0]!='C':return 'Unknown'
    if tri[1]=='G':return 'CpG'
    if len(tri)!=3 or tri[1] not in 'ACT' or tri[2] not in 'ACGT':return 'Unknown'
    return 'CHG' if tri[2]=='G' else 'CHH'

def target(r,seq_type,chemistry,reference):
    b,s=r['ref_base'],r['strand']
    if b=='C' and s=='+': n=int(r['C'])+int(r['T']);x=int(r['T'])
    elif b=='G' and s=='-' and reference=='RefGenome':n=int(r['G'])+int(r['A']);x=int(r['A'])
    else:n=x=0
    if seq_type=='DNA' and chemistry=='BS':x=n-x
    if 'informative_coverage' in r or 'target_count' in r:
        if (int(r['informative_coverage']),int(r['target_count']))!=(n,x):raise ValueError('Canonical target counts disagree with declared semantics')
    return n,x

def aggregate(path,ref,seq_type,chemistry,reference,compartments):
    stats=defaultdict(lambda:[0,0,0,0.,0]); coverage=defaultdict(lambda:[0,0]); spectrum=Counter(); hist=Counter()
    total=0; before=identity(path)
    for r in rows(path):
        ch=r['chr'];pos=int(r['pos']);s=r['strand'];b=r['ref_base'];v=[int(r[k]) for k in 'ACGTN'];cov=int(r['coverage'])
        if min(v)<0 or sum(v)!=cov or r['cell_id']!='BULK' or s not in ('+','-'):raise ValueError(f'Invalid bulk row: {ch}:{pos}')
        seq=ref.get(ch)
        if not 1<=pos<=len(seq) or seq[pos-1]!=b:raise ValueError(f'Reference mismatch: {ch}:{pos}')
        total+=1;comp=compartments.get(ch,'Unassigned');n,x=target(r,seq_type,chemistry,reference)
        for scope,label in [('all','All'),('sequence',ch),('compartment',comp)]:
            coverage[scope,label][0]+=1;coverage[scope,label][1]+=cov
            # Transcriptome contains many thousands of short sequences. Keep exact
            # per-transcript total coverage, but detailed spectra and depth tiers
            # at global/compartment level; full matrices preserve every site.
            if scope=='sequence' and reference=='RefTranscriptome':continue
            for obs,count in zip('ACGTN',v):
                if count:spectrum[scope,label,s,b,obs]+=count
            if n:
                ctx=context(seq,pos,s)
                for c in ('All',ctx):
                    for depth in DEPTHS:
                        if n>=depth:
                            z=stats[scope,label,c,depth];z[0]+=1;z[1]+=x;z[2]+=n;z[3]+=x/n;z[4]+=cov
                if scope=='all':hist[min(9,int(10*x/n))]+=1
    if identity(path)!=before:raise ValueError('Matrix changed while reading')
    return {'input':before,'rows':total,'coverage':[dict(scope=k[0],group=k[1],rows=v[0],coverage=v[1]) for k,v in sorted(coverage.items())], 'targets':[dict(scope=k[0],group=k[1],context=k[2],min_depth=k[3],sites=v[0],X=v[1],N=v[2],weighted_percent=100*v[1]/v[2],mean_site_percent=100*v[3]/v[0],raw_coverage=v[4]) for k,v in sorted(stats.items())], 'spectrum':[dict(scope=k[0],group=k[1],strand=k[2],reference=k[3],observed=k[4],count=v) for k,v in sorted(spectrum.items()) if v], 'fraction_histogram':[hist[i] for i in range(10)]}

def native_summary(path,chemistry,compartments):
    stats=defaultdict(lambda:[0,0,0,0.]);before=identity(path);covered=0
    with (gzip.open if str(path).endswith('.gz') else open)(path,'rt') as f:
        for line in f:
            ch,p,strand,ms,us,ctx,*rest=line.rstrip('\n').split('\t')
            m,u=int(ms),int(us)
            if min(m,u)<0 or strand not in ('+','-') or int(p)<1:raise ValueError(f'Invalid native CX row: {ch}:{p}')
            n=m+u
            if not n:continue
            covered+=1;x=m if chemistry=='BS' else u
            ctx='CpG' if ctx in ('CG','CpG') else ctx if ctx in ('CHG','CHH') else 'Unknown'
            for scope,label in [('all','All'),('sequence',ch),('compartment',compartments.get(ch,'Unassigned'))]:
                for c in ('All',ctx):
                    for d in DEPTHS:
                        if n>=d:
                            z=stats[scope,label,c,d];z[0]+=1;z[1]+=x;z[2]+=n;z[3]+=x/n
    if identity(path)!=before:raise ValueError('CX report changed while reading')
    return {'input':before,'source':'CLASSIC_BISMARK_CX','chemistry':chemistry,'rows':covered,'targets':[dict(scope=k[0],group=k[1],context=k[2],min_depth=k[3],sites=v[0],X=v[1],N=v[2],weighted_percent=100*v[1]/v[2],mean_site_percent=100*v[3]/v[0]) for k,v in sorted(stats.items())]}

def comparison(path):
    groups=Counter();total=0;strict=0;before=identity(path)
    for r in rows(path):
        total+=1
        strict+=r.get('pass_strict','').lower() in ('true','1') or r.get('classification')=='Strict'
        for key in ('chr','genomic_chr','cytosine_context','motif_7mer','feature_class','gene_biotype','classification'):
            if r.get(key):groups[key,r[key]]+=1
    if identity(path)!=before:raise ValueError('Comparison changed while reading')
    return {'input':before,'rows':total,'strict_total':strict,'groups':[dict(dimension=k[0],value=k[1],count=v) for k,v in sorted(groups.items())]}

def comparison_main(argv):
    p=argparse.ArgumentParser(description='Collect exact candidate group counts from a completed FindEdits comparison')
    p.add_argument('--filtered',type=Path,required=True);a=p.parse_args(argv)
    out=a.filtered.with_name(a.filtered.name.replace('.UnifiedFiltered.tsv.gz','.report_summary.json'))
    if out==a.filtered:p.error('Expected a .UnifiedFiltered.tsv.gz input')
    atomic(out,comparison(a.filtered))
    print(f'Comparison summary: {out}')

def main():
    import sys
    if len(sys.argv)>1 and sys.argv[1]=='comparison':return comparison_main(sys.argv[2:])
    p=argparse.ArgumentParser(description=__doc__);p.add_argument('--sample-dir',type=Path,required=True);p.add_argument('--reference-fasta',type=Path,required=True);p.add_argument('--seq-type',choices=['DNA','RNA'],required=True);p.add_argument('--chemistry',required=True);p.add_argument('--reference',choices=['RefGenome','RefTranscriptome'],required=True);p.add_argument('--native-summary',type=Path);p.add_argument('--native-cx',type=Path,help='Optional original classic Bismark CX report, never rewritten');p.add_argument('--compartments',type=Path,help='JSON object mapping exact reference sequence IDs to compartment labels');a=p.parse_args()
    if a.seq_type=='DNA' and a.chemistry not in ('BS','TAPS'):p.error('DNA requires explicit BS or TAPS chemistry')
    ref=Reference(a.reference_fasta);comp=json.loads(a.compartments.read_text()) if a.compartments else {}
    if not isinstance(comp,dict) or any(k not in ref.idx or not isinstance(v,str) for k,v in comp.items()):p.error('Invalid compartment mapping')
    name=a.sample_dir.name;parsed=a.sample_dir/'ParseBAM';result={'schema':'modtrace-stage-summary-1','sample':name,'seq_type':a.seq_type,'chemistry':a.chemistry,'reference':a.reference,'reference_input':identity(a.reference_fasta),'compartments':comp,'signal':'modified' if a.seq_type=='DNA' else 'observed_conversion','classes':{}}
    for cls,prefix in [('ALL',''),('NH1','NH1_'),('NHgt1','NHgt1_')]:
        if a.seq_type=='DNA' and cls!='ALL':continue
        f=parsed/f'{name}_{prefix}bulk_matrix.tsv.gz'
        if not f.is_file():raise FileNotFoundError(f)
        result['classes'][cls]=aggregate(f,ref,a.seq_type,a.chemistry,a.reference,comp)
    if a.native_cx:
        if a.seq_type!='DNA':p.error('Native CX requires DNA')
        if a.native_summary:
            provenance=json.loads((a.native_summary.parent/'provenance.json').read_text())
            if provenance['sample']!=name or provenance['chemistry']!=a.chemistry or sha256(a.native_cx)!=provenance['input_sha256'] or sha256(a.reference_fasta)!=provenance['reference_sha256'] or comp!=provenance['compartments']:raise ValueError('Native provenance mismatch')
            for file,digest in provenance['files'].items():
                if sha256(a.native_summary.parent/file)!=digest:raise ValueError('Native output checksum mismatch: '+file)
            result['native']=json.loads(a.native_summary.read_text());result['native']['input']=identity(a.native_cx)
        else:result['native']=native_summary(a.native_cx,a.chemistry,comp)
    atomic(parsed/f'{name}.report_summary.json',result)
    print(f'{name}: report summary written')
if __name__=='__main__':main()
```
