## Supplementary material for "Enhanced Tet-assisted Pyridine Borane Sequencing enables quantitative 5-methylcytosine profiling in DNA and RNA": SI_RNA-TAPS_pipeline: run_pipeline.sh

```
#!/usr/bin/env bash
# Created by Serhiy Voychuk (svoychuk@hotmail.com), Dr. Pascal Giehr group, LMU, Munchen, 2026
# Orchestration only. No alignment/trim/parsing/statistical algorithms here.
set -euo pipefail
BASE="$(cd "$(dirname "${BASH_SOURCE[0]}")" && pwd -P)"
help(){ cat <<'HELP'
ModTrace DNA / RNA Pipeline — 0.1.0-rc3
====================================

USAGE
  bash run_pipeline.sh CONFIG [STAGE] [OPTIONS]
  bash run_pipeline.sh CONFIG                    Run the FULL pipeline
  bash run_pipeline.sh --install [--star|--bismark] [--dry-run]
                                                Install supported workflow environments
  bash run_pipeline.sh CONFIG --prepare-reference [--dry-run]
  bash run_pipeline.sh --uninstall [--all] [--dry-run] [--yes]
  bash run_pipeline.sh --help                    This guide
  bash run_pipeline.sh --aligners_list           Supported aligners
  bash run_pipeline.sh --make_env PROFILE         Create conda profiles (see below)
  bash run_pipeline.sh --env-status               List configured profile environments
  bash run_pipeline.sh --set-env PROFILE NAME     Register and validate a name or prefix
  bash run_pipeline.sh --check-env PROFILE        Revalidate an environment

STAGES (choose one; default: --all)
  --qc-only           Validate RAW paired FASTQ, repair if needed, run FastQC
  --trim-only         Trim ready FASTQ; skips when TRIMMING_REQUIRED=FALSE
  --align-only        Align trimmed FASTQ, otherwise QC-ready/raw FASTQ
  --filter-only       Filter aligned BAM via samtools view -F (default in CONFIG)
  --library-check-only  Check RNA library type using filtered NH1 reads
  --detect-only         Deprecated alias for --library-check-only
  --dedup-only        Deduplicate filtered BAM (CONFIG: FALSE / TRUE / CUSTOM)
  --parse-only        Parse filtered/deduplicated BAM into coverage/DSS tables
  --findedits-only    Compare samples in BOTH directions; FindEdits + annotations
  --report-only       Assemble HTML report from available run data
  --all               RAW FASTQ -> QC -> optional trimming -> alignment ->
                      filtering -> RNA strandedness detection -> optional dedup -> parsing -> sites -> report

OVERRIDES (CLI takes precedence over CONFIG)
  --sample NAME             Process one library (cross-library comparisons skipped)
  --in DIR                  Existing intermediate input root for single stages
  --out DIR                 Output root (also sets log and scratch below DIR)
  -F 2308                   BAM exclusion mask; same as --filter-flags 2308
  --custom-dedup FILE       Use custom dedup implementation (implies CUSTOM)
  --backend LOCAL|SLURM     Override EXECUTION_BACKEND from CONFIG
  --dry-run                 Preview jobs; do not submit or write
  --validate                Validate config/input paths; do not run tools

ENVIRONMENT MANAGEMENT (separate environments, not a monolith)
  --install                   Install core, qc, trim, star and bismark
  --install --star            Install core, qc, trim and star
  --install --bismark         Install core, qc, trim and bismark
  --make_env all|core|qc|trim|star|bismark|bwa
                      Create named conda environment(s) using environment/profiles
  --make_env all --dry-run   Preview install commands without modifying environments
  --env-status             Display env_settings.sh entries and last validation states
  --set-env PROFILE NAME   Resolve and validate an existing environment name/prefix
  --check-env PROFILE      Recheck and update true/false in env_settings.sh
  Missing environment stops a real run before SLURM submission.
  env_settings.sh is separate from sample CONFIG and can be customized.
  bash environment/check_environment.sh --profile star
                      Check active environment for a specific profile
  (Existing environments are never overwritten by --make_env.)

OPTIONAL UTILITY (not part of the end-to-end workflow)
  bash run_pipeline.sh --make_bed CONFIG --in DIR --out DIR

AVAILABLE ALIGNERS
  bash run_pipeline.sh --aligners_list
  bash aligners/run_star.sh --help
  bash aligners/run_bismark.sh --help
  bash aligners/run_bwa_mem2.sh --help
  bash aligners/run_bwa_meth.sh --help
  (Standalone worker options and dependencies: README.md)

CONFIGURATION
  All path roots, FASTQ masks, reference files, worker paths, threads and
  MAX_PARALLEL_JOBS are defined in CONFIG; CLI overrides selected roots/flags.
  Stage environments are selected from environment/env_settings.sh.
  EXECUTION_BACKEND=SLURM (default) or LOCAL. Both call the same stage workers.
  On both backends the dispatcher uses conda run -p with the validated prefix.
  CONFIG is a trusted Bash file, loaded with source.

EXAMPLES
  bash run_pipeline.sh configs/star_genome.sh --validate
  bash run_pipeline.sh configs/star_genome.sh --dry-run
  bash run_pipeline.sh configs/star_genome.sh --filter-only -F 2308
  bash run_pipeline.sh configs/star_genome.sh --backend LOCAL --qc-only
HELP
}
aligners_list(){ cat <<'HELP'
ALIGNERS
  STAR       RNA / reference genome or transcriptome
             bash aligners/run_star.sh --help
  BISMARK    DNA / bisulfite-converted libraries
             bash aligners/run_bismark.sh --help
  BWA_MEM2   DNA / native TAPS alignment
             bash aligners/run_bwa_mem2.sh --help
  BWA_METH   DNA / conversion-aware alignment
             bash aligners/run_bwa_meth.sh --help

Set ALIGNER in CONFIG; for mixed DNA cohorts, the 7th SAMPLES field overrides it.
NOTE: Release acceptance scope: classic BISMARK DNA BS/TAPS and STAR RNA.
BWA adapters are preserved for development; integrated DNA execution accepts only classic BISMARK.
HELP
}
# Shared execution lock for real analyses; exclusive for installation/removal/build.
# Dry runs and help never create state. Direct worker commands are not covered.
lock_installation(){
 local mode="$1"
 [[ ! -L "$BASE/.modtrace" ]] || { echo 'Unsafe state directory' >&2;exit 3; }
 mkdir -p "$BASE/.modtrace"
 [[ ! -L "$BASE/.modtrace/lifecycle.lock" ]] || exit 3
 # NFS implements flock using record locks: shared locks require read access.
 exec 9<>"$BASE/.modtrace/lifecycle.lock" || { echo 'Cannot open ModTrace lifecycle lock' >&2;exit 3; }
 local rc=0
 flock "$mode" -n -E 75 9 || rc=$?
 if (( rc == 75 ));then
   echo 'ModTrace is busy; finish active runs before this operation' >&2;exit 3
 elif (( rc != 0 ));then
   echo "ModTrace lifecycle lock failed (flock exit $rc): $BASE/.modtrace/lifecycle.lock" >&2;exit 3
 fi
}
readonly_request(){ local a;for a in "$@"; do [[ "$a" != --dry-run && "$a" != --help && "$a" != -h ]] || return 0;done;return 1; }
case "${1:-}" in
 --uninstall) shift; if ! readonly_request "$@";then lock_installation -x;fi; exec python3 "$BASE/utils/installation/resource_manifest.py" uninstall "$@";;
 --version) echo "ModTrace 0.1.0-rc3";exit 0;;
 -h|--help) help; exit 0;;
 --install) shift; if ! readonly_request "$@";then lock_installation -x;fi; exec bash "$BASE/environment/install.sh" "$@";;
 --make_env)
   shift
   if ! readonly_request "$@";then lock_installation -x;fi
   exec bash "$BASE/environment/create_env.sh" "$@"
   ;;
 --aligners_list|--aligners-list) aligners_list; exit 0;;
 --env-status) shift; exec bash "$BASE/environment/manage_env.sh" --status "$@";;
 --set-env) shift; exec bash "$BASE/environment/manage_env.sh" --set "$@";;
 --check-env) shift; exec bash "$BASE/environment/manage_env.sh" --check "$@";;
esac
if [[ "${1:-}" == --make_bed ]];then
 shift;(($#)) || { echo 'Usage: --make_bed CONFIG --in DIR --out DIR' >&2;exit 2; }
 CONFIG="$1";shift;[[ -f "$CONFIG" ]] || exit 2
 source "$CONFIG";exec python3 "${POSTPROCESS_SCRIPT:?POSTPROCESS_SCRIPT required}" --mode bed "$@"
fi
(($#)) || { help;exit 2; }
CONF="$1";shift
# Resolve bundled example names only when the requested local path is absent.
if [[ ! -e "$CONF" && "$CONF" != */* && -f "$BASE/configs/$CONF" ]]; then CONF="$BASE/configs/$CONF"; fi
[[ -s "$CONF" ]] || { echo "Missing config $CONF" >&2;exit 2; };CONF="$(realpath "$CONF")"
if [[ "${1:-}" == --prepare-reference ]];then
 shift; if ! readonly_request "$@";then lock_installation -x;fi
 exec bash "$BASE/utils/reference/prepare_reference.sh" "$CONF" "$@"
fi
MODE=--all;ONLY_SAMPLE='';IN_OVERRIDE='';OUT_OVERRIDE='';FILTER_OVERRIDE='';DEDUP_OVERRIDE='';BACKEND_OVERRIDE='';DRY=0;VALIDATE=0
while (($#));do case "$1" in
 --dedup-only) MODE="$1";shift; if (($#)) && [[ "$1" != -* ]];then DEDUP_OVERRIDE="$1";shift;fi;;
 --qc-only|--trim-only|--align-only|--filter-only|--library-check-only|--detect-only|--parse-only|--findedits-only|--report-only|--all) MODE="$1";shift;;
 --backend) (($#>=2)) || { echo "Missing value for --backend" >&2;exit 2; };BACKEND_OVERRIDE="$2";shift 2;;
 --sample) ONLY_SAMPLE="$2";shift 2;; --in) IN_OVERRIDE="$2";shift 2;; --out) OUT_OVERRIDE="$2";shift 2;;
 --filter-flags|-F) FILTER_OVERRIDE="$2";shift 2;;
 -F[0-9]*) FILTER_OVERRIDE="${1#-F}";shift;; --custom-dedup) DEDUP_OVERRIDE="$2";shift 2;;
 --dry-run) DRY=1;shift;; --validate) VALIDATE=1;shift;; *)echo "Unknown flag $1" >&2;exit 2;; esac;done
# Config can use BASE for repository-local script paths. All runtime file paths still come from config.
source "$CONF"
EXECUTION_BACKEND="${BACKEND_OVERRIDE:-${EXECUTION_BACKEND:-SLURM}}"
EXECUTION_BACKEND="${EXECUTION_BACKEND^^}"
[[ "$EXECUTION_BACKEND" == LOCAL || "$EXECUTION_BACKEND" == SLURM ]] || { echo "EXECUTION_BACKEND must be LOCAL or SLURM" >&2; exit 2; }
# Load separately managed profile registry. CONFIG may override ENV_SETTINGS_FILE.
ENV_SETTINGS_FILE="${ENV_SETTINGS_FILE:-$BASE/environment/env_settings.sh}"
[[ -s "$ENV_SETTINGS_FILE" ]] || { echo "Missing env settings: $ENV_SETTINGS_FILE" >&2; exit 3; }
source "$ENV_SETTINGS_FILE"
FASTQC_ENV="${ENV_QC:-}"; TRIM_ENV="${ENV_TRIM:-}"; BULK_ENV="${ENV_CORE:-}"
STAR_ENV="${ENV_STAR:-}"; BISMARK_ENV="${ENV_BISMARK:-}"; BWA_ENV="${ENV_BWA:-}"
FILTER_ENV="${ENV_CORE:-}"; DEDUP_ENV="${ENV_CORE:-}"; PARSE_ENV="${ENV_CORE:-}"
FINDEDITS_ENV="${ENV_CORE:-}"; REPORT_ENV="${ENV_CORE:-}"
[[ -z "$OUT_OVERRIDE" ]] || { WORK_DIR="$OUT_OVERRIDE"; LOG_DIR="$WORK_DIR/logs"; SCRATCH_ROOT="$WORK_DIR/scratch"; }
: "${WORK_DIR:?WORK_DIR required}" "${LOG_DIR:?LOG_DIR required}" "${MAX_PARALLEL_JOBS:?MAX_PARALLEL_JOBS required}" "${SEQ_TYPE:?}" "${SAMPLES:?}"
[[ "$WORK_DIR" == /* && "$LOG_DIR" == /* ]] || { echo 'WORK_DIR/LOG_DIR must be absolute' >&2;exit 3; }
[[ "$MAX_PARALLEL_JOBS" =~ ^[1-9][0-9]*$ ]] || { echo 'MAX_PARALLEL_JOBS must be positive' >&2;exit 3; }
if [[ "$MODE" == --all && -n "$IN_OVERRIDE" && "$(realpath -m "$IN_OVERRIDE")" != "$(realpath -m "$WORK_DIR")" ]];then echo '--all requires one output/input work root; --in is for standalone stages' >&2;exit 3;fi
[[ -z "$FILTER_OVERRIDE" || "$FILTER_OVERRIDE" =~ ^[0-9]+$ ]] || { echo 'Invalid -F flags' >&2;exit 3; }
if [[ -n "${SMOKE_TEST_ROOT:-}" ]];then
 root="$(realpath -m "$SMOKE_TEST_ROOT")";out="$(realpath -m "$WORK_DIR")"
 [[ "$out" == "$root"/* ]] || { echo "Refuse work outside SMOKE_TEST_ROOT: $out" >&2;exit 3; }
fi
SCRIPT="${STAGE_SCRIPT:?STAGE_SCRIPT required}"
[[ -s "$SCRIPT" ]] || { echo "Missing stage dispatcher $SCRIPT" >&2;exit 3; }
# All scripts are supplied by config. Validate only those needed for each requested branch.
if [[ "$MODE" == --all || "$MODE" == --qc-only ]];then : "${FASTQC_STARTER:?}" "${FASTQC_SCRIPT:?}";fi
if [[ "$MODE" == --all || "$MODE" == --trim-only ]];then : "${TRIM_SCRIPT:?}";fi
SAMPLE_NAMES=();SAMPLE_DIRS=();SAMPLE_ALIGNERS=();
for entry in "${SAMPLES[@]}";do
 IFS=',' read -r sample cell platform chemistry time fastqdir specific_aligner <<< "$entry"
 [[ "$sample" =~ ^[A-Za-z0-9_.-]+$ && -n "$fastqdir" ]] || { echo "Invalid SAMPLES entry $entry" >&2;exit 3; }
 [[ -z "$ONLY_SAMPLE" || "$ONLY_SAMPLE" == "$sample" ]] || continue
 effective_aligner="${specific_aligner:-${ALIGNER:-}}"
 if [[ "${SEQ_TYPE^^}" == DNA && ( "${effective_aligner^^}" != BISMARK || ! "${chemistry^^}" =~ ^(BS|TAPS)$ ) ]];then
  echo "Release DNA workflow requires classic BISMARK and BS/TAPS chemistry: $sample" >&2;exit 3
 fi
 SAMPLE_NAMES+=("$sample");SAMPLE_DIRS+=("$fastqdir");SAMPLE_ALIGNERS+=("$effective_aligner")
done
((${#SAMPLE_NAMES[@]}>0)) || [[ "$MODE" == --report-only ]] || { echo 'No selected samples' >&2;exit 3; }
: "${R1_MASK_TEMPLATE:?}" "${R2_MASK_TEMPLATE:?}"
[[ "$R1_MASK_TEMPLATE" == *'${SAMPLE}'* || "$R1_MASK_TEMPLATE" == *'{sample}'* ]] || { echo 'R1 mask needs SAMPLE' >&2;exit 3; }
[[ "$R2_MASK_TEMPLATE" == *'${SAMPLE}'* || "$R2_MASK_TEMPLATE" == *'{sample}'* ]] || { echo 'R2 mask needs SAMPLE' >&2;exit 3; }
check_raw(){
 local s="$1" d="$2" x y; x="${R1_MASK_TEMPLATE//\$\{SAMPLE\}/$s}";y="${R2_MASK_TEMPLATE//\$\{SAMPLE\}/$s}";x="${x//\{sample\}/$s}";y="${y//\{sample\}/$s}"
 local -a a=() b=();mapfile -t a < <(compgen -G "$d/$x" || true);mapfile -t b < <(compgen -G "$d/$y" || true)
 ((${#a[@]}==1&&${#b[@]}==1)) || { echo "FAIL missing or ambiguous $s $d/$x $d/$y" >&2;return 3; }
 [[ -f "${a[0]}" && -r "${a[0]}" && -s "${a[0]}" && -f "${b[0]}" && -r "${b[0]}" && -s "${b[0]}" ]] || { echo "FAIL unreadable or empty FASTQ for $s" >&2;return 3; }
 [[ ! "${a[0]}" -ef "${b[0]}" ]] || { echo "FAIL identical mate files for $s" >&2;return 3; }
 if [[ -n "${SMOKE_TEST_ROOT:-}" ]];then
  local rt p1 p2;rt="$(realpath -m "$SMOKE_TEST_ROOT")";p1="$(realpath "${a[0]}")";p2="$(realpath "${b[0]}")"
  [[ "$p1" == "$rt"/* && "$p2" == "$rt"/* ]] || { echo 'FULL DATA GUARD: FASTQ outside test root' >&2;return 3; }
 fi
 echo "INPUT $s ${a[0]} ${b[0]}"
}
if [[ "$MODE" == --all || "$MODE" == --qc-only || "$MODE" == --trim-only || "$MODE" == --align-only ]]; then
  for i in "${!SAMPLE_NAMES[@]}";do check_raw "${SAMPLE_NAMES[i]}" "${SAMPLE_DIRS[i]}";done
fi
if [[ "$MODE" == --all || "$MODE" == --align-only || "$MODE" == --parse-only ]]; then
 [[ -n "${REF_FASTA:-}" ]] || { echo 'REF_FASTA is required' >&2; exit 3; }
fi
check_script(){ local key="$1" path="${!1:-}"; [[ -f "$path" && -r "$path" && -s "$path" ]] || { echo "Missing required script $key: $path" >&2;exit 3; }; }
case "$MODE" in
 --all|--qc-only) check_script FASTQC_STARTER; check_script FASTQC_SCRIPT;;
esac
if [[ "$MODE" == --all || "$MODE" == --trim-only ]];then
 [[ "${TRIMMING_REQUIRED:-TRUE}" == FALSE ]] || check_script TRIM_SCRIPT
fi
if [[ "$MODE" == --all || "$MODE" == --filter-only ]];then check_script FILTER_SCRIPT;fi
if [[ "$MODE" == --all || "$MODE" == --parse-only ]];then
 for key in PARSE_SCRIPT RNA_DETECT_SCRIPT TX_PARSE_SCRIPT SPLIT_NH_SCRIPT MERGE_NH_SCRIPT MATRIX_VALIDATE_SCRIPT FINALIZE_SCRIPT DNA_PARSE_SCRIPT;do check_script "$key";done
fi
if [[ "${SEQ_TYPE^^}" == RNA && ( "$MODE" == --all || "$MODE" == --library-check-only || "$MODE" == --detect-only || "$MODE" == --dedup-only ) ]];then check_script RNA_DETECT_SCRIPT;fi
if [[ "$MODE" == --all || "$MODE" == --dedup-only ]];then
 if [[ "${DEDUP_OVERRIDE:-${REMOVE_DUPLICATES:-FALSE}}" == CUSTOM ]];then check_script DEDUP_SCRIPT;fi
fi
if [[ "$MODE" == --all || "$MODE" == --findedits-only ]];then check_script FINDEDITS_SCRIPT;fi
if [[ "$MODE" == --all || "$MODE" == --report-only ]];then check_script REPORT_SCRIPT;fi
if [[ "$MODE" == --all || "$MODE" == --align-only || "$MODE" == --parse-only || "$MODE" == --findedits-only || "$MODE" == --library-check-only || "$MODE" == --detect-only || ( "$MODE" == --dedup-only && "${SEQ_TYPE^^}" == RNA ) ]];then
 [[ -s "${REF_FASTA:-}" && -s "${REF_FASTA:-}.fai" ]] || { echo "Missing reference FASTA or FAI: ${REF_FASTA:-}; see docs/REFERENCE_PREPARATION.md" >&2;exit 3; }
 args=(--reference "$REF_FASTA" --annotation "${ANNOTATION_GFF:-}" --snp-bed "${SNP_BED:-NONE}")
 if [[ "$MODE" != --align-only || "${SEQ_TYPE^^}" == RNA ]];then args+=(--require-annotation);fi
 validator="$BASE/utils/validation/validate_inputs.py"
 if [[ "$MODE" == --all || "$MODE" == --align-only ]];then
  declare -A checked_aligners=()
  for aln in "${SAMPLE_ALIGNERS[@]}";do
   aln="${aln^^}";[[ -z "${checked_aligners[$aln]:-}" ]] || continue;checked_aligners[$aln]=1
   case "$aln" in
    STAR) check_script STAR_SCRIPT; extra=(--aligner STAR --index "${ALIGN_INDEX:?}"); [[ "${STAR_TRANSCRIPTOME_PROJECTION:-FALSE}" != TRUE ]] || extra+=(--projection);;
    BISMARK) check_script BISMARK_SCRIPT;extra=(--aligner BISMARK --index "${BISMARK_GENOME:?}");;
    *) echo "Unsupported integrated aligner: $aln" >&2;exit 3;;
   esac
   python3 "$validator" "${args[@]}" "${extra[@]}" || exit 3
  done
 else python3 "$validator" "${args[@]}" || exit 3;fi
fi
# Full cohort runs require a fresh output root, disjoint from input resources.
# Standalone stages retain their established input/output semantics.
OWN_OUTPUT=0
if [[ "$MODE" == --all && -z "$ONLY_SAMPLE" ]];then
 out_real=$(realpath -m "$WORK_DIR")
 if [[ -e "$WORK_DIR" || -L "$WORK_DIR" ]];then echo "Output already exists: $WORK_DIR; choose a new output directory with --out" >&2;exit 3;fi
 for input in "$CONF" "${REF_FASTA:-}" "${ANNOTATION_GFF:-}" "${ALIGN_INDEX:-}" "${BISMARK_GENOME:-}" "${SNP_BED:-}" "${SAMPLE_DIRS[@]}";do
  [[ -n "$input" && "$input" != NONE ]] || continue
  path=$(realpath -m "$input")
  [[ "$path" != "$out_real" && "$path" != "$out_real/"* && "$out_real" != "$path/"* ]] || { echo "Output overlaps input: $path" >&2;exit 3; }
 done
 if [[ "$out_real" == "$BASE/"* && "$out_real" == "$WORK_DIR" && "$(realpath -m "$LOG_DIR")" == "$out_real/"* && "$(realpath -m "${SCRATCH_ROOT:-$WORK_DIR/scratch}")" == "$out_real/"* ]];then OWN_OUTPUT=1;fi
fi
if ((DRY||VALIDATE));then
 for i in "${!SAMPLE_NAMES[@]}";do echo "SAMPLE ${SAMPLE_NAMES[i]} ALIGNER ${SAMPLE_ALIGNERS[i]}";done
 if ((VALIDATE));then echo 'VALIDATE PASS (configured input paths, masks and index presence; no execution)';exit 0;fi
fi
# Resolve and validate ONLY environments needed by the requested stage.
# This is intentionally not performed in --dry-run, which is a side-effect-free plan.
needed_profiles=()
add_profile(){ local p="$1" x;for x in "${needed_profiles[@]}";do [[ "$x" != "$p" ]] || return 0;done;needed_profiles+=("$p"); }
if (( ! DRY && ! VALIDATE ));then
 lock_installation -s
 case "$MODE" in
  --qc-only) add_profile qc;;
  --trim-only) [[ "${TRIMMING_REQUIRED:-TRUE}" != FALSE ]] && add_profile trim;;
  --align-only) :;;
  --filter-only|--library-check-only|--detect-only|--dedup-only|--parse-only|--findedits-only|--report-only) add_profile core;;
  --all) add_profile qc;[[ "${TRIMMING_REQUIRED:-TRUE}" != FALSE ]] && add_profile trim;add_profile core;;
 esac
 if [[ "$MODE" == --all || "$MODE" == --align-only ]];then
  for aln in "${SAMPLE_ALIGNERS[@]}";do
   case "${aln^^}" in STAR)add_profile star;; BISMARK)add_profile bismark;; BWA_MEM2|BWA_METH)add_profile bwa;; *)echo "Unknown aligner $aln" >&2;exit 3;;esac
  done
 fi
 for profile in "${needed_profiles[@]}";do
  key="ENV_${profile^^}"; envname="${!key:-}"
  if [[ -z "$envname" ]];then
   echo "Required environment '$profile' is not configured in $ENV_SETTINGS_FILE" >&2
   echo "Use: bash environment/manage_env.sh --set $profile EXISTING_NAME" >&2
   echo "Or: bash run_pipeline.sh --make_env $profile" >&2
   exit 6
  fi
  # Validates live, silently on success; changes *_VALIDATED flag atomically.
  bash "$BASE/environment/manage_env.sh" --check "$profile" --settings "$ENV_SETTINGS_FILE" || exit 6
 done
 # --check may migrate legacy names into prefix paths. Refresh local values.
 source "$ENV_SETTINGS_FILE"
 FASTQC_ENV="${ENV_QC:-}"; TRIM_ENV="${ENV_TRIM:-}"; BULK_ENV="${ENV_CORE:-}"
 STAR_ENV="${ENV_STAR:-}"; BISMARK_ENV="${ENV_BISMARK:-}"; BWA_ENV="${ENV_BWA:-}"
 FILTER_ENV="${ENV_CORE:-}"; DEDUP_ENV="${ENV_CORE:-}"; PARSE_ENV="${ENV_CORE:-}"
 FINDEDITS_ENV="${ENV_CORE:-}"; REPORT_ENV="${ENV_CORE:-}"
fi

if (( !DRY ));then
 if ((OWN_OUTPUT));then
  python3 "$BASE/utils/installation/resource_manifest.py" start-output "$WORK_DIR" "$CONF" "${REF_FASTA:-}" "${ANNOTATION_GFF:-}" "${ALIGN_INDEX:-}" "${BISMARK_GENOME:-}" "${SAMPLE_DIRS[@]}"
 elif [[ "$MODE" == --all && -z "$ONLY_SAMPLE" ]];then
  mkdir -p "$(dirname "$WORK_DIR")"; mkdir "$WORK_DIR"
 fi
 mkdir -p "$LOG_DIR" "$WORK_DIR"
fi
# Async SLURM submission via local background sbatch --wait; bounded fan-out and stage barriers.
# Each stage is one job per library, and each stage finishes for the cohort before the next begins.
PIDS=();FAILED=0
reap_batch(){
 local p;for p in "${PIDS[@]}";do wait "$p" || FAILED=1;done
 PIDS=();if ((FAILED));then echo 'Stage batch failed; not continuing' >&2;exit 5;fi
}
submit_one(){
 local st="$1" sample="$2" control="${3:-}";local -a cmd=(env PIPELINE_STAGE_WRAPPED=1 bash "$SCRIPT" --config "$CONF" --stage "$st" --sample "$sample")
 [[ -z "$control" ]] || cmd+=(--control "$control")
 [[ -z "$IN_OVERRIDE" ]] || cmd+=(--in "$IN_OVERRIDE")
 [[ -z "$OUT_OVERRIDE" ]] || cmd+=(--out "$OUT_OVERRIDE")
 [[ -z "$FILTER_OVERRIDE" ]] || cmd+=(--filter-flags "$FILTER_OVERRIDE")
 [[ -z "$DEDUP_OVERRIDE" ]] || cmd+=(--custom-dedup "$DEDUP_OVERRIDE")
 # All job output paths are explicitly from config, not #SBATCH source directives.
 local ident="${sample}${control:+_vs_$control}"
 local job_name="modtrace_${st}_${ident}";job_name="${job_name:0:110}"
 local upper="${st^^}" cpukey memkey cpus memory
  cpukey="SBATCH_CPUS_${upper}"; memkey="SBATCH_MEM_${upper}"
  cpus="${!cpukey:-2}"; memory="${!memkey:-8G}"
 # Per-job environment selection, entirely controlled by CONFIG.
 # The dispatcher and its worker execute in the chosen environment. No worker activates conda.
 local selected_env='' env_runner="${CONDA_RUNNER:-}" sample_aligner="${ALIGNER:-}"
 case "$st" in
   qc) selected_env="${FASTQC_ENV:-}" ;;
   trim) selected_env="${TRIM_ENV:-}" ;;
   align)
     local i
     for i in "${!SAMPLE_NAMES[@]}"; do
       if [[ "${SAMPLE_NAMES[i]}" == "$sample" ]]; then sample_aligner="${SAMPLE_ALIGNERS[i]}";break;fi
     done
     case "${sample_aligner^^}" in
       STAR) selected_env="${STAR_ENV:-}";;
       BISMARK) selected_env="${BISMARK_ENV:-}";;
       BWA_MEM2|BWA_METH) selected_env="${BWA_ENV:-}";;
       *) echo "Unknown aligner for environment selection: $sample_aligner" >&2; return 2;;
     esac ;;
   filter) selected_env="${FILTER_ENV:-}";;
   detect) selected_env="${PARSE_ENV:-}";;
   dedup) selected_env="${DEDUP_ENV:-}";;
   parse) selected_env="${PARSE_ENV:-}";;
   find) selected_env="${FINDEDITS_ENV:-}";;
   report) selected_env="${REPORT_ENV:-}";;
 esac
 if [[ "${USE_STAGE_ENVS:-TRUE}" == TRUE ]]; then
   [[ -n "$selected_env" ]] || { echo "Missing environment for stage $st" >&2;return 2; }
   [[ -n "$env_runner" ]] || { echo 'Set CONDA_RUNNER in CONFIG when USE_STAGE_ENVS=TRUE' >&2;return 2; }
   cmd=("$env_runner" run --no-capture-output -p "$selected_env" "${cmd[@]}")
 fi
 if ((DRY));then printf 'PLAN %s [%s]: ' "$st" "${selected_env:-active}";printf '%q ' "${cmd[@]}";printf '\n';return;fi
 if [[ "${USE_STAGE_ENVS:-TRUE}" == TRUE ]];then
   command -v "$env_runner" >/dev/null 2>&1 || { echo "CONDA_RUNNER unavailable: $env_runner" >&2;return 2; }
 fi
 local -a opts=(--cpus-per-task="$cpus" --mem="$memory")
 [[ -z "${SLURM_PARTITION:-}" ]] || opts+=(--partition="$SLURM_PARTITION")
 [[ -z "${SLURM_QOS:-}" ]] || opts+=(--qos="$SLURM_QOS")
 if [[ "$EXECUTION_BACKEND" == LOCAL ]];then
   local logstem="$LOG_DIR/local_${st}_${ident}"
   printf 'LOCAL START %-7s %s\n' "$st" "$ident"
   if ( cd "$WORK_DIR" && "${cmd[@]}" ) >"${logstem}.out" 2>"${logstem}.err";then
     printf 'LOCAL OK    %-7s %s  logs=%s.{out,err}\n' "$st" "$ident" "$logstem"
   else
     local rc=$?
     printf 'LOCAL FAIL  %-7s %s  exit=%s  stderr=%s.err\n' "$st" "$ident" "$rc" "$logstem" >&2
     tail -n 20 "${logstem}.err" >&2 || true
     return "$rc"
   fi
 else
   command -v sbatch >/dev/null 2>&1 || { echo 'SLURM backend selected but sbatch is missing; use --backend LOCAL' >&2; return 127; }
   sbatch "${opts[@]}" --parsable --wait --job-name="$job_name" --export=ALL --chdir="$WORK_DIR" --output="$LOG_DIR/%j_${st}_${ident}.out" --error="$LOG_DIR/%j_${st}_${ident}.err" --wrap="$(printf '%q ' "${cmd[@]}")"
 fi
}
run_stage_batch(){
 local stage="$1" s
 for s in "${SAMPLE_NAMES[@]}";do
  if ((DRY));then submit_one "$stage" "$s";else submit_one "$stage" "$s" & PIDS+=("$!");((${#PIDS[@]} < MAX_PARALLEL_JOBS)) || reap_batch;fi
 done
 ((${#PIDS[@]}==0)) || reap_batch
}
run_comparisons(){
 if [[ "$MODE" == --all && -n "$ONLY_SAMPLE" ]];then echo "INFO: --all --sample executes one library; cross-sample comparisons must be run after both libraries complete";return;fi
 local pair a b
 for pair in "${COMPARE[@]:-}";do
  [[ -n "$pair" ]] || continue
  IFS=',' read -r a b <<< "$pair";[[ -n "$a" && -n "$b" ]] || exit 3
  [[ -z "$ONLY_SAMPLE" || "$ONLY_SAMPLE" == "$a" || "$ONLY_SAMPLE" == "$b" ]] || continue
  # Both orientations are intended and independently FDR-adjusted.
  for oriented in "$a,$b" "$b,$a";do
   IFS=',' read -r case_s ctrl_s <<< "$oriented"
   if ((DRY));then submit_one find "$case_s" "$ctrl_s";else submit_one find "$case_s" "$ctrl_s" & PIDS+=("$!");((${#PIDS[@]}<MAX_PARALLEL_JOBS)) || reap_batch;fi
  done
 done
 ((${#PIDS[@]}==0)) || reap_batch
}
case "$MODE" in
 --qc-only)run_stage_batch qc;; --trim-only)run_stage_batch trim;; --align-only)run_stage_batch align;; --filter-only)run_stage_batch filter;;
 --library-check-only|--detect-only)run_stage_batch detect;; --dedup-only)run_stage_batch dedup;; --parse-only)run_stage_batch parse;; --findedits-only)run_comparisons;;
 --report-only)submit_one report "${SAMPLE_NAMES[0]:-REPORT}";;
 --all)
  for st in qc trim align filter;do run_stage_batch "$st";done
  [[ "${SEQ_TYPE^^}" != RNA ]] || run_stage_batch detect
  for st in dedup parse;do run_stage_batch "$st";done
  run_comparisons; submit_one report "${SAMPLE_NAMES[0]}";;
 *)help;exit 2;;esac
if (( !DRY && OWN_OUTPUT ));then
 python3 "$BASE/utils/installation/resource_manifest.py" record-output "$WORK_DIR" || { echo 'WARNING: output ownership could not be recorded; data will be preserved' >&2; }
fi
printf 'DONE %s DRY=%s BACKEND=%s\n'  "$MODE" "$DRY" "$EXECUTION_BACKEND"
```
