## Supplementary material for "Enhanced Tet-assisted Pyridine Borane Sequencing enables quantitative 5-methylcytosine profiling in DNA and RNA": SI_RNA-TAPS_pipeline: setup_example_references.sh

```
#!/usr/bin/env bash
set -euo pipefail

if [[ $# -ne 1 || "${1:-}" == "--help" ]]; then
    echo "Usage:"
    echo "  bash setup_example_references.sh /path/to/TAIR10"
    exit 0
fi

BASE="$(cd "$(dirname "${BASH_SOURCE[0]}")" && pwd)"

SRC="$(realpath -e "$1")"

DEST="$BASE/tests/test_data/reference/RefGen"

GENOME="Arabidopsis_thaliana_TAIR10_unmasked_ensembl.fa"
GTF="Arabidopsis_thaliana.TAIR10.63.gtf.gz"

TX="$SRC/transcriptome/EnsemblPlants_63"

require_file() {
    if [[ ! -f "$1" || ! -r "$1" || ! -s "$1" ]]; then
        echo "ERROR: Missing or unreadable file: $1" >&2
        exit 1
    fi
}

safe_link() {
    local source="$1"
    local target="$2"

    if [[ -L "$target" ]] &&
       [[ "$(realpath -e "$target")" == "$(realpath -e "$source")" ]]; then

        echo "KEEP: $target"

    elif [[ -e "$target" || -L "$target" ]]; then

        echo "ERROR: Target already exists: $target" >&2
        exit 1

    else

        ln -sT "$source" "$target"
        echo "LINK: $target -> $source"

    fi
}

echo "=== Checking reference files ==="

require_file "$SRC/bismark/$GENOME"
require_file "$SRC/bismark/$GENOME.fai"
require_file "$TX/$GTF"

require_file "$TX/TAIR10_transcriptome_all.fa"
require_file "$TX/TAIR10_transcriptome_all.fa.fai"

for INDEX in \
    "$SRC/STAR_GENOME_EnsemblPlants_63" \
    "$TX/STAR_index"
do
    for FILE in Genome SA SAindex genomeParameters.txt \
        chrName.txt chrLength.txt chrStart.txt chrNameLength.txt
    do
        require_file "$INDEX/$FILE"
    done
done

for CONVERSION in CT_conversion GA_conversion; do

    DIR="$SRC/bismark/Bisulfite_Genome/$CONVERSION"

    test -d "$DIR" && test -r "$DIR" && test -x "$DIR" || {
        echo "ERROR: Missing or inaccessible directory: $DIR"
        exit 1
    }

done

echo "=== Creating symbolic links ==="

mkdir -p "$DEST"

safe_link "$SRC/bismark/$GENOME" \
    "$DEST/$GENOME"

safe_link "$SRC/bismark/$GENOME.fai" \
    "$DEST/$GENOME.fai"

safe_link "$TX/$GTF" \
    "$DEST/$GTF"

safe_link "$SRC/bismark" \
    "$DEST/Bismark"

safe_link "$SRC/STAR_GENOME_EnsemblPlants_63" \
    "$DEST/STAR_GENOME_EnsemblPlants_63"

safe_link "$TX" \
    "$DEST/EnsemblPlants_63"

echo "=== Verifying reference checksums ==="

cd "$DEST"

sha256sum -c <<'CHECKSUMS'
9eb8bf5d89b17ebd8a2ec0fe690a0fb090deb3916d32b66bd7f7d66002174cce  Arabidopsis_thaliana_TAIR10_unmasked_ensembl.fa
25c1128ce5f4a26e8b3b2809abbd022236c49378223e51571674fd625ad577a7  EnsemblPlants_63/TAIR10_transcriptome_all.fa
865e4129d57814ce2746d42d08b154899e3ae0b0bf603d7ba16a2dde35b67e48  Arabidopsis_thaliana.TAIR10.63.gtf.gz
CHECKSUMS

echo "PASS: Example references configured successfully"
```
