## Supplementary material for "Enhanced Tet-assisted Pyridine Borane Sequencing enables quantitative 5-methylcytosine profiling in DNA and RNA": SI_RNA-TAPS_pipeline: check_example_results.py

```
#!/usr/bin/env python3
# Created by Serhiy Voychuk (svoychuk@hotmail.com), Dr. Pascal Giehr group, LMU, Munchen, 2026
"""Compare reference example tested-site counts and candidate identities."""
import argparse,csv,gzip,json
from pathlib import Path
p=argparse.ArgumentParser(description=__doc__);p.add_argument('--run',type=Path,required=True);p.add_argument('--example',required=True);a=p.parse_args()
expected=json.loads((Path(__file__).resolve().parent/'test_data/expected_results.json').read_text())[a.example]['contrasts'];failed=0
for key,e in sorted(expected.items()):
 prefix=key.split('/')[-1];base=a.run/'FindEdits'/key
 try:
  with gzip.open(base/(prefix+'.AllSites.tsv.gz'),'rt') as f:tested=sum(1 for _ in csv.DictReader(f,delimiter='\t'))
  with gzip.open(base/(prefix+'.UnifiedFiltered.tsv.gz'),'rt') as f:rows=list(csv.DictReader(f,delimiter='\t'))
  obs={'tested':tested,'permissive':len(rows),'strict':sum(x['pass_strict']=='True' for x in rows),'candidate_keys':sorted([[x['chr'],int(x['pos']),x['strand'],x['ref_base'],x['classification']] for x in rows])}
  ok=obs==e
 except (OSError,ValueError,KeyError) as err:
  print('ERROR',key,err);ok=False
 print('PASS' if ok else 'FAIL',key)
 failed+=not ok
print(f'{len(expected)-failed}/{len(expected)} example comparisons match')
raise SystemExit(bool(failed))
```
