## Supplementary material for "Enhanced Tet-assisted Pyridine Borane Sequencing enables quantitative 5-methylcytosine profiling in DNA and RNA": SI_RNA-TAPS_pipeline: check_matrix_checksums.py

```
#!/usr/bin/env python3
# Created by Serhiy Voychuk (svoychuk@hotmail.com), Dr. Pascal Giehr group, LMU, Munchen, 2026
"""Compare decompressed matrix bytes and row counts against recorded example manifests."""
import argparse
import csv
import gzip
import hashlib
from pathlib import Path

DEFAULT = Path(__file__).resolve().parent/'test_data/expected_matrix_checksums.tsv'
COUNTS = {'bismark_genome':24, 'star_genome':18, 'star_transcriptome':18,
          'star_genome_nodedup':18, 'star_transcriptome_nodedup':18}

def entries(paths):
    records={}
    for p in paths:
        with p.open(newline='') as stream:
            reader=csv.DictReader(stream,delimiter='\t')
            for r in reader:
                workflow=r.get('workflow') or 'bismark_genome'
                sample=r['sample']; name=r['file']
                if workflow not in COUNTS or any(not x or Path(x).name!=x or x in ('.','..') for x in (sample,name)):
                    raise ValueError(f'Invalid manifest row in {p}: {r}')
                origin=r.get('origin') or ('Native' if 'workflow' not in r else 'ParseBAM')
                if origin not in ('Native','ParseBAM') or (origin=='Native' and workflow!='bismark_genome'):
                    raise ValueError(f'Invalid matrix origin: {r}')
                key=(workflow,sample,origin,name)
                digest=r['sha256'].lower()
                if key in records or len(digest)!=64 or any(c not in '0123456789abcdef' for c in digest):
                    raise ValueError(f'Duplicate or invalid manifest entry: {key}')
                n=int(r['rows']);
                if n<0: raise ValueError(f'Invalid row count: {key}')
                records[key]=(n,digest)
    return records

def check_counts(records,workflows):
    for w in workflows:
        n=sum(k[0]==w for k in records)
        if n!=COUNTS[w]: raise ValueError(f'{w}: expected {COUNTS[w]} manifest records, got {n}')

def digest(path):
    h=hashlib.sha256(); lines=0; total=0; last=b''
    with gzip.open(path,'rb') as f:
        for b in iter(lambda:f.read(1024*1024),b''):
            h.update(b); lines+=b.count(b'\n'); total+=len(b); last=b[-1:]
    if not total: raise ValueError('Empty decompressed matrix')
    return lines+(last!=b'\n')-1,h.hexdigest()

def main():
    p=argparse.ArgumentParser(description=__doc__)
    p.add_argument('--manifest',type=Path,action='append',help='Repeat to read legacy and native manifests; default bundled manifest')
    p.add_argument('--run-root',type=Path,help='Directory containing named example workflow results')
    p.add_argument('--workflow',choices=COUNTS,action='append',help='Select one or more workflows; default all five')
    p.add_argument('--combine',type=Path,help='Write a combined manifest from complete baseline manifests, without executing analysis')
    a=p.parse_args()
    try:
        records=entries(a.manifest or [DEFAULT]); workflows=a.workflow or list(COUNTS); check_counts(records,workflows)
        if a.combine:
            if a.workflow: raise ValueError('--combine requires the complete five-workflow baseline')
            with a.combine.open('x',newline='') as f:
                w=csv.writer(f,delimiter='\t',lineterminator='\n');w.writerow(['workflow','sample','origin','file','rows','sha256'])
                for key,val in sorted(records.items()):w.writerow([*key,*val])
            print(f'PASS: combined {len(records)} matrix records');return 0
        if not a.run_root: p.error('--run-root is required unless --combine is used')
        total=passed=rows=0
        for key,expected in sorted(records.items()):
            workflow,sample,origin,name=key
            if workflow not in workflows:continue
            total+=1
            directory=a.run_root/workflow/sample/('ParseBAM' if origin=='ParseBAM' else 'ALIGNMENT/Native')
            try:
                observed=digest(directory/name);ok=observed==expected
                if not ok: print(f'  expected {expected}; observed {observed}')
            except (OSError,ValueError,EOFError) as e:
                print(f'  {e}');ok=False
            print('PASS' if ok else 'FAIL','/'.join(key));passed+=ok
            if ok:rows+=expected[0]
        print(f'{passed}/{total} exact matrices match; {rows:,} matched data rows')
        return int(passed!=total)
    except (OSError,ValueError,KeyError) as e: p.exit(3,f'ERROR: {e}\n')
if __name__=='__main__': raise SystemExit(main())
```
