## Supplementary material for "Enhanced Tet-assisted Pyridine Borane Sequencing enables quantitative 5-methylcytosine profiling in DNA and RNA": SI_RNA-TAPS_pipeline: compare_sample_regression.py

```
#!/usr/bin/env python3
# Created by Serhiy Voychuk (svoychuk@hotmail.com), Dr. Pascal Giehr group, LMU, Munchen, 2026
"""Exact raw nucleotide and optional legacy DSS equality, without rereading BAM.
Inputs must be in canonical key order. A failure is evidence to investigate,
not a signal to change a biological counting rule automatically.
"""
import argparse,csv,gzip,itertools,json
from pathlib import Path
RAW='chr pos A C G T N coverage strand cell_id ref_base'.split()
def records(path,fields):
    with gzip.open(path,'rt') as f:
        r=csv.DictReader(f,delimiter='\t')
        if not set(fields)<=set(r.fieldnames or []):raise ValueError(f'Invalid header: {path}')
        for row in r:yield tuple(row[k] for k in fields)
def compare(a,b,fields):
    count=0
    for n,(x,y) in enumerate(itertools.zip_longest(records(a,fields),records(b,fields)),1):
        if x!=y:return {'status':'FAIL','first_difference_line':n+1,'old':x,'new':y,'identical_rows_before_difference':count}
        count+=1
    return {'status':'PASS','rows':count}
def main():
    p=argparse.ArgumentParser(description=__doc__);p.add_argument('--old',type=Path,required=True,help='Previous sample ParseBAM directory');p.add_argument('--new',type=Path,required=True,help='New sample ParseBAM directory');p.add_argument('--sample',required=True);p.add_argument('--seq-type',choices=['DNA','RNA'],required=True);p.add_argument('--check-dss',action='store_true',help='Compare existing legacy DSS exports (RNA normally)');p.add_argument('--output',type=Path);a=p.parse_args();result={}
    for cls in (['ALL'] if a.seq_type=='DNA' else ['ALL','NH1','NHgt1']):
        prefix=a.sample+('' if cls=='ALL' else '_'+cls)
        result[cls+'_raw']=compare(a.old/(prefix+'_bulk_matrix.tsv.gz'),a.new/(prefix+'_bulk_matrix.tsv.gz'),RAW)
        if a.check_dss:
            for suffix,fields in [('_DSS.tsv.gz','chr pos N X'.split()),('_extended_DSS.tsv.gz','chr pos strand cell_id ref_base N X'.split())]:
                result[cls+suffix]=compare(a.old/(prefix+suffix),a.new/(prefix+suffix),fields)
    result['status']='PASS' if all(x['status']=='PASS' for x in result.values()) else 'FAIL'
    text=json.dumps(result,indent=2);print(text)
    if a.output:a.output.write_text(text+'\n')
    return 0 if result['status']=='PASS' else 1
if __name__=='__main__':raise SystemExit(main())
```
