## Supplementary material for "Enhanced Tet-assisted Pyridine Borane Sequencing enables quantitative 5-methylcytosine profiling in DNA and RNA": SI_RNA-TAPS_pipeline: import_test_data.py

```
#!/usr/bin/env python3
# Created by Serhiy Voychuk (svoychuk@hotmail.com), Dr. Pascal Giehr group, LMU, Munchen, 2026
"""Copy the original example FASTQ files into the expected test-data layout."""
import argparse,gzip,hashlib,json,shutil,itertools
from pathlib import Path
p=argparse.ArgumentParser(description=__doc__);p.add_argument('--source',type=Path,required=True);p.add_argument('--destination',type=Path,default=Path(__file__).resolve().parent/'test_data');a=p.parse_args()
samples={'DNA':('ATL1v1_BS','ATL1v1_TAPS','ATL2v1_BS','ATL2v1_TAPS'),'RNA':('ATL2_TAPS','ATL2_PB')}
def sha(path):
 h=hashlib.sha256()
 with path.open('rb') as f:
  for block in iter(lambda:f.read(1024*1024),b''):h.update(block)
 return h.hexdigest()
def names(path):
 with gzip.open(path,'rt') as f:
  while True:
   h=f.readline()
   if not h:return
   seq,plus,qual=f.readline(),f.readline(),f.readline()
   if not h.startswith('@') or not plus.startswith('+') or not qual or len(seq.rstrip())!=len(qual.rstrip()):raise ValueError(f'Invalid FASTQ record: {path}')
   name=h.split()[0][1:];yield name[:-2] if name.endswith(('/1','/2')) else name
items=[]
for kind,ss in samples.items():
 for s in ss:
  files=[a.source/kind/s/f'{s}_R{i}.fastq.gz' for i in (1,2)]
  n=0
  for x,y in itertools.zip_longest(*(names(f) for f in files)):
   if x is None or y is None or x!=y:raise ValueError(f'Mate mismatch: {s}')
   n+=1
  if n!=20000:raise ValueError(f'{s}: expected 20000 pairs, found {n}')
  for f in files:
   rel=f.relative_to(a.source);dest=a.destination/rel;digest=sha(f)
   if dest.exists() and sha(dest)!=digest:raise FileExistsError(f'Refusing to overwrite: {dest}')
   items.append((f,dest,rel,digest))
for src,dst,rel,digest in items:
 dst.parent.mkdir(parents=True,exist_ok=True)
 if not dst.exists():shutil.copy2(src,dst)
 if sha(dst)!=digest:raise ValueError(f'Checksum mismatch: {dst}')
 print('PASS',rel,digest)
(a.destination/'FASTQ_SHA256.json').write_text(json.dumps({str(rel):digest for _,_,rel,digest in items},indent=2)+'\n')
```
