## Supplementary material for "Enhanced Tet-assisted Pyridine Borane Sequencing enables quantitative 5-methylcytosine profiling in DNA and RNA": SI_RNA-TAPS_pipeline: test_canonical_matrices.py

```
#!/usr/bin/env python3
# Created by Serhiy Voychuk (svoychuk@hotmail.com), Dr. Pascal Giehr group, LMU, Munchen, 2026
"""Synthetic validation of canonical exports without genomes or Conda."""
import csv,gzip,json,subprocess,sys,tempfile
from pathlib import Path
ROOT=Path(__file__).resolve().parents[1];SCRIPT=ROOT/'parseBAM/utils/prepare_coverage_and_dss.py'
HEADER=['chr','pos','A','C','G','T','N','coverage','strand','cell_id','ref_base']
def write(path,rows):
 with gzip.open(path,'wt') as h:
  w=csv.writer(h,delimiter='\t');w.writerow(HEADER);w.writerows(rows)
def read(path):
 with gzip.open(path,'rt') as h:return list(csv.DictReader(h,delimiter='\t'))
with tempfile.TemporaryDirectory() as d:
 root=Path(d);inp=root/'raw';out=root/'final';inp.mkdir()
 write(inp/'X_NH1_bulk_matrix.tsv.gz', [['1',10,0,2,0,1,0,3,'+','BULK','C'],['1',10,0,2,0,1,0,3,'+','BULK','C'],['1',11,1,0,2,0,0,3,'-','BULK','G']])
 write(inp/'X_NHgt1_bulk_matrix.tsv.gz', [['1',10,0,1,0,1,0,2,'+','BULK','C']])
 cmd=[sys.executable,str(SCRIPT),'--indir',str(inp),'--outdir',str(out),'--sample','X','--reference','RefGenome']
 run=subprocess.run(cmd,capture_output=True,text=True)
 assert run.returncode==0,run.stderr
 full=read(out/'X_bulk_matrix.tsv.gz');ext=read(out/'X_extended_DSS.tsv.gz');dss=read(out/'X_DSS.tsv.gz')
 assert len(full)==2 and [int(x['coverage']) for x in full]==[8,3],full
 assert [(x['N'],x['X'],x['strand']) for x in ext]==[('8','3','+'),('3','1','-')],ext
 assert len(dss)==2 and dss[0].keys()=={'chr','pos','N','X'},dss
 audit=json.loads((out/'X.finalize_audit.json').read_text())
 assert audit['classes']['NH1']['duplicate_extra_rows']==1
 # Cell-specific counts must not be silently reinterpreted as bulk DSS
 write(inp/'X_NH1_bulk_matrix.tsv.gz', [['1',10,0,2,0,1,0,3,'+','CELL1','C']])
 bad=subprocess.run([*cmd[:3],str(inp),'--outdir',str(root/'bad'),*cmd[7:]],capture_output=True,text=True)
 assert bad.returncode!=0,(bad.stdout,bad.stderr)
 print('PASS canonical normalization, extended DSS, cell-aware safety')
```
