## Supplementary material for "Enhanced Tet-assisted Pyridine Borane Sequencing enables quantitative 5-methylcytosine profiling in DNA and RNA": SI_RNA-TAPS_pipeline: test_cli.sh

```
#!/usr/bin/env bash
# Created by Serhiy Voychuk (svoychuk@hotmail.com), Dr. Pascal Giehr group, LMU, Munchen, 2026
set -euo pipefail
ROOT="$(cd "$(dirname "${BASH_SOURCE[0]}")/.." && pwd)"
bash -n "$ROOT/run_pipeline.sh"
bash "$ROOT/run_pipeline.sh" --help | grep -q 'USAGE'
bash "$ROOT/run_pipeline.sh" --aligners_list | grep -q BISMARK
for w in "$ROOT"/aligners/*.sh; do bash "$w" --help | grep -q 'INPUT CONTRACT'; done
bash "$ROOT/run_pipeline.sh" --make_env all --dry-run | grep -q 'profiles/bwa.yml'
for f in "$ROOT"/qc/*.sh "$ROOT"/trimming/*.sh "$ROOT"/filtering/*.sh "$ROOT"/parseBAM/*.sh; do bash -n "$f";done
python3 -m compileall -q "$ROOT/parseBAM" "$ROOT/findEdits" "$ROOT/reports" "$ROOT/utils" "$ROOT/deduplicator"
bash "$ROOT/tests/test_env_registry.sh"
bash "$ROOT/tests/test_env_prefix_dispatch.sh"
bash "$ROOT/tests/test_env_preflight.sh"
bash "$ROOT/tests/test_local_backend.sh"
bash "$ROOT/tests/test_precheck_dispatch.sh"
python3 "$ROOT/tests/test_library_precheck.py"
python3 "$ROOT/tests/test_integrated_matrices.py"
python3 "$ROOT/tests/test_canonical_matrices.py"
python3 "$ROOT/tests/test_release_structure.py"
python3 "$ROOT/tests/test_matrix_benchmark.py"
bash "$ROOT/tests/test_example_preflight.sh"
python3 "$ROOT/tests/test_reference_preflight.py"
python3 "$ROOT/tests/test_lifecycle.py"
bash "$ROOT/tests/test_reference_preparation.sh"
echo 'PASS: CLI and source syntax (not end-to-end biological validation)'
```
