## Supplementary material for "Enhanced Tet-assisted Pyridine Borane Sequencing enables quantitative 5-methylcytosine profiling in DNA and RNA": SI_RNA-TAPS_pipeline: README.md

# Example FASTQ data

See [Real-world examples](../../docs/EXAMPLES.md) for the expected filenames, layout and commands. The original sequencing subsets are not included in this source-only archive. Do not use invented reads as replacements for the real-data reference results.
