## Supplementary material for "Enhanced Tet-assisted Pyridine Borane Sequencing enables quantitative 5-methylcytosine profiling in DNA and RNA": SI_RNA-TAPS_pipeline: test_env_prefix_dispatch.sh

```
#!/usr/bin/env bash
# Created by Serhiy Voychuk (svoychuk@hotmail.com), Dr. Pascal Giehr group, LMU, Munchen, 2026
# Verify master plans prefix-based conda invocation (no SLURM or tools run).
set -euo pipefail
ROOT="$(cd "$(dirname "${BASH_SOURCE[0]}")/.." && pwd -P)"
TMP="$(mktemp -d)"; trap 'rm -rf "$TMP"' EXIT
mkdir -p "$TMP/reads" "$TMP/envs/qc/conda-meta"
: > "$TMP/envs/qc/conda-meta/history"
printf '@r\nACGT\n+\nIIII\n' | gzip -c > "$TMP/reads/MINI_R1.fastq.gz"
printf '@r\nACGT\n+\nIIII\n' | gzip -c > "$TMP/reads/MINI_R2.fastq.gz"
cp "$ROOT/environment/env_settings.example.sh" "$TMP/settings.sh"
sed -i "s|^ENV_QC=.*|ENV_QC='$TMP/envs/qc'|" "$TMP/settings.sh"
sed -i 's|^ENV_QC_VALIDATED=.*|ENV_QC_VALIDATED=true|' "$TMP/settings.sh"
cat > "$TMP/config.sh" <<CFG
SEQ_TYPE=RNA
ALIGNER=STAR
REFERENCE=RefGenome
WORK_DIR="$TMP/out"
LOG_DIR="\$WORK_DIR/logs"
SCRATCH_ROOT="\$WORK_DIR/scratch"
MAX_PARALLEL_JOBS=1
USE_STAGE_ENVS=TRUE
ENV_SETTINGS_FILE="$TMP/settings.sh"
R1_MASK_TEMPLATE='\${SAMPLE}_R1.fastq.gz'
R2_MASK_TEMPLATE='\${SAMPLE}_R2.fastq.gz'
SAMPLES=("MINI,CELL,Illumina,TAPS,0h,$TMP/reads")
STAGE_SCRIPT="\$BASE/utils/run_stage.sh"
FASTQC_STARTER="\$BASE/qc/run_fastqc.sh"
FASTQC_SCRIPT="\$BASE/qc/fastqc_and_fix.sh"
CFG
bash "$ROOT/run_pipeline.sh" "$TMP/config.sh" --qc-only --dry-run > "$TMP/plan"
grep -Fq -- '-p ' "$TMP/plan"
grep -Fq -- "$TMP/envs/qc" "$TMP/plan"
[[ ! -e "$TMP/out" ]] || { echo 'dry-run created output' >&2; exit 1; }
echo 'PASS: dry-run uses absolute Conda prefix and creates no output'
```
