## Supplementary material for "Enhanced Tet-assisted Pyridine Borane Sequencing enables quantitative 5-methylcytosine profiling in DNA and RNA": SI_RNA-TAPS_pipeline: test_env_preflight.sh

```
#!/usr/bin/env bash
# Created by Serhiy Voychuk (svoychuk@hotmail.com), Dr. Pascal Giehr group, LMU, Munchen, 2026
# Verify missing profile stops before SLURM submission and without creating output.
set -euo pipefail
ROOT="$(cd "$(dirname "${BASH_SOURCE[0]}")/.." && pwd -P)"
TMP="$(mktemp -d)";trap 'rm -rf "$TMP"' EXIT
mkdir -p "$TMP/reads"
printf '@r\nACGT\n+\nIIII\n' | gzip -c > "$TMP/reads/MINI_R1.fastq.gz"
printf '@r\nACGT\n+\nIIII\n' | gzip -c > "$TMP/reads/MINI_R2.fastq.gz"
# Always isolate this negative test from the real user environment registry.
cp "$ROOT/environment/env_settings.example.sh" "$TMP/settings.sh"
# Enforce the missing-QC precondition even if defaults change later.
sed -i -E "s|^ENV_QC=.*|ENV_QC=''|; s|^ENV_QC_VALIDATED=.*|ENV_QC_VALIDATED=false|" "$TMP/settings.sh"
cat > "$TMP/config.sh" <<CFG
SEQ_TYPE=RNA
ALIGNER=STAR
REFERENCE=RefGenome
WORK_DIR="$TMP/out"
LOG_DIR="\$WORK_DIR/logs"
SCRATCH_ROOT="\$WORK_DIR/scratch"
MAX_PARALLEL_JOBS=1
USE_STAGE_ENVS=TRUE
ENV_SETTINGS_FILE="$TMP/settings.sh"
R1_MASK_TEMPLATE='\${SAMPLE}_R1.fastq.gz'
R2_MASK_TEMPLATE='\${SAMPLE}_R2.fastq.gz'
SAMPLES=("MINI,CELL,Illumina,TAPS,0h,$TMP/reads")
STAGE_SCRIPT="\$BASE/utils/run_stage.sh"
FASTQC_STARTER="\$BASE/qc/run_fastqc.sh"
FASTQC_SCRIPT="\$BASE/qc/fastqc_and_fix.sh"
CFG
if bash "$ROOT/run_pipeline.sh" "$TMP/config.sh" --qc-only >"$TMP/log" 2>&1;then
 echo 'FAIL: missing environment passed preflight' >&2;exit 1
fi
grep -q "Required environment 'qc' is not configured" "$TMP/log"
[[ ! -e "$TMP/out" ]] || { echo 'FAIL: created workdir despite missing environment' >&2;exit 1; }
echo 'PASS: missing environment blocks before SLURM and output creation'
```
