## Supplementary material for "Enhanced Tet-assisted Pyridine Borane Sequencing enables quantitative 5-methylcytosine profiling in DNA and RNA": SI_RNA-TAPS_pipeline: test_env_registry.sh

```
#!/usr/bin/env bash
# Created by Serhiy Voychuk (svoychuk@hotmail.com), Dr. Pascal Giehr group, LMU, Munchen, 2026
set -euo pipefail
ROOT="$(cd "$(dirname "${BASH_SOURCE[0]}")/.." && pwd -P)"
TMP="$(mktemp -d)";trap 'rm -rf "$TMP"' EXIT
cp "$ROOT/environment/env_settings.example.sh" "$TMP/settings.sh"
mkdir -p "$TMP/conda/envs/sample_star/conda-meta" "$TMP/conda/bin"
: > "$TMP/conda/envs/sample_star/conda-meta/history"
cat > "$TMP/conda/bin/conda" <<'MOCK'
#!/usr/bin/env bash
if [[ "$1" == info && "$2" == --envs && "$3" == --json ]];then
  printf '{"envs": ["%s/envs/sample_star"]}\n' "$(dirname "$(dirname "$(readlink -f "$0")")")"
  exit 0
fi
if [[ "$1" == run && "$2" == --no-capture-output && "$3" == -p ]];then
  [[ -f "$4/conda-meta/history" ]] || exit 1
  [[ "${MOCK_FAIL:-0}" != 1 ]] || exit 1
  exit 0
fi
exit 2
MOCK
chmod +x "$TMP/conda/bin/conda"
sed -i "s|^CONDA_RUNNER=.*|CONDA_RUNNER='$TMP/conda/bin/conda'|" "$TMP/settings.sh"
bash "$ROOT/environment/manage_env.sh" --status --settings "$TMP/settings.sh" | grep -q 'core'
bash "$ROOT/environment/manage_env.sh" --set star sample_star --settings "$TMP/settings.sh"
grep -Fq "ENV_STAR=$TMP/conda/envs/sample_star" "$TMP/settings.sh"
grep -q '^ENV_STAR_VALIDATED=true$' "$TMP/settings.sh"
if MOCK_FAIL=1 bash "$ROOT/environment/manage_env.sh" --check star --settings "$TMP/settings.sh" >/dev/null 2>&1;then
 echo 'ERROR: expected invalid environment failure' >&2;exit 1
fi
grep -q '^ENV_STAR_VALIDATED=false$' "$TMP/settings.sh"
# Migration from legacy env-name registry entry into absolute prefix.
sed -i 's|^ENV_STAR=.*|ENV_STAR=sample_star|' "$TMP/settings.sh"
bash "$ROOT/environment/manage_env.sh" --check star --settings "$TMP/settings.sh"
grep -Fq "ENV_STAR=$TMP/conda/envs/sample_star" "$TMP/settings.sh"
# Explicit path bypasses name lookup.
bash "$ROOT/environment/manage_env.sh" --set star "$TMP/conda/envs/sample_star" --settings "$TMP/settings.sh"
grep -q '^ENV_STAR_VALIDATED=true$' "$TMP/settings.sh"
echo 'PASS: absolute-prefix registry, legacy migration, failure invalidation'
```
