## Supplementary material for "Enhanced Tet-assisted Pyridine Borane Sequencing enables quantitative 5-methylcytosine profiling in DNA and RNA": SI_RNA-TAPS_pipeline: test_example_preflight.sh

```
#!/usr/bin/env bash
# Created by Serhiy Voychuk (svoychuk@hotmail.com), Dr. Pascal Giehr group, LMU, Munchen, 2026
set -euo pipefail
ROOT="$(cd "$(dirname "${BASH_SOURCE[0]}")/.." && pwd -P)"
TMP=$(mktemp -d); trap 'rm -rf "$TMP"' EXIT
cd "$TMP"
export MODTRACE_TEST_DATA="$TMP/data" MODTRACE_REFERENCE_ROOT="$TMP/reference" MODTRACE_OUTPUT_ROOT="$TMP/out"
for sample in ATL2_TAPS ATL2_PB; do
 mkdir -p "$MODTRACE_TEST_DATA/RNA/$sample"
 for mate in 1 2; do printf '@r\nACGT\n+\nIIII\n' | gzip > "$MODTRACE_TEST_DATA/RNA/$sample/${sample}_R${mate}.fastq.gz"; done
done
if bash "$ROOT/run_pipeline.sh" star_genome.sh --validate > "$TMP/log" 2>&1; then exit 1; fi
grep -q 'Missing reference FASTA or FAI' "$TMP/log"
mkdir -p "$MODTRACE_REFERENCE_ROOT/RefGen/STAR_GENOME_EnsemblPlants_63"
f="$MODTRACE_REFERENCE_ROOT/RefGen/Arabidopsis_thaliana_TAIR10_unmasked_ensembl.fa"
printf '>1\nACGT\n' > "$f"; printf '1\t4\t3\t4\t5\n' > "$f.fai"
printf 'placeholder\n' | gzip > "$MODTRACE_REFERENCE_ROOT/RefGen/Arabidopsis_thaliana.TAIR10.63.gtf.gz"
if bash "$ROOT/run_pipeline.sh" star_genome.sh --validate > "$TMP/log" 2>&1; then exit 1; fi
grep -q 'Missing STAR index' "$TMP/log"
for f in Genome SA SAindex genomeParameters.txt chrName.txt chrLength.txt chrStart.txt chrNameLength.txt sjdbInfo.txt sjdbList.out.tab sjdbList.fromGTF.out.tab exonGeTrInfo.tab geneInfo.tab exonInfo.tab transcriptInfo.tab; do printf 'placeholder\n' > "$MODTRACE_REFERENCE_ROOT/RefGen/STAR_GENOME_EnsemblPlants_63/$f"; done
idx="$MODTRACE_REFERENCE_ROOT/RefGen/STAR_GENOME_EnsemblPlants_63"
printf '1\n' > "$idx/chrName.txt"; printf '4\n' > "$idx/chrLength.txt"; printf '1\t4\n' > "$idx/chrNameLength.txt"; printf 'sjdbOverhang 45\n' > "$idx/genomeParameters.txt"
bash "$ROOT/run_pipeline.sh" star_genome.sh --validate | grep -q 'VALIDATE PASS'
[[ ! -e "$MODTRACE_OUTPUT_ROOT" ]]
echo 'PASS example resolution, missing-reference/index guards, read-only validation'
```
