## Supplementary material for "Enhanced Tet-assisted Pyridine Borane Sequencing enables quantitative 5-methylcytosine profiling in DNA and RNA": SI_RNA-TAPS_pipeline: test_install.sh

```
#!/usr/bin/env bash
# Created by Serhiy Voychuk (svoychuk@hotmail.com), Dr. Pascal Giehr group, LMU, Munchen, 2026
set -euo pipefail
ROOT="$(cd "$(dirname "${BASH_SOURCE[0]}")/.." && pwd -P)"
TMP=$(mktemp -d); trap 'rm -rf "$TMP"' EXIT
cp -a "$ROOT/environment" "$TMP/environment"
mkdir -p "$TMP/utils"; cp -a "$ROOT/utils/installation" "$TMP/utils/installation"
mkdir -p "$TMP/bin" "$TMP/envs"
export MOCK_ROOT="$TMP" PATH="$TMP/bin:$PATH"
cat > "$TMP/bin/conda" <<'MOCK'
#!/usr/bin/env bash
set -eu
case "$1 $2" in
 'info --envs') python3 -c 'import json,os,pathlib;print(json.dumps({"envs":[str(p) for p in pathlib.Path(os.environ["MOCK_ROOT"],".modtrace/environments").iterdir()]}))';;
 'info --base') echo "$MOCK_ROOT";;
 'env create') name=$(sed -n 's/^name: //p' "$4"); [[ "$5" == --prefix ]]; mkdir -p "$6/conda-meta"; touch "$6/conda-meta/history"; echo "$name" >> "$MOCK_ROOT/created";;
 'run --no-capture-output') [[ -f "$4/conda-meta/history" && "${MOCK_FAIL:-0}" != 1 ]];;
 *) exit 2;;
esac
MOCK
chmod +x "$TMP/bin/conda"
[[ $(bash "$ROOT/run_pipeline.sh" --install --dry-run | wc -l) == 5 ]]
[[ $(bash "$ROOT/run_pipeline.sh" --install --star --dry-run | wc -l) == 4 ]]
[[ $(bash "$ROOT/run_pipeline.sh" --install --bismark --dry-run | wc -l) == 4 ]]
if bash "$ROOT/run_pipeline.sh" --install --wrong >/dev/null 2>&1; then exit 1; fi
bash "$TMP/environment/install.sh" --star >/dev/null
[[ $(wc -l < "$TMP/created") == 4 ]]
# Reuse registered environments and add only the missing Bismark profile.
bash "$TMP/environment/install.sh" >/dev/null
[[ $(wc -l < "$TMP/created") == 5 ]]
bash "$TMP/environment/install.sh" >/dev/null
[[ $(wc -l < "$TMP/created") == 5 ]]
# Reuse an existing but unregistered canonical environment.
sed -i "s|^ENV_STAR=.*|ENV_STAR=''|" "$TMP/environment/env_settings.sh"
bash "$TMP/environment/install.sh" --star >/dev/null
[[ $(wc -l < "$TMP/created") == 5 ]]
if MOCK_FAIL=1 bash "$TMP/environment/install.sh" --star >/dev/null 2>&1; then exit 1; fi
[[ $(wc -l < "$TMP/created") == 5 ]]
echo 'PASS installer selection, mock creation, reuse, invalid environment guard'
```
