## Supplementary material for "Enhanced Tet-assisted Pyridine Borane Sequencing enables quantitative 5-methylcytosine profiling in DNA and RNA": SI_RNA-TAPS_pipeline: test_integrated_matrices.py

```
#!/usr/bin/env python3
# Created by Serhiy Voychuk (svoychuk@hotmail.com), Dr. Pascal Giehr group, LMU, Munchen, 2026
"""Independent synthetic BS/TAPS, native/Custom DSS, manifest and FindEdits regression.
Uses real pysam when installed; otherwise mocks only the indexed FASTA access in
this test, never in production. The rest of the comparison pipeline is real.
"""
import csv,gzip,json,sys,subprocess,tempfile,importlib.util,types,hashlib
from pathlib import Path
ROOT=Path(__file__).resolve().parents[1]
HEADER='chr pos A C G T N coverage strand cell_id ref_base'.split()
def run(*args,ok=True):
    proc=subprocess.run([sys.executable,*map(str,args)],capture_output=True,text=True)
    if (proc.returncode==0)!=ok:raise AssertionError(proc.stdout+'\n'+proc.stderr)
    return proc

def write(p,rows):
    p.parent.mkdir(parents=True,exist_ok=True)
    with gzip.open(p,'wt',newline='') as f:
        w=csv.writer(f,delimiter='\t',lineterminator='\n');w.writerow(HEADER);w.writerows(rows)
def read(p):
    with gzip.open(p,'rt') as f:return list(csv.DictReader(f,delimiter='\t'))
def sha(p):return hashlib.sha256(p.read_bytes()).hexdigest()
with tempfile.TemporaryDirectory() as td:
    t=Path(td);fa=t/'ref.fa';seq='AACGACGTT';fa.write_text('>1\n'+seq+'\n');Path(str(fa)+'.fai').write_text(f'1\t{len(seq)}\t3\t{len(seq)}\t{len(seq)+1}\n')
    gtf=t/'ref.gtf';gtf.write_text('1\tfixture\tgene\t1\t9\t.\t+\t.\tgene_id "GENE"; gene_name "example"; gene_biotype "protein_coding";\n')
    comp=t/'comp.json';comp.write_text('{"1":"Nuclear"}')
    original={};dsts={};native={}
    for chem in ('BS','TAPS'):
        # Same raw sequence counts, different biological polarity. Two target
        # coordinates, non-target row, both informative and noninformative bases.
        raw=t/('raw_'+chem);out=t/('prepared_'+chem);dst=t/chem/'ParseBAM';dsts[chem]=dst
        source=raw/f'{chem}_bulk_matrix.tsv.gz';rows=[['1',1,10,0,0,0,0,10,'+','BULK','A'],['1',3,4,90,3,10,2,109,'+','BULK','C'],['1',4,10,0,90,2,1,103,'-','BULK','G']];write(source,rows);original[chem]=sha(source)
        run(ROOT/'parseBAM/utils/prepare_coverage_and_dss.py','--indir',raw,'--outdir',out,'--sample',chem,'--reference','RefGenome','--seq-type','DNA','--chemistry',chem)
        run(ROOT/'utils/validation/validate_matrices.py','--dir',out,'--sample',chem,'--seq-type','DNA','--chemistry',chem,'--reference','RefGenome','--reference-fasta',fa,'--publish',dst)
        assert sha(source)==original[chem]
        full=read(dst/f'{chem}_bulk_matrix.tsv.gz');assert [list(r.values())[:11] for r in full]==[[str(v) for v in r] for r in rows]
        assert [(int(r['informative_coverage']),int(r['target_count'])) for r in full]==[(0,0),(100,90 if chem=='BS' else 10),(100,90 if chem=='BS' else 10)]
        cx=t/f'{chem}.CX.tsv.gz'
        with gzip.open(cx,'wt') as f:f.write('1\t3\t+\t90\t10\tCG\tCGA\n1\t4\t-\t90\t10\tCG\tCGT\n1\t6\t+\t0\t0\tCG\tCGT\n')
        native[chem]=t/chem/'ALIGNMENT'/'Native';digest=sha(cx)
        cmd=(ROOT/'aligners/convert_bismark_output.py','--cx',cx,'--sample',chem,'--chemistry',chem,'--alignment-mode','CLASSIC','--reference-fasta',fa,'--outdir',native[chem],'--compartments',comp)
        run(*cmd);assert sha(cx)==digest;assert read(native[chem]/f'{chem}_DSS.tsv.gz')==read(dst/f'{chem}_DSS.tsv.gz');assert read(native[chem]/f'{chem}_extended_DSS.tsv.gz')==read(dst/f'{chem}_extended_DSS.tsv.gz')
        run(*cmd,ok=False)
        run(ROOT/'reports/stage_summary.py','--sample-dir',t/chem,'--reference-fasta',fa,'--seq-type','DNA','--chemistry',chem,'--reference','RefGenome','--compartments',comp,'--native-cx',cx,'--native-summary',native[chem]/'report_summary.json')
        # Reject native normalized output passed as a second CX input.
        run(ROOT/'aligners/convert_bismark_output.py','--cx',native[chem]/f'{chem}_methylation_matrix.tsv.gz','--sample',chem,'--chemistry',chem,'--alignment-mode','CLASSIC','--reference-fasta',fa,'--outdir',t/('invalid_'+chem),ok=False)
        assert not (t/('invalid_'+chem)).exists()
        # Reject applying full-matrix finalization to an already prepared matrix.
        run(ROOT/'parseBAM/utils/prepare_coverage_and_dss.py','--indir',dst,'--outdir',t/('double_'+chem),'--sample',chem,'--reference','RefGenome','--seq-type','DNA','--chemistry',chem,ok=False)
    print('PASS native/custom counts, immutable CX/raw inputs, double conversion rejection, manifests, summaries')
    # Run original annotation + real scipy Fisher/BH; no fake production code.
    if importlib.util.find_spec('pysam') is None:
        mock=types.ModuleType('pysam')
        class FakeFastaFile:
            def __init__(self,path):self.seq=Path(path).read_text().splitlines()[1]
            def get_reference_length(self,ch):assert ch=='1';return len(self.seq)
            def fetch(self,ch,start,end):assert ch=='1';return self.seq[start:end]
            def close(self):pass
        mock.FastaFile=FakeFastaFile;sys.modules['pysam']=mock
        print('NOTE: pysam unavailable; only FASTA accessor mocked for synthetic FindEdits test')
    spec=importlib.util.spec_from_file_location('find_edits',ROOT/'findEdits/find_edits.py');m=importlib.util.module_from_spec(spec);spec.loader.exec_module(m)
    def compare(case,control):
        out=t/'FindEdits'/'ALL'/f'{case}_vs_{control}';sys.argv=['find_edits.py','--root',str(t),'--reference-type','genome','--sample',case,'--control',control,'--nh','ALL','--outdir',str(out),'--ref',str(fa),'--annotation',str(gtf),'--seq-type','DNA','--case-chemistry',case,'--control-chemistry',control]
        m.main();return out,read(out/f'{case}_vs_{control}.AllSites.tsv.gz'),read(out/f'{case}_vs_{control}.UnifiedFiltered.tsv.gz')
    out,ab,abf=compare('BS','TAPS');_,ba,baf=compare('TAPS','BS')
    assert len(ab)==len(ba)==2 and len(abf)==2 and len(baf)==0
    for a,b in zip(ab,ba):
        assert a['case_X']=='90' and a['control_X']=='10' and a['case_N']==a['control_N']=='100'
        assert a['fisher_pvalue']==b['fisher_pvalue'] and a['fdr_bh']==b['fdr_bh'] and float(a['delta_score'])==-float(b['delta_score'])
        assert a['genomic_strand']==a['strand'] and a['transcript_biotype']==''
        assert a['case_coverage'] in ('109','103') and a['gene_id']=='GENE' and a['cytosine_context']=='CpG' and a['classification']=='Strict'
    # Hash guard: corrupt a prepared file and ensure no comparison can start.
    with open(dsts['BS']/'BS_bulk_matrix.tsv.gz','ab') as f:f.write(b'corruption')
    try:compare('BS','TAPS')
    except ValueError as exc:assert 'checksum mismatch' in str(exc)
    else:raise AssertionError('Corrupt matrix accepted')
    print('PASS full-count FindEdits merge, two-sided Fisher/BH, bidirectional delta, annotation, strict filter and checksum guard')
```
