## Supplementary material for "Enhanced Tet-assisted Pyridine Borane Sequencing enables quantitative 5-methylcytosine profiling in DNA and RNA": SI_RNA-TAPS_pipeline: test_library_precheck.py

```
#!/usr/bin/env python3
# Created by Serhiy Voychuk (svoychuk@hotmail.com), Dr. Pascal Giehr group, LMU, Munchen, 2026
"""Test declaration/mismatch/conservative unresolved logic without requiring pysam."""
import json, subprocess, tempfile, sys
from pathlib import Path
ROOT=Path(__file__).resolve().parents[1]
with tempfile.TemporaryDirectory() as d:
 d=Path(d); (d/'a.bam').write_text('fake');(d/'a.gtf').write_text('fake')
 detector=d/'fake_detector.py'
 detector.write_text("import json,sys\na=sys.argv\np=a[a.index('--out')+1]\njson.dump({'reference':'RefGenome','detected':'INCONCLUSIVE','informative':44,'confidence':'INSUFFICIENT_DATA'},open(p,'w'))\n")
 base=[sys.executable,str(ROOT/'parseBAM/utils/library_precheck.py'),'--bam',str(d/'a.bam'),'--gtf',str(d/'a.gtf'),'--reference','RefGenome','--detector',str(detector),'--out',str(d/'out.json'),'--html',str(d/'out.html')]
 r=subprocess.run(base+['--declared','REVERSE'],capture_output=True,text=True)
 assert r.returncode==0,r.stderr
 j=json.loads((d/'out.json').read_text())
 assert j['detected']=='INCONCLUSIVE' and j['used']=='REVERSE' and j['warnings'] and j['source_gtf']
 assert 'INCONCLUSIVE' in (d/'out.html').read_text()
 r=subprocess.run(base+['--declared','AUTO'],capture_output=True,text=True)
 assert r.returncode!=0
 detector.write_text("import json,sys\na=sys.argv\np=a[a.index('--out')+1]\njson.dump({'reference':'RefGenome','detected':'FORWARD','informative':300,'confidence':'HIGH'},open(p,'w'))\n")
 r=subprocess.run(base+['--declared','REVERSE'],capture_output=True,text=True)
 assert r.returncode==0,r.stderr
 j=json.loads((d/'out.json').read_text());assert j['detected']=='FORWARD' and j['used']=='REVERSE' and any('MISMATCH' in w for w in j['warnings'])
print('PASS library precheck: declared, AUTO and mismatch handling')
```
