## Supplementary material for "Enhanced Tet-assisted Pyridine Borane Sequencing enables quantitative 5-methylcytosine profiling in DNA and RNA": SI_RNA-TAPS_pipeline: test_lifecycle.py

```
#!/usr/bin/env python3
# Created by Serhiy Voychuk (svoychuk@hotmail.com), Dr. Pascal Giehr group, LMU, Munchen, 2026
"""Test ownership and conservative removal in disposable directories, never real environments."""
import hashlib
import json
import os
import shutil
import subprocess
import sys
import tempfile
from pathlib import Path
ROOT=Path(__file__).resolve().parents[1]
with tempfile.TemporaryDirectory() as tmp:
    tmp=Path(tmp); root=tmp/'installation'; script=root/'utils/installation/resource_manifest.py'
    script.parent.mkdir(parents=True); shutil.copy2(ROOT/'utils/installation/resource_manifest.py',script)
    external=tmp/'external'; external.mkdir(); (external/'genome.fa').write_text('original')
    source=root/'run_pipeline.sh'; source.write_text('software')
    changed=root/'my_config.sh'; changed.write_text('old')
    testdata=root/'tests/test_data/DNA/sample'; testdata.mkdir(parents=True); reads=testdata/'sample_R1.fastq.gz'; reads.write_text('original reads')
    refs=root/'tests/test_data/reference'; refs.mkdir(); link=refs/'reference.fa'; link.symlink_to(external/'genome.fa')
    (root/'SOURCE_FILES.sha256').write_text(''.join(hashlib.sha256(p.read_bytes()).hexdigest()+'  ./'+str(p.relative_to(root))+'\n' for p in (source,script,changed,reads,link)))
    changed.write_text('user configuration')
    def call(*args,ok=True):
        r=subprocess.run([sys.executable,str(script),*map(str,args)],capture_output=True,text=True)
        assert (r.returncode==0)==ok,(args,r.stdout,r.stderr)
        return r.stdout
    call('uninstall','--all','--dry-run'); assert not (root/'.modtrace').exists()
    out=root/'results/fresh'; call('start-output',out,reads,link); (out/'matrix.tsv').write_text('counts'); (out/'linked.fa').symlink_to(external/'genome.fa'); call('record-output',out)
    altered=root/'results/altered'; call('start-output',altered,reads); (altered/'matrix.tsv').write_text('counts'); call('record-output',altered); (altered/'user.txt').write_text('new')
    untracked=root/'results/legacy'; untracked.mkdir(); (untracked/'matrix.tsv').write_text('old')
    call('start-output',external,ok=False); call('start-output',reads.parent,ok=False); call('start-output',out,ok=False)
    prefix=root/'.modtrace/environments/modtrace-core'; (prefix/'conda-meta').mkdir(parents=True); (prefix/'conda-meta/history').touch()
    # Fake Conda removes only its disposable test prefix.
    runner=tmp/'fake-conda'; runner.write_text('#!/bin/sh\n[ "$1 $2 $3" = "env remove --prefix" ] || exit 2\nrm -rf -- "$4/conda-meta"\n'); runner.chmod(0o755)
    call('record-env',prefix,runner)
    assert 'REMOVE owned Conda prefix' in call('uninstall','--dry-run') and out.exists()
    plan=call('uninstall','--all','--dry-run'); assert str(out) in plan and 'Output modified' in plan
    call('uninstall','--all','--yes')
    assert not out.exists() and not prefix.exists() and not source.exists()
    assert altered.exists() and untracked.exists() and reads.exists() and link.is_symlink() and changed.read_text()=='user configuration' and (external/'genome.fa').read_text()=='original'
print('PASS ownership, dry-run, safe output/environment removal, modified and external data protection')
```
