## Supplementary material for "Enhanced Tet-assisted Pyridine Borane Sequencing enables quantitative 5-methylcytosine profiling in DNA and RNA": SI_RNA-TAPS_pipeline: test_local_backend.sh

```
#!/usr/bin/env bash
# Created by Serhiy Voychuk (svoychuk@hotmail.com), Dr. Pascal Giehr group, LMU, Munchen, 2026
set -euo pipefail
ROOT="$(cd "$(dirname "${BASH_SOURCE[0]}")/.." && pwd -P)"
# Never require a live cluster, genome or Conda packages for scheduler-level tests.
TMP="$(mktemp -d)"; trap 'rm -rf "$TMP"' EXIT
mkdir -p "$TMP/data/A" "$TMP/data/B" "$TMP/bin"
printf 'x' > "$TMP/data/A/A_R1.fastq.gz";printf 'x' > "$TMP/data/A/A_R2.fastq.gz"
printf 'x' > "$TMP/data/B/B_R1.fastq.gz";printf 'x' > "$TMP/data/B/B_R2.fastq.gz"
cat > "$TMP/stage.sh" <<'EOF'
#!/usr/bin/env bash
printf '%s %s\n' "$*" "${PIPELINE_STAGE_WRAPPED:-none}" >> "$TEST_EXECUTIONS"
case "$*" in *"--sample B"*) [[ "$INJECT_FAILURE" != 1 ]] ;; *) true ;; esac
EOF
chmod +x "$TMP/stage.sh"
cat > "$TMP/bin/conda" <<'EOF'
#!/usr/bin/env bash
[[ "$1" == run ]] || exit 2
shift
while (($#));do case "$1" in --no-capture-output)shift;; -p)shift 2;; *)break;;esac;done
exec "$@"
EOF
chmod +x "$TMP/bin/conda"
cat > "$TMP/cfg.sh" <<EOF
SEQ_TYPE=RNA
ALIGNER=STAR
WORK_DIR='$TMP/work'
LOG_DIR='$TMP/work/logs'
SCRATCH_ROOT='$TMP/work/scratch'
MAX_PARALLEL_JOBS=1
EXECUTION_BACKEND=LOCAL
STAGE_SCRIPT='$TMP/stage.sh'
FASTQC_STARTER='$TMP/stage.sh'
FASTQC_SCRIPT='$TMP/stage.sh'
CONDA_RUNNER='$TMP/bin/conda'
USE_STAGE_ENVS=TRUE
R1_MASK_TEMPLATE='\${SAMPLE}_R1.fastq.gz'
R2_MASK_TEMPLATE='\${SAMPLE}_R2.fastq.gz'
SMOKE_TEST_ROOT='$TMP'
SAMPLES=('A,A,Illumina,TAPS,14h,$TMP/data/A' 'B,B,Illumina,PB,14h,$TMP/data/B')
COMPARE=('A,B')
EOF
cat > "$TMP/settings.sh" <<EOF
CONDA_RUNNER='$TMP/bin/conda'
ENV_CORE='$TMP'
ENV_QC='$TMP'
ENV_TRIM='$TMP'
ENV_STAR='$TMP'
ENV_BISMARK='$TMP'
ENV_BWA='$TMP'
EOF
# Override config registry: test only the scheduler plan and local execution.
cat >> "$TMP/cfg.sh" <<EOF
ENV_SETTINGS_FILE='$TMP/settings.sh'
EOF
# dry-run should never write output and should show local engine
bash "$ROOT/run_pipeline.sh" "$TMP/cfg.sh" --qc-only --dry-run > "$TMP/dry.log"
grep -q 'PLAN qc' "$TMP/dry.log"
[[ ! -e "$TMP/work" ]]
# For a realistic no-environment-runner test, inject mocked successful manager validation.
mkdir -p "$TMP/fake_root/environment"
cat > "$TMP/bin/bash" <<'EOF'
#!/bin/sh
# Test may not shadow real bash: intercept only registry revalidation calls
case "$1" in */environment/manage_env.sh) if [ "$2" = --check ]; then exit 0; fi ;; esac
exec /usr/bin/bash "$@"
EOF
chmod +x "$TMP/bin/bash"
# registry validation used by master has repo path; PATH wrapper only for tests.
export PATH="$TMP/bin:$PATH" TEST_EXECUTIONS="$TMP/exec.tsv" INJECT_FAILURE=0
bash "$ROOT/run_pipeline.sh" "$TMP/cfg.sh" --qc-only > "$TMP/out.log"
[[ $(wc -l < "$TEST_EXECUTIONS") -eq 2 ]]
[[ -f "$TMP/work/logs/local_qc_A.out" && -f "$TMP/work/logs/local_qc_B.out" ]] || { echo 'No local logs' >&2;exit 1; }
# An error in a sample must fail the stage batch and prevent false success.
export INJECT_FAILURE=1
if bash "$ROOT/run_pipeline.sh" "$TMP/cfg.sh" --qc-only > "$TMP/err.log" 2>&1;then
 echo 'FAIL: local sample error did not propagate' >&2;exit 1
fi
printf 'PASS: LOCAL backend plan, execution, logs, and failure barrier\n'
```
