## Supplementary material for "Enhanced Tet-assisted Pyridine Borane Sequencing enables quantitative 5-methylcytosine profiling in DNA and RNA": SI_RNA-TAPS_pipeline: test_matrix_benchmark.py

```
#!/usr/bin/env python3
# Created by Serhiy Voychuk (svoychuk@hotmail.com), Dr. Pascal Giehr group, LMU, Munchen, 2026
import csv,gzip,json,subprocess,sys,tempfile
from pathlib import Path
root=Path(__file__).resolve().parents[1];fixture=root/'tests/fixtures/matrix_polarity'
expected=json.loads((fixture/'expected.json').read_text())
with tempfile.TemporaryDirectory() as td:
    td=Path(td)
    for chem,e in expected.items():
        raw=td/chem;raw.mkdir();out=td/(chem+'_out')
        with gzip.open(raw/f'{chem}_bulk_matrix.tsv.gz','wt') as f:f.write((fixture/'raw.tsv').read_text())
        subprocess.run([sys.executable,str(root/'parseBAM/utils/prepare_coverage_and_dss.py'),'--indir',str(raw),'--outdir',str(out),'--sample',chem,'--reference','RefGenome','--seq-type','DNA','--chemistry',chem],check=True)
        with gzip.open(out/f'{chem}_bulk_matrix.tsv.gz','rt') as f:rows=list(csv.DictReader(f,delimiter='\t'))
        assert len(rows)==e['rows'] and sum(int(r['coverage']) for r in rows)==e['coverage']
        assert sum(int(r['informative_coverage']) for r in rows)==e['informative_N'] and sum(int(r['target_count']) for r in rows)==e['target_X']
        with gzip.open(out/f'{chem}_DSS.tsv.gz','rt') as f:dss=[[r['chr'],int(r['pos']),int(r['N']),int(r['X'])] for r in csv.DictReader(f,delimiter='\t')]
        assert dss==e['DSS']
        subprocess.run([sys.executable,str(root/'utils/validation/validate_matrices.py'),'--dir',str(out),'--sample',chem,'--reference','RefGenome','--seq-type','DNA','--chemistry',chem,'--reference-fasta',str(fixture/'reference.fa')],check=True)
print('PASS fixed matrix benchmark')
```
