## Supplementary material for "Enhanced Tet-assisted Pyridine Borane Sequencing enables quantitative 5-methylcytosine profiling in DNA and RNA": SI_RNA-TAPS_pipeline: test_parse_workflow.py

```
#!/usr/bin/env python3
# Created by Serhiy Voychuk (svoychuk@hotmail.com), Dr. Pascal Giehr group, LMU, Munchen, 2026
"""Test shared ParseBAM shell wiring with fixture-only engine doubles.
Real engines remain unchanged; no BAM tool or double is used in production.
"""
import csv,gzip,json,os,subprocess,sys,tempfile
from pathlib import Path
ROOT=Path(__file__).resolve().parents[1]
with tempfile.TemporaryDirectory() as td:
    root=Path(td);fa=root/'ref.fa';fa.write_text('>1\nACGT\n');Path(str(fa)+'.fai').write_text('1\t4\t3\t4\t5\n');bam=root/'fixture.bam';bam.write_bytes(b'synthetic shell wiring fixture');gtf=root/'ref.gtf';gtf.write_text('# fixture\n');pre=root/'pre.json';pre.write_text('{"used":"REVERSE","detected":"REVERSE","informative":100}')
    # Fixtures intentionally use real prepare_coverage_and_dss/validator/writer,
    # testing dispatch and publication independently of SAMtools and pysam.
    helper=root/'make_rows.py';helper.write_text('''import sys,csv,gzip,json
from pathlib import Path
out=Path(sys.argv[1]);sample=sys.argv[2];out.mkdir(parents=True,exist_ok=True)
with gzip.open(out/f'{sample}_bulk_matrix.tsv.gz','wt') as f:
 w=csv.writer(f,delimiter='\\t',lineterminator='\\n');w.writerow('chr pos A C G T N coverage strand cell_id ref_base'.split());w.writerow(['1',2,0,8,0,2,0,10,'+','BULK','C'])
(out/f'{sample}_fixture_qc.json').write_text('{"fixture":true}')
''')
    genome=root/'fake_genome.sh';genome.write_text(f'#!/bin/bash\nset -e\nif [[ "$1" == RNA ]];then [[ "$DNA_ALIGNER" == AUTO ]];fi\npython3 "{helper}" "$7" "$8"\n')
    split=root/'fake_split.py';split.write_text('import sys\nfrom pathlib import Path\np=sys.argv[sys.argv.index("--out-prefix")+1]\nfor c in ("NH1","NHgt1"):Path(p+"_"+c+".bam").write_bytes(b"fixture")\n')
    tx=root/'fake_tx.py';tx.write_text(f'''import sys,subprocess,json
from pathlib import Path
args=sys.argv;out=Path(args[args.index('--outdir')+1]);sample=args[args.index('--sample')+1]
for c in ('NH1','NHgt1'):subprocess.run([sys.executable,{str(helper)!r},str(out),sample+'_'+c],check=True)
(out/f'{{sample}}.parse_qc.json').write_text('{{"fixture":true}}')
''')
    for typ,chem,ref in [('DNA','BS','RefGenome'),('RNA','TAPS','RefGenome'),('RNA','TAPS','RefTranscriptome')]:
        out=root/(typ+'_'+ref);sample='S';env={**os.environ,'SEQ_TYPE':typ,'EDIT_TYPE':'C2T' if typ=='DNA' else 'C2U','CHEMISTRY':chem,'DNA_ALIGNER':'BISMARK' if typ=='DNA' else 'AUTO','SAMPLE':sample,'INPUT_BAM':str(bam),'REF_FASTA':str(fa),'ANNOTATION_GFF':str(gtf),'OUT_DIR':str(out),'REFERENCE':ref,'LIBRARY_TYPE':'REVERSE','LIBRARY_PRECHECK_JSON':str(pre),'CHROMOSOMES_CSV':'1','DNA_PARSE_SCRIPT':str(genome),'GENOME_PARSER_DIR':str(root),'TX_PARSE_SCRIPT':str(tx),'SPLIT_NH_SCRIPT':str(split),'FINALIZE_SCRIPT':str(ROOT/'parseBAM/utils/prepare_coverage_and_dss.py'),'MATRIX_VALIDATE_SCRIPT':str(ROOT/'utils/validation/validate_matrices.py'),'CELL_MODE':'BULK','CB_TAG':'NONE','UMI_TAG':'NONE','SLURM_CPUS_PER_TASK':'1'}
        p=subprocess.run(['bash',str(ROOT/'parseBAM/run_parse_bam.sh')],env=env,capture_output=True,text=True);assert p.returncode==0,p.stdout+p.stderr
        marker=json.loads((out/'S.canonical_ready.json').read_text());assert marker['mapping_classes']==(['ALL'] if typ=='DNA' else ['ALL','NH1','NHgt1'])
        with gzip.open(out/'S_DSS.tsv.gz','rt') as f:row=next(csv.DictReader(f,delimiter='\t'))
        assert (row['N'],row['X'])==(('10','8') if typ=='DNA' else ('20','4'))
        assert not list(out.glob('.parse_stage.*')) and not list(out.glob('.prepare.*'))
        assert (out/('S_fixture_qc.json' if typ=='DNA' else 'ParserQC/NH1/S_fixture_qc.json' if ref=='RefGenome' else 'S.parse_qc.json')).exists()
    print('PASS shared DNA genome, RNA genome and RNA transcriptome shell workflow wiring (fixture engines); real finalization, validation and publication')
```
