## Supplementary material for "Enhanced Tet-assisted Pyridine Borane Sequencing enables quantitative 5-methylcytosine profiling in DNA and RNA": SI_RNA-TAPS_pipeline: test_precheck_dispatch.sh

```
#!/usr/bin/env bash
# Created by Serhiy Voychuk (svoychuk@hotmail.com), Dr. Pascal Giehr group, LMU, Munchen, 2026
set -euo pipefail
BASE="$(cd "$(dirname "$0")/.." && pwd -P)"
bash -n "$BASE/run_pipeline.sh"
bash -n "$BASE/utils/run_stage.sh"
bash -n "$BASE/parseBAM/run_parse_bam.sh"
python3 -m py_compile "$BASE/parseBAM/utils/detect_library.py" "$BASE/parseBAM/utils/library_precheck.py"
bash "$BASE/run_pipeline.sh" --help | grep -q -- '--library-check-only'
bash "$BASE/run_pipeline.sh" --help | grep -q -- '--detect-only'
bash "$BASE/utils/run_stage.sh" --help | grep -q 'detect'
echo 'PASS pre-dedup strandedness CLI and syntax'
```
