## Supplementary material for "Enhanced Tet-assisted Pyridine Borane Sequencing enables quantitative 5-methylcytosine profiling in DNA and RNA": SI_RNA-TAPS_pipeline: test_reference_preflight.py

```
#!/usr/bin/env python3
# Created by Serhiy Voychuk (svoychuk@hotmail.com), Dr. Pascal Giehr group, LMU, Munchen, 2026
import sys
import tempfile
from pathlib import Path
sys.path.insert(0,str(Path(__file__).resolve().parents[1]/'utils/validation'))
from validate_inputs import star,bismark,STAR_FILES,STAR_SPLICE,BT_SUFFIXES

def fails(fn,*args):
    try: fn(*args)
    except ValueError: return
    raise AssertionError('Expected validation failure')
with tempfile.TemporaryDirectory() as t:
    t=Path(t); ref=t/'genome.fa'; ref.write_text('>1\nACGT\n'); (t/'genome.fa.fai').write_text('1\t4\t3\t4\t5\n')
    index=t/'star'; index.mkdir()
    for f in STAR_FILES+STAR_SPLICE: (index/f).write_text('x\n')
    (index/'chrName.txt').write_text('1\n'); (index/'chrLength.txt').write_text('4\n'); (index/'chrNameLength.txt').write_text('1\t4\n'); (index/'genomeParameters.txt').write_text('sjdbOverhang 45\n')
    star(ref,index,True); (index/'SAindex').unlink(); fails(star,ref,index,True); (index/'SAindex').write_text('x')
    (index/'chrLength.txt').write_text('5\n'); fails(star,ref,index,True); (index/'chrLength.txt').write_text('4\n'); (index/'transcriptInfo.tab').unlink(); fails(star,ref,index,True); star(ref,index,False)
    for strand,ext in [('CT','bt2'),('GA','bt2l')]:
        d=t/'Bisulfite_Genome'/f'{strand}_conversion'; d.mkdir(parents=True)
        for s in BT_SUFFIXES: (d/f'genome.{s}.{ext}').write_text('x')
    bismark(ref,t); (d/'genome.rev.2.bt2l').unlink(); fails(bismark,ref,t)
print('PASS STAR missing index/metadata/projection and complete Bismark small/large index checks')
```
