## Supplementary material for "Enhanced Tet-assisted Pyridine Borane Sequencing enables quantitative 5-methylcytosine profiling in DNA and RNA": SI_RNA-TAPS_pipeline: test_reference_preparation.sh

```
#!/usr/bin/env bash
# Created by Serhiy Voychuk (svoychuk@hotmail.com), Dr. Pascal Giehr group, LMU, Munchen, 2026
# Exercise index-build wrappers using disposable mock executables, not real aligners.
set -euo pipefail
ROOT=$(cd "$(dirname "$0")/.." && pwd -P)
TMP=$(mktemp -d); trap 'rm -rf "$TMP"' EXIT
mkdir "$TMP/bin"
export PATH="$TMP/bin:$PATH"
cat > "$TMP/bin/samtools" <<'EOF'
#!/usr/bin/env bash
set -eu
[[ "$1" == faidx ]]; printf '1\t4\t3\t4\t5\n' > "$2.fai"
EOF
cat > "$TMP/bin/STAR" <<'EOF'
#!/usr/bin/env bash
set -eu
out=''; projection=0
while (($#));do case "$1" in --genomeDir) out="$2";shift 2;; --sjdbGTFfile) test -s "$2"; projection=1;shift 2;; *)shift;;esac;done
for f in Genome SA SAindex chrStart.txt;do echo x > "$out/$f";done
printf '1\n' > "$out/chrName.txt";printf '4\n' > "$out/chrLength.txt";printf '1\t4\n' > "$out/chrNameLength.txt"
if ((projection));then
 printf 'sjdbOverhang 45\n' > "$out/genomeParameters.txt"
 for f in sjdbInfo.txt sjdbList.out.tab sjdbList.fromGTF.out.tab exonGeTrInfo.tab geneInfo.tab exonInfo.tab transcriptInfo.tab;do echo x > "$out/$f";done
else printf 'sjdbOverhang 0\n' > "$out/genomeParameters.txt";fi
EOF
cat > "$TMP/bin/bismark_genome_preparation" <<'EOF'
#!/usr/bin/env bash
set -eu
[[ "$1" == --bowtie2 ]]
for s in CT GA; do dir="$2/Bisulfite_Genome/${s}_conversion"; mkdir -p "$dir";for f in 1 2 3 4 rev.1 rev.2;do echo x > "$dir/ref.$f.bt2";done;done
EOF
chmod +x "$TMP/bin/"*
printf '>1\nACGT\n' > "$TMP/ref.fa"
printf '1\tfixture\texon\t1\t4\t.\t+\t.\tgene_id "g"; transcript_id "t";\n' | gzip > "$TMP/ref.gtf.gz"
bash "$ROOT/utils/reference/prepare_star_index.sh" "$TMP/ref.fa" "$TMP/star-genome" genome "$TMP/ref.gtf.gz" 2 2 10 45
bash "$ROOT/utils/reference/prepare_star_index.sh" "$TMP/ref.fa" "$TMP/star-tx" transcriptome "$TMP/ref.gtf.gz" 2 2 10 45
bash "$ROOT/utils/reference/prepare_bismark_index.sh" "$TMP/ref.fa" "$TMP/bismark"
if bash "$ROOT/utils/reference/prepare_star_index.sh" "$TMP/ref.fa" "$TMP/star-genome" genome "$TMP/ref.gtf.gz" 2 2 10 45;then exit 1;fi
if bash "$ROOT/utils/reference/prepare_bismark_index.sh" "$TMP/ref.fa" "$TMP/bismark";then exit 1;fi
[[ -s "$TMP/ref.fa" && -s "$TMP/ref.fa.fai" ]]
echo 'PASS mocked STAR genome/transcriptome and Bismark index builds, no-overwrite guards'
```
