## Supplementary material for "Enhanced Tet-assisted Pyridine Borane Sequencing enables quantitative 5-methylcytosine profiling in DNA and RNA": SI_RNA-TAPS_pipeline: test_release_structure.py

```
#!/usr/bin/env python3
# Created by Serhiy Voychuk (svoychuk@hotmail.com), Dr. Pascal Giehr group, LMU, Munchen, 2026
import hashlib,re,subprocess,tempfile
from pathlib import Path
root=Path(__file__).resolve().parents[1]
header=b'# Created by Serhiy Voychuk (svoychuk@hotmail.com), Dr. Pascal Giehr group, LMU, Munchen, 2026\n'
for name,digest in [('parse_genome_aligned_bam.py','e54af5341e699a30a14e451da92e43d5105f0050c1e8a3c850e934d1de4002a2'),('parse_transcriptome_aligned_bam.py','29bf0293cdf69af2e2ba21a3f3230e61b21c6cfaf729c953bbdd91da201a8219')]:
    assert hashlib.sha256((root/'parseBAM'/name).read_bytes().replace(header,b'',1)).hexdigest()==digest,name
for p in root.rglob('*'):
    if p.suffix in ('.py','.sh'):
        assert not re.search('[\u0400-\u04ff]',p.read_text()),p
        assert header.rstrip() in p.read_bytes(),p
        assert not re.match(r's\d+[._]',p.name,re.I),p
assert not (root/'parseBAM/CustomBAM').exists()
for p in (root/'environment/profiles').glob('*.yml'):
    assert p.read_text().splitlines()[0]=='name: modtrace-'+p.stem,p
# Use the exact dispatcher expression, not a separately retyped equivalent.
s=(root/'utils/run_stage.sh').read_text();expr=re.search(r'DNA_ALIGNER="\$\(.*?\)" SNP_BED=',s).group().removesuffix(' SNP_BED=')
for typ,aln,expected in [('DNA','BISMARK','BISMARK'),('DNA','BWA_MEM2','BWA_MEM2'),('RNA','STAR','AUTO')]:
    got=subprocess.check_output(['bash','-c',f'SEQ_TYPE={typ};ALIGNER_USED={aln};{expr};printf %s "$DNA_ALIGNER"'],text=True)
    assert got==expected,(typ,aln,got)
print('PASS release source structure, English-only script scan, author headers, engine identity, dispatcher argument')
```
