## Supplementary material for "Enhanced Tet-assisted Pyridine Borane Sequencing enables quantitative 5-methylcytosine profiling in DNA and RNA": SI_RNA-TAPS_pipeline: test_scientific_report.py

```
#!/usr/bin/env python3
# Created by Serhiy Voychuk (svoychuk@hotmail.com), Dr. Pascal Giehr group, LMU, Munchen, 2026
"""Run with python3 tests/test_scientific_report.py; isolated, no conda needed."""
import csv
import gzip
import json
import subprocess
import sys
import tempfile
from pathlib import Path

script=Path(__file__).resolve().parents[1]/'reports'/'build_report.py'
with tempfile.TemporaryDirectory() as t:
    root=Path(t)
    for name,nh in [('ATL2_TAPS','NH1'),('ATL2_PB','NH1')]:
        sample=root/name
        for p in ('STAR','ParseBAM','LibraryQC','FilterBAM','QC','trimmed'):(sample/p).mkdir(parents=True,exist_ok=True)
        (sample/'STAR'/f'{name}_Log.final.out').write_text('Number of input reads | 20000\nUniquely mapped reads number | 3000\nUniquely mapped reads % | 15.00%\n% of reads mapped to multiple loci | 62.00%\n% of reads unmapped: too short | 23.00%\n')
        (sample/'LibraryQC'/f'{name}.library_precheck.json').write_text(json.dumps({'declared':'REVERSE','detected':'REVERSE','used':'REVERSE','confidence':'HIGH','informative':900,'antisense':890,'warnings':[]}))
        (sample/'FilterBAM'/f'{name}.filtered.dedup.bam.qc.json').write_text(json.dumps({'input_fragments':12000,'kept_fragments':11000,'removed_duplicate_fragments':1000}))
        (sample/'ParseBAM'/f'{name}.canonical_ready.json').write_text('{}')
        for nh in ('NH1','NHgt1'):
            with gzip.open(sample/'ParseBAM'/f'{name}_{nh}_bulk_matrix.tsv.gz','wt') as f:f.write('chr\tpos\tA\tC\tG\tT\tN\tcoverage\tstrand\tcell_id\tref_base\n1\t100\t0\t7\t0\t2\t0\t9\t+\tBULK\tC\n')
        # Deliberate stale FINALIZED result must not be counted
        (sample/'ParseBAM'/'FINALIZED').mkdir()
        (sample/'ParseBAM'/'FINALIZED'/'stale.json').write_text('{"fake":"yes"}')
    d=root/'FindEdits'/'NH1'/'ATL2_TAPS_vs_ATL2_PB'
    d.mkdir(parents=True)
    contrast='ATL2_TAPS_vs_ATL2_PB'
    head=['chr','pos','strand','ref_base','case_N','case_X','control_N','control_X','case_score','control_score','delta_score','fdr_bh','classification','pass_strict','cytosine_context','feature_class']
    values=['1','100','+','C','20','15','40','0','0.75','0','0.75','0.000001','Strict','True','CHH','intergenic']
    for suffix in ('AllSites','UnifiedFiltered'):
        with gzip.open(d/f'{contrast}.{suffix}.tsv.gz','wt') as f:
            w=csv.writer(f,delimiter='\t');w.writerow(head);w.writerow(values)
    (d/f'{contrast}.summary.json').write_text(json.dumps({'statistical_test':'Fisher exact two-sided','fdr':'BH'}))
    cfg=root/'config.sh';cfg.write_text('LIBRARY_TYPE=REVERSE\nTOKEN=never-in-html\nMIN_BQ=5;MIN_MAPQ=0;MIN_DEPTH=5\n')
    output=root/'ModTrace_Report.html'
    args=[sys.executable,str(script),'--root',str(root),'--output',str(output),'--title','Smoke-report','--config',str(cfg)]
    subprocess.run(args,check=True)
    subprocess.run(args,check=True)
    s=output.read_text()
    assert '<script id="payload" type="application/json">' in s
    payload=json.loads(s.split('<script id="payload" type="application/json">')[1].split('</script>')[0])
    assert len(payload['samples'])==2 and payload['samples'][0]['library']['detected']=='REVERSE'
    assert len(payload['comparisons'])==1 and len(payload['candidates'])==1
    assert 'Legacy FINALIZED artifacts are present' in str(payload['warnings'])
    assert payload['config']['parameters']['MIN_BQ']=='5'
    assert payload['config']['parameters']['MIN_MAPQ']=='0'
    assert payload['config']['parameters']['MIN_DEPTH']=='5'
    assert 'never-in-html' not in s and 'stale.json' not in s
    for marker in ('Trimming','QC','FindEdits','Reproducibility','NHgt1','candidateTable','chartToggle','download'):
        if marker=='download':continue
        assert marker in s, marker
    print('PASS scientific report: data, tabs, comparison, legacy exclusion, config redaction, overwrite')

# Static checks for regression of the two undefined JS symbols that blanked panels in the historical report.
assert 'const MAX_TABLE_SITES=12000' in s
assert 'const num=v=>' in s
assert "const renderers=[overview,findedits,parse,library,alignment,trimming,qc,reproducibility]" in s
assert "function stageParameters(tab)" in s
print('PASS report JS helpers, reordered tabs, per-stage parameter panels')

assert "function link(path,label)" in s
assert "function links(reports)" in s
print("PASS report standalone tabs: original-report links optional, no undefined link helpers")
```
