## Supplementary material for "Enhanced Tet-assisted Pyridine Borane Sequencing enables quantitative 5-methylcytosine profiling in DNA and RNA": SI_RNA-TAPS_pipeline: test_stage_summary.py

```
#!/usr/bin/env python3
# Created by Serhiy Voychuk (svoychuk@hotmail.com), Dr. Pascal Giehr group, LMU, Munchen, 2026
"""Independent small fixture for reporting counts, chemistry, source strand and HTML payload."""
import csv,gzip,json,subprocess,sys,tempfile
from pathlib import Path
ROOT=Path(__file__).resolve().parents[1]
sys.path.insert(0,str(ROOT/'reports'))
from stage_summary import Reference, aggregate, native_summary, comparison, context
COLS=['chr','pos','A','C','G','T','N','coverage','strand','cell_id','ref_base']
def write(p,header,items):
    p.parent.mkdir(parents=True,exist_ok=True)
    with gzip.open(p,'wt',newline='') as f:
        w=csv.writer(f,delimiter='\t',lineterminator='\n');w.writerow(header);w.writerows(items)
def select(x,scope='all',group='All',ctx='All',depth=1):
    return next(r for r in x['targets'] if (r['scope'],r['group'],r['context'],r['min_depth'])==(scope,group,ctx,depth))
with tempfile.TemporaryDirectory() as td:
    root=Path(td);fa=root/'ref.fa';fa.write_text('>1\nACGCTGCA\n>Pt\nCCAT\n')
    Path(str(fa)+'.fai').write_text('1\t8\t3\t8\t9\nPt\t4\t16\t4\t5\n')
    # Correct FAI offset of the second sequence: 3 + 9 + len('>Pt\n') = 16.
    ref=Reference(fa); assert ref.get('1')=='ACGCTGCA' and ref.get('Pt')=='CCAT'
    comp={'1':'Nuclear','Pt':'Plastid'}; cmap=root/'comp.json';cmap.write_text(json.dumps(comp))
    records=[['1',2,1,8,0,2,1,12,'+','BULK','C'],['1',2,0,3,0,2,0,5,'-','BULK','C'],['1',3,3,0,7,1,0,11,'-','BULK','G'],['Pt',1,0,4,0,1,0,5,'+','BULK','C']]
    for chem in ('BS','TAPS'):
        name='fixture_'+chem;sd=root/name;f=sd/'ParseBAM'/f'{name}_bulk_matrix.tsv.gz';write(f,COLS,records)
        z=aggregate(f,ref,'DNA',chem,'RefGenome',comp);g=select(z)
        assert (g['N'],g['X'],g['sites'])==(25,19 if chem=='BS' else 6,3),g
        assert sum(r['coverage'] for r in z['coverage'] if r['scope']=='sequence')==33
        assert select(z,ctx='CpG')['N']==20
        assert select(z,'compartment','Plastid')['N']==5
        assert select(z,depth=10)['sites']==2
        assert sum(z['fraction_histogram'])==3
        cx=sd/'ALIGNMENT'/f'{name}_pe.deduplicated.CX_report.txt.gz';cx.parent.mkdir()
        with gzip.open(cx,'wt') as h:h.write('1\t2\t+\t8\t2\tCG\tCGC\n1\t3\t-\t7\t3\tCG\tCGT\nPt\t1\t+\t4\t1\tCHH\tCCA\nPt\t2\t+\t0\t0\tCHH\tCAT\n')
        n=native_summary(cx,chem,comp);assert (select(n)['N'],select(n)['X'])==(g['N'],g['X'])
        (cx.parent/f'{name}_PE_report.txt').write_text('Sequence pairs analysed in total:\t100\nNumber of paired-end alignments with a unique best hit:\t75\nSequence pairs did not map uniquely:\t15\nSequence pairs with no alignments under any condition:\t10\n')
        subprocess.run([sys.executable,str(ROOT/'reports/stage_summary.py'),'--sample-dir',str(sd),'--reference-fasta',str(fa),'--seq-type','DNA','--chemistry',chem,'--reference','RefGenome','--compartments',str(cmap),'--native-cx',str(cx)],check=True)
    z=aggregate(f,ref,'RNA','TAPS','RefTranscriptome',comp);assert (select(z)['N'],select(z)['X'])==(15,3)
    assert context('CG',1,'+')=='CpG';assert context('CG',2,'-')=='CpG'
    filtered=root/'FindEdits'/'DNA'/'fixture_TAPS_vs_fixture_BS'/'fixture_TAPS_vs_fixture_BS.UnifiedFiltered.tsv.gz';fields=['chr','pos','classification','cytosine_context','motif_7mer','feature_class','pass_strict']
    write(filtered,fields,[['1',2,'Strict','CpG','NNNCGNN','gene_overlap','True'],['Pt',1,'Permissive_only','CHH','NNNCCAN','intergenic','False']]);write(filtered.with_name(filtered.name.replace('UnifiedFiltered','AllSites')),fields,[['1',2,'Strict','CpG','NNNCGNN','gene_overlap','True'],['Pt',1,'Permissive_only','CHH','NNNCCAN','intergenic','False']])
    subprocess.run([sys.executable,str(ROOT/'reports/stage_summary.py'),'comparison','--filtered',str(filtered)],check=True)
    assert comparison(filtered)['rows']==2
    report=root/'report.html';subprocess.run([sys.executable,str(ROOT/'reports/build_report.py'),'--root',str(root),'--output',str(report),'--title','Synthetic reporting fixture — not experimental data'],check=True)
    text=report.read_text();data=json.loads(text.split('<script id="payload" type="application/json">')[1].split('</script>')[0]);assert len(data['samples'])==2 and data['samples'][0]['native_alignment']['unique_best_pairs']==75
    assert data['comparisons'][0]['strict_total']==1
    assert data['samples'][0]['summary']['native']['rows']==3
    js=text.split('</script>',1)[1].split('<script>',1)[1].split('</script>',1)[0];jp=root/'report.js';jp.write_text(js)
    import shutil
    if shutil.which('node'):subprocess.run(['node','--check',str(jp)],check=True)
    # Malformed canonical target columns are not accepted.
    bad=root/'bad.tsv.gz';write(bad,COLS+['informative_coverage','target_count'],[records[0]+[12,2]])
    try:aggregate(bad,ref,'DNA','TAPS','RefGenome',comp)
    except ValueError:pass
    else:raise AssertionError('Wrong canonical informative counts accepted')
    print('PASS: DNA BS/TAPS polarity, informative denominator, strand, contexts, depth, native summaries, RNA transcriptome, candidate counts, HTML payload and JS syntax')
```
