## Supplementary material for "Enhanced Tet-assisted Pyridine Borane Sequencing enables quantitative 5-methylcytosine profiling in DNA and RNA": SI_RNA-TAPS_pipeline: run_trimgalore.sh

```
#!/bin/bash
# Created by Serhiy Voychuk (svoychuk@hotmail.com), Dr. Pascal Giehr group, LMU, Munchen, 2026
#SBATCH --job-name=trimgalore
#SBATCH --mem=16G
#SBATCH --cpus-per-task=8

if [[ "${1:-}" == --help || "${1:-}" == -h ]];then
  cat <<'WORKER_HELP'
ModTrace — Trim Galore paired-end
=======================================

USAGE
  bash trimming/run_trimgalore.sh --help
  bash trimming/run_trimgalore.sh --sample NAME --r1 FILE --r2 FILE --out DIR [--threads N]

INPUT CONTRACT (environment variables)
  SAMPLE WORK_DIR R1 R2; optional TRIM_R*_5P/3P
  All input/output paths are supplied by the caller; no hard-coded user directories.

OUTPUT
  ${WORK_DIR}/${SAMPLE}_R1.trimmed.fastq.gz and R2

REQUIREMENTS
  trim_galore multiqc
  Run in a prepared environment (or use CONFIG stage-specific *_ENV via master).

EXAMPLE
  bash trimming/run_trimgalore.sh --help
WORKER_HELP
  exit 0
fi
# Standalone argument adapter; native trimming logic remains unchanged.
while (($#));do
 case "$1" in
 --sample|--r1|--r2|--out|--threads|--clip-r1-5p|--clip-r2-5p|--clip-r1-3p|--clip-r2-3p|--adapter)
  (($#>=2)) || { echo "Missing value for $1" >&2;exit 2; }
  case "$1" in
   --sample)SAMPLE="$2";;--r1)R1="$2";;--r2)R2="$2";;--out)WORK_DIR="$2";;
   --threads)SLURM_CPUS_PER_TASK="$2";;--adapter)TRIM_ADAPTER_MODE="$2";;
   --clip-r1-5p)TRIM_R1_5P="$2";;--clip-r2-5p)TRIM_R2_5P="$2";;
   --clip-r1-3p)TRIM_R1_3P="$2";;--clip-r2-3p)TRIM_R2_3P="$2";;
  esac;shift 2;;
 *)echo "Unknown argument: $1" >&2;exit 2;;
 esac
done
set -eo pipefail

command -v trim_galore >/dev/null || { echo "ERROR: trim_galore missing from active environment" >&2; exit 127; }

: "${SAMPLE:?Missing SAMPLE}"
: "${WORK_DIR:?Missing WORK_DIR}"
: "${R1:?Missing R1}"
: "${R2:?Missing R2}"

OUT_TRIM="${WORK_DIR}/trimmed"
mkdir -p "$OUT_TRIM"

THREADS="${SLURM_CPUS_PER_TASK:-8}"

# Optional fixed clipping parameters.
# Empty or unset = do not trim this edge.
TRIM_R1_5P="${TRIM_R1_5P:-}"
TRIM_R2_5P="${TRIM_R2_5P:-}"
TRIM_R1_3P="${TRIM_R1_3P:-}"
TRIM_R2_3P="${TRIM_R2_3P:-}"

TRIM_ADAPTER_MODE="${TRIM_ADAPTER_MODE:-AUTO}"

validate_trim_length() {
    local name="$1"
    local value="$2"

    if [[ -n "$value" && ! "$value" =~ ^[1-9][0-9]*$ ]]; then
        echo "ERROR: $name must be a positive integer or empty; received '$value'." >&2
        exit 1
    fi
}

validate_trim_length "TRIM_R1_5P" "$TRIM_R1_5P"
validate_trim_length "TRIM_R2_5P" "$TRIM_R2_5P"
validate_trim_length "TRIM_R1_3P" "$TRIM_R1_3P"
validate_trim_length "TRIM_R2_3P" "$TRIM_R2_3P"

TRIM_ARGS=(
    --paired
    --cores "$THREADS"
    --output_dir "$OUT_TRIM"
)

case "${TRIM_ADAPTER_MODE^^}" in
    AUTO)
        ;;
    NEXTERA)
        TRIM_ARGS+=(--nextera)
        ;;
    *)
        echo "ERROR: Unsupported TRIM_ADAPTER_MODE='$TRIM_ADAPTER_MODE'. Use AUTO or NEXTERA." >&2
        exit 1
        ;;
esac

if [[ -n "$TRIM_R1_5P" ]]; then
    TRIM_ARGS+=(--clip_R1 "$TRIM_R1_5P")
fi

if [[ -n "$TRIM_R2_5P" ]]; then
    TRIM_ARGS+=(--clip_R2 "$TRIM_R2_5P")
fi

if [[ -n "$TRIM_R1_3P" ]]; then
    TRIM_ARGS+=(--three_prime_clip_R1 "$TRIM_R1_3P")
fi

if [[ -n "$TRIM_R2_3P" ]]; then
    TRIM_ARGS+=(--three_prime_clip_R2 "$TRIM_R2_3P")
fi

echo "============================================================"
echo "Trim Galore for: $SAMPLE"
echo "Adapter mode:    $TRIM_ADAPTER_MODE"
echo "Sequence type:   ${SEQ_TYPE:-not specified}"
echo "R1:              $R1"
echo "R2:              $R2"
echo "Output:          $OUT_TRIM"
echo
echo "Fixed edge trimming:"
echo "  R1 5′: ${TRIM_R1_5P:-disabled}"
echo "  R2 5′: ${TRIM_R2_5P:-disabled}"
echo "  R1 3′: ${TRIM_R1_3P:-disabled}"
echo "  R2 3′: ${TRIM_R2_3P:-disabled}"
echo "============================================================"

if [[ -z "$TRIM_R1_5P$TRIM_R2_5P$TRIM_R1_3P$TRIM_R2_3P" ]]; then
    echo "No fixed edge-trimming parameters supplied."
    echo "Running only standard Trim Galore adapter/quality trimming."
fi

trim_galore "${TRIM_ARGS[@]}" "$R1" "$R2"

BASE1=$(basename "$R1")
BASE1=${BASE1%.fastq.gz}
BASE1=${BASE1%.fq.gz}

BASE2=$(basename "$R2")
BASE2=${BASE2%.fastq.gz}
BASE2=${BASE2%.fq.gz}

TRIMMED_R1="$OUT_TRIM/${BASE1}_val_1.fq.gz"
TRIMMED_R2="$OUT_TRIM/${BASE2}_val_2.fq.gz"

test -s "$TRIMMED_R1" || {
    echo "ERROR: Trimmed R1 file is missing or empty: $TRIMMED_R1" >&2
    exit 1
}

test -s "$TRIMMED_R2" || {
    echo "ERROR: Trimmed R2 file is missing or empty: $TRIMMED_R2" >&2
    exit 1
}

mv -f "$TRIMMED_R1" "$WORK_DIR/${SAMPLE}_R1.trimmed.fastq.gz"
mv -f "$TRIMMED_R2" "$WORK_DIR/${SAMPLE}_R2.trimmed.fastq.gz"

echo "Trimmed reads ready for ${SAMPLE}:"
ls -lh \
    "$WORK_DIR/${SAMPLE}_R1.trimmed.fastq.gz" \
    "$WORK_DIR/${SAMPLE}_R2.trimmed.fastq.gz"

echo "----- Generating MultiQC report for Trim Galore -----"

mkdir -p "${OUT_TRIM}/multiqc_report"
TMP_REPORT_DIR=$(mktemp -d -p "${TMPDIR:?TMPDIR required}" multiqc_tmp_XXXXXX)

cleanup() {
    rm -rf "$TMP_REPORT_DIR"
}
trap cleanup EXIT

command -v multiqc >/dev/null || { echo "ERROR: multiqc missing from active environment" >&2; exit 127; }

multiqc "$OUT_TRIM" \
    --no-version-check \
    -o "$TMP_REPORT_DIR" \
    -n "${SAMPLE}_trimgalore_multiqc_report" \
    --force

cp -r "$TMP_REPORT_DIR"/. "${OUT_TRIM}/multiqc_report/"

echo "Trim Galore and MultiQC finished successfully at $(date)"
```
