## Supplementary material for "Enhanced Tet-assisted Pyridine Borane Sequencing enables quantitative 5-methylcytosine profiling in DNA and RNA": SI_RNA-TAPS_pipeline: dss_writer.py

```
#!/usr/bin/env python3
# Created by Serhiy Voychuk (svoychuk@hotmail.com), Dr. Pascal Giehr group, LMU, Munchen, 2026
"""Canonical DSS output: no chemistry interpretation in this writer."""
import csv,gzip,hashlib
from contextlib import ExitStack

def sha256(path):
    h=hashlib.sha256()
    with open(path,'rb') as f:
        for block in iter(lambda:f.read(1024*1024),b''):h.update(block)
    return h.hexdigest()

class DSSWriter:
    def __init__(self,standard,extended):
        self.paths=(standard,extended)
    def __enter__(self):
        self.stack=ExitStack();self.last=None;self.seen=set();self.ch=None;self.rows=0;self.N=0;self.X=0
        self.w,self.e=[csv.writer(self.stack.enter_context(gzip.open(p,'wt',compresslevel=3,newline='')),delimiter='\t',lineterminator='\n') for p in self.paths]
        self.w.writerow(['chr','pos','N','X']);self.e.writerow(['chr','pos','strand','cell_id','ref_base','N','X']);return self
    def write(self,ch,pos,strand,cell,ref,n,x):
        pos=int(pos)
        if not ch or pos<1 or not 0<=x<=n or cell!='BULK' or (strand,ref) not in (('+','C'),('-','G')):raise ValueError(f'Invalid DSS observation: {ch}:{pos}')
        if not n:return
        if ch!=self.ch:
            if ch in self.seen:raise ValueError(f'Noncontiguous DSS chromosome {ch}')
            self.seen.add(ch);self.ch=ch;self.last=None
        if self.last is not None and pos<=self.last:raise ValueError(f'Duplicate or unsorted DSS coordinate {ch}:{pos}')
        self.last=pos;self.w.writerow([ch,pos,n,x]);self.e.writerow([ch,pos,strand,cell,ref,n,x]);self.rows+=1;self.N+=n;self.X+=x
    def __exit__(self,*args):return self.stack.__exit__(*args)
```
