## Supplementary material for "Enhanced Tet-assisted Pyridine Borane Sequencing enables quantitative 5-methylcytosine profiling in DNA and RNA": SI_RNA-TAPS_pipeline: resource_manifest.py

```
#!/usr/bin/env python3
# Created by Serhiy Voychuk (svoychuk@hotmail.com), Dr. Pascal Giehr group, LMU, Munchen, 2026
"""Conservative installation ownership; only explicitly created resources may be removed."""
import argparse
import hashlib
import fcntl
import json
import os
import shutil
import stat
import subprocess
import tempfile
import uuid
from pathlib import Path

ROOT = Path(__file__).resolve().parents[2]
STATE = ROOT / '.modtrace'
MANIFEST = STATE / 'resources.json'

def write_json(path, data):
    fd, name = tempfile.mkstemp(dir=path.parent, prefix='.manifest-')
    try:
        with os.fdopen(fd, 'w') as f: json.dump(data, f, indent=2); f.write('\n')
        os.replace(name,path)
    finally:
        if os.path.exists(name): os.unlink(name)

def safe_state():
    if STATE.is_symlink() or (STATE.exists() and not STATE.is_dir()):
        raise ValueError('Unsafe installation state directory')
    STATE.mkdir(mode=0o700, exist_ok=True)
    if MANIFEST.is_symlink(): raise ValueError('Unsafe ownership manifest')

def load(create=False):
    if MANIFEST.is_file() and not MANIFEST.is_symlink():
        m = json.loads(MANIFEST.read_text())
        if m.get('root') != str(ROOT): raise ValueError('Ownership manifest belongs to a different installation; preserve resources')
        return m
    if create:
        safe_state()
        m = {'schema':1,'root':str(ROOT),'id':str(uuid.uuid4()),'environments':{},'outputs':{}}
        write_json(MANIFEST,m)
        return m
    return {'root':str(ROOT),'id':None,'environments':{},'outputs':{}}

def canonical(path):
    p = Path(os.path.abspath(path))
    if p != p.resolve(): raise ValueError(f'Symlinked resource path is not eligible for ownership: {p}')
    return p

def beneath(p, root): return p == root or root in p.parents

def identity(p):
    s = p.lstat()
    return [s.st_dev,s.st_ino]

def snapshot(p):
    """No symlink traversal, no cross-device descent; record only metadata, not large BAM contents."""
    result={}
    device=p.lstat().st_dev
    def visit(d):
        for item in sorted(d.iterdir()):
            s=item.lstat()
            if s.st_dev != device: raise ValueError(f'Nested filesystem: {item}')
            mode=stat.S_IFMT(s.st_mode)
            if mode not in (stat.S_IFREG,stat.S_IFDIR,stat.S_IFLNK): raise ValueError(f'Unsupported object: {item}')
            key=str(item.relative_to(p))
            result[key]=[mode,s.st_dev,s.st_ino,s.st_size,s.st_mtime_ns,os.readlink(item) if item.is_symlink() else None]
            if mode==stat.S_IFDIR: visit(item)
    visit(p)
    return result

def env_record(prefix, runner):
    p=canonical(prefix); m=load(True)
    if not beneath(p,STATE/'environments') or not p.is_dir() or not (p/'conda-meta/history').is_file(): raise ValueError('Only private newly created Conda prefixes may be owned')
    marker=p/'.modtrace-owner.json'
    if marker.exists() or marker.is_symlink(): raise ValueError('Existing ownership marker')
    write_json(marker,{'id':m['id'],'path':str(p)})
    m['environments'][str(p)]={'identity':identity(p),'runner':str(Path(shutil.which(runner) or runner).absolute())}
    write_json(MANIFEST,m)

def output_start(path, inputs):
    p=canonical(path)
    # Only fresh directories below the installation can be tracked automatically.
    # External output trees are never automatically removed.
    if not beneath(p,ROOT) or p==ROOT or beneath(p,STATE) or any(beneath(p,ROOT/x) or beneath(ROOT/x,p) for x in ('tests','docs','configs','environment','utils','parseBAM','aligners','qc','trimming','filtering','deduplicator','findEdits','reports')):
        raise ValueError('Automatic ownership limited to fresh output directories inside the installation, separate from source and test data')
    for value in inputs:
        if value:
            q=Path(value).resolve()
            if beneath(q,p) or beneath(p,q): raise ValueError(f'Output overlaps an input resource: {q}')
    if p.exists() or p.is_symlink(): raise ValueError(f'Output already exists: {p}; use a new directory')
    p.mkdir(parents=True,exist_ok=False)
    return p

def output_record(path):
    p=canonical(path); m=load(True)
    if not beneath(p,ROOT) or p==ROOT: raise ValueError('External output is not owned')
    marker=p/'.modtrace-owner.json'
    if marker.exists() or marker.is_symlink(): raise ValueError('Existing ownership marker')
    write_json(marker,{'id':m['id'],'path':str(p)})
    m['outputs'][str(p)]={'identity':identity(p),'entries':snapshot(p)}
    write_json(MANIFEST,m)

def valid_marker(p,m,record):
    marker=p/'.modtrace-owner.json'
    return p.is_dir() and identity(p)==record['identity'] and not marker.is_symlink() and marker.is_file() and json.loads(marker.read_text())=={'id':m['id'],'path':str(p)}

def source_plan():
    # Only original, unmodified package files. Never remove user-added files or follow links.
    index=ROOT/'SOURCE_FILES.sha256'
    if not index.is_file() or index.is_symlink(): raise ValueError('Missing source checksum manifest; cannot identify software files')
    remove=[]; keep=[]
    for line in index.read_text().splitlines():
        digest, rel=line.split(None,1); rel=rel.strip()
        p=ROOT/rel
        if not beneath(Path(os.path.abspath(p)),ROOT) or Path(os.path.abspath(p))==ROOT: raise ValueError('Invalid source manifest path')
        if not p.exists() and not p.is_symlink(): continue
        # Protect all original reads and external reference inputs before hashing.
        if beneath(p,ROOT/'tests/test_data') and (p.name.endswith(('.fastq.gz','.fq.gz','.fastq','.fq')) or beneath(p,ROOT/'tests/test_data/reference') and p.name!='README.md'):
            keep.append(p); continue
        if p.is_symlink() or p.resolve()!=Path(os.path.abspath(p)) or not p.is_file():
            keep.append(p); continue
        with p.open('rb') as f:
            h=hashlib.sha256()
            for block in iter(lambda:f.read(1024*1024),b''): h.update(block)
        if h.hexdigest()!=digest:
            keep.append(p); continue
        remove.append(p)
    return remove,keep

def uninstall(all_data=False,dry=False,yes=False):
    m=load(); sources,modified=source_plan(); envs=[]; outputs=[]; retained=[]
    for name,record in m['environments'].items():
        try:
            p=canonical(name)
            if not beneath(p,STATE/'environments') or not valid_marker(p,m,record) or not (p/'conda-meta/history').is_file(): raise ValueError('Ownership cannot be confirmed')
            if os.environ.get('CONDA_PREFIX') and beneath(Path(os.environ['CONDA_PREFIX']).resolve(),p): raise ValueError('Environment is active; deactivate it first')
            envs.append((p,record['runner']))
        except (ValueError,OSError,KeyError) as e: retained.append(f'{name}: {e}')
    for name,record in m['outputs'].items():
        if not all_data: retained.append(name); continue
        try:
            p=canonical(name)
            if p==ROOT or not beneath(p,ROOT) or not valid_marker(p,m,record) or snapshot(p)!=record['entries']:
                raise ValueError('Output modified or ownership cannot be confirmed')
            outputs.append(p)
        except (ValueError,OSError,KeyError) as e: retained.append(f'{name}: {e}')
    print('ModTrace uninstall plan')
    for p in sources: print(f'REMOVE software: {p}')
    for p,_ in envs: print(f'REMOVE owned Conda prefix: {p}')
    for p in outputs: print(f'REMOVE owned, unchanged output tree: {p}')
    for p in modified: print(f'KEEP modified/protected file: {p}')
    for x in retained: print(f'KEEP resource: {x}')
    print('KEEP all original FASTQ, external references, reused environments, untracked/modified outputs and user files.')
    print('KEEP ownership manifest and source checksum list for audit.')
    if dry: return
    if len(envs)!=len(m['environments']): raise ValueError('Some owned environments are active, missing or changed; resolve them before uninstalling software')
    if not yes and input('Type UNINSTALL to confirm: ')!='UNINSTALL': raise ValueError('Uninstall cancelled')
    for p,runner in envs:
        if not valid_marker(p,m,m['environments'][str(p)]): raise ValueError('Environment changed since plan')
        subprocess.run([runner,'env','remove','--prefix',str(p),'--yes'],check=True)
        # Conda can leave the ownership marker behind; remove only that file and empty directory.
        if p.is_dir() and (p/'.modtrace-owner.json').is_file(): (p/'.modtrace-owner.json').unlink()
        if p.is_dir():
            try: p.rmdir()
            except OSError: pass
        m['environments'].pop(str(p)); write_json(MANIFEST,m)
    for p in outputs:
        if not valid_marker(p,m,m['outputs'][str(p)]) or snapshot(p)!=m['outputs'][str(p)]['entries']: raise ValueError('Output changed since plan')
        shutil.rmtree(p); m['outputs'].pop(str(p)); write_json(MANIFEST,m)
    # Recheck hashes after confirmation, preserve changed files.
    current,_=source_plan()
    for p in current:
        p.unlink()
    # Remove only empty source directories, never recurse into reference links or user data.
    for p in sorted({x.parent for x in current},key=lambda x:len(x.parts),reverse=True):
        while p!=ROOT and beneath(p,ROOT):
            try: p.rmdir()
            except OSError: break
            p=p.parent
    print('PASS: tracked unmodified software removed; protected/untracked data and ownership evidence retained.')

def main():
    p=argparse.ArgumentParser(description=__doc__)
    sub=p.add_subparsers(dest='cmd',required=True)
    sub.add_parser('init')
    a=sub.add_parser('record-env'); a.add_argument('prefix'); a.add_argument('runner')
    a=sub.add_parser('start-output'); a.add_argument('path'); a.add_argument('inputs',nargs='*')
    a=sub.add_parser('record-output'); a.add_argument('path')
    a=sub.add_parser('uninstall'); a.add_argument('--all',action='store_true'); a.add_argument('--dry-run',action='store_true'); a.add_argument('--yes',action='store_true')
    a=p.parse_args()
    try:
        if a.cmd=='uninstall' and a.dry_run:
            uninstall(a.all,True,a.yes); return
        safe_state()
        with (STATE/'manifest.lock').open('a') as lock:
            fcntl.flock(lock,fcntl.LOCK_EX)
            if a.cmd=='init': load(True)
            elif a.cmd=='record-env': env_record(a.prefix,a.runner)
            elif a.cmd=='start-output': output_start(a.path,a.inputs)
            elif a.cmd=='record-output': output_record(a.path)
            else: uninstall(a.all,a.dry_run,a.yes)
    except (ValueError,OSError,KeyError,subprocess.CalledProcessError,EOFError) as e: p.exit(3,f'ERROR: {e}\n')
if __name__=='__main__': main()
```
