## Supplementary material for "Enhanced Tet-assisted Pyridine Borane Sequencing enables quantitative 5-methylcytosine profiling in DNA and RNA": SI_RNA-TAPS_pipeline: postprocess_find_edits.py

```
#!/usr/bin/env python3
# Created by Serhiy Voychuk (svoychuk@hotmail.com), Dr. Pascal Giehr group, LMU, Munchen, 2026
"""Non-destructive batch postprocessing of FindEdits UnifiedFiltered matrices.

Coordinates in BED are BED0/half-open. Transcriptome matrices require a
validated genomic projection (`genomic_chr`, `genomic_pos`) for genome IGV.
"""
import argparse
import csv
import gzip
import json
import re
from pathlib import Path


def open_text(path, mode='rt'):
    return gzip.open(path, mode, newline='') if str(path).endswith('.gz') else open(path, mode, newline='')


def sample_names(filename):
    prefix = filename.split('.UnifiedFiltered.tsv')[0]
    if '_vs_' not in prefix:
        raise ValueError('Expected CASE_vs_CONTROL.UnifiedFiltered.tsv[.gz]')
    return prefix.split('_vs_', 1)


def validate_header(fields):
    if len(fields) != len(set(fields)):
        raise ValueError('Input contains duplicate header names')
    if not {'chr', 'pos'} <= set(fields):
        raise ValueError('Missing chr/pos columns')


def legacy(src, dst):
    case, control = sample_names(src.name)
    replace = {
        'case': 'case_sample', 'control': 'control_sample',
        'case_N': f'{case}_total', 'case_X': f'{case}_edit',
        'control_N': f'{control}_total', 'control_X': f'{control}_edit',
        'case_score': f'{case}_score', 'control_score': f'{control}_score',
    }
    with open_text(src) as fi, open_text(dst, 'wt') as fo:
        reader = csv.reader(fi, delimiter='\t')
        header = next(reader)
        validate_header(header)
        new_header = [replace.get(c, c) for c in header]
        if len(set(new_header)) != len(new_header):
            raise ValueError('Legacy aliases would cause duplicate column names')
        writer = csv.writer(fo, delimiter='\t', lineterminator='\n')
        writer.writerow(new_header)
        writer.writerows(reader)
    return {'output_rows': sum(1 for _ in open_text(dst)) - 1}


def bed(src, dst, coordinates):
    sample, control = sample_names(src.name)
    result = {'input_rows': 0, 'output_rows': 0, 'unprojectable': 0,
              'coordinate_mode': coordinates, 'sample': sample, 'control': control}
    with open_text(src) as fi, open(dst, 'w') as fo:
        reader = csv.DictReader(fi, delimiter='\t')
        validate_header(reader.fieldnames or [])
        if coordinates == 'genome' and not {'genomic_chr', 'genomic_pos'} <= set(reader.fieldnames):
            raise ValueError('Genome IGV export from transcript coordinates requires genomic_chr/genomic_pos')
        for row in reader:
            result['input_rows'] += 1
            if coordinates == 'genome':
                chrom, pos = row.get('genomic_chr', ''), row.get('genomic_pos', '')
                strand = row.get('genomic_strand') or row.get('strand') or '.'
            else:
                chrom, pos = row['chr'], row['pos']
                strand = row.get('strand') or '.'
            if chrom in ('', 'NA', 'None', '.') or not pos or not re.fullmatch(r'[0-9]+', pos) or int(pos) < 1:
                result['unprojectable'] += 1
                continue
            if strand not in ('+', '-'):
                strand = '.'
            delta = float(row.get('delta_score') or '0')
            score = max(0, min(1000, round(abs(delta) * 1000)))
            gene = row.get('gene_id') or 'NA'
            tag = row.get('classification') or 'site'
            name = '|'.join((sample, control, gene, tag)).replace(' ', '_')
            fo.write(f'{chrom}\t{int(pos)-1}\t{pos}\t{name}\t{score}\t{strand}\n')
            result['output_rows'] += 1
    return result


def main():
    p = argparse.ArgumentParser(description=__doc__)
    p.add_argument('--mode', required=True, choices=('bed', 'legacy'))
    p.add_argument('--in', dest='input_root', type=Path, required=True)
    p.add_argument('--out', dest='output_root', type=Path)
    p.add_argument('--coordinates', choices=('reference', 'genome'), default='reference',
                   help='genome is required for genome IGV when FindEdits was called in transcript coordinates')
    a = p.parse_args()
    if not a.input_root.is_dir():
        p.error(f'Missing input directory: {a.input_root}')
    source = a.input_root.resolve()
    output = (a.output_root or a.input_root).resolve()
    found = sorted(path for path in source.rglob('*.UnifiedFiltered.tsv*')
                   if path.is_file() and (path.name.endswith('.tsv') or path.name.endswith('.tsv.gz')))
    if not found:
        p.error('No UnifiedFiltered.tsv[.gz] files found')
    # Preflight all output collisions before writing anything.
    jobs = []
    for src in found:
        relative = src.relative_to(source)
        suffix = '.bed' if a.mode == 'bed' else '.LegacyHeaders.tsv.gz'
        dst = output / relative.parent / (src.name.split('.UnifiedFiltered.tsv')[0] + suffix)
        if src == dst or dst.exists():
            p.error(f'Refusing overwrite: {dst}')
        jobs.append((src, dst))
    report = output / ('convert_bed.summary.json' if a.mode == 'bed' else 'convert_headers.summary.json')
    if report.exists():
        p.error(f'Refusing overwrite of summary: {report}')
    results = []
    for src, dst in jobs:
        dst.parent.mkdir(parents=True, exist_ok=True)
        try:
            qc = bed(src, dst, a.coordinates) if a.mode == 'bed' else legacy(src, dst)
        except Exception:
            if dst.exists():
                dst.unlink()
            raise
        results.append({'input': str(src), 'output': str(dst), **qc})
        print(f'OK {src} -> {dst}')
    report.write_text(json.dumps({'mode': a.mode, 'files': results}, indent=2) + '\n')


if __name__ == '__main__':
    main()
```
