## Supplementary material for "Enhanced Tet-assisted Pyridine Borane Sequencing enables quantitative 5-methylcytosine profiling in DNA and RNA": SI_RNA-TAPS_pipeline: prepare_bismark_index.sh

```
#!/usr/bin/env bash
# Created by Serhiy Voychuk (svoychuk@hotmail.com), Dr. Pascal Giehr group, LMU, Munchen, 2026
set -euo pipefail
if [[ "${1:-}" == --help || $# == 0 ]]; then
 echo 'Usage: prepare_bismark_index.sh FASTA BISMARK_GENOME_DIR'
 echo 'Run within the Bismark environment. Use an existing dedicated directory with one FASTA or a new directory. Never overwrites indexes.'; exit 0
fi
[[ $# == 2 ]] || exit 2
ref=$(realpath "$1"); dest=$2
[[ "$dest" == /* && -s "$ref" ]] || exit 3
command -v bismark_genome_preparation >/dev/null; command -v samtools >/dev/null
mkdir -p "$dest"
[[ ! -e "$dest/Bisulfite_Genome" && ! -L "$dest/Bisulfite_Genome" ]] || { echo 'Existing Bismark index: choose a new genome folder or explicitly relocate the old index' >&2; exit 3; }
# Require the configured FASTA inside the folder, or create a link with the same basename.
name=$(basename "$ref")
[[ "$name" == *.fa || "$name" == *.fasta ]] || { echo 'Use an uncompressed .fa or .fasta file' >&2; exit 3; }
if [[ ! -e "$dest/$name" && ! -L "$dest/$name" ]]; then ln -s "$ref" "$dest/$name"; fi
[[ "$(realpath "$dest/$name")" == "$ref" ]] || exit 3
shopt -s nullglob
files=("$dest"/*.fa "$dest"/*.fasta "$dest"/*.fna)
[[ ${#files[@]} == 1 ]] || { echo 'Bismark folder must contain exactly one FASTA' >&2; exit 3; }
[[ -s "$ref.fai" ]] || samtools faidx "$ref"
if [[ ! -e "$dest/$name.fai" && ! -L "$dest/$name.fai" ]]; then ln -s "$ref.fai" "$dest/$name.fai"; fi
bismark_genome_preparation --bowtie2 "$dest"
python3 "$(dirname "$(realpath "$0")")/../validation/validate_inputs.py" --reference "$ref" --aligner BISMARK --index "$dest"
echo "PASS: Bismark index prepared at $dest"
```
