## Supplementary material for "Enhanced Tet-assisted Pyridine Borane Sequencing enables quantitative 5-methylcytosine profiling in DNA and RNA": SI_RNA-TAPS_pipeline: prepare_reference.sh

```
#!/usr/bin/env bash
# Created by Serhiy Voychuk (svoychuk@hotmail.com), Dr. Pascal Giehr group, LMU, Munchen, 2026
set -euo pipefail
BASE=$(cd "$(dirname "$0")/../.." && pwd -P)
if [[ "${1:-}" == --help || $# == 0 ]]; then
 echo 'Usage: bash run_pipeline.sh CONFIG --prepare-reference [--dry-run]'
 echo 'Explicitly build the configured STAR or Bismark index; never overwrite an existing index.'; exit 0
fi
CONF=$1; shift; dry=0
while (($#)); do case "$1" in --dry-run) dry=1;; --help|-h) echo "Usage: bash run_pipeline.sh CONFIG --prepare-reference [--dry-run]"; exit 0;; *) echo "Unknown option: $1" >&2; exit 2;; esac; shift; done
source "$CONF"
source "${ENV_SETTINGS_FILE:-$BASE/environment/env_settings.sh}"
: "${REF_FASTA:?}"; [[ -s "$REF_FASTA" ]] || { echo "Missing FASTA: $REF_FASTA" >&2; exit 3; }
case "${ALIGNER^^}" in
 STAR) profile=star; args=(bash "$BASE/utils/reference/prepare_star_index.sh" "$REF_FASTA" "${ALIGN_INDEX:?}" "${REFERENCE_TYPE:?}" "${ANNOTATION_GFF:-}" "${REFERENCE_BUILD_THREADS:-${ALIGN_THREADS:-2}}" "${STAR_GENOME_SA_INDEX_NBASES:?Set STAR_GENOME_SA_INDEX_NBASES for reference preparation}" "${STAR_GENOME_CHR_BIN_NBITS:?Set STAR_GENOME_CHR_BIN_NBITS for reference preparation}" "${STAR_SJDB_OVERHANG:?Set STAR_SJDB_OVERHANG for reference preparation}");;
 BISMARK) profile=bismark; args=(bash "$BASE/utils/reference/prepare_bismark_index.sh" "$REF_FASTA" "${BISMARK_GENOME:?}");;
 *) echo 'Only STAR and classic Bismark reference preparation are supported' >&2; exit 2;;
esac
if ((dry)); then printf 'PLAN: '; printf '%q ' "${args[@]}"; printf '\n'; exit 0; fi
bash "$BASE/environment/manage_env.sh" --check "$profile" --settings "${ENV_SETTINGS_FILE:-$BASE/environment/env_settings.sh}"
source "${ENV_SETTINGS_FILE:-$BASE/environment/env_settings.sh}"
key=ENV_${profile^^}; "$CONDA_RUNNER" run --no-capture-output -p "${!key}" "${args[@]}"
```
