## Supplementary material for "Enhanced Tet-assisted Pyridine Borane Sequencing enables quantitative 5-methylcytosine profiling in DNA and RNA": SI_RNA-TAPS_pipeline: prepare_star_index.sh

```
#!/usr/bin/env bash
# Created by Serhiy Voychuk (svoychuk@hotmail.com), Dr. Pascal Giehr group, LMU, Munchen, 2026
set -euo pipefail
if [[ "${1:-}" == --help || $# == 0 ]]; then
 echo 'Usage: prepare_star_index.sh FASTA INDEX_DIR genome|transcriptome GTF THREADS SA_BASES CHR_BIN_BITS SJDB_OVERHANG'
 echo 'Run within the STAR environment. GTF can be gzip-compressed. INDEX_DIR must not exist.'; exit 0
fi
[[ $# == 8 ]] || exit 2
ref=$(realpath "$1"); dest=$2; type=$3; gtf=$4; threads=$5; sa=$6; bins=$7; overhang=$8
[[ "$dest" == /* && ! -e "$dest" && ! -L "$dest" ]] || { echo 'Use a new absolute STAR index directory' >&2; exit 3; }
[[ "$type" == genome || "$type" == transcriptome ]] || exit 2
for n in "$threads" "$sa" "$bins" "$overhang"; do [[ "$n" =~ ^[1-9][0-9]*$ ]] || exit 2; done
[[ -s "$ref" ]] || exit 3
command -v STAR >/dev/null; command -v samtools >/dev/null
[[ -s "$ref.fai" ]] || samtools faidx "$ref"
mkdir -p "$(dirname "$dest")"
tmp=$(mktemp -d "$(dirname "$dest")/.modtrace-star.XXXXXXXX")
# Preserve failed build for diagnosis; publish only a complete index.
trap 'echo "STAR build files retained at $tmp on failure" >&2' ERR
mkdir "$tmp/index"
args=(--runMode genomeGenerate --runThreadN "$threads" --genomeDir "$tmp/index" --genomeFastaFiles "$ref" --genomeSAindexNbases "$sa" --genomeChrBinNbits "$bins")
if [[ "$type" == genome ]]; then
 [[ -s "$gtf" ]] || { echo 'Missing GTF' >&2; exit 3; }
 gtf=$(realpath "$gtf")
 if [[ "$gtf" == *.gz ]]; then gzip -dc "$gtf" > "$tmp/annotation.gtf"; gtf="$tmp/annotation.gtf"; fi
 args+=(--sjdbGTFfile "$gtf" --sjdbOverhang "$overhang")
fi
(cd "$tmp"; STAR "${args[@]}")
validator=(python3 "$(dirname "$(realpath "$0")")/../validation/validate_inputs.py" --reference "$ref" --aligner STAR --index "$tmp/index")
[[ "$type" != genome ]] || validator+=(--projection)
"${validator[@]}"
mv -T --no-clobber "$tmp/index" "$dest"
[[ ! -e "$tmp/index" ]] || { echo 'Index destination appeared during build; not overwritten' >&2; exit 3; }
echo "PASS: STAR index published at $dest; build provenance retained in $tmp"
```
