## Supplementary material for "Enhanced Tet-assisted Pyridine Borane Sequencing enables quantitative 5-methylcytosine profiling in DNA and RNA": SI_RNA-TAPS_pipeline: run_stage.sh

```
#!/usr/bin/env bash
# Created by Serhiy Voychuk (svoychuk@hotmail.com), Dr. Pascal Giehr group, LMU, Munchen, 2026
# Standalone stage adapter; ALL biological algorithms live in configured existing workers.
set -euo pipefail
usage(){ cat >&2 <<'EOF'
Usage: bash utils/run_stage.sh --config FILE --stage STAGE --sample NAME [OPTIONS]
Run --help to see supported STAGES, options and requirements.
EOF
}
if [[ "${1:-}" == --help || "${1:-}" == -h ]];then
 cat <<'EOF'
ModTrace — standalone stage dispatcher
============================================

USAGE
  bash utils/run_stage.sh --config FILE --stage STAGE --sample NAME [OPTIONS]

STAGES
  qc | trim | align | filter | detect | dedup | parse | find | report
  For find, additionally supply --control NAME.

OPTIONS
  --config FILE        Trusted Bash configuration (all paths and masks)
  --stage STAGE        Execute one stage, not the entire pipeline
  --sample NAME        Sample to process
  --control NAME       Control library for find stage
  --in DIR             Override intermediate input root
  --out DIR            Override output/log/scratch root
  --filter-flags N     Override samtools exclusion mask
  --custom-dedup FILE  Override custom deduplicator path
  --help               Display this guide

ENVIRONMENT
  Run this dispatcher in the stage's selected conda environment.
  When called from run_pipeline.sh with USE_STAGE_ENVS=TRUE,
  the parent wraps it in 'conda run -p <validated-prefix>'.

EXAMPLES
  bash utils/run_stage.sh --config configs/example.sh --stage align --sample SAMPLE1
  bash utils/run_stage.sh --config configs/example.sh --stage find --sample SAMPLE1 --control CTRL1
EOF
 exit 0
fi
ORIG_ARGS=("$@")
CONF='' STAGE='' SAMPLE='' CONTROL='' INPUT_OVERRIDE='' OUTPUT_OVERRIDE='' FILTER_OVERRIDE='' DEDUP_OVERRIDE=''
while (($#)); do case "$1" in
 --config) CONF="$2";shift 2;; --stage) STAGE="$2";shift 2;; --sample) SAMPLE="$2";shift 2;; --control) CONTROL="$2";shift 2;;
 --in) INPUT_OVERRIDE="$2";shift 2;; --out) OUTPUT_OVERRIDE="$2";shift 2;; --filter-flags) FILTER_OVERRIDE="$2";shift 2;; --custom-dedup) DEDUP_OVERRIDE="$2";shift 2;;
 *)usage;exit 2;; esac;done
[[ -s "$CONF" && -n "$STAGE" ]] || { usage;exit 2; }
CONF="$(realpath "$CONF")"; ROOT="$(cd "$(dirname "${BASH_SOURCE[0]}")/.." && pwd -P)"
BASE="$ROOT"
source "$CONF"
if [[ "${CHROMOSOMES_CSV:-}" == AUTO && "$STAGE" == parse ]];then
 CHROMOSOMES_CSV=$(cut -f1 "${REF_FASTA:?}.fai" | paste -sd, -)
fi
# Load separately managed profile registry. CONFIG may override ENV_SETTINGS_FILE.
ENV_SETTINGS_FILE="${ENV_SETTINGS_FILE:-$BASE/environment/env_settings.sh}"
[[ -s "$ENV_SETTINGS_FILE" ]] || { echo "Missing env settings: $ENV_SETTINGS_FILE" >&2; exit 3; }
source "$ENV_SETTINGS_FILE"
FASTQC_ENV="${ENV_QC:-}"; TRIM_ENV="${ENV_TRIM:-}"; BULK_ENV="${ENV_CORE:-}"
STAR_ENV="${ENV_STAR:-}"; BISMARK_ENV="${ENV_BISMARK:-}"; BWA_ENV="${ENV_BWA:-}"
FILTER_ENV="${ENV_CORE:-}"; DEDUP_ENV="${ENV_CORE:-}"; PARSE_ENV="${ENV_CORE:-}"
FINDEDITS_ENV="${ENV_CORE:-}"; REPORT_ENV="${ENV_CORE:-}"
[[ -z "$OUTPUT_OVERRIDE" ]] || { WORK_DIR="$OUTPUT_OVERRIDE"; LOG_DIR="$WORK_DIR/logs"; SCRATCH_ROOT="$WORK_DIR/scratch"; }
: "${WORK_DIR:?}" "${LOG_DIR:?}" "${SEQ_TYPE:?}" "${SAMPLES:?}"
[[ "$WORK_DIR" == /* && "$LOG_DIR" == /* ]] || { echo 'Absolute output/log paths required' >&2;exit 2; }
[[ -z "$INPUT_OVERRIDE" ]] || INPUT_ROOT="$INPUT_OVERRIDE"
INPUT_ROOT="${INPUT_ROOT:-$WORK_DIR}"
[[ -z "$FILTER_OVERRIDE" ]] || FILTER_TYPE="$FILTER_OVERRIDE"
[[ -z "$DEDUP_OVERRIDE" ]] || { DEDUP_SCRIPT="$DEDUP_OVERRIDE"; REMOVE_DUPLICATES=CUSTOM; }
TMPDIR="${SCRATCH_ROOT:?SCRATCH_ROOT required}"
export LOG_DIR TMPDIR
[[ "$STAGE" == report ]] || [[ -n "$SAMPLE" ]] || { usage;exit 2; }
SAMPLE_DIR="$WORK_DIR/$SAMPLE"; INPUT_SAMPLE_DIR="$INPUT_ROOT/$SAMPLE"
# Find selected sample, allowing sample-specific aligner as seventh column.
FASTQ_DIR='' CHEMISTRY='' ALIGNER_USED="${ALIGNER:-}" cell="" platform=""
for entry in "${SAMPLES[@]}";do
 IFS=',' read -r sn cell platform chem time fastqdir override <<< "$entry"
 if [[ "$sn" == "$SAMPLE" ]];then FASTQ_DIR="$fastqdir"; CHEMISTRY="$chem";[[ -z "$override" ]] || ALIGNER_USED="$override";break;fi
done
ALIGNER_USED="${ALIGNER_USED^^}"; CHEMISTRY="${CHEMISTRY^^}"; SEQ_TYPE="${SEQ_TYPE^^}"
# Standalone execution: use the same central registry as master. Master marks
# its prevalidated jobs to avoid redundant nested 'conda run' calls.
if [[ "${PIPELINE_STAGE_WRAPPED:-0}" != 1 && "${USE_STAGE_ENVS:-TRUE}" == TRUE ]];then
 stage_profile=core
 case "$STAGE" in
  qc)stage_profile=qc;;trim)stage_profile=trim;;
  align)case "$ALIGNER_USED" in STAR)stage_profile=star;;BISMARK)stage_profile=bismark;;BWA_MEM2|BWA_METH)stage_profile=bwa;;*)echo "Unknown aligner $ALIGNER_USED" >&2;exit 3;;esac;;
 esac
 if [[ "$STAGE" != trim || "${TRIMMING_REQUIRED:-TRUE}" != FALSE ]];then
  bash "$BASE/environment/manage_env.sh" --check "$stage_profile" --settings "$ENV_SETTINGS_FILE" || exit 6
  # --check may migrate a legacy name to its absolute prefix.
  source "$ENV_SETTINGS_FILE"
  key="ENV_${stage_profile^^}"; envname="${!key:-}"
  echo "RUN $STAGE in configured environment $envname" >&2
  PIPELINE_STAGE_WRAPPED=1 "$CONDA_RUNNER" run --no-capture-output -p "$envname" bash "$BASE/utils/run_stage.sh" "${ORIG_ARGS[@]}"
  exit $?
 fi
fi

if [[ "$STAGE" != find && "$STAGE" != report && -z "$FASTQ_DIR" ]];then echo "Missing sample $SAMPLE in SAMPLES" >&2;exit 2;fi
mkdir -p "$TMPDIR" "$LOG_DIR" "$SAMPLE_DIR"
mask(){ local v="$1";v="${v//\$\{SAMPLE\}/$SAMPLE}";v="${v//\{sample\}/$SAMPLE}";printf '%s' "$v"; }
raw_files(){
 : "${R1_MASK_TEMPLATE:?}" "${R2_MASK_TEMPLATE:?}";
 local a b; a="$(mask "$R1_MASK_TEMPLATE")";b="$(mask "$R2_MASK_TEMPLATE")"
 local -a f1=() f2=()
 mapfile -t f1 < <(compgen -G "$FASTQ_DIR/$a" || true)
 mapfile -t f2 < <(compgen -G "$FASTQ_DIR/$b" || true)
 ((${#f1[@]}==1&&${#f2[@]}==1)) || { echo "Expected one FASTQ pair: $FASTQ_DIR/$a / $b" >&2;exit 3; }
 R1_RAW="${f1[0]}"; R2_RAW="${f2[0]}";R1_MASK="$a";R2_MASK="$b"
 [[ -s "$R1_RAW" && -s "$R2_RAW" ]] || exit 3
 if [[ -n "${SMOKE_TEST_ROOT:-}" ]];then
  local root rr1 rr2;root="$(realpath -m "$SMOKE_TEST_ROOT")";rr1="$(realpath "$R1_RAW")";rr2="$(realpath "$R2_RAW")"
  [[ "$rr1" == "$root"/* && "$rr2" == "$root"/* ]] || { echo 'Input FASTQ outside SMOKE_TEST_ROOT' >&2;exit 3; }
 fi
}
ready_files(){ R1="$INPUT_SAMPLE_DIR/${SAMPLE}_R1.fastq.gz";R2="$INPUT_SAMPLE_DIR/${SAMPLE}_R2.fastq.gz";[[ -s "$R1" && -s "$R2" ]]; }
align_files(){
 if ! ready_files;then raw_files;R1="$R1_RAW";R2="$R2_RAW";fi
 if [[ -s "$INPUT_SAMPLE_DIR/${SAMPLE}_R1.trimmed.fastq.gz" && -s "$INPUT_SAMPLE_DIR/${SAMPLE}_R2.trimmed.fastq.gz" ]];then
  R1="$INPUT_SAMPLE_DIR/${SAMPLE}_R1.trimmed.fastq.gz";R2="$INPUT_SAMPLE_DIR/${SAMPLE}_R2.trimmed.fastq.gz"
  echo "ALIGN INPUT trimmed: $R1 $R2"
 else
  echo "ALIGN INPUT QC-ready untrimmed: $R1 $R2"
 fi
}
selected_bam(){
 case "$ALIGNER_USED" in STAR) RAW_BAM="$INPUT_SAMPLE_DIR/STAR/${SAMPLE}_Aligned.sortedByCoord.out.bam";;
 BISMARK) RAW_BAM="$INPUT_SAMPLE_DIR/ALIGNMENT/${SAMPLE}.sorted.bam";;
 BWA_MEM2|BWA_METH) RAW_BAM="$INPUT_SAMPLE_DIR/ALIGNMENT/${SAMPLE}.sorted.bam";;
 *)echo "Unsupported ALIGNER=$ALIGNER_USED" >&2;exit 3;;esac
}
activate(){ : "${1:-active environment}"; } # All tools must be present in the calling environment.
# RNA detection uses the pre-deduplicated, filtered BAM so library classification
# and its audit trail are not biased by removal of duplicated fragments.
precheck_file="$INPUT_SAMPLE_DIR/LibraryQC/${SAMPLE}.library_precheck.json"
ensure_library_precheck(){
 [[ "$SEQ_TYPE" == RNA ]] || return 0
 local filtered="$INPUT_SAMPLE_DIR/FilterBAM/${SAMPLE}_filtered.bam"
 [[ -s "$filtered" ]] || { echo "Missing precheck source BAM $filtered" >&2; return 4; }
 local declared="${LIBRARY_TYPE:-AUTO}"; declared="${declared^^}"
 if [[ -s "$precheck_file" ]];then
  if python3 - "$precheck_file" "$filtered" "$declared" "$ANNOTATION_GFF" "${LIBRARY_MIN_INFORMATIVE:-100}" <<'PYVALID'
import json,pathlib,sys
try:
 d=json.load(open(sys.argv[1])); f=pathlib.Path(sys.argv[2]).resolve();st=f.stat()
 assert d['source_bam']==str(f) and d['source_bam_size']==st.st_size and d['source_bam_mtime_ns']==st.st_mtime_ns
 assert d['declared']==sys.argv[3]
 assert d['reference']==__import__('os').environ.get('REFERENCE','RefGenome')
 g=pathlib.Path(sys.argv[4]).resolve(); gs=g.stat()
 assert d['source_gtf']==str(g) and d['source_gtf_size']==gs.st_size and d['source_gtf_mtime_ns']==gs.st_mtime_ns
 assert d['min_informative']==int(sys.argv[5]) and d['precheck_version']==2
 assert d['detected'] in ('FORWARD','REVERSE','UNSTRANDED','INCONCLUSIVE')
 assert d['used'] in ('FORWARD','REVERSE','UNSTRANDED')
except (OSError,KeyError,ValueError,AssertionError):sys.exit(1)
PYVALID
  then echo "Library precheck reused: $precheck_file";return 0;fi
  echo "Library precheck stale: recalculating for $SAMPLE" >&2
 fi
 : "${RNA_DETECT_SCRIPT:?RNA_DETECT_SCRIPT required}" "${ANNOTATION_GFF:?ANNOTATION_GFF required}"
 local qdir="$SAMPLE_DIR/LibraryQC";mkdir -p "$qdir"
 python3 "$BASE/parseBAM/utils/library_precheck.py" --bam "$filtered" --reference "$REFERENCE" --gtf "$ANNOTATION_GFF" --declared "$declared" --detector "$RNA_DETECT_SCRIPT" --out "$qdir/${SAMPLE}.library_precheck.json" --html "$qdir/${SAMPLE}.strandedness.html" --min-informative "${LIBRARY_MIN_INFORMATIVE:-100}"
 precheck_file="$qdir/${SAMPLE}.library_precheck.json"
}
get_library_used(){
 python3 - "$precheck_file" <<'PYTYPE'
import json,sys
print(json.load(open(sys.argv[1]))['used'])
PYTYPE
}
ensure_native_outputs(){
 local cx="$1" native_dir="$2"
 [[ -s "$cx" ]] || { echo "Missing native CX $cx" >&2;return 4; }
 if [[ ! -d "$native_dir" ]];then
   local -a native_args=(--cx "$cx" --sample "$SAMPLE" --chemistry "$CHEMISTRY" --alignment-mode CLASSIC --reference-fasta "$REF_FASTA" --outdir "$native_dir")
   [[ -z "${REPORT_COMPARTMENTS_JSON:-}" ]] || native_args+=(--compartments "$REPORT_COMPARTMENTS_JSON")
   python3 "$ROOT/aligners/convert_bismark_output.py" "${native_args[@]}"
 fi
 [[ -s "$native_dir/provenance.json" && -s "$native_dir/report_summary.json" ]] || { echo "Incomplete Native output $native_dir" >&2;return 4; }
}
case "$STAGE" in
 detect)
  if [[ "$SEQ_TYPE" == RNA ]]; then ensure_library_precheck; else echo "SKIP RNA detect for DNA $SAMPLE"; fi
  ;;
 qc)
  raw_files
  : "${FASTQC_STARTER:?}" "${FASTQC_SCRIPT:?}" "${FASTQC_ENV:?}"
  export SAMPLE FASTQ_DIR R1_MASK R2_MASK FASTQC_ENV
  if [[ "${EXECUTION_BACKEND:-SLURM}" == LOCAL ]];then
    # The existing QC worker is run directly; the QC STARTER submits nested sbatch jobs.
    # Running it locally would violate the selected execution backend.
    WORK_DIR="$SAMPLE_DIR" SLURM_CPUS_PER_TASK="${QC_THREADS:-2}" bash "$FASTQC_SCRIPT"
  else
    WORK_DIR="$SAMPLE_DIR" SCRIPT="$FASTQC_SCRIPT" bash "$FASTQC_STARTER"
  fi
  ready_files || { echo "QC-ready FASTQ missing $SAMPLE" >&2;exit 4; };;
 trim)
  if ! ready_files;then raw_files;R1="$R1_RAW";R2="$R2_RAW";fi
  if [[ "${TRIMMING_REQUIRED^^}" == FALSE ]];then echo "SKIP trimming for $SAMPLE";exit 0;fi
  : "${TRIM_SCRIPT:?}" "${TRIM_ENV:?}" "${BULK_ENV:?}"
  export SAMPLE R1 R2 TRIM_ENV BULK_ENV SEQ_TYPE
  WORK_DIR="$SAMPLE_DIR" TRIM_R1_5P="${TRIM_R1_5P:-}" TRIM_R2_5P="${TRIM_R2_5P:-}" TRIM_R1_3P="${TRIM_R1_3P:-}" TRIM_R2_3P="${TRIM_R2_3P:-}" TRIM_ADAPTER_MODE="${TRIM_ADAPTER_MODE:-AUTO}" SLURM_CPUS_PER_TASK="${TRIM_THREADS:-4}" bash "$TRIM_SCRIPT";;
 align)
  align_files; selected_bam
  local_bam_out="$SAMPLE_DIR/STAR/${SAMPLE}_Aligned.sortedByCoord.out.bam"
  [[ "$ALIGNER_USED" != STAR ]] || [[ ! -e "$local_bam_out" ]] || { echo "Refusing overwrite $local_bam_out" >&2;exit 4; }
  [[ "$ALIGNER_USED" == STAR ]] || [[ ! -e "$SAMPLE_DIR/ALIGNMENT/${SAMPLE}.sorted.bam" ]] || { echo 'Refusing overwrite DNA BAM' >&2;exit 4; }
  export SAMPLE R1 R2 SEQ_TYPE
  case "$ALIGNER_USED" in
  STAR) : "${STAR_SCRIPT:?}" "${ALIGN_INDEX:?}" "${STAR_ENV:?}";
    OUT_DIR="$SAMPLE_DIR/STAR" INDEX="$ALIGN_INDEX" REFERENCE="$REFERENCE" STAR_TRANSCRIPTOME_PROJECTION="${STAR_TRANSCRIPTOME_PROJECTION:-FALSE}" SLURM_CPUS_PER_TASK="${ALIGN_THREADS:-8}" bash "$STAR_SCRIPT";;
  BISMARK) : "${BISMARK_SCRIPT:?}" "${BISMARK_GENOME:?}" "${BISMARK_ENV:?}" "${BULK_ENV:?}";
    OUTDIR="$SAMPLE_DIR/ALIGNMENT" BISMARK_GENOME="$BISMARK_GENOME" BISMARK_ENV="$BISMARK_ENV" BULK_ENV="$BULK_ENV" SLURM_CPUS_PER_TASK="${ALIGN_THREADS:-8}" bash "$BISMARK_SCRIPT"
    ensure_native_outputs "$SAMPLE_DIR/ALIGNMENT/${SAMPLE}_pe.deduplicated.CX_report.txt.gz" "$SAMPLE_DIR/ALIGNMENT/Native";;
  BWA_MEM2) : "${BWA_MEM2_SCRIPT:?}" "${ALIGN_INDEX:?}";
    OUTDIR="$SAMPLE_DIR/ALIGNMENT" INDEX="$ALIGN_INDEX" BWA_ENV="${BWA_ENV:?}" SLURM_CPUS_PER_TASK="${ALIGN_THREADS:-8}" bash "$BWA_MEM2_SCRIPT";;
  BWA_METH) : "${BWA_METH_SCRIPT:?}" "${REF_FASTA:?}";
    OUT_DIR="$SAMPLE_DIR/ALIGNMENT" WORK_DIR="$SAMPLE_DIR" REF_FASTA="$REF_FASTA" BWA_ENV="${BWA_ENV:?}" SLURM_CPUS_PER_TASK="${ALIGN_THREADS:-8}" bash "$BWA_METH_SCRIPT";;
  *)echo "Unsupported aligner $ALIGNER_USED" >&2;exit 3;;esac
  [[ -s "$SAMPLE_DIR/STAR/${SAMPLE}_Aligned.sortedByCoord.out.bam" || -s "$SAMPLE_DIR/ALIGNMENT/${SAMPLE}.sorted.bam" ]] || { echo "Missing aligned BAM for $SAMPLE" >&2;exit 4; };;
 filter)
  selected_bam
  : "${FILTER_TYPE:?}" "${FILTER_ENV:?}" "${FILTER_SCRIPT:?}"
  [[ -s "$RAW_BAM" ]] || { echo "Missing aligned BAM $RAW_BAM" >&2;exit 4; }
  FILTERED="$SAMPLE_DIR/FilterBAM/${SAMPLE}_filtered.bam";mkdir -p "$(dirname "$FILTERED")"
  [[ ! -e "$FILTERED" ]] || { echo "Refusing overwrite $FILTERED" >&2;exit 4; }
  # Call the unchanged samtools filtering worker; output contract is ${SAMPLE}_filtered.bam.
  INPUT_BAM="$RAW_BAM" OUT_DIR="$SAMPLE_DIR/FilterBAM" SAMPLE="$SAMPLE" SEQ_TYPE="$SEQ_TYPE" FILTER_ENV="$FILTER_ENV" FILTER_TYPE="$FILTER_TYPE" MIN_MAPQ="${MIN_MAPQ:-0}" REMOVE_DUPLICATES=FALSE bash "$FILTER_SCRIPT"
  [[ -s "$FILTERED" ]] || { echo 'Filter worker did not produce BAM' >&2;exit 4; };;
 dedup)
  [[ "$SEQ_TYPE" != RNA ]] || ensure_library_precheck
  EFFECTIVE_LIBRARY_TYPE="${LIBRARY_TYPE:-AUTO}"
  [[ "$SEQ_TYPE" != RNA ]] || EFFECTIVE_LIBRARY_TYPE="$(get_library_used)"
  FILTERED="$INPUT_SAMPLE_DIR/FilterBAM/${SAMPLE}_filtered.bam"
  [[ -s "$FILTERED" ]] || { echo "Missing filtered BAM $FILTERED" >&2;exit 4; }
  mode="${REMOVE_DUPLICATES^^}"; case "$mode" in
  FALSE) echo "SKIP optional dedup: $SAMPLE";;
  TRUE|CUSTOM)
   if [[ "$ALIGNER_USED" == BISMARK ]];then echo 'Bismark worker has already performed native dedup; refusing second dedup' >&2;exit 3;fi
   target="$SAMPLE_DIR/FilterBAM/${SAMPLE}.filtered.dedup.bam"
   [[ ! -e "$target" ]] || { echo "Refusing overwrite $target" >&2;exit 4; }
   activate "${DEDUP_ENV:?DEDUP_ENV required}"
   if [[ "$mode" == CUSTOM ]];then
    : "${DEDUP_SCRIPT:?}"; args=(--input "$FILTERED" --output "$target" --reference-type "${REFERENCE_TYPE:-genome}" --library-type "$EFFECTIVE_LIBRARY_TYPE" --min-bq "${MIN_BQ:-5}" --threads "${DEDUP_THREADS:-4}" --scratch "$SAMPLE_DIR/FilterBAM")
    [[ "${REFERENCE:-RefGenome}" != RefTranscriptome ]] || { args+=(--fasta "${REF_FASTA:?}"); }
    python3 "$DEDUP_SCRIPT" "${args[@]}"
   else
    td="$(mktemp -d "$SAMPLE_DIR/FilterBAM/dedup.XXXXXXXX")";trap 'rm -rf "$td"' EXIT
    samtools sort -n -@ "${DEDUP_THREADS:-4}" -o "$td/name.bam" "$FILTERED"
    samtools fixmate -m -@ "${DEDUP_THREADS:-4}" "$td/name.bam" "$td/fixmate.bam"
    samtools sort -@ "${DEDUP_THREADS:-4}" -o "$td/coord.bam" "$td/fixmate.bam"
    samtools markdup -r -@ "${DEDUP_THREADS:-4}" "$td/coord.bam" "$target"
    samtools index "$target"
   fi
   samtools quickcheck -v "$target";;
  *)echo "Invalid REMOVE_DUPLICATES=$mode" >&2;exit 3;;esac;;
 parse)
  [[ "$SEQ_TYPE" != RNA ]] || ensure_library_precheck
  EFFECTIVE_LIBRARY_TYPE="${LIBRARY_TYPE:-AUTO}"
  [[ "$SEQ_TYPE" != RNA ]] || EFFECTIVE_LIBRARY_TYPE="$(get_library_used)"
  selected_bam
  BAM="$INPUT_SAMPLE_DIR/FilterBAM/${SAMPLE}_filtered.bam"
  [[ "${REMOVE_DUPLICATES^^}" == FALSE || "$ALIGNER_USED" == BISMARK ]] || BAM="$INPUT_SAMPLE_DIR/FilterBAM/${SAMPLE}.filtered.dedup.bam"
  [[ -s "$BAM" ]] || { echo "Missing BAM $BAM" >&2;exit 4; }
  : "${REF_FASTA:?}" "${ANNOTATION_GFF:?}" "${PARSE_ENV:?}"
  DEST="$SAMPLE_DIR/ParseBAM";mkdir -p "$DEST"
  rm -f "$DEST/${SAMPLE}.report_summary.json" "$DEST/${SAMPLE}.canonical_ready.json"
  trap 'rc=$?; if ((rc!=0));then rm -f "$DEST/${SAMPLE}.canonical_ready.json";fi' EXIT
  # One workflow, two unchanged specialized engines.
  INPUT_BAM="$BAM" SAMPLE="$SAMPLE" REF_FASTA="$REF_FASTA" ANNOTATION_GFF="$ANNOTATION_GFF" OUT_DIR="$DEST" REFERENCE="$REFERENCE" LIBRARY_TYPE="$EFFECTIVE_LIBRARY_TYPE" LIBRARY_PRECHECK_JSON="${precheck_file:-}" MIN_BQ="${MIN_BQ:-5}" MIN_MAPQ="${MIN_MAPQ:-0}" CELL="${cell:-BULK}" PLATFORM="${platform:-Illumina}" SEQ_TYPE="$SEQ_TYPE" EDIT_TYPE="$( [[ "$SEQ_TYPE" == DNA ]] && echo C2T || echo C2U )" CHEMISTRY="$CHEMISTRY" DNA_ALIGNER="$( [[ "$SEQ_TYPE" == DNA ]] && printf "%s" "$ALIGNER_USED" || printf "%s" AUTO )" SNP_BED="${SNP_BED:-NONE}" CHROMOSOMES_CSV="${CHROMOSOMES_CSV:?}" PARSE_ENV="$PARSE_ENV" RNA_DETECT_SCRIPT="${RNA_DETECT_SCRIPT:?}" TX_PARSE_SCRIPT="${TX_PARSE_SCRIPT:?}" SPLIT_NH_SCRIPT="${SPLIT_NH_SCRIPT:?}" MERGE_NH_SCRIPT="${MERGE_NH_SCRIPT:?}" MATRIX_VALIDATE_SCRIPT="${MATRIX_VALIDATE_SCRIPT:?}" FINALIZE_SCRIPT="${FINALIZE_SCRIPT:?}" CB_TAG="${CB_TAG:-NONE}" UMI_TAG="${UMI_TAG:-NONE}" CELL_MODE="${CELL_MODE:-BULK}" DNA_PARSE_SCRIPT="${DNA_PARSE_SCRIPT:?}" GENOME_PARSER_DIR="${GENOME_PARSER_DIR:?}" SLURM_CPUS_PER_TASK="${PARSE_THREADS:-2}" bash "${PARSE_SCRIPT:?}"
  [[ -s "$DEST/${SAMPLE}.canonical_ready.json" ]] || { echo 'Incomplete canonical matrices' >&2;exit 4; }
  # Reporting artifact collection does not change biological matrices.
  # Historical SingleCell handling remains unchanged.
  if [[ "${CELL_MODE:-BULK}" == BULK && "${CB_TAG:-NONE}" == NONE ]]; then
   summary_args=(--sample-dir "$SAMPLE_DIR" --reference-fasta "$REF_FASTA" --seq-type "$SEQ_TYPE" --chemistry "$CHEMISTRY" --reference "$REFERENCE")
   if [[ -n "${REPORT_COMPARTMENTS_JSON:-}" ]]; then summary_args+=(--compartments "$REPORT_COMPARTMENTS_JSON"); fi
   if [[ "$SEQ_TYPE" == DNA && "$ALIGNER_USED" == BISMARK ]]; then
    cx="$INPUT_SAMPLE_DIR/ALIGNMENT/${SAMPLE}_pe.deduplicated.CX_report.txt.gz"
    native_dir="$SAMPLE_DIR/ALIGNMENT/Native"
    ensure_native_outputs "$cx" "$native_dir"
    summary_args+=(--native-summary "$native_dir/report_summary.json" --native-cx "$cx")
   fi
   python3 "$ROOT/reports/stage_summary.py" "${summary_args[@]}"
  fi
  trap - EXIT;;
 find)
  [[ -n "$CONTROL" ]] || { echo '--control required for find' >&2;exit 2; }
  activate "${FINDEDITS_ENV:?}"
  CONTROL_CHEMISTRY='';for other in "${SAMPLES[@]}";do IFS=',' read -r cs _ _ cc _ _ _ <<< "$other";[[ "$cs" != "$CONTROL" ]] || CONTROL_CHEMISTRY="${cc^^}";done
  [[ -n "$CONTROL_CHEMISTRY" ]] || { echo "Unknown control $CONTROL" >&2;exit 2; }
  if [[ "$SEQ_TYPE" == DNA ]];then classes=(ALL);else classes=(ALL NH1 NHgt1);fi
  for nh in "${classes[@]}";do
   out="$WORK_DIR/FindEdits/$nh/${SAMPLE}_vs_${CONTROL}"
   python3 "${FINDEDITS_SCRIPT:?}" --root "$INPUT_ROOT" --reference-type "${REFERENCE_TYPE:-genome}" --sample "$SAMPLE" --control "$CONTROL" --nh "$nh" --outdir "$out" --ref "$REF_FASTA" --annotation "$ANNOTATION_GFF" --seq-type "$SEQ_TYPE" --case-chemistry "$CHEMISTRY" --control-chemistry "$CONTROL_CHEMISTRY" --min-depth "${MIN_DEPTH:-5}" --fdr-perm "${FDR_PERM:-0.05}" --fdr-strict "${FDR_STRICT:-0.01}" --delta-perm "${DELTA_PERM:-0.02}" --delta-strict "${DELTA_STRICT:-0.05}"
   python3 "$ROOT/reports/stage_summary.py" comparison --filtered "$out/${SAMPLE}_vs_${CONTROL}.UnifiedFiltered.tsv.gz"
  done;;
 report)
  activate "${REPORT_ENV:?}";python3 "${REPORT_SCRIPT:?}" --root "$WORK_DIR" --output "$WORK_DIR/ModTrace_Report.html" --title "${REPORT_TITLE:-ModTrace}" --config "$CONF";;
 *)echo "Unknown stage $STAGE" >&2;exit 2;;
esac
```
