## Supplementary material for "Enhanced Tet-assisted Pyridine Borane Sequencing enables quantitative 5-methylcytosine profiling in DNA and RNA": SI_RNA-TAPS_pipeline: tsv_to_bed.py

```
#!/usr/bin/env python3
# Created by Serhiy Voychuk (svoychuk@hotmail.com), Dr. Pascal Giehr group, LMU, Munchen, 2026
"""Convert one FindEdits UnifiedFiltered TSV/TSV.GZ to BED using canonical postprocess_find_edits.bed."""
import argparse
import os
import tempfile
from pathlib import Path
from postprocess_find_edits import bed


def main():
    parser = argparse.ArgumentParser(description=__doc__, formatter_class=argparse.ArgumentDefaultsHelpFormatter,
        epilog="Example: python utils/tsv_to_bed.py --input case_vs_ctrl.UnifiedFiltered.tsv.gz --output sites.bed --coordinates reference")
    parser.add_argument('--input', required=True, type=Path, help='Input *.UnifiedFiltered.tsv[.gz]')
    parser.add_argument('--output', required=True, type=Path, help='Output BED6 file (must not already exist)')
    parser.add_argument('--coordinates', choices=('reference', 'genome'), default='reference',
        help='Use genome only with validated genomic_chr and genomic_pos projection fields')
    args = parser.parse_args()
    src, dst = args.input.expanduser().resolve(), args.output.expanduser().resolve()
    if not src.is_file(): parser.error(f'Missing input: {src}')
    if dst.exists(): parser.error(f'Refusing overwrite: {dst}')
    dst.parent.mkdir(parents=True, exist_ok=True)
    fd, temp = tempfile.mkstemp(prefix='.tmp_bed_', suffix='.bed', dir=str(dst.parent))
    os.close(fd)
    try:
        result = bed(src, Path(temp), args.coordinates)
        if dst.exists(): parser.error(f'Refusing overwrite: {dst}')
        os.replace(temp, dst)
    finally:
        if os.path.exists(temp): os.unlink(temp)
    print(f'BED OUTPUT: {dst}; sites={result["output_rows"]}; unprojectable={result["unprojectable"]}')

if __name__ == '__main__':
    main()
```
