## Supplementary material for "Enhanced Tet-assisted Pyridine Borane Sequencing enables quantitative 5-methylcytosine profiling in DNA and RNA": SI_RNA-TAPS_pipeline: validate_inputs.py

```
#!/usr/bin/env python3
# Created by Serhiy Voychuk (svoychuk@hotmail.com), Dr. Pascal Giehr group, LMU, Munchen, 2026
"""Read-only preflight checks for supported STAR and classic Bismark references."""
import argparse
import os
from pathlib import Path

STAR_FILES = ('Genome','SA','SAindex','genomeParameters.txt','chrName.txt','chrLength.txt','chrStart.txt','chrNameLength.txt')
STAR_SPLICE = ('sjdbInfo.txt','sjdbList.out.tab','sjdbList.fromGTF.out.tab','exonGeTrInfo.tab','geneInfo.tab','exonInfo.tab','transcriptInfo.tab')
BT_SUFFIXES = ('1','2','3','4','rev.1','rev.2')

def readable(path):
    p = Path(path)
    if not p.is_file() or not os.access(p, os.R_OK) or p.stat().st_size == 0:
        raise ValueError(f'Missing, empty or unreadable file: {p}')
    return p

def fasta_keys(path):
    result = []
    for line in readable(str(path)+'.fai').read_text().splitlines():
        fields = line.split('\t')
        if len(fields) < 5 or not fields[0] or int(fields[1]) <= 0:
            raise ValueError(f'Invalid FASTA index row: {line}')
        result.append((fields[0], int(fields[1])))
    if len({n for n,_ in result}) != len(result) or not result:
        raise ValueError('Empty or duplicate FASTA sequence identifiers')
    return result

def star(ref, index, projection=False):
    d = Path(index)
    try:
        for name in STAR_FILES + (STAR_SPLICE if projection else ()):
            if name in ('sjdbList.out.tab','sjdbList.fromGTF.out.tab'):
                if not (d/name).is_file() or not os.access(d/name,os.R_OK): raise ValueError(f'Missing or unreadable file: {d/name}')
            else: readable(d/name)
        names = (d/'chrName.txt').read_text().split()
        lengths = list(map(int,(d/'chrLength.txt').read_text().split()))
        combined = [(f[0],int(f[1])) for f in (line.split() for line in (d/'chrNameLength.txt').read_text().splitlines())]
        expected = fasta_keys(ref)
        if len(names) != len(lengths) or list(zip(names,lengths)) != expected or combined != expected:
            raise ValueError('STAR sequence names, lengths or order differ from FASTA .fai')
        if projection:
            params = dict(line.split(None,1) for line in (d/'genomeParameters.txt').read_text().splitlines() if line.strip() and not line.startswith('#') and len(line.split(None,1))==2)
            if int(params.get('sjdbOverhang','0')) <= 0:
                raise ValueError('Transcriptome projection requires an annotation-enabled STAR genome index')
    except (ValueError,OSError,IndexError) as e:
        raise ValueError(f'Missing STAR index component or incompatible metadata in {d}: {e}') from e
    print(f'[PASS] STAR index files ({len(STAR_FILES)+(len(STAR_SPLICE) if projection else 0)}) and sequence metadata')

def bismark(ref, index):
    d = Path(index)
    # The aligner consumes every FASTA in the genome folder, not an arbitrary external file.
    fastas = sorted(p for p in d.iterdir() if p.is_file() and p.suffix.lower() in ('.fa','.fasta','.fna')) if d.is_dir() else []
    if len(fastas) != 1 or fastas[0].resolve() != Path(ref).resolve():
        raise ValueError('Bismark requires a dedicated genome folder containing exactly the configured reference FASTA (or its symlink)')
    for strand in ('CT','GA'):
        sub = d/'Bisulfite_Genome'/f'{strand}_conversion'
        complete = []
        for ext in ('bt2','bt2l'):
            for first in sub.glob(f'*.1.{ext}'):
                prefix = str(first)[:-len(f'.1.{ext}')]
                files = [Path(f'{prefix}.{s}.{ext}') for s in BT_SUFFIXES]
                if all(p.is_file() and os.access(p,os.R_OK) and p.stat().st_size for p in files):
                    complete.append(prefix)
        if len(complete) != 1:
            raise ValueError(f'Missing classic Bismark index or ambiguous Bowtie2 prefix: {sub}; expected one complete six-file .bt2 or .bt2l set')
    print('[PASS] Bismark FASTA and both complete Bowtie2 conversion indexes (12 files)')

def main():
    p = argparse.ArgumentParser(description=__doc__)
    p.add_argument('--reference',required=True)
    p.add_argument('--annotation',default='')
    p.add_argument('--require-annotation',action='store_true')
    p.add_argument('--snp-bed',default='NONE')
    p.add_argument('--aligner',choices=('STAR','BISMARK','NONE'),default='NONE')
    p.add_argument('--index',default='')
    p.add_argument('--projection',action='store_true')
    a = p.parse_args()
    try:
        readable(a.reference); fasta_keys(a.reference)
        if a.require_annotation or a.annotation: readable(a.annotation)
        if a.snp_bed and a.snp_bed.upper() != 'NONE': readable(a.snp_bed)
        print('[PASS] Reference FASTA, FAI and configured annotation/auxiliary files')
        if a.aligner == 'STAR': star(a.reference,a.index,a.projection)
        elif a.aligner == 'BISMARK': bismark(a.reference,a.index)
    except (ValueError,OSError,IndexError) as e:
        p.exit(3,f'[FAIL] {e}\nAnalysis has not started. See docs/REFERENCE_PREPARATION.md; use CONFIG --prepare-reference for index preparation.\n')
if __name__ == '__main__': main()
```
