## Supplementary material for "Enhanced Tet-assisted Pyridine Borane Sequencing enables quantitative 5-methylcytosine profiling in DNA and RNA": SI_RNA-TAPS_pipeline: validate_matrices.py

```
#!/usr/bin/env python3
# Created by Serhiy Voychuk (svoychuk@hotmail.com), Dr. Pascal Giehr group, LMU, Munchen, 2026
"""Mandatory full matrix, DSS and mapping-class conservation checks; publish ready manifest last."""
import argparse,csv,gzip,json,sys,os,itertools
from pathlib import Path
sys.path.insert(0,str(Path(__file__).resolve().parents[1]))
from dss_writer import sha256
sys.path.insert(0,str(Path(__file__).resolve().parents[2]/"reports"))
from stage_summary import Reference
COLS='chr pos A C G T N coverage strand cell_id ref_base informative_coverage target_count'.split()

def rows(path):
    with gzip.open(path,'rt') as f:
        r=csv.DictReader(f,delimiter='\t')
        if r.fieldnames!=COLS:raise ValueError(f'Unexpected header {path}: {r.fieldnames}')
        yield from r

def key(r):return (r['chr'],int(r['pos']),r['strand'],r['cell_id'],r['ref_base'])
def counts(r):return tuple(int(r[k]) for k in ('A','C','G','T','N','coverage','informative_coverage','target_count'))
def merged(a,b):
    a,b=iter(a),iter(b);x=next(a,None);y=next(b,None)
    while x is not None or y is not None:
        if y is None or (x is not None and key(x)<key(y)):yield key(x),counts(x);x=next(a,None)
        elif x is None or key(y)<key(x):yield key(y),counts(y);y=next(b,None)
        else:yield key(x),tuple(i+j for i,j in zip(counts(x),counts(y)));x=next(a,None);y=next(b,None)

def main():
    p=argparse.ArgumentParser(description=__doc__);p.add_argument('--dir',type=Path,required=True);p.add_argument('--sample',required=True);p.add_argument('--seq-type',choices=['DNA','RNA'],default='RNA');p.add_argument('--chemistry',default='UT');p.add_argument('--reference',choices=['RefGenome','RefTranscriptome'],default='RefGenome');p.add_argument('--reference-fasta',type=Path);p.add_argument('--publish',type=Path);a=p.parse_args();root=a.dir
    classes=['ALL'] if a.seq_type=='DNA' else ['ALL','NH1','NHgt1'];results={};files=[];paths={}
    reference=Reference(a.reference_fasta) if a.reference_fasta else None
    if a.seq_type=='DNA' and a.chemistry not in ('BS','TAPS'):raise ValueError('Explicit DNA chemistry required')
    for cl in classes:
        prefix=a.sample+('' if cl=='ALL' else '_'+cl);bulk=root/(prefix+'_bulk_matrix.tsv.gz');std=root/(prefix+'_DSS.tsv.gz');ext=root/(prefix+'_extended_DSS.tsv.gz');files.extend([bulk,std,ext]);paths[cl]=bulk
        last=None;summary=dict(sites=0,coverage=0,informative_coverage=0,target_count=0,dss_sites=0)
        with gzip.open(std,'rt') as sf,gzip.open(ext,'rt') as ef:
            sr=csv.reader(sf,delimiter='\t');er=csv.reader(ef,delimiter='\t')
            if next(sr)!=['chr','pos','N','X'] or next(er)!=['chr','pos','strand','cell_id','ref_base','N','X']:raise ValueError('DSS header mismatch')
            for r in rows(bulk):
                k=key(r);v=counts(r);ch,pos,st,cell,ref=k
                if not ch or pos<1 or (last is not None and k<=last) or cell!='BULK' or st not in ('+','-') or len(ref)!=1 or ref not in 'ACGTNRYWSKMBDHV' or min(v)<0 or sum(v[:5])!=v[5]:raise ValueError(f'Invalid full row {k}')
                if reference is not None:
                    seq=reference.get(ch)
                    if pos>len(seq) or seq[pos-1]!=ref:raise ValueError(f'Reference mismatch {k}')
                last=k;aa,c,g,t,_,cov,n,x=v;en=ex=0
                if (st,ref)==('+','C'):en,ex=c+t,t
                elif (st,ref)==('-','G') and a.reference=='RefGenome':en,ex=g+aa,aa
                if a.seq_type=='DNA' and a.chemistry=='BS':ex=en-ex
                if (n,x)!=(en,ex):raise ValueError(f'Canonical polarity mismatch {k}')
                summary['sites']+=1;summary['coverage']+=cov;summary['informative_coverage']+=n;summary['target_count']+=x
                if n:
                    s=[ch,str(pos),str(n),str(x)];e=[ch,str(pos),st,cell,ref,str(n),str(x)]
                    if next(sr,None)!=s or next(er,None)!=e:raise ValueError(f'DSS differs {k}')
                    summary['dss_sites']+=1
            if next(sr,None) is not None or next(er,None) is not None:raise ValueError('Extra DSS rows')
        results[cl]=summary
    if a.seq_type=='RNA':
        for lhs,rhs in itertools.zip_longest(((key(r),counts(r)) for r in rows(paths['ALL'])),merged(rows(paths['NH1']),rows(paths['NHgt1']))):
            if lhs!=rhs:raise ValueError(f'ALL does not equal NH1+NHgt1: {lhs} vs {rhs}')
    if a.publish:
        audit=root/f'{a.sample}.matrix_validation.json';audit.write_text(json.dumps(results,indent=2)+'\n');files.extend([audit,root/f'{a.sample}.finalize_audit.json'])
        if not a.reference_fasta:raise ValueError('Reference FASTA required for publication')
        dst=a.publish;dst.mkdir(parents=True,exist_ok=True);ready=dst/f'{a.sample}.canonical_ready.json';ready.unlink(missing_ok=True)
        manifest=dict(sample=a.sample,status='READY',schema_version=2,seq_type=a.seq_type,chemistry=a.chemistry,reference=a.reference,reference_sha256=sha256(a.reference_fasta),target_semantics='METHYLATED' if a.seq_type=='DNA' else 'OBSERVED_CONVERSION',mapping_classes=classes,files={f.name:sha256(f) for f in files})
        for f in files:os.replace(f,dst/f.name)
        tmp=ready.with_suffix('.tmp');tmp.write_text(json.dumps(manifest,indent=2)+'\n');os.replace(tmp,ready)
    print('PASS matrix validation',results)
if __name__=='__main__':main()
```
